# Phylogeny and taxonomic affinities of *Desmodesmus* (Chlorophyceae) from moss and leaf samples in the Can Gio mangrove landscape, Vietnam

**DOI:** 10.64898/2026.12.10.772923

**Authors:** Phan-Phuong-Trang Huynh, Thanh-Luu Pham, Hoang-Dung Tran

**Affiliations:** Faculty of Biology and Environment, Ho Chi Minh City University of Industry and Trade (HUIT), 140 Le Trong Tan Street, Tay Thanh Ward, Ho Chi Minh City 72009, Vietnam; Faculty of Environment and Labour Safety, Ton Duc Thang University, 19 Nguyen Huu Tho Street, Tan Hung Ward, Ho Chi Minh City 700000, Vietnam

**Keywords:** Compensatory base change, ITS2, Light microscopy, Morphometry, Taxonomic reference material

## Abstract

*Desmodesmus* strains isolated from a moss sample and two leaf samples, A5 (*Tamarindus indica*) and A7 (*Ficus* sp.) in Can Gio, Vietnam, were compared with aquatic strains to examine whether 18S and ITS2 phylogenies, a signature motif, predicted base pairs and light-microscopy morphology agreed in identifying them. Two moss-derived ITS2 types, differing at one T/C site confirmed in both read directions, were consistent with *Desmodesmus pleiomorphus*. Four culture codes from leaf sample A5 shared a 246 nt ITS2 region identical to a *D. komarekii* reference; their image fields showed separate cell bodies or small clusters and four-cell rows. In 64 cell body projections from 16 selected image fields, length-to-width ratios overlapped among some sequence types. The 26 nt PL motif reported for *D. pleiomorphus* occurred in both moss-derived types and in the *Ficus* leaf-derived strain CCAH0166, whose 242 nt ITS2 window was identical to that of GenBank isolate OF1. CCAH0166 showed one compensatory base change against one moss-derived type and none against the other, which shares CCAH0166’s C at the T/C site and lacks that predicted pair. Of five published aquatic strains, CCAH0020/CCAH0024 were identified as *D.* cf. *opoliensis* after rejection of their *D. armatus* placement; CCAH0016 remained *Desmodesmus* sp. (opoliensis–notatus complex), and CCAH0026/CCAH0027 were assigned to *D.* cf. *fragilis*, although their pairing with *D. fragilis* was lost when one long-branch reference was removed. No single motif, base-pair count or cell-shape measure identified these strains alone.

## INTRODUCTION

In the Can Gio mangrove landscape, earlier work on microalgae examined phytoplankton communities in relation to water salinity and nutrients (Pham, 2017). Moss and leaves in the same landscape offer terrestrial substrates from which microalgae can also be brought into culture: moss has been reported as a substrate for microalgae in moist environments (Szczepocka et al., 2024), and surveys of leaves have found microalgal groups whose simple morphology is difficult to resolve by observation alone (Zhu et al., 2018). Recovering *Desmodesmus* (Chodat) An, Friedl & Hegewald from these substrates raises two tasks, assigning species names and describing the strains as they appear in culture, and it raises the question of how far sequence data, predicted ITS2 structures and morphology agree when the strains are identified.

*Desmodesmus* is identified from cell body shape, colony organisation and cell wall characters. Some diagnostic characters require electron microscopy, and samples that look alike under the light microscope can differ in ultrastructure and nucleotide sequence (Hegewald & Braband, 2017; Jang et al., 2025). Morphology can also shift with culture conditions: Hanagata et al. (1996) reported colony formation in a bark-derived strain of *D. komarekii* (Hegewald) Hegewald when glucose was added to the medium, and Chung et al. (2018) showed that indole-3-acetic acid (IAA) altered the proportions of single cells and colonies in *D. komarekii* and *D. opoliensis* (Richter) Hegewald. Linking a morphological form to a species name therefore requires comparison with reference material and attention to the conditions under which the form was observed.

ITS2 sequences and their secondary structures provide characters that can be compared at homologous positions between the studied strains and reference material (Van Hannen et al., 2002), and the more conserved 18S sequence adds information on phylogenetic placement (Jang et al., 2025). Both markers lie in the same nuclear rDNA cluster, so they are linked rather than independent. A compensatory base change (CBC) is recorded when both bases of a homologous pair change while Watson–Crick pairing is maintained (Wolf et al., 2013). In the procedure used here, a CBC was scored only where the homologous positions were paired in the predicted structures of both sequences, so the counts depend on which pairs meet the eligibility criteria. A short signature motif, likewise, captures only one feature of a sequence segment. Names attached to database records need to be read together with the origin of each sample and the basis of its identification, and each kind of evidence has to be interpreted within the whole region compared.

How much an ITS2 difference means for identification also depends on the species group. Demura (2024) found that variation within *D. notatus* Demura overlapped with variation between *D. notatus* and *D. opoliensis*, so sequence distance alone may not suffice to separate these two species. CBCs separate some species, but the absence of a CBC does not show that two samples belong to the same species (Müller et al., 2007; Wolf et al., 2013). Identification therefore has to combine sequence relationships, morphology and the provenance of reference material.

This study examines *Desmodesmus* strains isolated from a moss sample and two leaf samples in Can Gio. We asked two questions. First, which taxa do these strains match when their nuclear rDNA is compared with reference material of documented provenance? Second, do the PL motif, an ITS2 helix II signature reported for *D. pleiomorphus* (Hindák) Hegewald (Nguyen et al., 2023), compensatory base changes in predicted ITS2 structures and light-microscopy morphology correspond to those identifications? Cell body shape and cellular organisation were recorded separately and measured in selected image fields nested within culture codes. Comparative material included the *Ficus* leaf-derived strain CCAH0166 and five aquatic culture codes that Luu et al. (2025) had identified as *D. armatus* (Chodat) Hegewald and *D. intermedius* (Chodat) Hegewald from morphology and ITS/18S analyses; that study also reported identical ITS sequences within two pairs of these codes. Only those five published identifications were reassessed here, using an expanded reference framework. Five strains from external culture collections served as reference comparisons.

## MATERIAL AND METHODS

### Sample sources and isolation

The main material consists of *Desmodesmus* strains isolated from moss and leaves in Can Gio. To extend the comparison, we included the *Ficus* leaf-derived strain CCAH0166 and the sequences and morphological information for five aquatic strains (CCAH0016, CCAH0020, CCAH0024, CCAH0026 and CCAH0027) reported by Luu et al. (2025). Table S3 gives the sample sources, sampling history and scope of information for each group; isolation dates and culture media are described below. Provenance was recorded separately for each culture code, and homologous ITS2 windows with identical sequences were grouped into one sequence type. The CCAH collection is maintained at the Institute of Applied Research and Technology Transfer HUFI, Ho Chi Minh City University of Industry and Trade (HUIT), Ho Chi Minh City, Vietnam.

Moss sample Sample1 was collected at An Thoi Dong on 24 August 2023 (10.50160° N, 106.86880° E) and enriched in W-Mel. CCAH0030 and CCAH0031 were isolated on 3 April 2024, and CCAH0033 and CCAH0034 were isolated from streaked agar plates on 17 April 2024. Leaf sample A5 was collected from *Tamarindus indica* Linnaeus at Dan Xay on 12 February 2025. The source strain list records the isolation of the four A5-derived culture codes on 8 April 2025 and lists W-Mel for them; the collection registry records BBM as their maintenance medium. Moss-derived material was maintained in 3N-BBM.

The earlier study of the aquatic material reported sampling in October 2023, with salinity below 5 ppt, temperatures of 28–32 °C and pH 6.5–7.5 for the material investigated, and isolation by micropipette transfer into BG-11 medium (Luu et al., 2025). These environmental ranges apply only to the material of that study. CCAH0166 was obtained separately from *Ficus* sp. leaf sample A7; its collection date was not provided. Sampling histories are linked to the corresponding culture codes in Table S3.

### DNA sequences and reference material

Luu et al. (2025) also examined five strains from external culture collections: CCAH0063/NIES94, CCAH0075/NIES2280, CCAH0076/NIES685, CCAH0080/UTEX2551 and CCAH0082/NIES97. We compared these maintained cultures with well-documented reference sequences and taxonomic reference material. Their sequences placed three strains in *Desmodesmus* and two in *Tetradesmus*. Each strain was kept as a separate reference terminal in the trees, and Table S2 separates catalogue names, origins and observed sequence relationships. These strains were not counted among the sequence types or environmental sample sources from Can Gio.

For the three aquatic representatives, we used the public 18S/ITS sequence pairs PX503751.1/PX503702.1 (CCAH0016), PX503752.1/PX503703.1 (CCAH0020) and PX503758.1/PX503709.1 (CCAH0026). The other input sequences, those of CCAH0030, CCAH0031, CCAH0166 and CCAH0177 and of the five external-collection strains, were reconstructed from the original Sanger chromatograms. For CCAH0030 and CCAH0031, tree labels give the associated registered accession numbers marked with §, which distinguishes these records from the sequence segments actually reconstructed from the reads. Reference material was selected with priority given to type-associated material and material characterised in taxonomic studies (Demura, 2024; Hegewald et al., 2002, 2005; Hoshina, 2014). Earlier record labels were kept in the source data. As of 13 November 2026, all six public 18S/ITS records of CCAH0030, CCAH0031 and CCAH0033 carried the name *Desmodesmus pleiomorphus*, with unchanged accession versions and nucleotide sequences. The two public records of CCAH0034 (18S PX503766.1 and ITS PX503717.1) carried the name *Desmodesmus* sp. when checked on 10 December 2026.

For the five previously published aquatic cultures, Luu et al. (2025, sections 2.3–2.5) isolated cells into BG-11 by micropipette, purified them on BG-11 agar and maintained them in liquid medium. DNA was extracted with the CTAB method, the annealing temperatures for ITS and 18S were 61.6 and 60.5 °C, respectively, and the products of approximately 700 and 1200 bp were Sanger-sequenced. We used the registered sequences and their accession versions for this material.

DNA from CCAH0030, CCAH0031 and CCAH0033 was extracted with the TopPURE® Plant DNA Extraction Kit HI-122. Each 25 µL PCR contained 12.5 µL MyTaq™ HS Red Mix 2×, 1.0 µL of each 10 µM primer, 2.0 µL of template DNA (approximately 50–100 ng) and 8.5 µL of nuclease-free water, giving a final concentration of 0.4 µM for each primer. The 18S region was amplified with 18SUnivFor/18SUnivRev using initial denaturation at 95 °C for 5 min; 35 cycles of 95 °C for 30 s, 50 °C for 30 s and 72 °C for 1 min; and a final extension at 72 °C for 5 min. The ITS1–5.8S–ITS2 region was amplified with ITS1/ITS4 using initial denaturation at 95 °C for 2 min; 35 cycles of 95 °C for 30 s, 52 °C for 30 s and 72 °C for 45 s; and a final extension at 72 °C for 5 min (Pereira et al., 2011; White et al., 1990). Products were sequenced in both directions on an ABI 3730xl at 1stBASE. Primer sequences and read support are given in section S1 of Supplementary Information. Additional AB1 files were processed according to the observed quality of each read; the extent of the available DNA extraction and PCR records is stated under Study limitations.

### Read quality, ITS2 boundaries and sequence types

Reads were processed with Biopython 1.88 (Cock et al., 2009). We retained the longest region covered by overlapping 20-base windows with a mean Phred score of Q ≥ 25 and then trimmed terminal bases with Q < 20. Reverse reads were reverse-complemented before local alignment (match/mismatch scores +2/−3; gap opening/extension penalties −5/−1). For each position, we recorded the base call, a mask for unresolved positions, insertion/deletion disagreements and the support from each read direction. Where one direction had Q ≥ 30 and the other Q < 20, the higher-quality base could resolve the disagreement; positions that remained unresolved kept a symbol marking that state.

ITS2 boundaries were determined with ITSx 1.1.3 and its Chlorophyta HMM (Bengtsson-Palme et al., 2013). The rules for bidirectional consensus sequences were applied to the two moss-derived representatives, CCAH0030 and CCAH0031. The complete ITS2 region of CCAH0166 was 248 nt long, with a minimum forward-read Phred score of 41; the corresponding region of CCAH0177 was 246 nt long, with a minimum forward-read Phred score of 46. Reverse-read quality and support were recorded for each base rather than inferred from culture labels. Coordinates in the data package distinguish the complete ITSx-delimited regions from the homologous comparison windows.

Three sequence ranges were used: the complete ITS2 region delimited by ITSx, the homologous window used to group sequence types, and the shared core used for distance calculations. Each group of identical windows was represented by one sequence, while the reads and morphological data for the culture codes in that group were kept separate. The seven representatives were CCAH0016, CCAH0020, CCAH0026, CCAH0030, CCAH0031, CCAH0166 and CCAH0177. Displayed codes consist of CCAH and four digits without culture suffixes; the original strain identifiers in the source records are stored separately. Table S1 lists the 14 culture codes and seven sequence types.

To check the site separating the two moss-derived sequence types, we compared eight AB1 files from the four moss-derived culture codes directly. Each read was examined at the variant site using its original coordinates, Phred score, base calls and four-channel signal, and reverse reads were interpreted as reverse complements. Base calls and raw signals are linked to the corresponding positions in the supporting data.

The p-distance between sequence types was calculated over the 236 A/C/G/T columns shared by all seven representatives in the 240-column ITS2 matrix: pᵢⱼ = dᵢⱼ/236, where dᵢⱼ is the integer count of differing sites; the same denominator of 236 was used for all 21 pairs. Differences between representatives and selected reference records were counted separately in the 246-column LocARNA window alignment of 32 records, over the A/C/G/T positions shared by each pair (Table S4); these pair-specific denominators were not combined with the 236-position core.

### Phylogenetic analysis and identification hypotheses

The markers were aligned separately with MAFFT 7.526 L-INS-i (--localpair, --maxiterate 1000, two threads; Katoh & Standley, 2013). After orientation, 18S sequences were trimmed to a fixed anchor region, retaining insertions within the reference sequences. For ITS2, the homologous window was extracted before column filtering; the main matrix retained columns with unambiguous A/C/G/T bases in at least 70% of sequences. Gaps and undetermined bases were recorded separately. Each local ITS2 sequence type contributed one representative to the main trees.

Maximum likelihood trees were inferred with IQ-TREE 3.1.3, with BIC-based model selection in ModelFinder, 1000 SH-aLRT replicates and 1000 ultrafast bootstrap replicates with NNI optimisation (Hoang et al., 2018; Kalyaanamoorthy et al., 2017; Wong et al., 2026). Analyses used two threads and seed 19030; an additional unconstrained ITS2 search used seed 29030. The main tree was compared with trees from the unfiltered 259-column ITS2 window and from a dataset excluding two external-collection strains, CCAH0080/UTEX2551 and CCAH0082/NIES97, whose sequences were identical to existing reference records. The completed main ITS2 analysis used TIM2+F+G4, corresponding to the BIC model label TIM2+G4. The 18S and ITS2 trees were rooted for display with *Tetradesmus lagerheimii* Wynne & Guiry LC192133.1 and KT778100.1, respectively; the placement tests evaluated the specified unrooted splits. As a sensitivity analysis, one new ML search was run on the main ITS2 matrix after removing PZ661814.1, a public record that is labelled *D. serratus* (Corda) An, Friedl & Hegewald and lies on a long terminal branch in the main tree, giving 52 sequences and the same 240 columns. The command of the main analysis was repeated: model TIM2+G4 (reported in the output as TIM2+F+G4), 1000 ultrafast bootstrap and 1000 SH-aLRT replicates with --bnni, two threads and seed 29030. This search began from IQ-TREE’s default starting trees rather than from the starting tree of the main analysis, so differences between the two trees may reflect both the removed sequence and search variation. The 53-sequence tree remains the main result, and no AU tests were run on the 52-sequence matrix.

Three published identifications were evaluated as placement constraints: CCAH0016 and CCAH0020 were each constrained to the selected *D. armatus* group, and CCAH0026 was constrained to group with two *D. intermedius* references. The *armatus* group comprised GS2o, SAG276-4d, Hokuzan1, DQ417547 and UTEX2551. For each constraint, we ran tree searches with two seeds and kept the tree with the higher log-likelihood (logL). The unconstrained tree and the three constrained trees were evaluated together using 10000 RELL replicates and the approximately unbiased (AU) test (Shimodaira, 2002). Both the main and the unfiltered ITS2 matrices were tested under TIM2+F+G4, with a separate unconstrained search under this model for each matrix. A placement constraint was rejected when pAU < 0.05; these tests do not estimate the probability that a species name is correct.

### Sequence and secondary structure comparison of ITS2

Secondary structures were predicted independently for each record with ViennaRNA 2.8.0 using the Turner2004 parameter set, dangles=2, GU and isolated base pairs allowed, no constraints and the default salt concentration of 1.021 M (Lorenz et al., 2011). Predictions at 37 °C were compared with those at 25 °C. The structural dataset contained 32 records: the seven representatives from Can Gio, the three *Desmodesmus* strains from external culture collections (CCAH0076/NIES685, CCAH0080/UTEX2551 and CCAH0082/NIES97) and 22 public reference records. The unfiltered homologous window and the entire corresponding sequence context region were analysed separately. After non-redundant representatives had been selected, homologous columns were taken from a LocARNA 2.0.0 alignment: 246 columns for the window and 259 columns for the context region (Will et al., 2007). Base-pairing probabilities from RNAfold 2.6.4 were used only as input to guide this alignment. The minimum free energy (MFE) structures, partition functions and base-pair probabilities used to score base pairs were all computed with ViennaRNA 2.8.0 for each record, and CBCs and hemi-CBCs were counted from these per-record predictions at homologous position pairs. Paired and unpaired states therefore refer to predicted MFE structures under these settings, not to experimentally determined structures. The current analysis used the 239 nt segment of GS2o/SAG276-4d; the 241 nt convention was retained for a boundary sensitivity analysis.

Two homologous columns formed an eligible base pair if they were paired in both independently predicted minimum free energy (MFE) structures, with a base-pairing probability of ≥0.5 in each prediction. A CBC is a change in both bases between Watson–Crick pairs; a hemi-CBC is a change in one base that retains one of the pairs AU, UA, GC, CG, GU or UG. For the two moss-derived representatives, each base required Q ≥ 30 in the forward read, Q ≥ 20 in the reverse read and agreement between the two directions. For the additional representatives CCAH0166 and CCAH0177 and the three external-collection strains, each base required an observed forward-read call with Q ≥ 30 that matched the analysed sequence; reverse-read support was recorded separately. A consistent base pair had to meet these criteria in both sequence contexts and at both temperatures. With 32 records, each sequence context yielded 496 pairwise comparisons, giving a total of 992 summary records.

We compared dSgDes-Hyo (LC777161.1), the *D. intermedius* material used in the original description of *D. fragilis* Demura, with Hokuzan2 (LC777097.1) and FR865703.1. The whole 238 nt Hyo segment was identical to Hokuzan2 and to the shared region of FR865703, so Hyo provides a reference of clearly documented provenance for this sequence type. CBCs were identified from independent predictions under the base-pair criteria above and were kept distinct from the base-pair annotations in the figure of the original publication.

The complete PL motif, the 26 nt helix II sequence GCCCTCCCAATCGGACTCACCTCCGA, was taken from Table S1 of Nguyen et al. (2023). We searched for gap-free windows that matched the entire motif exactly, mapped the matches onto the complete HMM-delimited ITS2 regions and onto the base calls in the original AB1 files, and compared the CCAH0166 window with OF1 and with the *D. pleiomorphus* reference material. The same exact search was applied to all 53 records of the unfiltered 259-column ITS2 matrix after gaps had been removed from each sequence; the filtered 240-column matrix was not used because column filtering removes motif positions.

### Light microscopy and cell body morphometry

Measurements were made on cell bodies in two-dimensional images, hereafter called cell body projections. Each light microscopy field was linked to its culture code and ITS2 sequence type. A projection was measured only when its endpoints were clearly resolved and the source image had a readable scale bar. Length was measured along the longest axis of the projection and width approximately perpendicular to that axis; terminal spines and refractive halos were not included. Empty cell walls, indistinct overlapping cell bodies, edge-on views and cell bodies cut by the image border were excluded. Each measurement was stored with its endpoint coordinates, image field identifier, cell group within the image and source image. Pixel distances were converted to micrometres using the scale bar of each image; for CCAH0166 and for the additional image fields with colonies of leaf-derived material, the 10 µm scale bar corresponded to 547 pixels.

The main morphometric dataset comprised 64 cell body projections from 16 image fields, representing four ITS2 sequence types, nine culture codes and three environmental sample sources. Four projections from an exported image of CCAH0033 were excluded because the geometry of that export had not been verified; the 68-projection dataset is kept in the supplementary material as a conditional comparison. The main dataset was selected on source-image criteria, not on the direction of change in medians or the degree of overlap. Visible cellular organisation was recorded for each image field separately from cell body shape. Row-forming colonies were recognised from cell connections and arrangement. Regions without clearly visible four-cell rows were described as containing separate cell bodies or small visible clusters, without inferring a unicellular developmental state. Earlier image labels were kept in the provenance columns. Length, width and length-to-width ratio were summarised as the median and observed range for each sequence type, measurement region and recorded form of cellular organisation.

Each measurement was linked to its cell body, cell group where identifiable, image field, culture code and environmental sample source. We plotted the selected cell body measurements together with the median of each image field and connected pairs of T7 image fields by culture code. These lines link two image-based observations; they do not represent a monitored morphological transition. Measurement sensitivity was assessed with endpoint limits of ±20 pixels for row-forming colonies of leaf-derived material and ±25 pixels for CCAH0166. These limits test the measurement convention and are neither confidence intervals nor independent microscope calibrations.

### Chloroplast marker comparison

The chloroplast 23S/UPA marker was analysed separately for CCAH0020, CCAH0026 and CCAH0177 together with four annotated chloroplast genome segments, using a 300-site matrix and a 288-site shared core under the HKY+F+I model. The tree and annotations are given in the supplementary material; this comparison covers only the three local representatives examined.

## RESULTS

### ITS2 sequence types and investigated material

The moss material yielded two sequence types, T4 and T5, from source Sample1, and the four culture codes from leaf sample A5 belonged to T7. Overall, the 14 culture codes represented seven ITS2 sequence types defined on the homologous window (Tables 1 and S1). The five previously published aquatic culture codes belonged to T1–T3; identical ITS sequences within the pairs CCAH0020–CCAH0024 and CCAH0026–CCAH0027 had already been reported by Luu et al. (2025). CCAH0166 added sequence type T6 from sample A7.

### Identification of strains from moss and leaves within a phylogenetic comparison framework

The 18S and ITS2 trees placed the seven representatives relative to the five external-collection strains and public sequences (Figs 1, 2; Table 2). The 18S tree had low resolution at species level. CCAH0020 paired with a record labelled *D. armatus* (PV156111.1; 87.7/69), but this placement does not decide its name, because the ITS2 AU test rejected placement of T2 in the armatus group (Table 3). The 18S sequence of CCAH0166 covered 440 of the 943 aligned positions. In the ITS2 tree, the broader group containing T4, T5, the *D. pleiomorphus* reference AY461363.1 and UTEX1590/1591 comprised nine terminals, with SH-aLRT/UFBoot support of 0/66; the node joining this group with *D. subspicatus* GB6 had support of 83/72, and the 98.1/91 value belongs to a more inclusive clade. Because the nine-terminal node was weakly supported, the identification of the two moss-derived sequence types as *D. pleiomorphus* was assessed from direct sequence and base-pair comparisons and from the provenance of the reference material.

**Fig. 1.**
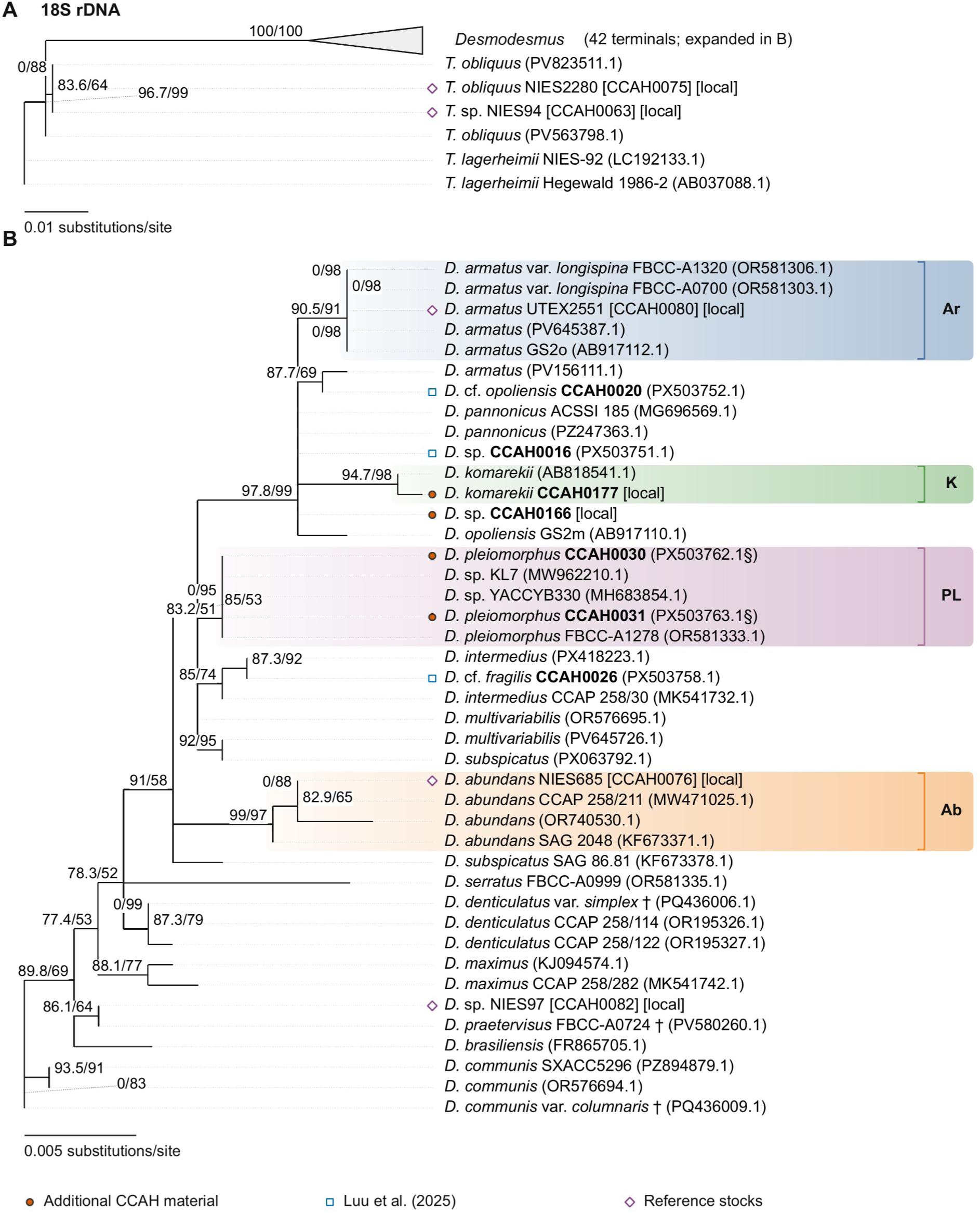
Maximum likelihood tree of 18S sequences (48 sequences, 943 sites; TNe+I), rooted for display with *Tetradesmus lagerheimii* LC192133.1. (A) Overview with 42 *Desmodesmus* terminals collapsed; (B) expanded view of that clade. Each panel has its own linear scale (substitutions per site). Node labels give SH-aLRT/UFBoot support (%) where at least one value is ≥70 or at selected reference nodes. Brackets mark reference-associated groups: Ar, armatus; K, komarekii; PL, pleiomorphus-associated assemblage; Ab, abundans. Orange circles, additional CCAH material; blue squares, material published by Luu et al. (2025); purple diamonds, reference strains. [local], sequence reconstructed from chromatograms; §, registered record associated with a reconstructed segment; †, reference associated with nomenclatural type material. The CCAH0166 sequence covers 440 of the 943 aligned positions.

**Fig. 2.**
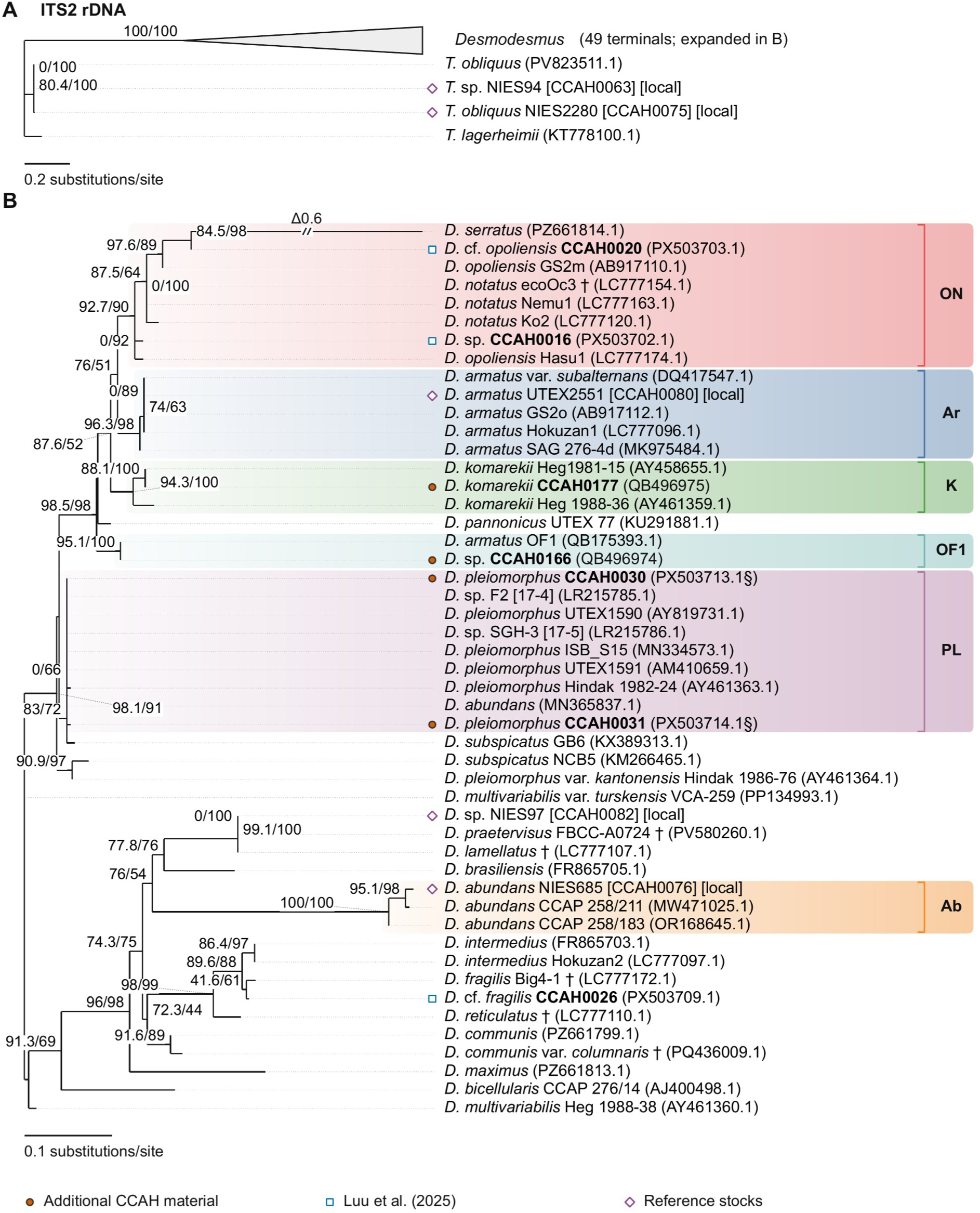
Maximum likelihood tree of ITS2 sequences (53 sequences, 240 sites; TIM2+F+G4) from the final unconstrained search, rooted for display with *Tetradesmus lagerheimii* KT778100.1. (A) Overview with 49 *Desmodesmus* terminals collapsed; (B) expanded view of that clade. Each panel has its own scale. The analysed ITS2 regions of CCAH0166 and CCAH0177 correspond to GenBank ITS records QB496974 and QB496975, respectively. Support (1000 SH-aLRT and 1000 ultrafast bootstrap replicates), symbols and annotations follow Fig. 1. OF1, OF1 reference group; ON, opoliensis–notatus reference complex. In panel B, the terminal branch of PZ661814.1 is shortened by 0.6 substitutions per site (double slashes; original length 0.8642, displayed 0.2642); all other branches follow the linear scale.

**Table 1.** Representative ITS2 sequence types and material sources.

| **Type** | **Representative** | **Source** | **Source code** | **Identification used** |
|---|---|---|---|---|
| T1 | CCAH0016 | Water | SP5 | *Desmodesmus* sp. (*D. opoliensis–D. notatus* complex) |
| T2 | CCAH0020 | Water | SP6; SP10 | *D.* cf. *opoliensis* (GS2m reference group) |
| T3 | CCAH0026 | Water | Sample5; SP12 | *D.* cf. *fragilis* |
| T4 | CCAH0030 | Moss | Sample1 | *D. pleiomorphus* |
| T5 | CCAH0031 | Moss | Sample1 | *D. pleiomorphus* |
| T6 | CCAH0166 | Leaf (*Ficus* sp.) | A7 | *Desmodesmus* sp. (OF1 reference group) |
| T7 | CCAH0177 | Leaf | A5 | *D. komarekii* |

Each distinct homologous ITS2 window was treated as an equally weighted unit. The notation cf. indicates that the material is close to the named species but its identification remains uncertain. Culture codes sharing a sequence type and their associated accession numbers are listed in Table S1.

**Table 2.** Data matrices and phylogenetic models.

| **Dataset** | **N** | **Site** | **Variable site** | **PI site** | **Model used** |
|---|---|---|---|---|---|
| Main 18S | 48 | 943 | 68 | 53 | TNe+I |
| Main ITS2 | 53 | 240 | 131 | 107 | TIM2+F+G4 |
| Unfiltered ITS2 | 53 | 259 | 135 | 110 | TIM2e+G4 |
| ITS2 excluding two redundant cultures | 51 | 240 | 131 | 107 | TIM2e+G4 |

N: number of sequences. PI: number of parsimony-informative sites. ModelFinder/BIC labelled the main ITS2 model as TIM2+G4; the model reported in the completed run was TIM2+F+G4, with empirical base frequencies. Support values are given as SH-aLRT/UFBoot (%).

**Table 3.** AU tests for three placement hypotheses.

| **Placement constraint** | **pAU (main matrix)** | **pAU (unfiltered matrix)** | **Interpretation** |
|---|---|---|---|
| CCAH0016 within the armatus group | 0.176 | 0.232 | Not rejected |
| CCAH0020 within the armatus group | 5.31×10<sup>−6</sup> | 0.000468 | Rejected in both matrices |
| CCAH0026 grouped with two intermedius references | 0.231 | 0.246 | Not rejected |

Both tests used TIM2+F+G4 and 10000 RELL replicates. Failure to reject a constraint does not confirm the species name implied by that constraint.

T7 and two *D. komarekii* references formed a separate group (94.3/100); the T7–AY458655.1 pair had support of 88.1/100, and the 18S relationship with AB818541.1 had support of 94.7/98. The complete ITSx-delimited ITS2 regions of CCAH0177, CCAH0178, CCAH0179 and CCAH0181 were 246 nt long, identical to one another and identical to AY458655.1. In the ITS2 tree, CCAH0166 paired with OF1 (QB175393.1; 95.1/100); their homologous windows matched at 242/242 sites, corresponding to positions 5–246 of the 248 nt HMM-delimited ITS2 region of CCAH0166. The chloroplast 23S/UPA comparison was available for three local representatives only: T2/CCAH0020 and T7/CCAH0177 formed a pair with support of 88.7/86 in the 300-site matrix and 88.2/93 in the 288-site core, whereas deeper relationships, including the position of T3/CCAH0026, differed between the two matrices (Supplementary Information, section S5; Fig. S4).

### Reassessment of five previously published aquatic culture codes

The AU test rejected placement of CCAH0020 in the selected *D. armatus* group in both the main and the unfiltered ITS2 matrices (pAU = 5.31 × 10⁻⁶ and 0.000468, respectively). The other two hypotheses were not rejected: placement of CCAH0016 in the *armatus* group gave pAU values of 0.176/0.232, and placement of CCAH0026 with two *D. intermedius* references gave 0.231/0.246 (Table 3).

Within the structural window, CCAH0020 showed 0 CBCs/3 hemi-CBCs against GS2m and 4 CBCs/7 hemi-CBCs against UTEX2551. CCAH0016 differed from Hasu1 and from *D. notatus* ecoOc3 by one CBC each and showed 2 CBCs/3 hemi-CBCs against UTEX2551. CCAH0026 showed 0 CBCs/2 hemi-CBCs against *D. fragilis* Big4-1 and 1 CBC/2 hemi-CBCs against either of the two references Hyo and Hokuzan2 (Table 4). Counted over the A/C/G/T positions shared by each pair in the same window alignment, CCAH0016 differed from Hasu1 at 4/237, from ecoOc3 at 6/237 and from UTEX2551 at 12/239 positions; CCAH0020 differed from GS2m at 6/241, from ecoOc3 at 11/237, from Hasu1 at 13/237 and from UTEX2551 at 22/239; and CCAH0026 differed from Big4-1 at 3/238 and from Hyo and Hokuzan2 at 5/238 each (Table S4). Comparisons involving the NIES/UTEX material are illustrated by base-pairing states and by the coverage of the corresponding sequence regions (Fig. 3).

**Fig. 3.**
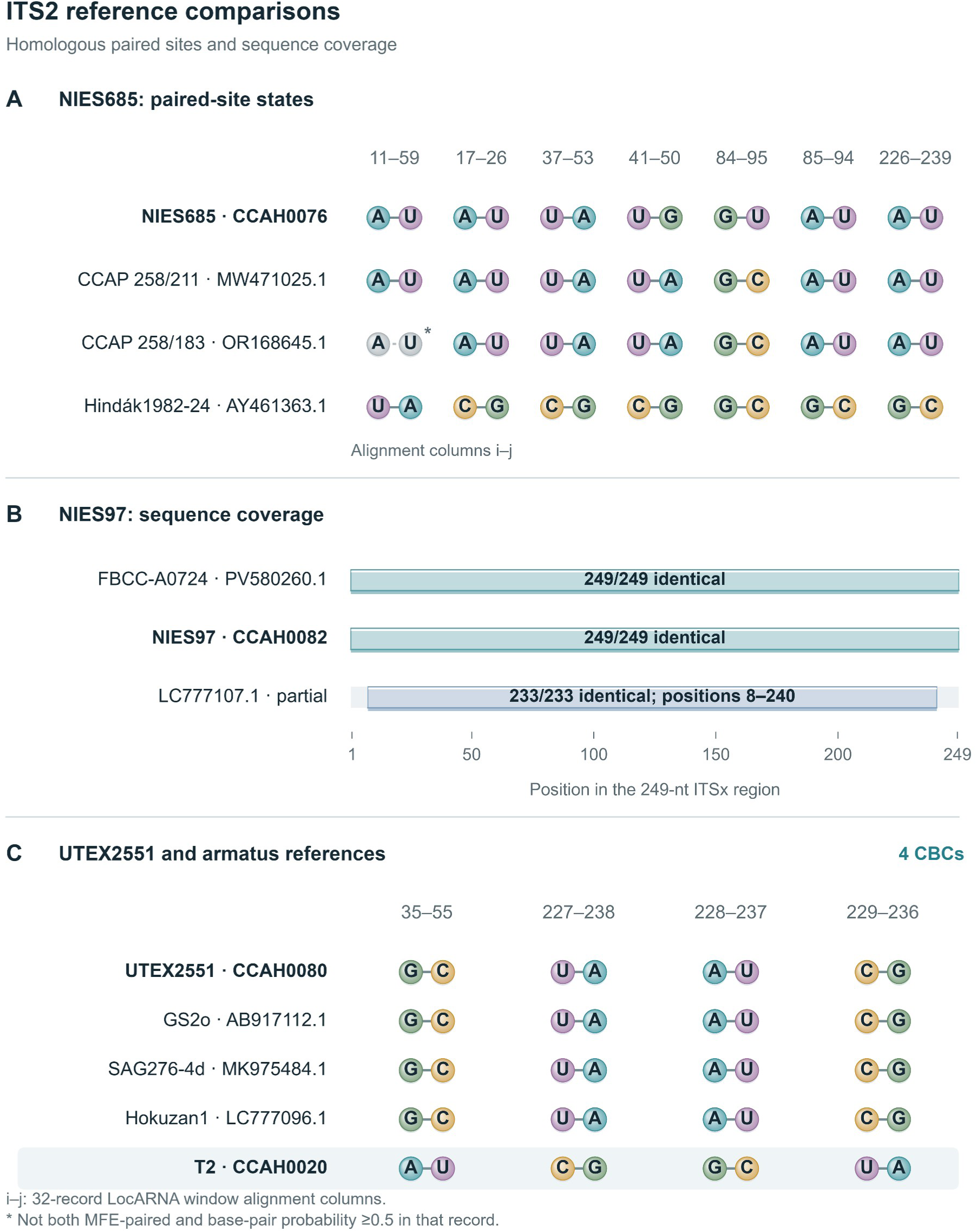
ITS2 comparisons involving external-collection cultures. (A) Base-pairing states at seven homologous column pairs in NIES685/CCAH0076, two *D. abundans* (Kirchner) Hegewald references and *D. pleiomorphus* AY461363.1; these include two eligible hemi-CBCs against MW471025.1 and five CBCs against AY461363.1. (B) Coverage of the 249 nt ITSx-delimited ITS2 region of PV580260.1: NIES97/CCAH0082 matched 249/249 nt, and the whole 233 nt segment of LC777107.1 matched positions 8–240. (C) Four CBC sites separating T2/CCAH0020 from UTEX2551/CCAH0080 and three *D. armatus* references. In A and C, i–j are column pairs in the 32-record LocARNA window alignment and nucleotide pairs are drawn schematically; asterisks mark positions that were not both MFE-paired and paired with probability ≥0.5 in that record. Predictions were made independently at 37 °C.

**Table 4.** Comparison of ITS2 base pairs in identification cases.

| **Representative / reference material** | **Eligible base pairs** | **Number of CBCs** | **Number of hemi-CBCs** |
|---|---|---|---|
| CCAH0016 / Hasu1 | 69 | 1 | 0 |
| CCAH0016 / notatus ecoOc3 | 69 | 1 | 0 |
| CCAH0016 / UTEX2551 | 68 | 2 | 3 |
| CCAH0020 / GS2m | 76 | 0 | 3 |
| CCAH0020 / UTEX2551 | 75 | 4 | 7 |
| CCAH0026 / fragilis Big4-1 | 74 | 0 | 2 |
| CCAH0026 / Hyo or Hokuzan2 | 75 | 1 | 2 |
| CCAH0166 / AY461363.1 | 74 | 1 | 4 |
| CCAH0166 / OF1 | 78 | 0 | 0 |

Base pairs were required to be present in both independent MFE predictions, have a base-pairing probability of ≥0.5 and meet the source-specific quality criteria. Counts were based on the 246-column window alignment of 32 records and the 239 nt GS2o/SAG segment. Results for the full sequence context region and the numbers of consistent base pairs are presented in the supplementary data.

For CCAH0020/CCAH0024, we used *D.* cf. *opoliensis* as a provisional comparison with GS2m, the nearest reference record (6/241 window positions; 0 CBCs). GS2m has not been verified as type material, and the opoliensis–notatus complex remains unresolved in this dataset. In the main tree, CCAH0020 was closest to PZ661814.1, a record deposited as *D. serratus* (isolate SXACC5453) that lies on a long terminal branch (84.5/98), and this pair grouped with GS2m (97.6/89). In the sensitivity search without PZ661814.1, CCAH0020 and GS2m formed a pair with support of 97.6/90. CCAH0016 was retained as *Desmodesmus* sp. in the opoliensis–notatus complex. For CCAH0026/CCAH0027, the pairing with the ex-holotype strain of *D. fragilis* had support of 41.6/61 and lay within a broader intermedius–fragilis group supported at 89.6/88. Without PZ661814, the pairing with *D. fragilis* was not recovered, whereas the group comprising CCAH0026, *D. fragilis*, Hokuzan2 and FR865703 was retained (89.8/92). The preference for *D. fragilis* rests on one predicted CBC difference (none against Big4-1, one against Hyo and Hokuzan2) and on 3 rather than 5 differing window positions; we therefore used *D.* cf. *fragilis* and regard the exact relationship with *D. fragilis* as unresolved. Table 5 separates the names published by Luu et al. (2025) from the current identifications, which retain their uncertainty.

**Table 5.** Names published by Luu et al. (2025) and current identification results.

| **Sequence type and corresponding codes** | **Name published by Luu et al. (2025)** | **Additional comparisons** | **Identification used** |
|---|---|---|---|
| T1 / CCAH0016 | *D. armatus* | Related to the opoliensis–notatus complex; the placement constraint within the armatus group was not rejected | *Desmodesmus* sp. (opoliensis–notatus complex) |
| T2 / CCAH0020; CCAH0024 | *D. armatus* | Placement within the armatus group was rejected; relationship with GS2m and CBC comparisons | *D.* cf. *opoliensis* (GS2m group) |
| T3 / CCAH0026; CCAH0027 | *D. intermedius* | The relationship with fragilis remains uncertain; placement with intermedius was not rejected | *D.* cf. *fragilis* |

Identical ITS sequences within each of the CCAH0020/CCAH0024 and CCAH0026/CCAH0027 pairs were reported by Luu et al. (2025). This table compares the use of taxonomic names; the GenBank labels associated with each accession are recorded separately in Table S8.

### Moss-derived sequence types and PL motif comparison with CCAH0166

The substitution distinguishing the two moss-derived sequence types was located at position 17 of the 240 nt window, corresponding to ITSx position 21. T4 had T in CCAH0030 and CCAH0034, and T5 had C in CCAH0031 and CCAH0033. Four pairs of Sanger reads confirmed this base, with QF = 55 in the forward reads of all four culture codes and reverse-read QR values of 45, 52, 52 and 61 for CCAH0030, CCAH0031, CCAH0033 and CCAH0034, respectively (Fig. S1). The two sequence types showed 0 CBCs/0 hemi-CBCs across 77 eligible base pairs. Against the *D. pleiomorphus* reference AY461363.1 (Hindák1982-24), which is annotated as type in its GenBank record, T4 and T5 had 76 and 77 eligible base pairs, respectively, both with 0 CBCs/0 hemi-CBCs. In a separate pairwise comparison across the entire 240 nt homologous window, T4 was identical to UTEX1590 at 240/240 nt, and T4 and T5 differed from AY461363.1 at one and two of the 240 comparable sites, respectively; this direct evidence supports the identification under the reference species concept used here.

CCAH0166 matched the complete PL motif GCCCTCCCAATCGGACTCACCTCCGA, as given in Table S1 of Nguyen et al. (2023), at all 26/26 nt. The motif lay at positions 74–99 of the HMM-delimited ITS2 region, corresponding to positions 70–95 of the homologous window and 405–430 of the forward AB1 read; the 26 bases had Phred scores of 46–61 (Fig. 4). The same motif was present in the two moss-derived sequence types T4/T5. In the selected panel of 53 records in the unfiltered ITS2 matrix, 14 carried the complete motif: the three local types T4, T5 and T6 and 11 reference records: five deposited as *D. pleiomorphus*, two as *Desmodesmus* sp., two as *D. subspicatus* (Chodat) Hegewald & Schmidt, one as *D. abundans* and one as *D. armatus* (OF1) (Table S5).

**Fig. 4.**
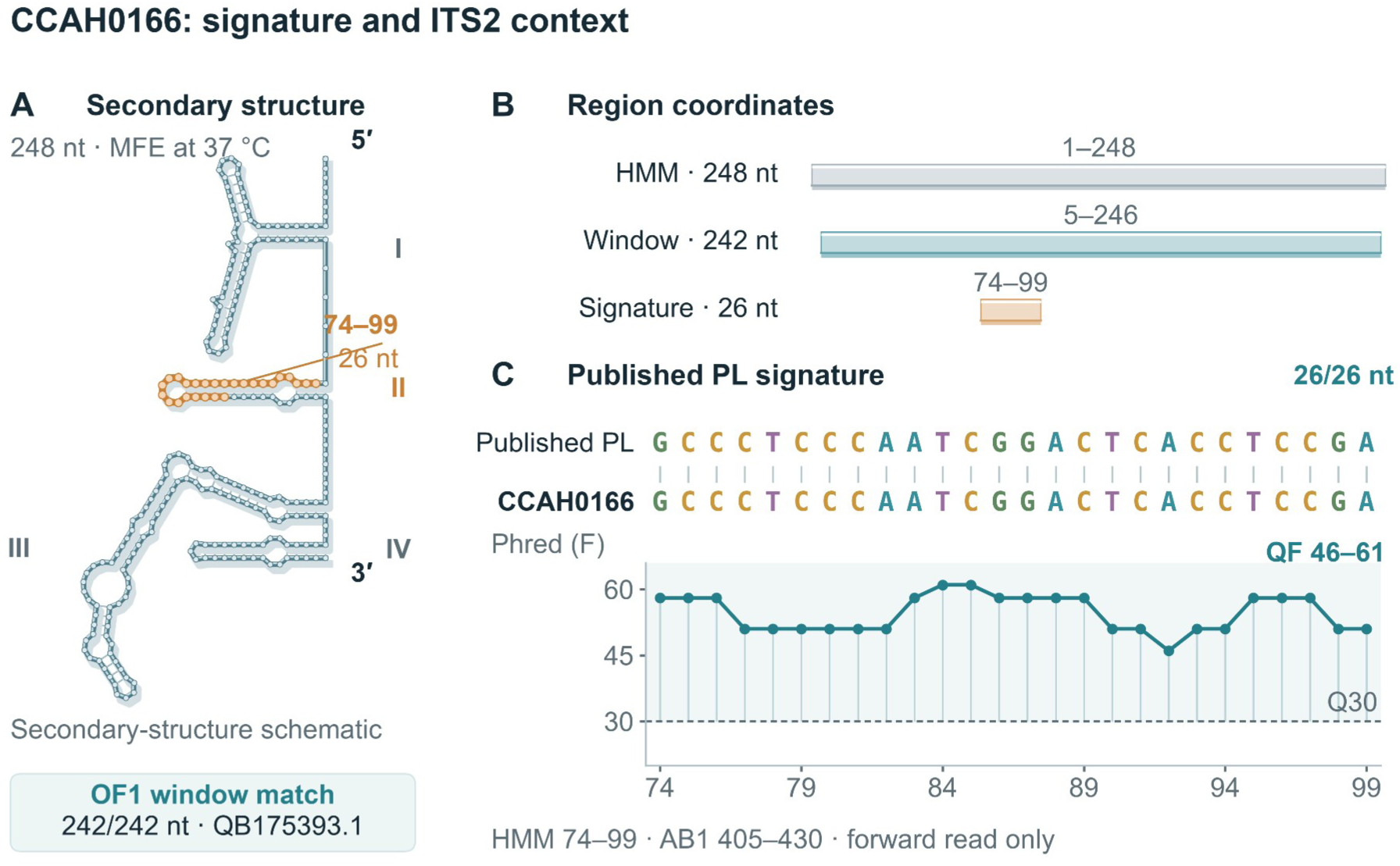
The complete published PL motif and the ITS2 region containing the motif in CCAH0166. (A) Secondary structure diagram of the 248 nt MFE model at 37 °C, with the 26 nt motif at HMM positions 74–99 highlighted in helix II. (B) The 248 nt region delimited by HMM, the 242 nt comparison window at positions 5–246 and the 26 nt motif. (C) The published motif, represented in DNA notation as GCCCTCCCAATCGGACTCACCTCCGA, matched CCAH0166 at 26/26 nt. The per-base plot shows forward-read Phred scores ranging from 46 to 61 and the Q30 threshold; these bases correspond to AB1 positions 405–430. The entire 242 nt window matched OF1 (QB175393.1) at 242/242 nt, and the ITS2 tree grouped CCAH0166 with OF1.

Despite carrying the motif, CCAH0166 had a 242 nt window identical to that of OF1, and the structural comparison gave 0 CBCs/0 hemi-CBCs across 78 eligible base pairs with OF1, compared with 1 CBC/4 hemi-CBCs across 74 eligible base pairs with *D. pleiomorphus* AY461363.1 (Table 4). Counted over the A/C/G/T positions shared by each pair in the 246-column LocARNA window alignment, T6 differed from T4 at 13/240, from T5 at 12/240 and from AY461363.1 at 14/240 positions (Table S4). These counts are separate from the 240-column phylogenetic matrix and from the 236-position core used for p-distances.

Direct comparisons of T6 with the two moss-derived types gave different CBC counts. At 37 °C, T4/T6 had 1 CBC and 3 hemi-CBCs (74 eligible pairs in the window and 76 in the context region), whereas T5/T6 had 0 CBCs and 4 hemi-CBCs (75 and 77 eligible pairs). When eligibility was required in both regions and at both temperatures, 73 and 74 eligible pairs remained, respectively, and the counts were unchanged. The CBC between T4 and T6 was a U–A to C–G change at LocARNA window columns 19/24 (per-sequence window positions 17/22; context columns 24/29, per-sequence context positions 21/26). This pair was present in the predicted MFE structures of both T4 and T6, with a base-pairing probability of ≥0.5, under all four conditions; in the window, the probabilities at 25 and 37 °C were 0.782 and 0.834 for T4 and 0.993 and 0.986 for T6. Window position 17 is the T/C site that separates T4 from T5. At the same columns T5 carried C and A: it shared the first base with T6, so only the second base differed, and both positions were unpaired in all four predicted T5 structures. The position pair therefore could not yield a CBC in the T5/T6 comparison and was not eligible; the four T5/T6 hemi-CBCs lay at other pairs. We retained CCAH0166 as *Desmodesmus* sp. in the OF1 reference group.

### Cell body shape and cellular organisation in the main dataset of 64 projections

In the 16 image fields of the main dataset, T4 and T5 occurred as row-forming colonies and T6 showed short rows of cells. For T7, four measurement regions without clearly visible four-cell rows contained separate cell bodies or small clusters, whereas four other image fields contained four-cell colonies arranged in rows (Fig. 5). Thin spines were visible at the poles of terminal cells in the illustrated T5 and T6 fields (Fig. 5B, C). Cellular organisation and cell body projections were recorded separately, and the measurements from each region are linked to the source images.

**Fig. 5.**
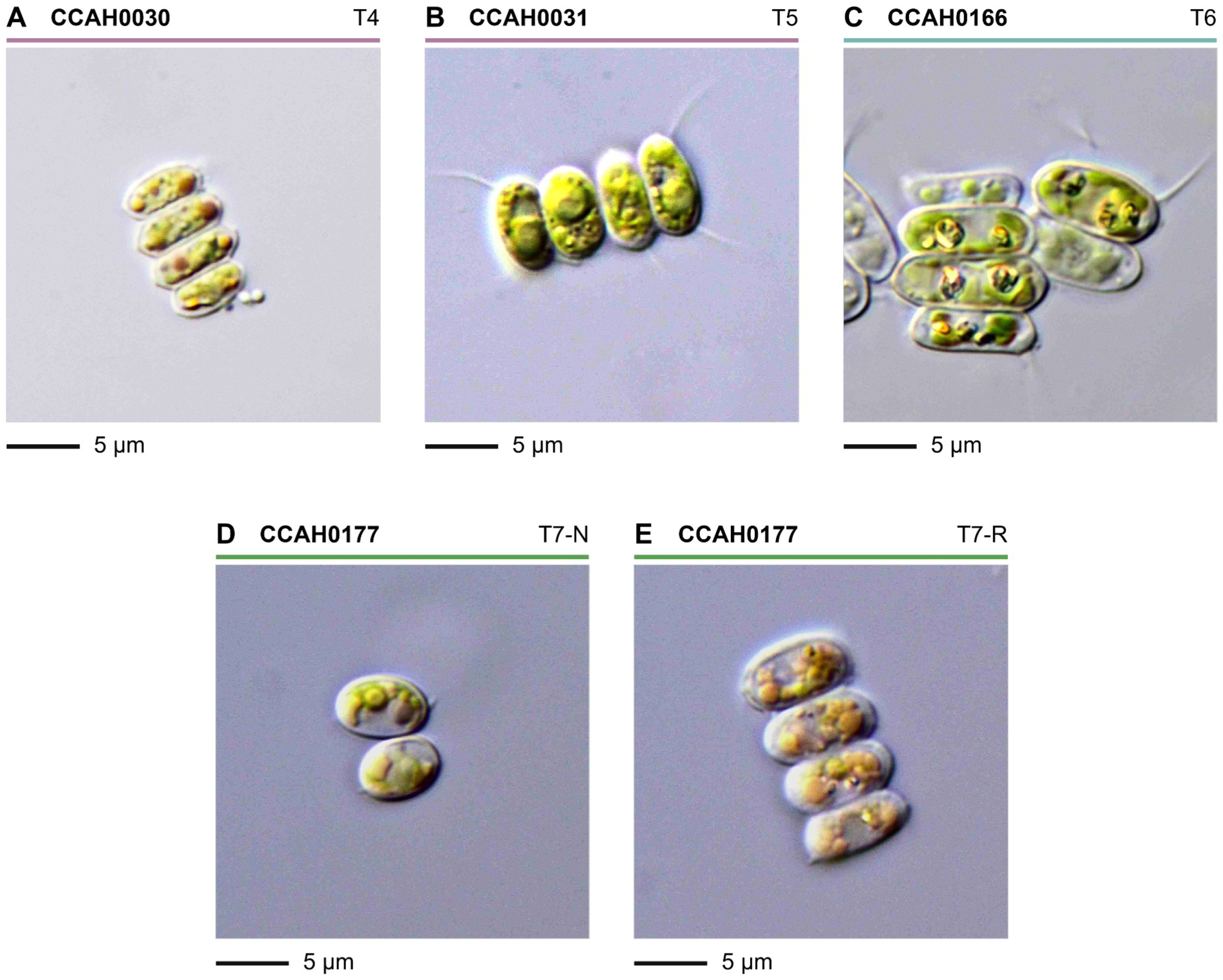
Light microscopy images representing the four ITS2 sequence types, shown at the same spatial scale, based on the scale bars of the original images. (A) T4/CCAH0030; (B) T5/CCAH0031; (C) T6/CCAH0166; (D) and (E) T7/CCAH0177 in an image field without clearly visible four-cell rows and an image field containing four-cell colonies arranged in rows, respectively. Scale bar: 5 µm. (D) and (E) represent two different image fields; (D) shows two of the three cell bodies measured in the entire image field.

The main dataset comprised 12 cell body projections from three image fields for T4, 20 from four image fields for T5 and four from one image field for T6. T7 contributed 12 projections from four regions without clearly visible four-cell rows and 16 projections from four image fields with four-cell rows. The median length-to-width ratios of these groups were 2.07, 2.15, 2.94, 1.23 and 1.83, respectively (Table 6). T7 cell bodies arranged in rows had length-to-width ratios of 1.21–2.21, overlapping the ranges of T4 and T5. Figure 6 shows the individual projection measurements and the median of each image field.

**Fig. 6.**
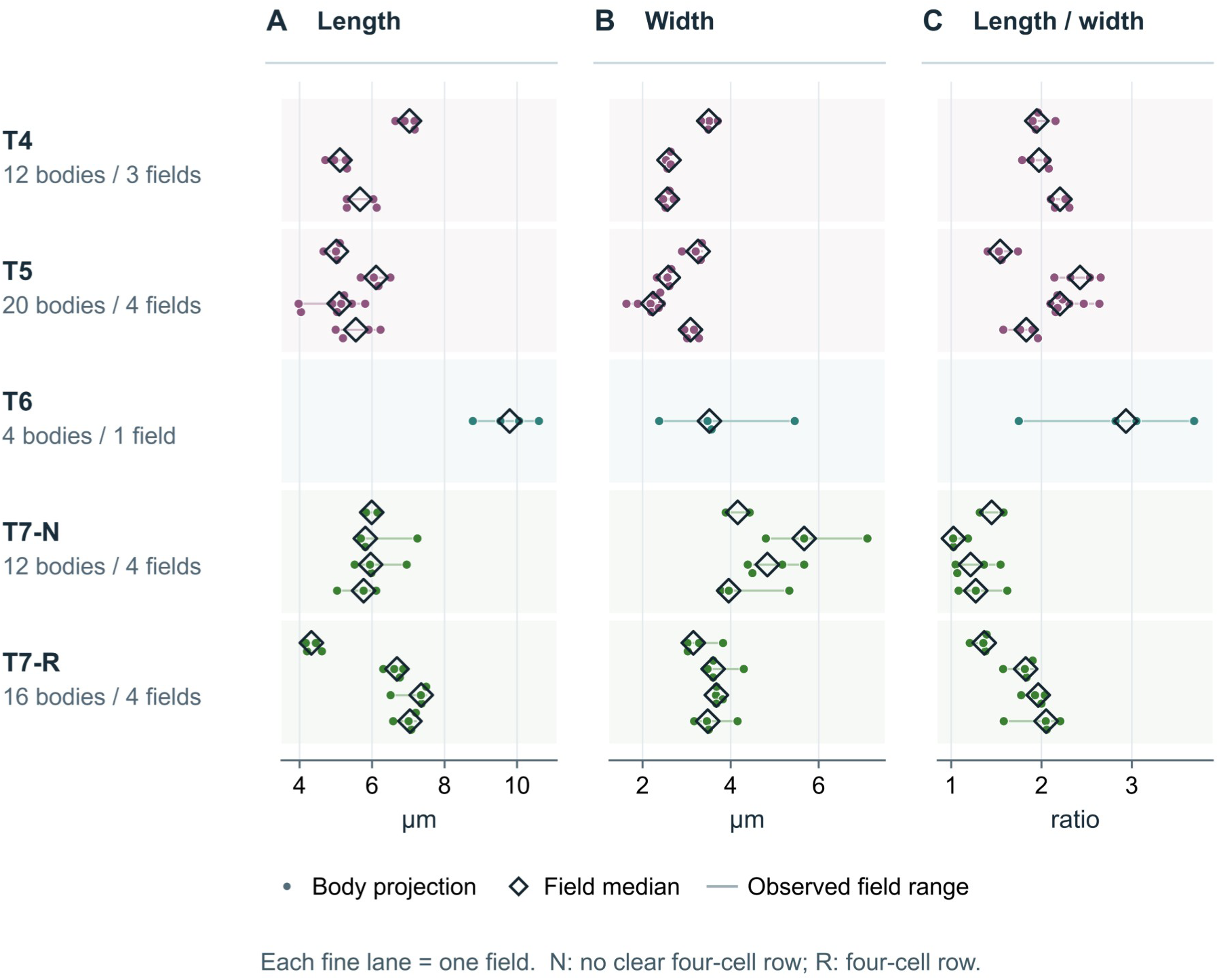
Cell body dimensions in the main dataset of 64 projections nested within 16 image fields. (A) Length; (B) width; (C) length-to-width ratio. Within each ITS2 sequence type and observed cellular arrangement, each horizontal lane represents one image field. Dots represent individual cell body projections, open diamonds represent image-field medians, and thin lines extend from the minimum to the maximum observed values within each image field. The numbers next to each group indicate the numbers of projections and image fields. Colours distinguish material corresponding to the PL (T4/T5), OF1 (T6) and K (T7) reference-associated groups. T4–T6 exhibited row-forming colonies in the measurement regions. T7-N indicates image fields without clearly visible four-cell rows, whereas T7-R indicates image fields containing four-cell rows. The order of image fields from top to bottom is listed in Figure_06_lane_crosswalk.xlsx in Supplementary Data.

**Table 6.** Dimensions of cell body projections in the main dataset.

| **Sequence type / Observed cellular organisation** | **Projections / Image fields** | **Length (µm)** | **Width (µm)** | **Length-to-width ratio** |
|---|---|---|---|---|
| T4 — Row-forming colonies | 12 / 3 | 5.67 (4.71–7.18) | 2.64 (2.47–3.71) | 2.07 (1.79–2.31) |
| T5 — Row-forming colonies | 20 / 4 | 5.18 (3.97–6.51) | 2.59 (1.64–3.35) | 2.15 (1.40–2.66) |
| T6 — Row-forming colonies | 4 / 1 | 9.80 (8.78–10.61) | 3.52 (2.38–5.46) | 2.94 (1.75–3.69) |
| T7 — No clearly visible four-cell rows | 12 / 4 | 5.89 (5.04–7.25) | 4.65 (3.77–7.10) | 1.23 (1.02–1.62) |
| T7 — Row-forming colonies | 16 / 4 | 6.69 (4.17–7.50) | 3.60 (3.02–4.30) | 1.83 (1.21–2.21) |

Values are presented as the median (minimum–maximum) of the selected cell body projections. Cellular organisation describes only the measurement region. The projections were grouped by image field and culture code. T5 comprised 20 projections from four image fields after excluding four projections from an exported image of CCAH0033 whose image geometry had not been verified.

For each T7 culture code, one image field without clearly visible four-cell rows (N) and one field containing four-cell rows (R) were measured. The median length-to-width ratio was higher in R than in N for CCAH0177 (1.27 to 2.05), CCAH0178 (1.22 to 1.96) and CCAH0179 (1.03 to 1.83), and lower for CCAH0181 (1.45 to 1.37), whose N field contained only two projections. The median length of CCAH0181 was also lower in the R field. The four culture codes share identical ITS2 regions and come from one leaf sample; they are not environmental replicates or a time series, and each pair includes only one selected image field per observed cellular arrangement. Values and numbers of projections are given in Table S6 and Fig. 7.

**Fig. 7.**
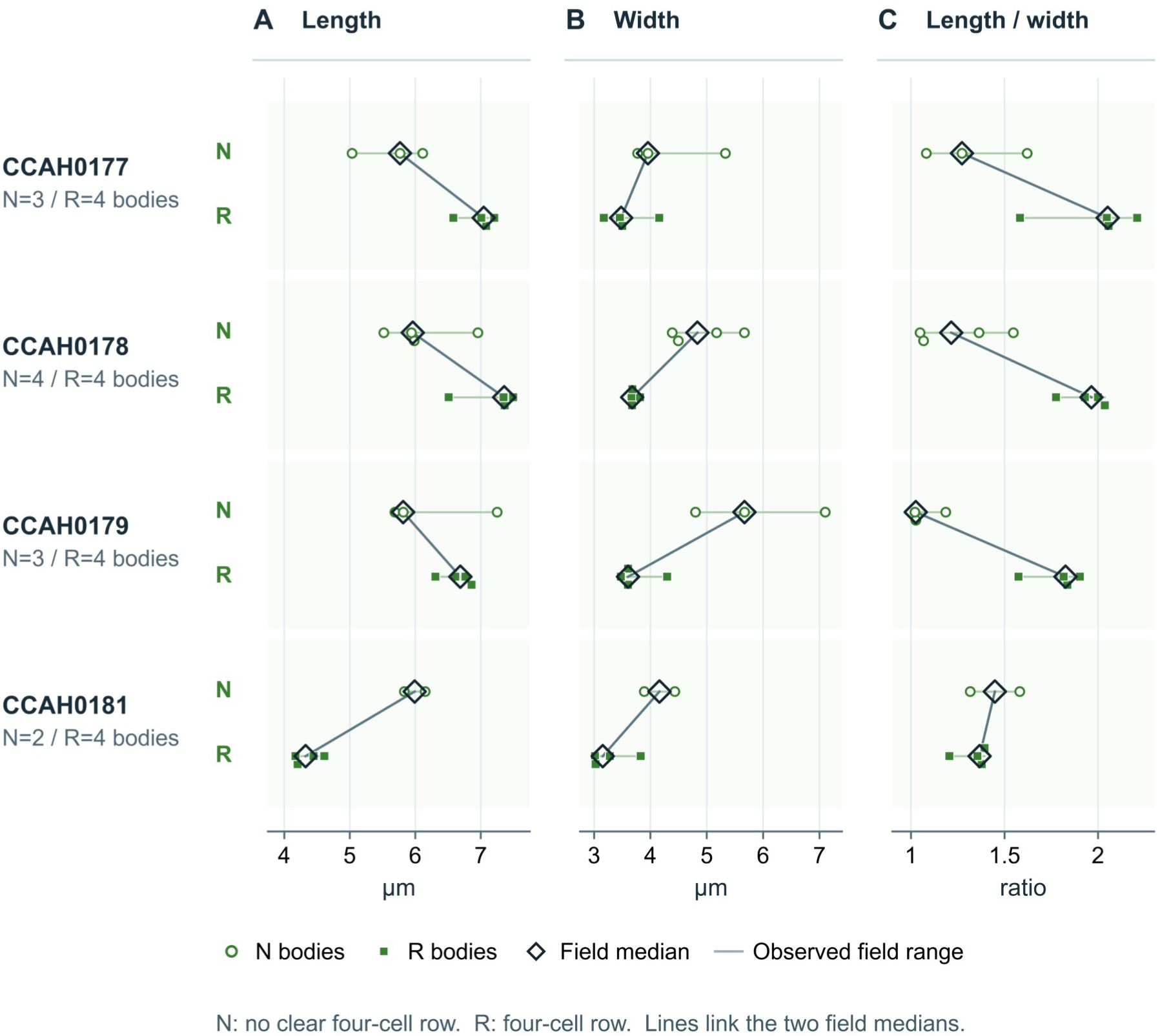
Comparison of two selected image fields for each culture code of ITS2 sequence type T7: CCAH0177, CCAH0178, CCAH0179 and CCAH0181. The figure includes 28 cell body projections nested within eight image fields. (A) Length; (B) width; (C) length-to-width ratio. Each row corresponds to one culture code and includes one image field N without clearly visible four-cell rows and one image field R containing four-cell rows. Circles and squares represent individual cell body projections in image fields N and R, respectively; open diamonds represent image-field medians. Thin horizontal lines span the observed range within each image field, whereas diagonal lines connect the two image-field medians of the same culture code. The numbers next to each culture code indicate the numbers of cell bodies in fields N and R. All four culture codes share identical complete 246 nt ITS2 regions and originate from the same leaf sample.

### Annotated taxonomic list

The six entries below cover the seven ITS2 sequence types in Table 1. The material examined is maintained at the Institute of Applied Research and Technology Transfer HUFI, HUIT. Culture codes sharing an ITS2 sequence type are listed together and are not treated as independent environmental replicates. Names applied to the material follow the reference species concepts evaluated in this study. Light-microscopy notes describe only the illustrated fields; characters not discernible in these images are not treated as absent.

#### Desmodesmus pleiomorphus

Material examined: CCAH0030 and CCAH0034 (T4) and CCAH0031 and CCAH0033 (T5), isolated from moss Sample1 at An Thoi Dong. Registered 18S/ITS sequence pairs: PX503762.1/PX503713.1 (CCAH0030), PX503763.1/PX503714.1 (CCAH0031), PX503765.1/PX503716.1 (CCAH0033) and PX503766.1/PX503717.1 (CCAH0034); the two CCAH0034 records carry the name *Desmodesmus* sp. in GenBank. Light microscopy: in the illustrated fields, four elongate cells lie side by side in a row; thin spines are visible at the poles of the terminal cells in T5 (Fig. 5B) but are not discernible in the illustrated T4 field (Fig. 5A). Taxonomic remarks: The two sequence types differ by a single T/C substitution supported by both read directions. Direct comparisons with UTEX1590 and with the reference AY461363.1 support this identification under the reference species concept used here, although support for the broader PL node remains weak (Fig. 2; Table 4). Figures 5 and 6 show the row-forming colonies and the measured cell body projections.

#### Desmodesmus komarekii

Material examined: CCAH0177, CCAH0178, CCAH0179 and CCAH0181 (T7), isolated from leaf sample A5 of *Tamarindus indica* at Dan Xay. Light microscopy: some fields show separate, ellipsoid to nearly spherical cell bodies or small clusters (Figs 5D, S3A–D), and others show four ellipsoid cells with rounded poles arranged side by side in a row (Figs 5E, S3E–G); spines are not discernible in the illustrated fields. Taxonomic remarks: The four culture codes share an identical complete 246 nt ITS2 region that matches the *D. komarekii* references; the three-terminal group has support of 94.3/100. Twenty-eight cell body projections from eight selected image fields record separate cell bodies or small clusters and four-cell rows (Figs 5–7; Table S6). These observations do not establish a developmental transition or genome-wide identity.

### *Desmodesmus sp.* within the opoliensis–notatus complex

Material examined: CCAH0016 (T1), from water sample SP5; 18S PX503751.1 and ITS PX503702.1. Taxonomic remarks: The placement test did not resolve the earlier identification as *D. armatus*, because the tested constraint was not rejected. The nearest reference records are Hasu1 (4/237 window positions; 1 CBC) and *D. notatus* ecoOc3 (6/237; 1 CBC), whereas UTEX2551 differs at 12/239 positions with 2 CBCs. These relationships support keeping this strain as sp. in the opoliensis–notatus complex (Figs 1, 2; Tables 3–5; Table S4).

#### *Desmodesmus* cf. *opoliensis*

Material examined: CCAH0020 and CCAH0024 (T2), from water samples SP6 and SP10; representative 18S sequence PX503752.1 and ITS sequence PX503703.1. Taxonomic remarks: The tested placement in the armatus group was rejected in both ITS2 matrices. The nearest reference record is GS2m (6/241 window positions; 0 CBCs/3 hemi-CBCs), which has not been verified as type material; cf. opoliensis is therefore a provisional comparison within the unresolved opoliensis–notatus complex. The pairing with GS2m was retained (97.6/90) when the long-branch record PZ661814 (deposited as *D. serratus*) was removed. Rejection of the armatus placement by the AU test does not, by itself, establish an alternative name (Fig. 2; Tables 3–5; Table S4).

#### *Desmodesmus* cf. *fragilis*

Material examined: CCAH0026 and CCAH0027 (T3), from water samples Sample5 and SP12; representative 18S sequence PX503758.1 and ITS sequence PX503709.1. Taxonomic remarks: The nearest record is the ex-holotype strain of *D. fragilis*, Big4-1 (3/238 window positions; 0 CBCs), compared with 5/238 positions and one CBC for the *D. intermedius* records Hyo and Hokuzan2; the preference for *D. fragilis* therefore rests on one predicted CBC difference. The pairing with Big4-1 had weak support (41.6/61) and was not recovered when PZ661814 was removed, although the broader group with *D. fragilis* and the two *D. intermedius* references Hokuzan2 and FR865703 was retained (89.8/92). Placement with *D. intermedius* was not rejected. The notation cf. retains the uncertainty of the comparison with reference material (Fig. 2; Tables 3–5; Table S4).

### *Desmodesmus* sp. sharing the ITS2 window of isolate OF1

Material examined: CCAH0166 (T6), isolated from *Ficus* sp. leaf sample A7; collection date not provided; the analysed sequence was reconstructed from the original chromatograms. Light microscopy: in the illustrated field, elongate cells lie side by side in a short row, other cells overlap the row, and thin spines are visible at the poles of terminal cells (Fig. 5C). Taxonomic remarks: The complete PL motif lies within a 242 nt ITS2 window identical to that of OF1 (QB175393.1), and this pair has support of 95.1/100. The window differs from T4, T5 and *D. pleiomorphus* AY461363.1 at 13, 12 and 14 of 240 shared positions, respectively (Table S4). Identification at species level remains uncertain. Short cell rows and four cell body projections measured in one image field are documented in Figs 4–6.

## DISCUSSION

### Identification of the moss- and leaf-derived strains

The moss-derived sequence types were consistent with *D. pleiomorphus*, and the A5-derived type matched the ITS2 region of a *D. komarekii* reference. These names rest on ITS2 identity or near-identity with reference records and on the provenance of those records. The light-microscopy observations were recorded alongside them but did not by themselves discriminate the names: in the A5-derived material, one ITS2 sequence type was associated both with separate cell bodies or small clusters and with four-cell rows, and the dimensions of cell bodies in rows, including their length-to-width ratios, overlapped those of the moss-derived types. When these cultures are identified from light micrographs, cell body shape and cellular organisation therefore both need to be considered. CCAH0166 and the five previously published aquatic strains served as comparators for the motif and for sequence and base-pair relationships. Relative to Luu et al. (2025), the additions are the moss- and leaf-derived strains (including CCAH0166), the 64 cell body projections nested within 16 image fields and the structural comparisons in the PL-motif case. Table S9 separates these additions from what that study had already reported for the five water-derived culture codes and the five external-collection strains (CCAH0063, CCAH0075, CCAH0076, CCAH0080 and CCAH0082). Surveys of tropical leaves and temperate moss have recorded microalgae on plant substrates, although they differed in taxonomic scope and sampling method (Szczepocka et al., 2024; Zhu et al., 2018). Because the sequences and images of each strain are tied to its provenance record, the correspondences and mismatches discussed below refer to identified cultures rather than to communities.

### The PL motif and CBC eligibility

The two moss-derived sequence types differed at one T/C site confirmed in both read directions, and the T4/T5 comparison recorded no CBC or hemi-CBC. Both types remain consistent with the *D. pleiomorphus* concept represented by published reference material (Hegewald et al., 2002, 2005). They came from a single moss sample, and the difference reported here is between the consensus sequences obtained. The same site nonetheless changed the comparison with T6. At the homologous position pair, T4 carried U–A, T5 carried C–A and T6 carried C–G. Between T4 and T6 both bases differed, and the pair was present in the predicted MFE structures of both, so it was scored as a CBC. Between T5 and T6 only one base differed (A versus G), so this pair could not have contributed a CBC under any eligibility rule; C–A is also not a permitted pair in the prediction model, and the two positions were unpaired in all four T5 predictions. The difference between one CBC and none therefore follows from the sequences themselves, not from the eligibility filter, and it is not evidence about an evolutionary mechanism or about species boundaries.

CCAH0166 carries the complete PL motif, and its 242 nt window is identical to that of OF1 (QB175393.1). OF1 is a public GenBank record labelled *D. armatus*, from an isolate collected in 2023 at Kirazli Pond, Erzurum, Turkey, and linked to an unpublished study; we found no independent identification of this lineage and did not treat its database label as a species identification. The 26 nt motif of CCAH0166 matches the feature proposed by Nguyen et al. (2023) and rests on high-quality forward-read base calls, and the same motif occurs in T4 and T5. The ITS2 window and base-pairing pattern of CCAH0166, however, agree more closely with OF1 than with the *D. pleiomorphus* reference AY461363.1, from which it differs at 14 of 240 window positions and by one CBC; against the moss-derived types it differs from T4 at 13 positions with one CBC and from T5 at 12 positions with none, for the reasons set out above. In the selected 53-record panel, the complete motif also occurred in records deposited as *D. subspicatus*, *D. abundans* and *Desmodesmus* sp., besides those labelled *D. pleiomorphus* and OF1 (Table S5). Because these deposited names have not all been checked against reference material, the panel shows where the motif occurs among the selected records, not how specific it is. In this material, therefore, presence of the motif did not by itself assign a name. This is a local example: we did not test the specificity of the motif across GenBank, and the observation does not show that the motif fails as a signature in general. OF1 itself has not been established independently as a species distinct from *D. pleiomorphus*. The external-collection strains further illustrate how strain names, sequence relationships and nomenclatural type material can diverge. The NIES685 culture as currently maintained grouped with the *D. abundans* references, apart from the pleiomorphus group that contains several database labels. The sequence stored under NIES97 matched a segment of an epitype-associated reference of *D. praetervisus* (Chodat) Jang, Cho, Kim, Lee, Nam & Lee, whereas the collection catalogue lists the strain as *D. serratus*; Lee et al. (2026) clarified the provenance of the epitype. These comparisons guided the choice of reference material but do not establish nomenclatural synonymy among all names in the catalogue.

### Cell body shape and cellular organisation in the selected image fields

In T7, cell bodies in regions without clearly visible four-cell rows had a median length-to-width ratio of 1.23, and cell bodies arranged in rows had a median of 1.83, with a range (1.21 –2.21) overlapping those of T4 (1.79–2.31) and T5 (1.40–2.66). Within this image set, cell body shape alone did not separate the sequence types examined.

Within T7, the paired image fields document both forms of cellular organisation in each culture code (Fig. 7; Table S6), but with one selected field per form and code they do not establish a consistent change in cell body shape between the forms. The four codes share identical ITS2 regions and come from leaf sample A5; identical ITS2 does not show that they derive from one clonal lineage, and clonal origin was not recorded.

Cell body and colony forms of *D. komarekii* have been reported in plant-associated material. Hanagata et al. (1996) described bark-derived material with a *Chlorella*-like morphology and observed colonies in AW-2 after 0.5% glucose was added to BBM. Chung et al. (2018) treated *D. komarekii* and *D. opoliensis* with IAA and reported shifts in the proportions of single cells and colonies, which were reversible after transfer to another medium. Those studies tested responses experimentally; the CCAH image fields record the morphological variation seen in the cultures as currently maintained.

Shubert et al. (2014) combined aquatic surveys with cultures of *D. abundans* CCAP258/299 in filtered water and in media of different composition, examining the cultures after 72 h and six days. Colony organisation, separate cell bodies and spines changed in the same material under defined conditions. The images selected in the present study describe morphology but do not establish the causes of the variation observed.

Identical ITS2 sequences also do not rule out differences that this marker does not capture. Jang et al. (2025) described CCAP258/114 and FBCC-A0719 in the *denticulatus* group, which share identical ITS2 sequences and 18S exons but differ in ITS1, introns and ultrastructure. Differences seen in images of strains with a shared barcode should not, therefore, all be attributed to phenotypic plasticity. For T7, the link between images and ITS2 is established; other genomic regions, cell wall ornamentation and the mechanisms behind the observed forms need separate study.

Earlier morphological observations recorded colonies with spines at both ends in CCAH0016, groups of two to four cells with short spines in CCAH0020/CCAH0024 and different cell arrangements in CCAH0026/CCAH0027 (Luu et al., 2025). The published length ranges follow the measurement conventions of that study, whereas the 64 cell body measurements reported here rest on scale bars and the projection criteria described above. Ranges obtained by different procedures do not by themselves establish differences in growth, species boundaries or effects linked to sample source.

### Reassessment of five previously published aquatic culture codes

Luu et al. (2025) published morphological observations and ITS/18S sequences for the aquatic material and noted identical ITS sequences within two pairs of culture codes. CCAH0020 gives the clearest evidence against the tested armatus placement: the AU results agree between the two matrices, and four CBCs separate this sequence type from UTEX2551, although both analyses draw on the same ITS2 region. Its relationship with GS2m, which was retained (97.6/90) when the long-branch record PZ661814, labelled *D. serratus*, was removed, points to an affinity with *D. opoliensis*; cf. keeps the remaining uncertainty visible, and rejection of the armatus placement does not by itself establish the alternative name. Results for CCAH0016 and CCAH0026 are less conclusive; for CCAH0026, the pairing with *D. fragilis* was not recovered without PZ661814. The notations sp. and cf. reflect the combined evidence in each case.

These results change how differences among the earlier aquatic cultures should be read. CCAH0016 and CCAH0020 differed at 16 of 236 sites in the shared comparison core, yet both had been identified as *D. armatus*. The published labels alone cannot justify treating this distance as variation within *D. armatus*. Conversely, failure to reject the *armatus* constraint for CCAH0016 or the *intermedius* constraint for CCAH0026 does not confirm those identifications. We assessed each case against reference material of traceable provenance rather than against a single percentage-distance threshold applied to all material.

Within the *notatus*–*opoliensis* complex, Demura (2024) reported between-group differences of 2.11–3.38%, overlapping the 0.42–3.38% range among samples without CBCs. Such cases show why sequence and structural data need to be interpreted alongside material linked to nomenclatural types. A CBC marks a change at homologous paired positions under the stated prediction conditions; it does not replace taxonomic assessment in every case (Müller et al., 2007; Wolf et al., 2013).

### Study limitations

The seven ITS2 sequence types describe only the material examined, which was not a random sample of a population. The moss-derived material came from Sample1, and the leaf-derived material came from samples A5 and A7; the aquatic material differed in origin and collection time. Because cultivation selects which microalgae are recovered, the numbers of sequence types and the distances among them do not estimate natural species richness, habitat preference or environmental effects. Recovery in culture shows that the strains were present in the moss and leaf samples; it does not show whether they grow on these substrates, how abundant they are there, or whether the substrate affects their form. For the five previously published aquatic culture codes, the published sampling date (October 2023; 26 October 2023 in the public records) differs from the date in the compiled collection registry (10 March 2023), and the two sampling sites of the earlier study have not been matched one-to-one with the five source codes; this discrepancy remains unresolved. Coordinates are not given for leaf sample A5 because the recorded values duplicate those of the moss sample and have not been verified. These records were not used to define additional independent sampling sites.

18S and ITS2 lie in the linked nuclear rDNA cluster, and Sanger consensus sequences cannot phase or quantify all intragenomic variants. The plastid UPA comparison covered only three local representatives, none of them from moss, and its deeper relationships differed between the 300-site and 288-site matrices; it therefore neither confirms species names nor provides independent support for every strain. ITS2 structures and base-pair comparisons are predictions based on homologous regions and eligibility criteria, and the absence of CBCs is not sufficient to show that strains belong to the same species. Uncertain identifications keep cf. or sp., and failure to reject a placement constraint in the AU tests is not treated as confirming a name. Complete DNA extraction and PCR records exist only for the three initial moss-derived culture codes. The additional local material and the external-collection strains are documented by AB1 files and verifiable base-level supporting evidence; they were not assigned to a single experimental batch.

The images are selected fields of cultured material, with unequal numbers of image fields and cell bodies. Two-dimensional projections, the choice of cell bodies, culture age and imaging conditions all limit comparison. Neither cell bodies nor image fields are independent replicates of environmental sources, so pooled medians summarise the selected projections rather than estimate values for a population or a sample source. Paired image fields, and the lines linking them in Fig. 7, are not time series, and regions without visible rows were not interpreted as unicellular stages; the row classification of one CCAH0181 field is uncertain. T6 was represented by a single image field in the main dataset, measured on an exported image whose native geometry has not been located; its four projections are retained subject to this condition. The 64-projection dataset excludes four projections from an exported CCAH0033 image whose spatial scale was not verified, but this exclusion does not substitute for independent optical calibration of all images. Dimensions in micrometres depend on the scale bar of each source image, and length-to-width ratios are insensitive to a uniform scale error but not to anisotropic distortion of image geometry. The study lacks diagnostic ultrastructure from scanning electron microscopy (SEM) and time-course observations of the same lineage, so the images establish neither the mechanisms of phenotypic plasticity nor genome-wide identity. The available imaging records do not specify the microscope and camera models, illumination, specimen preparation, or whether the images were taken at comparable culture ages and under comparable growth conditions.

## CONCLUSIONS

*Desmodesmus* strains isolated from moss and leaves in Can Gio were identified from nuclear rDNA compared with reference material of documented provenance: the two moss-derived sequence types are consistent with *D. pleiomorphus*, and the A5-derived type matches a *D. komarekii* reference. Light-microscopy observations were recorded alongside these identifications but did not discriminate them. In the 64 cell body projections from 16 selected image fields, length-to-width ratios overlapped among some sequence types. The PL motif occurred in the moss-derived types and in the OF1-associated type T6, which is identical to OF1 across the ITS2 window and differs from the *D. pleiomorphus* reference by one CBC; in this material, the motif did not assign a name on its own. The single T/C site separating the moss-derived types also changed their comparison with T6: at this position pair both bases differed between T4 and T6, giving one CBC, whereas T5 and T6 differed at one base only and the pair was not predicted to form in T5. For the aquatic strains published by Luu et al. (2025), evidence against the tested armatus placement was clearest for CCAH0020/CCAH0024, and uncertain identifications kept their qualifiers. Species boundaries in the unresolved groups, the specificity of the PL motif beyond this material, environmental effects and the causes of morphological variation still require further evidence.

## Data availability

Public nuclear rDNA records used in this study are listed with their accession versions in Table S1, together with their relationship to the sequence segments reconstructed from chromatograms; they comprise the 18S/ITS records of CCAH0016, CCAH0020, CCAH0024, CCAH0026, CCAH0027, CCAH0030, CCAH0031, CCAH0033 and CCAH0034. The newly deposited ITS sequences of CCAH0166, CCAH0177, CCAH0178, CCAH0179 and CCAH0181 were assigned GenBank accessions QB496974, QB496975, QB496976, QB496977 and QB496978, respectively (Table S1). These records are 595, 566, 586, 555 and 587 nt long and comprise partial ITS1, complete 5.8S and ITS2, and partial LSU. Their ITS2 regions are identical to those used in the analyses; the deposited sequences and the accession crosswalk are included in the Supplementary Data archive. Where they are not already public, other sequences reconstructed from chromatograms, including 18S segments of local strains, segments of external-collection strains and chloroplast 23S/UPA segments, are provided with their original reads in the Supplementary Data archive. The CCAH collection is maintained at the Institute of Applied Research and Technology Transfer HUFI, Ho Chi Minh City University of Industry and Trade (HUIT), Vietnam.

Supplementary Information presents sequence provenance, sample-source history, additional comparisons and image-linked measurements. The Supplementary Data archive contains the supporting data: input sequences and original reads, original micrographs, source quality records and coordinates, sequence alignments, phylogenetic trees and topology-test results, ITS2 structural comparisons, the 53-record PL motif scan, the main dataset of 64 cell body projections and reproducibility code. A cross-reference table linking strains, sequence types and images, together with original strain identifiers, file names and file inventories, connects the results to the source data. The Supplementary Data archive also provides portable scoring code for the saved structural predictions, recovered intermediate data from the boundary analysis, figure-generation code, snapshots of the six previously updated public GenBank records of CCAH0030, CCAH0031 and CCAH0033 (organism name changed to *D. pleiomorphus* on 11–13 November 2026) and a revision overlay comparing the analysed input sequences with the current public records. Distance summaries by sample source from an earlier version are retained in the archive as raw outputs and are not used for inference. Original data files are retained unchanged in the Supplementary Data archive.

## Declaration of generative AI and AI-assisted technologies in the manuscript preparation process

AI tools were used to assist with English-language checking and formatting the manuscript according to the journal’s requirements. No generative AI tool was used to create or alter the microscopy images or other primary research data. The authors take full responsibility for the content of this article.

## Supporting information

Supplementary data: Excel tables, sequences and reproducibility files

