## Supplementary information: Tables S1-S9 and Figures S1-S7 for "Phylogeny and taxonomic affinities of *Desmodesmus* (Chlorophyceae) from moss and leaf samples in the Can Gio mangrove landscape, Vietnam"

##### S1 ITS2 types, culture identifiers and sequence sources

Seven representatives were selected from 14 culture identifiers using homologous ITS2 windows. Table S1 lists the four-digit identifiers, ITS2 types, associated accessions and input evidence. Strain strings submitted to GenBank are retained in the source data. Collapsing sequences into ITS2 types does not establish whole-genome identity or clonality. Public NCBI records checked on 13 November 2026 identify all six records for CCAH0030 (PX503762.1, PX503713.1), CCAH0031 (PX503763.1, PX503714.1) and CCAH0033 (PX503765.1, PX503716.1) as *Desmodesmus pleiomorphus*. Their accession versions and sequences were unchanged. The two records for CCAH0034 (PX503766.1, PX503717.1) carried the organism name *Desmodesmus* sp. when checked on 10 December 2026. This update concerns those six deposited records; the chromatogram-derived analysis segments remain distinguished by §.

Table S1. Culture identifiers, ITS2 types and links to nuclear sequences

| Display identifier | Type | 18S | ITS | Observed input evidence |
| --- | --- | --- | --- | --- |
| CCAH0016 | T1 | PX503751.1 | PX503702.1 | Versioned public sequences |
| CCAH0020 | T2 | PX503752.1 | PX503703.1 | Versioned public sequences |
| CCAH0024 | T2 | PX503756.1 | PX503707.1 | Versioned public sequences |
| CCAH0026 | T3 | PX503758.1 | PX503709.1 | Versioned public sequences |
| CCAH0027 | T3 | PX503759.1 | PX503710.1 | Versioned public sequences |
| CCAH0030 | T4 | PX503762.1 § | PX503713.1 § | Original bidirectional reads; per-position exceptions retained |
| CCAH0031 | T5 | PX503763.1 § | PX503714.1 § | Original bidirectional reads; per-position exceptions retained |
| CCAH0033 | T5 | PX503765.1 § | PX503716.1 § | Original bidirectional reads; per-position exceptions retained |
| CCAH0034 | T4 | PX503766.1 § | PX503717.1 § | Forward-read backbone; reverse support for 235/247 ITS2 bases |
| CCAH0166 | T6 | — | QB496974 | GenBank ITS record QB496974, 595 nt; analysed complete ITS2, 248 nt, from the original forward read. |
| CCAH0177 | T7 | — | QB496975 | GenBank ITS record QB496975, 566 nt; analysed complete ITS2, 246 nt, from the original forward read. |

| Display identifier | Type | 18S | ITS | Observed input evidence |
| --- | --- | --- | --- | --- |
| CCAH0178 | T7 | — | QB496976 | GenBank ITS record QB496976, 586 nt; analysed complete ITS2, 246 nt, from the original forward read. |
| CCAH0179 | T7 | — | QB496977 | GenBank ITS record QB496977, 555 nt; analysed complete ITS2, 246 nt, from the original forward read. |
| CCAH0181 | T7 | — | QB496978 | GenBank ITS record QB496978, 587 nt; analysed complete ITS2, 246 nt, from the original forward read. |

§, associated accession record; the segment analysed was reconstructed from chromatograms. Culture identifiers sharing an ITS2 type contribute only one representative to the primary analysis.

For CCAH0034/CCAH0166/CCAH0177/CCAH0178/CCAH0179/CCAH0181, the ITSx-delimited lengths are 247/248/246/246/246/246 nt, respectively, and the minimum forward-read Phred scores are 45/41/46/46/41/41. None of these six ITS2 regions contains N bases. The respective numbers of unambiguous bases on the 943-position 18S anchor are 940/440/937/943/941/922. Per-position bases, quality scores, coordinates, masks and read-direction support are provided in the source data. For the three initially investigated cultures, the documented per-base consensus rules were retained. Comparison with the public records retrieved on 10 December 2026 showed that the ITS2 windows analysed for CCAH0030 and CCAH0031 are identical to the corresponding segments of PX503713.1 and PX503714.1 (240/240 nt). The 18S input of CCAH0030 differs from PX503762.1 at one position (G in the input, A in the record), which lies at column 876 of the 943-position anchor; the 18S input of CCAH0031 matches PX503763.1 over their shared length but extends five nucleotides beyond the end of the record, at anchor columns 939–943. Position-level coordinates are given in the revision overlay in the Supplementary Data archive; the public records were not modified.

The documented laboratory protocol for CCAH0030, CCAH0031 and CCAH0033 used the TopPURE® Plant DNA Extraction Kit HI-122 (ABT, Vietnam). Each 25 µL PCR contained 12.5 µL MyTaq™ HS Red Mix 2×, 1.0 µL of each 10 µM primer, 2.0 µL template containing approximately 50–100 ng DNA, and 8.5 µL nuclease-free water; the final primer concentration was 0.4 µM. The 18S primers were 18SUnivFor (5′-ACCTGGTTGATCCTGCCAGT-3′) and 18SUnivRev (5′-TCAGCCTTGCGACCATAC-3′) (Pereira et al., 2011). Cycling comprised 95 °C for 5 min, 35 cycles of 95 °C for 30 s, 50 °C for 30 s and 72 °C for 1 min, followed by 72 °C for 5 min. ITS1 (5′-TCCGTAGGTGAACCTGCGG-3′) and ITS4 (5′-TCCTCCGCTTATTGATATGC-3′) amplified ITS1–5.8S–ITS2 (White et al., 1990). Cycling comprised 95 °C for 2 min, 35 cycles of 95 °C for 30 s, 52 °C for 30 s and 72 °C for 45 s, followed by 72 °C for 5 min. Products were sequenced in both directions by Sanger sequencing on an ABI 3730xl at 1stBASE. Additional material was analysed from original AB1 chromatograms, with read-direction support recorded separately for each sample.

Table S2. External stock cultures and observed sequence relationships

| External culture / CCAH identifier | Catalogue name | External provenance | Observed reference relationship |
| --- | --- | --- | --- |
| NIES94 / CCAH0063 | *Scenedesmus acutus* | Kosaka River, Akita, Japan; 19 April 1983 | *Tetradesmus*-associated; homologous ITS2 identical to Ehr33-9 PV823511.1 |
| NIES2280 / CCAH0075 | *Tetradesmus obliquus* | IAM C538 / Gaffron D3; locality not recorded | *Tetradesmus*-associated; one difference from Ehr33-9 across 236 comparable nt |
| NIES685 / CCAH0076 | *Desmodesmus abundans* | IAM C101; locality not recorded | abundans reference group; 0 CBC/2 hemi-CBCs with each specified record |
| UTEX2551 / CCAH0080 | *Scenedesmus armatus* / *Desmodesmus armatus* | F3; Farmington River, Connecticut, USA; F. Trainor, 1966 | 245-nt ITS2 identical to GS2o AB917112.1; selected armatus control |
| NIES97 / CCAH0082 | *Desmodesmus serratus* | Lake Shoji, Yamanashi, Japan; 31 August 1981 | 249-nt ITS2 identical to the praetervisus epitype-associated record PV580260.1; partial overlap with lamellatus |

The five external stocks were also examined by Luu et al. (2025). We compared the maintained cultures with taxonomic references over homologous sequence spans. These stocks are excluded from the counts of ITS2 types, environmental sources and occurrences in Can Gio. Table S2 distinguishes catalogue names from the sequence affinities observed in the maintained material. NIES685 is authentic material of the historical *Chlorella fusca* concept, rather than type material of *D. abundans*; UTEX2551 is also not a type strain. Lee et al. (2026) identify the praetervisus epitype as a fixed microscope preparation from FBCC-A0724.

DNA extraction and PCR protocols are reported separately for each material group. The five previously published water-derived cultures were processed using the CTAB protocol and ITS/18S annealing temperatures of 61.6/60.5 °C reported by Luu et al. (2025). The TopPURE/25 µL PCR protocol in the main text applies to CCAH0030, CCAH0031 and CCAH0033. CCAH0034, CCAH0166, the four leaf-derived identifiers and the external cultures are represented by AB1 files and per-base quality data; the available records do not establish a common PCR batch. Enrichment and maintenance media are recorded separately. W-Mel is the medium label in the source records; its formulation was not specified in the examined records. Microscope and camera models, illumination, specimen preparation, and matched culture ages and growth conditions were not documented in the available records for the current image batch.

#### S2 Source provenance and isolation history

Table S3. Source groups and scope of available information

| Material | Source history | Scope |
| --- | --- | --- |
| CCAH0016; CCAH0020; CCAH0024; CCAH0026; CCAH0027 | Five water-derived identifiers; the previous study describes sampling in October 2023; public records give 26 October 2023 | Two sites in the previous study. The compiled record gives 10 March 2023; the available evidence does not resolve the date discrepancy. |
| CCAH0030; CCAH0031; CCAH0033; CCAH0034 | Moss Sample1; An Thoi Dong; 24 August 2023; isolation identifiers I/A3, I/A5, I/D6, I/D7 | One moss source documented in registry Remarks; historical Freshwater habitat and GenBank isolation_source labels are retained in raw records. W-Mel enrichment and 3N-BBM maintenance; Well is blank. |
| CCAH0166 | *Ficus* sp. leaf sample A7; collection date not provided | A separate leaf source; the environmental ranges reported by Luu et al. (2025) are not assigned to it. |
| CCAH0177; CCAH0178; CCAH0179; CCAH0181 | *Tamarindus indica* leaf A5; Dan Xay; 12 February 2025; isolated 8 April 2025 | One leaf source; W-Mel recorded as culture medium; BBM maintenance; isolation identifiers A5/C1, C2, C4, C7. Leaf-source coordinates are unverified. |

Original isolation identifiers are listed in Table S3. Physical well positions and parent–descendant relationships are assigned only where the records establish them. Identifiers sharing an ITS2 type link occurrences and observations within that type, without establishing separate sampling events. The collection date of leaf source A5 (12 February 2025) is taken from the collection registry; the collection-date field of the original isolation record is blank, and 8 April 2025 is the isolation date. The recorded A5 leaf-source coordinates duplicate those of the moss source, have not been verified and are therefore not reported; they were not used to calculate distances or define a geographical gradient. For the five water-derived identifiers, the published and compiled sampling dates differ (Table S3), and the two sites of the previous study have not been matched one-to-one with the five source codes. For the four moss-derived identifiers, the collection registry records enrichment from moss in its Remarks field. The historical Freshwater habitat field and the GenBank isolation_source label are retained as recorded and distinguished from the collected substrate, moss Sample1. These labels do not establish an additional water sampling event.

CCAH0192 was excluded after genus-level screening. No usable ITS/ITS2 record for CCAH0180 was found within the sequence archive examined; this identifier therefore contributes neither an ITS2 type, morphometric measurements nor sequence distances to this study.

#### S3 Sequence distances and the moss-associated variant

The primary set comprises CCAH0016, CCAH0020, CCAH0026, CCAH0030, CCAH0031, CCAH0166 and CCAH0177, with each ITS2 type weighted equally. A crosswalk links source identifiers belonging to the same type with their occurrence, read quality and morphological observations. The article uses four-digit identifiers; original source strings and paths are provided with the data.

From the 240-column ITS2 alignment, we retained the 236 positions containing A/C/G/T in all seven types. Integer mismatch counts and p-distances were calculated for all 21 pairs using this common denominator (Fig. S2). Differences between local types and selected reference records were counted separately in the 246-column LocARNA window alignment of 32 records, over the A/C/G/T positions shared by each pair, excluding gaps and N; these pair-specific denominators are not combined with the 236-position core (Table S4).

The variant separating T4 and T5 was confirmed in eight AB1 files from four source identifiers. We compared base calls, Phred scores and four-channel signals at the original coordinates, accounting for read direction and reverse complementation. File hashes, raw base calls and signal arrays are supplied with the sequence data, distinguishing the original read files from the ITS2 analysis units.

All 21 pairwise comparisons among local types use integer mismatch counts and the same denominator of 236. The presence table links ITS2 types to their source identifiers. Pairwise data are in Primary_Seven_Types/; summaries by sample source are retained only in the data archive and are not used for inference. Fig. S2 shows the individual comparisons.

At this variant, CCAH0030 and CCAH0034 carry T, whereas CCAH0031 and CCAH0033 carry C. Forward-read quality (QF) is 55 for all four sources. Reverse-read quality (QR), in the order CCAH0030/CCAH0031/CCAH0033/CCAH0034, is 45/52/52/61. Separate hashes were recorded for the AB1 files, base-call arrays and four-channel signal arrays. In the figure, reverse-read bases retain their raw A or G calls and are interpreted through reverse complementation.

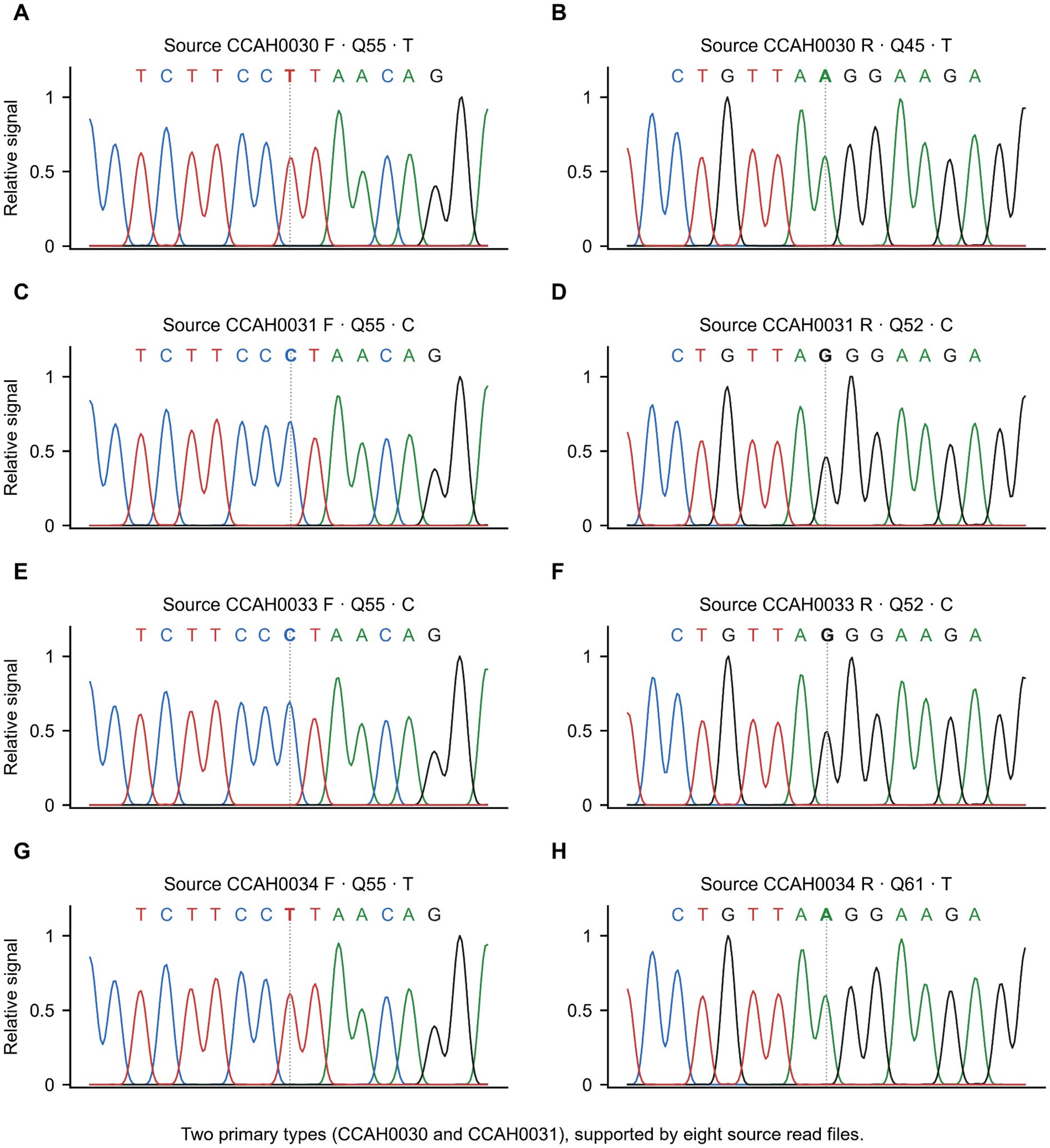


Figure S1. Bidirectional Sanger comparison of the variant separating the two *D. pleiomorphus* ITS2 units represented by CCAH0030 and CCAH0031. Reads from CCAH0030 and CCAH0034 support the T-bearing type represented by CCAH0030; reads from CCAH0031 and CCAH0033 support the C-bearing type represented by CCAH0031. These four read-source labels trace the two primary analysis types. Left column, forward (F) reads; right column, reverse (R) reads. Dashed lines mark position 17 of the homologous window, corresponding to position 21 of the ITSx region. Base letters above each panel are raw calls: forward T corresponds to reverse A, and forward C to reverse G. Q denotes the Phred score of the marked base. Each trace panel is normalised to its own maximum for display.

The 18S sensitivity analysis retained individual source identifiers to examine coverage and a single uncertain base call. The common A/C/G/T core across 14 identifiers is 439 nt; removing CCAH0166 alone extends the core for the remaining 13 identifiers to 914 nt. Under the original Q20 calling rule, the leaf-derived culture identifiers differ at position 861 of the 943-position anchor: CCAH0177/CCAH0178/CCAH0179 carry T and CCAH0181 carries G, with forward-read Phred scores of 25/57/46/21, respectively. The unique G call at Q21 is not considered a confirmed biological variant. Removing position 861 alone leaves 913 nt with no observed differences among the leaf-derived identifiers. This analysis removes one position rather than imposing a Q30 filter on the whole core. The original base calls remain available, and the seven primary ITS2 units are unchanged.

Table S4. Differences between local ITS2 types and selected reference records in the structural window alignment

| Local type | Comparison record | Differing positions | Comparable positions |
| --- | --- | --- | --- |
| CCAH0016 | Hasu1 (LC777174.1) | 4 | 237 |
| CCAH0016 | ecoOc3 (LC777154.1) | 6 | 237 |
| CCAH0016 | UTEX2551 / CCAH0080 | 12 | 239 |
| CCAH0020 | GS2m (AB917110.1) | 6 | 241 |
| CCAH0020 | Hasu1 (LC777174.1) | 13 | 237 |
| CCAH0020 | ecoOc3 (LC777154.1) | 11 | 237 |
| CCAH0020 | UTEX2551 / CCAH0080 | 22 | 239 |
| CCAH0026 | Big4-1 (LC777172.1) | 3 | 238 |
| CCAH0026 | Hyo (LC777161.1) | 5 | 238 |
| CCAH0026 | Hokuzan2 (LC777097.1) | 5 | 238 |
| CCAH0166 | CCAH0030 | 13 | 240 |
| CCAH0166 | CCAH0031 | 12 | 240 |
| CCAH0166 | Hindák1982-24 (AY461363.1) | 14 | 240 |
| CCAH0166 | OF1 (QB175393.1) | 0 | 242 |

Values are differing positions over the positions at which both sequences carry A, C, G or T in the 246-column LocARNA window alignment of 32 records; gaps and N are excluded, so denominators differ between pairs. These counts are not comparable with the 240-column phylogenetic matrix or the 236-position local core.

The complete 26-nt PL motif was searched in all 53 records of the unfiltered 259-column ITS2 matrix after gaps had been removed from each sequence; the filtered 240-column matrix removes motif positions and was not used for this search (section S8; Table S5).

Table S5. Records carrying the complete 26-nt PL motif in the 53-record ITS2 panel

| Input record | Name in input panel | Record origin | Exact motif (nt) |
| --- | --- | --- | --- |
| CCAH0030 | *D. pleiomorphus* T4 | Local read-derived | 26/26 |
| CCAH0031 | *D. pleiomorphus* T5 | Local read-derived | 26/26 |

| Input record | Name in input panel | Record origin | Exact motif (nt) |
| --- | --- | --- | --- |
| MN365837.1 | *D. abundans* mma_S29_QAUI | Public reference | 26/26 |
| QB175393.1 | *D. armatus* OF1 | Public reference | 26/26 |
| MN334573.1 | *D. pleiomorphus* ISB_S15 | Public reference | 26/26 |
| AM410659.1 | *D. pleiomorphus* UTEX1591 | Public reference | 26/26 |
| KX389313.1 | *D. subspicatus* GB6 | Public reference | 26/26 |
| KM266465.1 | *D. subspicatus* NCB5 | Public reference | 26/26 |
| LR215785.1 | *Desmodesmus* sp. F2 [17-4] | Public reference | 26/26 |
| LR215786.1 | *Desmodesmus* sp. SGH-3 [17-5] | Public reference | 26/26 |
| AY461364.1 | *D. pleiomorphus* var. kantonensis Hindák1986-76 | Public reference | 26/26 |
| AY461363.1 | *D. pleiomorphus* Hindák1982-24 | Public reference | 26/26 |
| AY819731.1 | *D. pleiomorphus* UTEX1590 | Public reference | 26/26 |
| CCAH0166 | *Desmodesmus* sp. T6 | Local read-derived; GenBank ITS record QB496974 | 26/26 |

Fourteen of the 53 records carry the motif: three local types and 11 reference records. Names are those of the deposited records and have not all been verified against reference material; the table describes the selected panel and does not estimate the specificity of the motif.

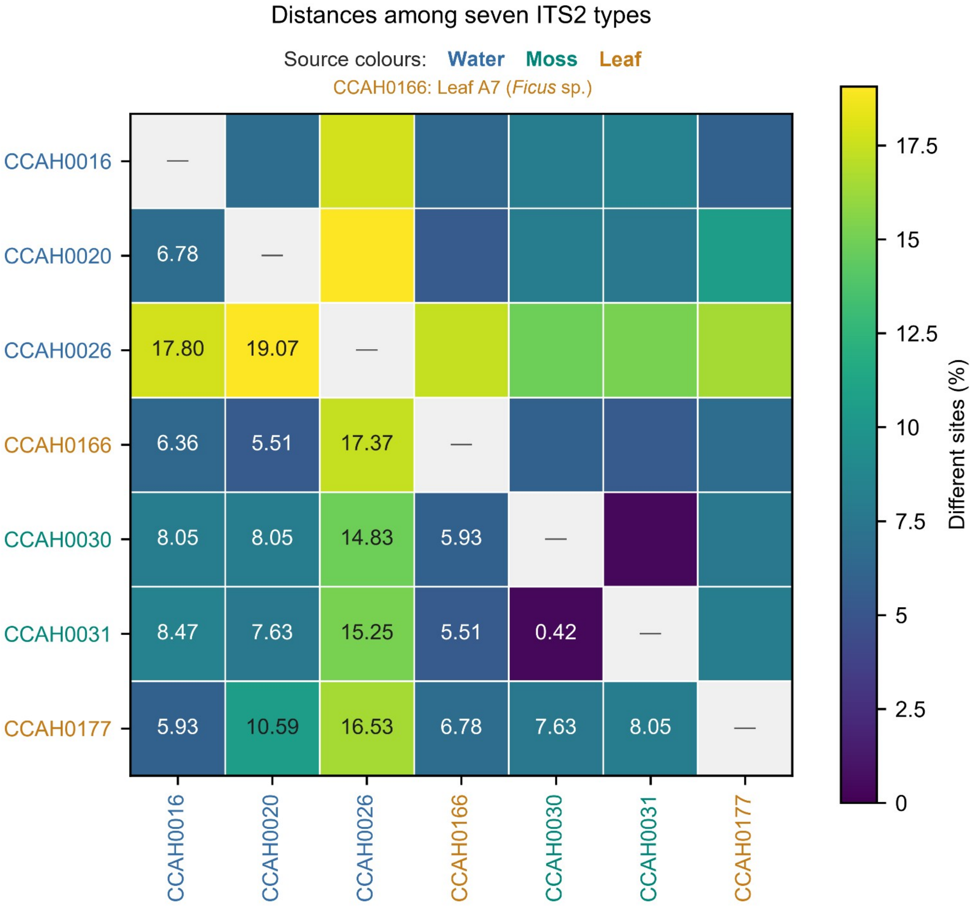


Figure S2. Distances among seven ITS2 types across the same 236 ACGT positions. Values in the lower triangle are the percentages of differing positions for the 21 pairwise comparisons. Label colours indicate water, moss and leaf provenance. CCAH0166 derives from leaf sample A7 (*Ficus* sp.). The original row and column order is retained.

#### S4 Primary morphometry and conditional images

The primary morphometric set comprises 64 cell-body projections in 16 image fields representing four ITS2 types. Under the original image labels, T4 contributes 12 cell-body projections/3 fields, T5 20/4 and T6 4/1. T7 contributes 12 cell-body projections in four measured regions without a clear four-cell row and 16 cell-body projections in four fields containing four-cell row coenobia. Historical image labels and observed cellular arrangement are retained in separate columns. Each measurement is linked to its coordinates, scale, source image, field, culture identifier and ITS2 type. Giving each image field equal weight, the medians of field-median length-to-width ratios were T4 1.97, T5 2.02, T6 2.94, T7-N 1.24, T7-R 1.90.

Four cell-body projections from the CCAH0033 image export were excluded from the primary set because its export geometry had not been verified. The 68-projection set is supplied as a conditional comparison; its T5 length range extends to 9.60 µm, compared with 6.51 µm in the primary set. Similar medians do not establish equivalent scaling. The source measurements and image files remain available; including this export in the primary set requires evidence for its image geometry.

Cellular arrangement in a measured region was classified separately from cell-body shape. Isolated bodies or small clusters in a frame do not establish a unicellular developmental state, and a four-cell row does not identify the conditions that induced coenobium formation. Figure S3 shows the measured regions and source scales for eight T7 fields.

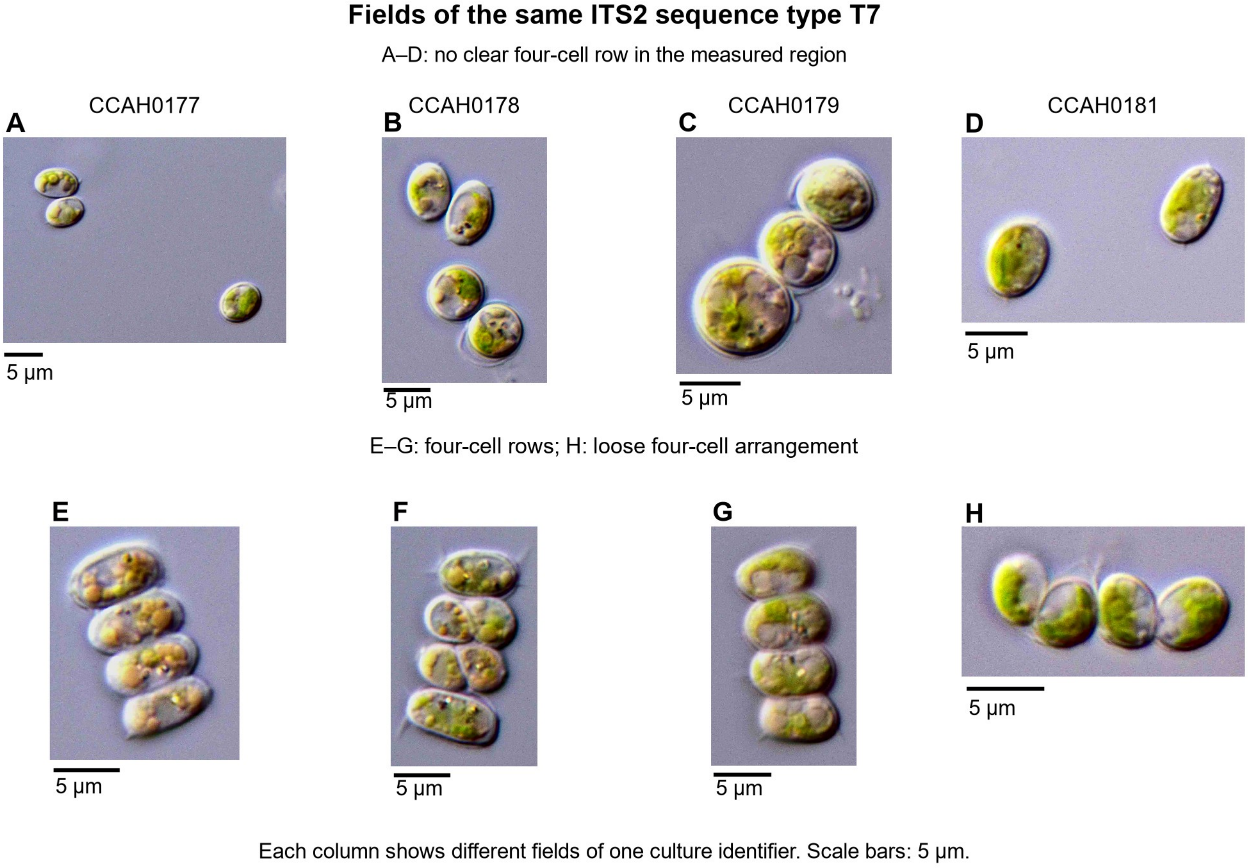


Figure S3. Observed cellular arrangements within ITS2 group T7. Columns show CCAH0177, CCAH0178, CCAH0179 and CCAH0181, respectively. (A–D) Measured regions containing isolated bodies or small clusters without a clear four-cell row; (E–G) four-cell rows; (H) a loosely associated four-cell arrangement whose row classification is uncertain. Each vertical pair consists of two different image fields from the same culture identifier. Images were cropped from the originals around the measured regions, retaining their pixels. New 5 µm scale bars were calculated from the existing scales in the source images.

Each T7 identifier has one field in each selected image group. Regions without a clear four-cell row contribute 3/4/3/2 cell-body projections for CCAH0177/CCAH0178/CCAH0179/CCAH0181, respectively; each row field contains four bodies. CCAH0181 has a lower median length-to-width ratio in its row field, whereas the other three identifiers show the opposite direction (Table S6).

Table S6. Paired image fields within ITS2 type T7

| T7 identifier | Cell-body projections: N / R | Length N / R (µm) | Width N / R (µm) | Length/width N / R |
| --- | --- | --- | --- | --- |
| CCAH0177 | 3 / 4 | 5.77 / 7.05 | 3.96 / 3.48 | 1.27 / 2.05 |
| CCAH0178 | 4 / 4 | 5.96 / 7.36 | 4.83 / 3.68 | 1.22 / 1.96 |
| CCAH0179 | 3 / 4 | 5.82 / 6.69 | 5.67 / 3.60 | 1.03 / 1.83 |
| CCAH0181 | 2 / 4 | 5.99 / 4.33 | 4.16 / 3.15 | 1.45 / 1.37 |

N, measured region without a clear four-cell row; R, field containing row coenobia. Each identifier has one field per group; all four identifiers derive from leaf source A5. Measurements are field medians. The full 246-nt ITSx-delimited ITS2 sequence is identical among the four identifiers; paired images are not a time series of the same cells.

Coordinates for the primary set, observed arrangements, field medians and the T7 crosswalk are provided in Morphology_Current/. Endpoint sensitivity analyses retain ±20 pixels for leaf-cell rows and ±25 pixels for CCAH0166 as measurement conventions, rather than confidence intervals or optical calibration. Lines connecting paired fields in the main figure do not represent temporal transitions.

#### S5 Phylogenetic analyses and placement hypotheses

Nuclear alignments comprise 18S at 48×943 positions, primary ITS2 at 53×240, unmasked ITS2 at 53×259, and ITS2 with two duplicate controls removed at 51×240. Each contains one representative of each local ITS2 type. Alignments, tip labels, reported models, selected unconstrained trees and the full set of 1000 bootstrap trees per analysis were checked against the data package.

For the approximately unbiased (AU) test, an additional unconstrained search was initiated from a candidate tree with a higher likelihood than the initial unconstrained solution. It reached a logL of approximately −2016.1784 for primary ITS2. We used this solution with support from 1000 replicates of each support procedure, SH-aLRT and ultrafast bootstrap. Each alignment was evaluated under a common model for its unconstrained and constrained trees. Failure to reject a constraint does not confirm a species name.

The chloroplast UPA/23S set comprises CCAH0020, CCAH0026 and CCAH0177 together with four reference plastome segments. The 7×300 alignment and the shared 7×288 core use the HKY+F+I model. Chloroplast segments were analysed separately from nuclear rDNA regions; trees, alignments, annotation sources and support values are provided for comparison.

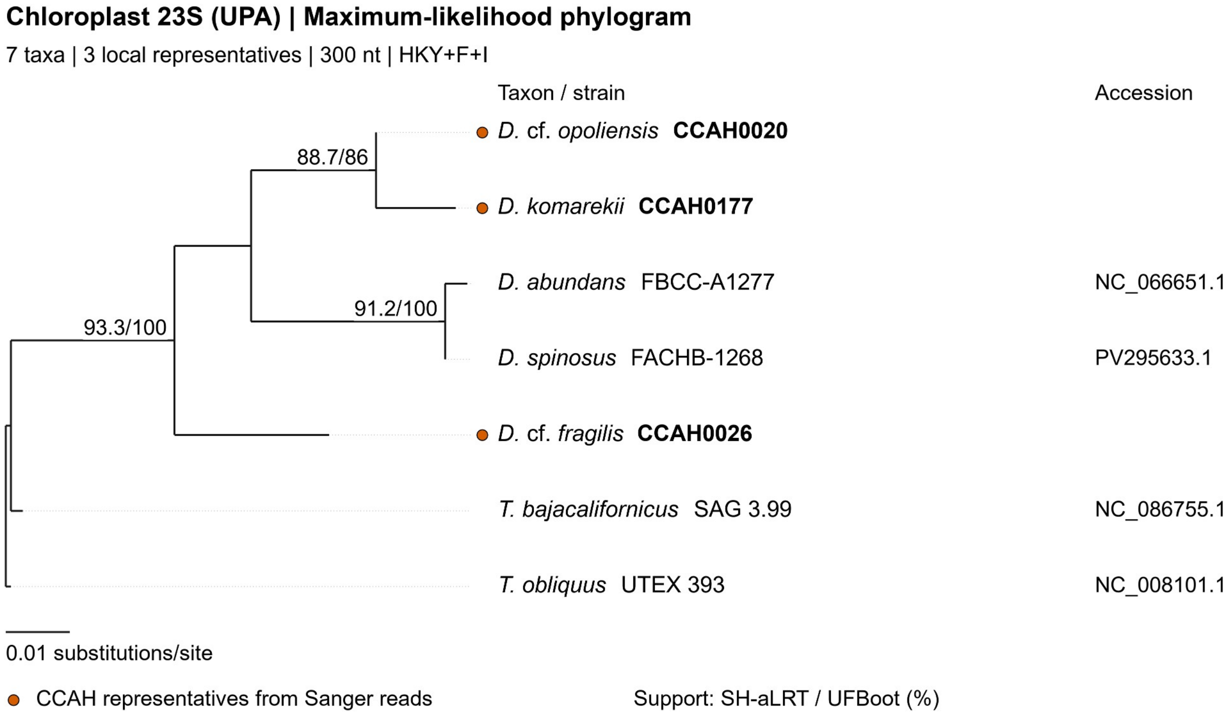


Figure S4. Maximum-likelihood chloroplast 23S/UPA tree for three local representatives and four reference plastome segments, based on 300 positions and the HKY+F+I model. Node labels give SH-aLRT/UFBoot support (%) from 1000 replicates of each. Local segments were reconstructed from chromatograms. *Tetradesmus obliquus* UTEX393, NC_008101.1, was used as the outgroup. The sensitivity set has a 288-position core.

### S6 ITS2 structures of local material and references

The structural set comprises 32 records: seven local ITS2 types, three *Desmodesmus* controls and 22 public references. Window and context sequences are provided separately with their boundary definitions. Each region yields 496 pairwise comparisons, giving 992 summary records in total. Counts are derived from independent structure predictions under the stated probability and quality criteria. Window and context alignments use separate coordinate systems.

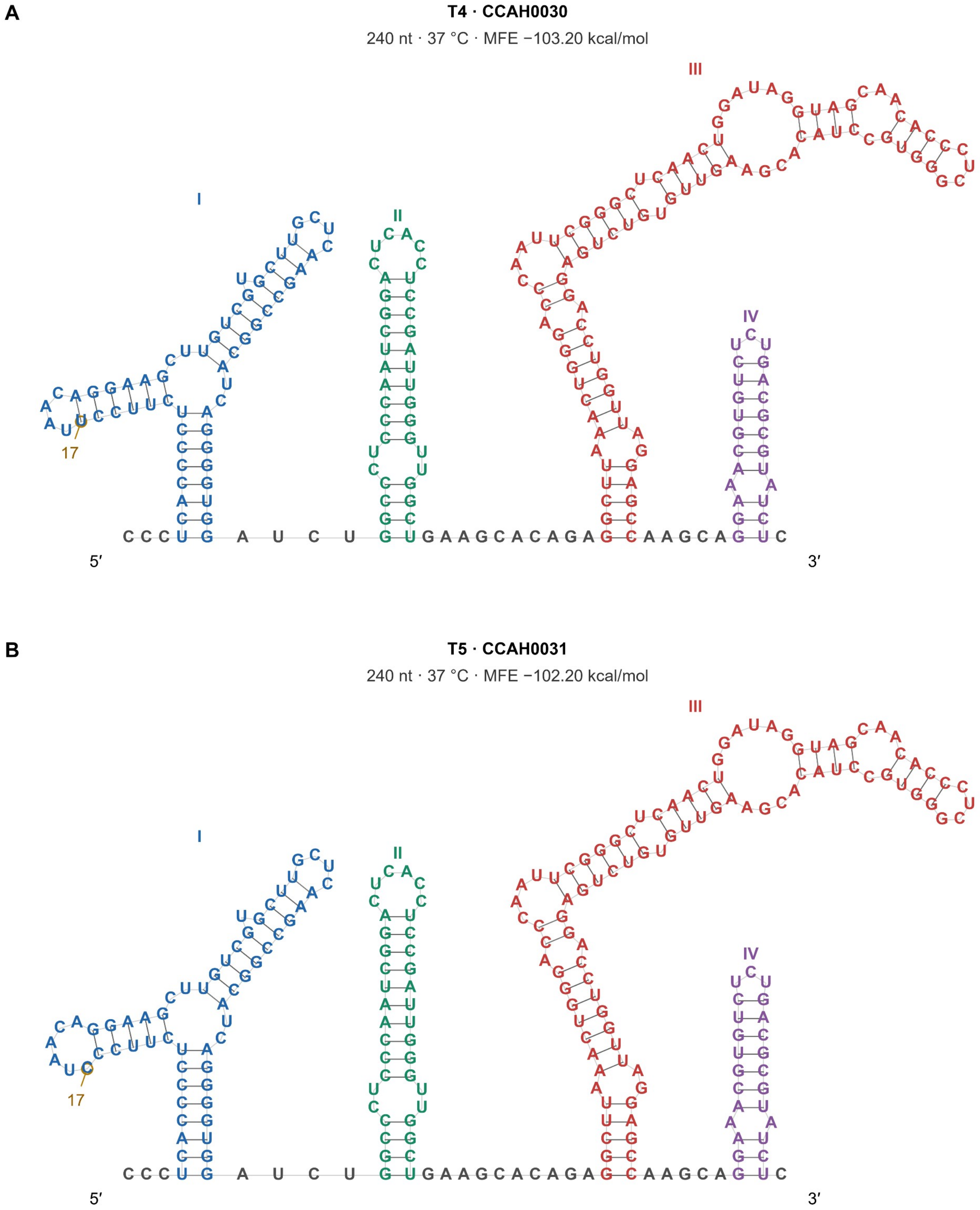


Figure S5. ITS2-window predictions for T4/CCAH0030 (A, 240 nt, MFE −103.20 kcal $mol^{-1}$) and T5/CCAH0031 (B, 240 nt, −102.20 kcal $mol^{-1}$) at 37 °C. Yellow circles mark position 17, bearing the U/C variant corresponding to T/C in DNA. Domains I–IV are coloured blue, green, red and purple, respectively; connecting lines show MFE base pairs. Source identifiers sharing a type are retained in the data without adding analysis units or independent prediction diagrams.

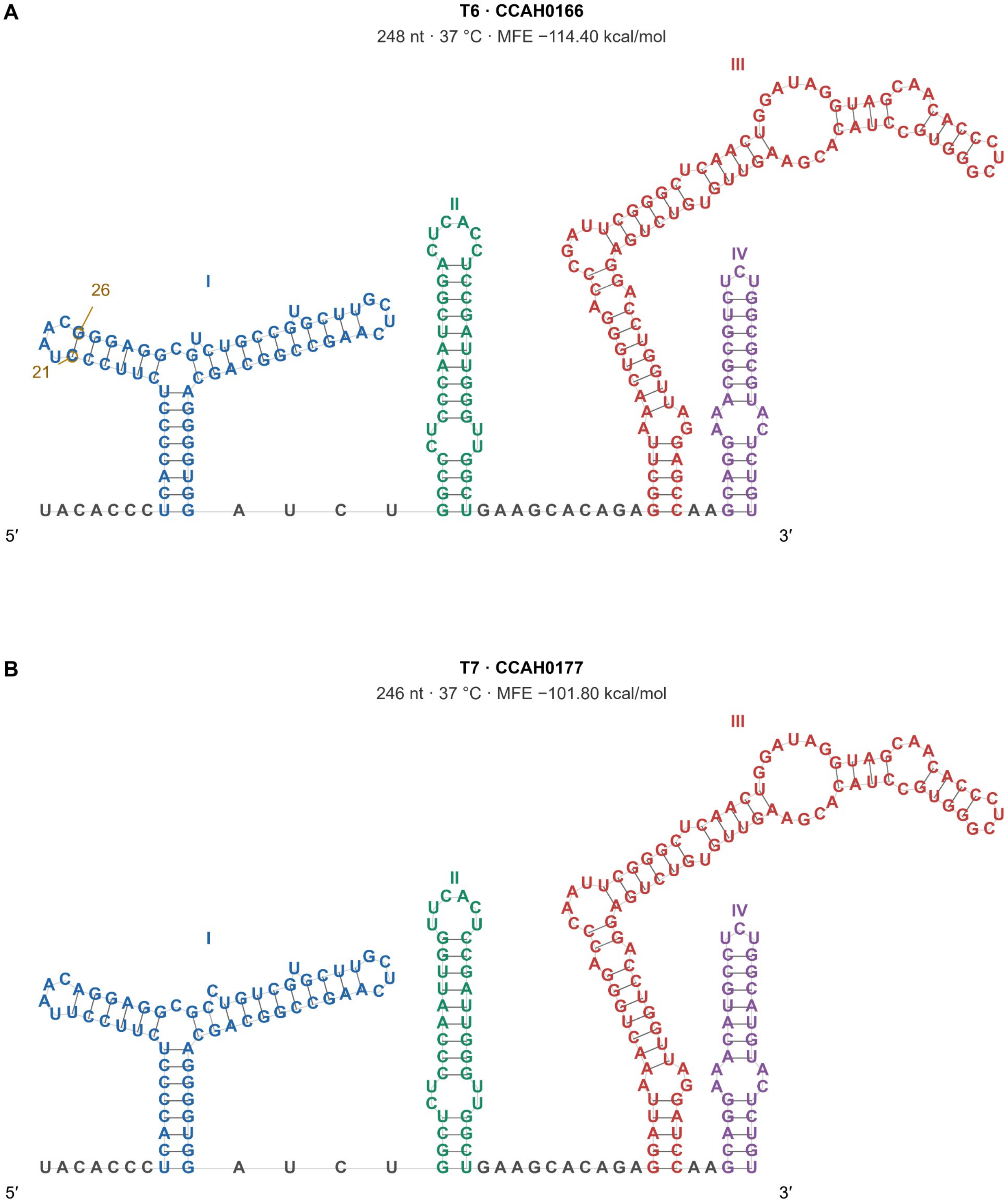



Figure S6. Full ITSx-delimited context structures of T6/CCAH0166 (A, 248 nt, MFE −114.40 kcal $mol^{-1}$) and T7/CCAH0177 (B, 246 nt, −101.80 kcal $mol^{-1}$), predicted separately at 37 °C. Yellow circles indicate positions 21/26 (CG) in CCAH0166, corresponding to UA in Hindák1982-24. Domain colours and base-pair lines follow Figure S5.

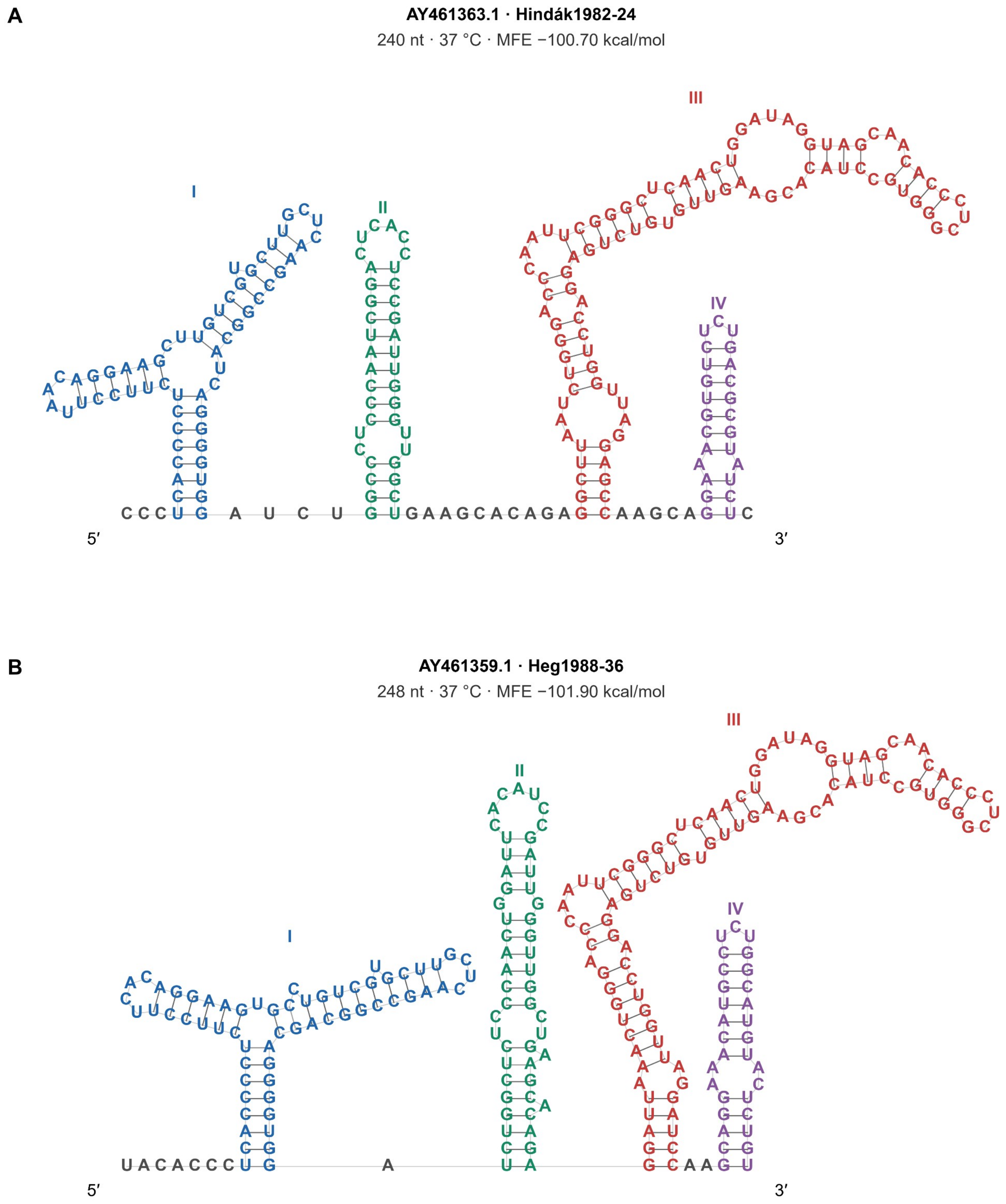


Figure S7. Predictions for species references. A, the window of the pleiomorphus reference Hindák1982-24, AY461363.1 (240 nt, MFE −100.70 kcal $mol^{-1}$). B, the komarekii context Heg1988-36, AY461359.1 (248 nt, −101.90 kcal $mol^{-1}$). Predictions at 37 °C use the same rules as for the local representatives; domain colours follow Figure S5.

Table S7. Structural comparisons of external controls

| Comparison | Window pairs; CBC/hCBC | Context pairs; CBC/hCBC | Shared robust CBC/hCBC |
| --- | --- | --- | --- |
| UTEX2551–GS2o | 76; 0/0 | 81; 0/0 | 0/0 |
| UTEX2551–SAG276-4d | 76; 0/0 | 81; 0/0 | 0/0 |
| UTEX2551–Hokuzan1 | 75; 0/0 | 76; 0/0 | 0/0 |
| NIES685–MW471025.1 | 69; 0/2 | 76; 0/2 | 0/2 |
| NIES685–OR168645.1 | 65; 0/2 | 73; 0/2 | 0/1 |
| NIES97–PV580260.1 | 74; 0/0 | 77; 0/0 | 0/0 |
| NIES97–LC777107.1 | 70; 0/0 | 70; 0/0 | 0/0 |

In Table S7, the denominator for each region is the number of eligible base pairs at 37 °C. The shared robust set retains the same homologous pairs that meet the criteria in both sequence regions and at both temperatures. Denominators after this filtering and the individual paired positions are provided in the supporting data. The diagrams illustrate the corresponding sequences and predictions; the tables identify the homologous base pairs used for counting.

The current armatus GS2o/SAG window is 239 nt long. Across the 61 comparisons that could be matched to the 241-nt convention, total CBC counts were unchanged, whereas total hemi-CBC counts changed in 18 comparisons. This boundary sensitivity analysis is retained separately from the current 239-nt results. The original 241-nt cached folds and a scorer that reproduces these counts are included in Supplementary Data.

The 238-nt dSgDes-Hyo segment LC777161.1 is identical to Hokuzan2 LC777097.1 and the shared region of FR865703.1. Hyo differs from fragilis Big4-1 by six substitutions across 238 aligned positions without indels. Under the independent-prediction rules used here, one CBC and two hemi-CBCs occur among 75 eligible base pairs and remain consistent across both regions and both temperatures. The species description reports two CBCs, whereas its Figure 5C marks one CBC arrow and two hemi-CBC arrows (Demura, 2024). Counts are therefore linked to their respective conditions and figures.

#### S7 Published names and additional reassessment

Table S8. Previously published identifiers and identification levels

| Material | Published name | Current GenBank label | Identification used | Scope of evidence |
| --- | --- | --- | --- | --- |
| CCAH0016 | *D. armatus* | *D. opoliensis* | *D.* sp. (*D. opoliensis–D. notatus* complex) | armatus constraint not rejected; reference-complex and CBC evidence |
| CCAH0020 | *D. armatus* | *D. armatus* | *D.* cf. *opoliensis* (GS2m reference group) | armatus placement rejected for the shared type; GS2m affinity |

| Material | Published name | Current GenBank label | Identification used | Scope of evidence |
| --- | --- | --- | --- | --- |
| CCAH0024 | *D. armatus* | *D.* sp. | *D.* cf. *opoliensis* (GS2m reference group) | armatus placement rejected for the shared type; GS2m affinity |
| CCAH0026 | *D. intermedius* | *D. intermedius* | *D.* cf. *fragilis* | Conditional fragilis affinity; intermedius not rejected |
| CCAH0027 | *D. intermedius* | *D. intermedius* | *D.* cf. *fragilis* | Conditional fragilis affinity; intermedius not rejected |

Published names follow Luu et al. (2025). Public database labels were retrieved on 12 November 2026. Conditional affinities retain the uncertainty described in the text.

Table S8 lists the GenBank label recorded for each previously published identifier at the time of comparison and the identification used for its ITS2-type representative in Table 1. Identifiers with identical ITS2 sequences can carry different database names. The identifications used here are distinct from the database labels and do not alter those records; original submitted sequences and metadata remain preserved in the source records.

The five previously published water-derived identifiers are distinguished from the additional material and comparisons in this study (Table S9). Identical ITS sequences within CCAH0020/CCAH0024 and CCAH0026/CCAH0027 had already been reported in the earlier study. Using one representative per pair avoids repeated types and is not presented as a new finding.

Table S9. Inherited data and additional comparative evidence

| Material / topic | Previously published (Luu et al., 2025) | Additional comparison or material |
| --- | --- | --- |
| Five water-derived identifiers representing T1–T3 | Isolation, morphology, ITS/18S; the names armatus and intermedius | Provenance-based reference comparison; ITS2 structures and AU assessment for three types |
| CCAH0020=CCAH0024; CCAH0026=CCAH0027 | Identical ITS sequences already reported in section 3.2 | Representatives avoid repeated types; this is not a new finding |
| CCAH0166 / T6 | Not among the five previously published water-derived identifiers | Complete 26-nt PL signature and whole-window relationship to OF1; identification retained at sp. level |
| Moss / T4 and T5 | Not included in Luu et al. (2025) | Two pleiomorphus types differing by T/C, confirmed bidirectionally; structures of local material and references |

| Material / topic | Previously published (Luu et al., 2025) | Additional comparison or material |
| --- | --- | --- |
| Leaves / T7 | Not included in Luu et al. (2025) | Identical full 246-nt ITS2 among four identifiers; image regions showing different arrangements |
| Primary 64-cell-body projection morphometric set | Not the measurement set used in the previous article | 64 cell-body projections/16 fields; body shape distinguished from cellular arrangement; the CCAH0181 exception retained |
| Five external stocks: CCAH0063, CCAH0075, CCAH0076, CCAH0080 and CCAH0082 | All five stocks were examined; names, morphology and ITS/18S comparisons were reported | Reassessment of maintained material against documented references, comparable sequence spans and independent ITS2 structures; excluded from Can Gio type counts |

Identifiers are standardised to four digits. Previous observations and measurements are cited separately from the additional material and comparisons. The identical-ITS relationships were reported in section 3.2, p. 832; material names and descriptions are in Fig. 1, p. 831, and Table 1, p. 835 of Luu et al. (2025). That study also included the five external NIES/UTEX stocks, which are listed separately from the local material in Table S9.

#### S8 The CCAH0166 signature and scope of comparison

Table S1 on page 1 of the official supplement to Nguyen et al. (2023; DOI 10.5507/fot.2022.005) gives the helix-II PL signature as GCCCTCCCAATCGGACTCACCTCCGA. CCAH0166 matches the complete sequence at 26/26 nt: HMM positions 74–99, homologous-window positions 70–95, and forward AB1 positions 405–430. Phred scores over the matching segment are 46–61; the minimum Phred score across the full 248-nt HMM-delimited region is 41. No reverse read is available for this sample in the current inputs. All coordinates here are 1-based and inclusive.

The 242-nt window corresponds to HMM positions 5–246, covers 97.6% of the 248-nt HMM-delimited region, and is identical at 242/242 nt to the OF1 window QB175393.1. T4/T5 carry the PL signature at positions 68–93 of their 240-nt windows; the five previously published water-derived identifiers and T7 lack this complete sequence in the windows examined. The same exact search was run on all 53 records of the unfiltered 259-column ITS2 matrix after gaps had been removed from each sequence; the filtered 240-column matrix was not used because column filtering removes motif positions. Fourteen records carried the complete signature (Table S5): CCAH0030, CCAH0031 and CCAH0166; five records labelled *D. pleiomorphus* or its var. kantonensis (MN334573.1, AM410659.1, AY461364.1, AY461363.1 and AY819731.1); two deposited as *Desmodesmus* sp. (LR215785.1 and LR215786.1); two deposited as *D. subspicatus* (KX389313.1 and KM266465.1); MN365837.1, deposited as *D. abundans*; and QB175393.1 (OF1), deposited as *D. armatus*. These results describe the selected panel and the names on deposited records. They do not constitute a diagnostic assay with a species-validated reference set from which sensitivity or specificity can be estimated. Per-base tables, input sequences and documentary evidence are provided in Taxonomic_Reassessment_R19/.

#### S9 Source data and reproduction

Per-base quality data and region coordinates are in Source_data/Source_quality/ and Source_data/Region_coordinate_provenance/. The 914/913-position 18S cores, coverage table and position-861 sensitivity analysis are in Source_data/Secondary_18S_quality/. These analyses examine individual source identifiers without increasing the number of primary ITS2 units.

The Supplementary Data archive contains input sequences and original Sanger reads, source-quality and coordinate records, final alignments and trees, topology-test outputs, ITS2 predictions and base-pair comparisons, original micrographs, the primary 64-projection morphometric dataset and reproducibility code. The existing analysis folders are preserved. Source tables are supplied as XLSX workbooks; a restoration script prepares TSV inputs when needed by the analysis code. FILES_SHA256.json lists the data files, and PACKAGING_SOURCES.xlsx records their source containers. Current entry points include the portable structure scorer and figure-generation code. The completed 52-taxon sensitivity outputs are in Update_20261209/PZ_sensitivity/. Historical source files remain identified as such; consolidating the containers does not add observations or analyses.

#### S10 Nomenclatural authorities

Nomenclatural authorships are given here with surnames in full: *Desmodesmus* (Chodat) An, Friedl & Hegewald; *Desmodesmus pleiomorphus* (Hindák) Hegewald; *Desmodesmus komarekii* (Hegewald) Hegewald; *Desmodesmus opoliensis* (Richter) Hegewald; *Desmodesmus notatus* Demura; *Desmodesmus fragilis* Demura; *Desmodesmus armatus* (Chodat) Hegewald; *Desmodesmus intermedius* (Chodat) Hegewald; *Desmodesmus abundans* (Kirchner) Hegewald; *Desmodesmus serratus* (Corda) An, Friedl & Hegewald; *Desmodesmus subspicatus* (Chodat) Hegewald & Schmidt; *Desmodesmus praetervisus* (Chodat) Jang, Cho, Kim, Lee, Nam & Lee; *Tetradesmus lagerheimii* Wynne & Guiry; *Tetradesmus obliquus* (Turpin) Wynne; *Tamarindus indica* Linnaeus.

Authorships were checked against the taxonomic records available through WoRMS/AlgaeBase (10 December 2026), the original descriptions of Demura (2024), the validation by Lee et al. (2026), the replacement-name account for *Tetradesmus lagerheimii* (Notulae Algarum 12, 2016), and the IPNI record for *Tamarindus indica* (520167-1). Database author initials have been expanded to surnames consistently; no nomenclatural change is proposed here.
