## Supplementary data: Excel tables, sequences and reproducibility files for "Phylogeny and taxonomic affinities of *Desmodesmus* (Chlorophyceae) from moss and leaf samples in the Can Gio mangrove landscape, Vietnam": README.txt

Readable Excel versions of the current result and metadata tables are supplied in these three workbooks.
The data worksheets preserve the table rows and scientific values. Source tables and their hashes are listed within each workbook. Local source-file paths are displayed as file names for portability.
For current provenance, read the Current provenance worksheet and Revision_20261210/Current_source_and_accession_overlay.json before historical metadata. CCAH0166 is from Ficus sp. leaf sample A7; its collection date is not provided. The four A5 culture codes came from one Tamarindus indica leaf sample.
Complete former TSV inputs and per-base tables are supplied as XLSX workbooks in their scientific folders; the former root checksum index is labelled historical. The three workbooks here are reader-oriented summaries. Use Restore_analysis_tables.py to prepare verified original TSV inputs in a separate local working copy. CSV inputs keep their existing format. Historical habitat summaries are retained as calculation history and are not used for habitat inference in the manuscript.
