## Supplementary data: Excel tables, sequences and reproducibility files for "Phylogeny and taxonomic affinities of *Desmodesmus* (Chlorophyceae) from moss and leaf samples in the Can Gio mangrove landscape, Vietnam": recompute_structure32_from_cached_folds_r18.py

```
"""Rescore 32 independent cached folds against source-specific base quality.

No refolding, alignment changes or sequence editing. All 992 pair-mode summaries
are reconstructed from 25/37C cached pairs and the fixed column coordinates.
"""
from pathlib import Path
from itertools import combinations
from collections import Counter
import csv,json,hashlib,math

HERE=Path(__file__).resolve().parent;WORK=HERE.parents[1]
R17=WORK/'B19_HABITAT_GENETIC_DIVERSITY_VI_R17_20261111'
R16=WORK/'B19_DESMODESMUS_DIVERSITY_R16_20261111'
R15=WORK/'B19_DESMODESMUS_DIVERSITY_R15_20261111'
S=R17/'deduplicated_primary_genetics/structure32'
OUT=HERE/'structure32';OUT.mkdir(exist_ok=True)
WC={'AU','UA','GC','CG'};CAN=WC|{'GU','UG'}
def sha(p):return hashlib.sha256(Path(p).read_bytes()).hexdigest()
def load(p):return json.loads(Path(p).read_text(encoding='utf-8-sig'))
def tab(p):return list(csv.DictReader(Path(p).open(encoding='utf-8-sig'),delimiter='\t'))
def table(p,rows):
    with Path(p).open('w',encoding='utf-8-sig',newline='') as f:
        w=csv.DictWriter(f,fieldnames=list(rows[0]),delimiter='\t');w.writeheader();w.writerows(rows)
def dump(p,x):Path(p).write_text(json.dumps(x,ensure_ascii=False,indent=2)+'\n',encoding='utf-8')
def fa(p):
    d={};k=None
    for l in Path(p).read_text(encoding='utf-8-sig').splitlines():
        if l.startswith('>'):k=l[1:].split()[0];d[k]=''
        elif l.strip():d[k]+=l.strip().replace('T','U')
    return d

inputs=[]
def source(p):inputs.append(dict(file=str(Path(p).resolve()),sha256=sha(p)));return p
cache={m:load(source(S/f'PRIMARY32_{m}_CACHED_FOLDS_R17.json')) for m in ['WINDOW','CONTEXT']}
fold={m:q['folds'] for m,q in cache.items()}
ids=list(fold['WINDOW']);assert len(ids)==32 and set(fold['CONTEXT'])==set(ids)
orig_meta={m['alias']:m for m in load(source(R16/'ITS2_structure/LOCKED_WINDOW_FOLDS_R16.json'))['metadata']}
meta={m['alias']:orig_meta[m['source_record_alias']] for m in cache['WINDOW']['metadata']}
original_alias={m['alias']:m['source_record_alias'] for m in cache['WINDOW']['metadata']}
aligned={m:fa(source(S/f'PRIMARY32_LOCARNA_{m}_ALIGNMENT_ORIGINAL_COORDINATES_R17.fasta')) for m in fold}
b2c={};pt={}
for mode in fold:
    assert set(aligned[mode])==set(ids)
    assert {len(x) for x in aligned[mode].values()}=={246 if mode=='WINDOW' else 259}
    b2c[mode]={};pt[mode]={}
    for k in ids:
        assert aligned[mode][k].replace('-','')==fold[mode][k]['37']['sequence']
        b2c[mode][k]={i+1:c+1 for i,c in enumerate(j for j,b in enumerate(aligned[mode][k]) if b!='-')}
        pt[mode][k]={t:{(b2c[mode][k][p['i']],b2c[mode][k][p['j']]):p for p in fold[mode][k][t]['mfe_pairs']} for t in ['25','37']}
oldq={k:{} for k in ['CCAH030','CCAH031','CCAH033']}
for r in tab(source(WORK/'B19_THREE_STRAINS_R05_20261109/its2/ITS2_base_trace_support.tsv')):oldq[r['code']][int(r['core_position'])+4]=r
newq={}
for r in tab(source(R15/'sequence_QC/region_sequences/ITS2_per_base_quality_and_strand.tsv')):newq.setdefault(r['source_unit'],{})[int(r['ITS2_position_1based'])]=r
controlq={}
for r in tab(source(R16/'reference_controls/CONTROL_ITS2_FULL_HMM_PER_BASE_Q.tsv')):controlq.setdefault(r['label'],{})[int(r['ITS2_region_position1'])]=r
def fullpos(mode,k,p):return p+meta[k]['window_offset_within_context_0based'] if mode=='WINDOW' else p
def quality(mode,k,pair):
    pp=[fullpos(mode,k,pair[x]) for x in ['i','j']];old=original_alias[k]
    if old in oldq:
        rows=[oldq[old].get(p) for p in pp]
        return all(r and int(r['forward_Q'])>=30 and r['reverse_Q']!='' and int(r['reverse_Q'])>=20 and r['bidirectional_agreement']=='True' for r in rows)
    if meta[k]['role']=='new_CanGio_candidate':
        rows=[newq[meta[k]['accession_or_unit']][p] for p in pp]
        return all(int(r['F_Q'])>=30 and r['F_base']==r['analysis_base'] and r['analysis_base'] in 'ACGT' for r in rows)
    if meta[k]['role']=='external_control':
        rows=[controlq[meta[k]['tree_label']][p] for p in pp]
        return all(int(r['F_PhredQ'])>=30 and r['F_source_base']==r['analysis_base'] and r['analysis_base'] in 'ACGT' for r in rows)
    assert meta[k]['role'] in ['public_JBAS','curated_reference'],(k,meta[k]['role'])
    return True
def classify(x,y):
    n=sum(a!=b for a,b in zip(x,y))
    if n==2 and x in WC and y in WC:return 'CBC'
    if n==1 and x in CAN and y in CAN:return 'hCBC'
    return 'other_pair_change' if n else 'unchanged'
def cross(mode,a,b,p,q,temp):
    other='CONTEXT' if mode=='WINDOW' else 'WINDOW';pp=[]
    for k,z in [(a,p),(b,q)]:
        ii,jj=[fullpos(mode,k,z[v]) for v in ['i','j']]
        if other=='WINDOW':ii-=meta[k]['window_offset_within_context_0based'];jj-=meta[k]['window_offset_within_context_0based']
        if ii not in b2c[other][k] or jj not in b2c[other][k]:return False,False
        col=b2c[other][k][ii],b2c[other][k][jj];pp.append((col,pt[other][k][temp].get(col)))
    homology=pp[0][0]==pp[1][0]
    return homology,bool(homology and all(x[1] and x[1]['probability']>=.5 for x in pp))

summaries=[];eligible_changes=[];pair_count=0
reference_summary={(r['mode'],r['a'],r['b']):r for r in tab(source(S/'PRIMARY32_BOTH_MODES_PAIRWISE_CBC_SUMMARY_R17.tsv'))}
assert len(reference_summary)==992
for mode in fold:
    previous={(r['a'],r['b'],int(r['alignment_col_i']),int(r['alignment_col_j'])):r for r in tab(source(S/f'PRIMARY32_{mode}_ALL_SHARED_PAIRS_R17.tsv'))}
    seen=set()
    for a,b in combinations(ids,2):
        shared=set(pt[mode][a]['37'])&set(pt[mode][b]['37']);rows=[]
        for col in sorted(shared):
            p,q=pt[mode][a]['37'][col],pt[mode][b]['37'][col]
            prob=min(p['probability'],q['probability'])
            eligible=prob>=.5 and p['bases'] in CAN and q['bases'] in CAN and quality(mode,a,p) and quality(mode,b,q)
            temp=col in pt[mode][a]['25'] and col in pt[mode][b]['25'] and min(pt[mode][a]['25'][col]['probability'],pt[mode][b]['25'][col]['probability'])>=.5
            hom,c37=cross(mode,a,b,p,q,'37');_,c25=cross(mode,a,b,p,q,'25')
            r=dict(mode=mode,a=a,b=b,alignment_col_i=col[0],alignment_col_j=col[1],a_i=p['i'],a_j=p['j'],a_pair=p['bases'],b_i=q['i'],b_j=q['j'],b_pair=q['bases'],min_pair_probability_37=prob,eligible_p_ge05_and_applicable_quality=eligible,same_mode_25C_pair_retained=temp,other_mode_homology_retained=hom,other_mode_37C_pair_retained=c37,other_mode_25C_pair_retained=c25,joint_both_modes_both_temperatures=temp and c37 and c25,change_class=classify(p['bases'],q['bases']))
            old=previous[a,b,*col];seen.add((a,b,*col))
            for k,v in r.items():
                if isinstance(v,float):assert math.isclose(float(old[k]),v,abs_tol=1e-14),(mode,a,b,col,k)
                else:assert old[k]==str(v),(mode,a,b,col,k,old[k],v)
            rows.append(r);pair_count+=1
            if eligible and r['change_class'] in ['CBC','hCBC']:eligible_changes.append(r)
        calls=[r for r in rows if r['eligible_p_ge05_and_applicable_quality'] and r['change_class'] in ['CBC','hCBC']]
        nongap=[(x,y) for x,y in zip(aligned[mode][a],aligned[mode][b]) if x in 'ACGU' and y in 'ACGU']
        s=dict(mode=mode,a=a,b=b,a_length=fold[mode][a]['37']['length'],b_length=fold[mode][b]['37']['length'],alignment_columns=len(aligned[mode][a]),nongap_ACGU_overlap=len(nongap),mismatches=sum(x!=y for x,y in nongap),gap_columns=sum((x=='-')!=(y=='-') for x,y in zip(aligned[mode][a],aligned[mode][b])),shared_MFE_pairs_37=len(shared),eligible_pairs_37=sum(r['eligible_p_ge05_and_applicable_quality'] for r in rows),eligible_CBC=sum(r['change_class']=='CBC' for r in calls),eligible_hCBC=sum(r['change_class']=='hCBC' for r in calls),temperature_robust_eligible_pairs=sum(r['eligible_p_ge05_and_applicable_quality'] and r['same_mode_25C_pair_retained'] for r in rows),temperature_robust_CBC=sum(r['change_class']=='CBC' and r['same_mode_25C_pair_retained'] for r in calls),temperature_robust_hCBC=sum(r['change_class']=='hCBC' and r['same_mode_25C_pair_retained'] for r in calls),other_mode_robust_eligible_pairs=sum(r['eligible_p_ge05_and_applicable_quality'] and r['other_mode_37C_pair_retained'] for r in rows),other_mode_robust_CBC=sum(r['change_class']=='CBC' and r['other_mode_37C_pair_retained'] for r in calls),other_mode_robust_hCBC=sum(r['change_class']=='hCBC' and r['other_mode_37C_pair_retained'] for r in calls),joint_robust_eligible_pairs=sum(r['eligible_p_ge05_and_applicable_quality'] and r['joint_both_modes_both_temperatures'] for r in rows),joint_robust_CBC=sum(r['change_class']=='CBC' and r['joint_both_modes_both_temperatures'] for r in calls),joint_robust_hCBC=sum(r['change_class']=='hCBC' and r['joint_both_modes_both_temperatures'] for r in calls))
        expected=reference_summary[mode,a,b]
        assert all(expected[k]==str(v) for k,v in s.items()),(mode,a,b,'summary discrepancy')
        summaries.append(s)
    assert seen==set(previous),(mode,'missing or extra sharedpairs')
assert len(summaries)==992 and Counter(r['mode'] for r in summaries)=={'WINDOW':496,'CONTEXT':496}
table(OUT/'PRIMARY32_RECOMPUTED_BOTH_MODES_CBC_SUMMARY_R18.tsv',summaries)
table(OUT/'PRIMARY32_RECOMPUTED_ELIGIBLE_CHANGED_PAIRS_R18.tsv',eligible_changes)

# Boundary sensitivity: project frozen alternative241nt armatusfolds onto the
# unchanged239nt common span. Source-specific quality still applies per pair.
alt_orig=load(source(R16/'ITS2_structure/ALT_R15_241NT_ARMATUS_BOUNDARY_FOLDS_R16.json'))['records']
rename={old:k for k,old in original_alias.items()};altpt={}
for old,r in alt_orig.items():
    if old not in rename:continue
    k=rename[old];off=r['primary_window_offset_within_alt_0based'];altpt[k]={}
    for t,gg in r['folds'].items():
        aa={}
        for p0 in gg['mfe_pairs']:
            p=dict(p0);p['i']-=off;p['j']-=off
            if p['i'] in b2c['WINDOW'][k] and p['j'] in b2c['WINDOW'][k]:aa[b2c['WINDOW'][k][p['i']],b2c['WINDOW'][k][p['j']]]=p
        altpt[k][t]=aa
lookup={(r['mode'],frozenset((r['a'],r['b']))):r for r in summaries}
sens=[]
for a,b in combinations(ids,2):
    if a not in altpt and b not in altpt:continue
    ap=altpt.get(a,pt['WINDOW'][a]);bp=altpt.get(b,pt['WINDOW'][b]);rr=[]
    for col in set(ap['37'])&set(bp['37']):
        p,q=ap['37'][col],bp['37'][col]
        if min(p['probability'],q['probability'])<.5 or p['bases'] not in CAN or q['bases'] not in CAN or not quality('WINDOW',a,p) or not quality('WINDOW',b,q):continue
        stable=col in ap['25'] and col in bp['25'] and min(ap['25'][col]['probability'],bp['25'][col]['probability'])>=.5
        _,c37=cross('WINDOW',a,b,p,q,'37');_,c25=cross('WINDOW',a,b,p,q,'25')
        rr.append(dict(change=classify(p['bases'],q['bases']),joint=stable and c37 and c25))
    primary=lookup['WINDOW',frozenset((a,b))];cbc=sum(r['change']=='CBC' for r in rr);h=sum(r['change']=='hCBC' for r in rr)
    sens.append(dict(a=a,b=b,secondary_241prediction_eligible_pairs_within_current_span=len(rr),secondary_CBC=cbc,secondary_hCBC=h,secondary_joint_full_context25_37_CBC=sum(r['change']=='CBC' and r['joint'] for r in rr),secondary_joint_full_context25_37_hCBC=sum(r['change']=='hCBC' and r['joint'] for r in rr),primary_current_R16_239_CBC=primary['eligible_CBC'],primary_current_R16_239_hCBC=primary['eligible_hCBC'],CBC_count_changed=cbc!=primary['eligible_CBC'],hCBC_count_changed=h!=primary['eligible_hCBC']))
old_sens=tab(source(S/'PRIMARY32_R15_241NT_ARMATUS_BOUNDARY_CBC_SENSITIVITY_R17.tsv'))
assert len(sens)==len(old_sens)==61
for r,o in zip(sens,old_sens):assert all(o[k]==str(v) for k,v in r.items()),r
assert sum(r['CBC_count_changed'] for r in sens)==0 and sum(r['hCBC_count_changed'] for r in sens)==18
table(OUT/'PRIMARY32_RECOMPUTED_ARMATUS_BOUNDARY_SENSITIVITY_R18.tsv',sens)
qa=dict(status='PASS_RECOMPUTED_992_SUMMARIES_FROM_FOLDS_ALIGNMENTS_RAW_QUALITY',structural_records=32,primary_local_units=7,external_stocks=3,public_reference_records=22,contexts=2,pairs_per_context=496,pair_mode_summaries=992,all_shared_pair_rows_recomputed_and_matched=pair_count,eligible_changed_pair_rows=len(eligible_changes),all_reconstructed_numeric_and_eligibility_fields_match_R17=True,independent_refolding_performed=False,alignment_or_coordinate_changes=False,window_alignment_columns=246,context_alignment_columns=259,quality_source='Original per-base Phred/strand tables for each chosen source; publicreferencePhredunknown remains explicit',boundary_comparisons=61,boundary_CBC_changes=0,boundary_hCBC_changes=18,inputs=inputs)
dump(HERE/'STRUCTURE32_RECOMPUTATION_QA_R18.json',qa)
print(json.dumps({k:v for k,v in qa.items() if k not in ['inputs','quality_source']},ensure_ascii=False))
```
