## Supplementary data: Excel tables, sequences and reproducibility files for "Phylogeny and taxonomic affinities of *Desmodesmus* (Chlorophyceae) from moss and leaf samples in the Can Gio mangrove landscape, Vietnam": README_PORTABLE_MORPHOLOGY64_R19.txt

TABLE FORMAT NOTE — 10 December 2026
Former TSV source tables are supplied as XLSX workbooks. Original TSV names in historical descriptions and command-line examples below refer to inputs restored locally by Restore_analysis_tables.py. Table_conversion_index.json maps each source table to its workbook. FILES_SHA256.json is the current archive manifest.

R19 — BỘ HÌNH THÁI CHÍNH 64 HÌNH CHIẾU / 16 TRƯỜNG ẢNH

Bảng chính nằm trong tables; ba hình nằm trong figures.
Tái tạo 7 tệp bảng phân tích, FASTA và QA bằng Python chuẩn, không cần G:, R17/R18 hay thư viện bên ngoài:
python -I -S reproduce_morphology64_r19.py --input-dir reproduction_inputs --output-dir tables_reproduced

Bảng SOURCE_FIELD16_QUALITY_AND_PROVENANCE_R19.xlsx là biên bản kiểm tra nguồn ảnh, tách khỏi 7 tệp được tái tạo bởi mã lõi. Bốn tệp trong reproduction_inputs là dữ liệu nguồn đóng băng và metadata quan sát. Hai bảng gốc vẫn chứa đường dẫn ảnh như trường provenance; mã tái tạo bảng không mở các đường dẫn đó.

Mã render_morphology64_figures_r19.py dùng matplotlib/numpy/Pillow. Với ảnh gốc sao chép sang thư mục khác, dùng --source-image-dir FOLDER; mã tìm ảnh theo SHA-256. Font Arial có thể được thay bởi font dự phòng của matplotlib khi không có trên máy. Hình xuất rộng 17 cm, TIFF RGB 600 dpi, PDF, SVG và PNG 300 dpi.

64 là bộ chính. Bốn số đo của CCAH033_1_22 nằm ngoài bộ này vì hình học ảnh xuất chưa xác minh. Phân tích điều kiện 68 được giữ ở hồ sơ R18 lưu trữ, không dùng cho kết luận chính R19.

Nhãn image_state/type_image_class cũ chỉ phục vụ truy nguyên. Cột arrangement_class_observed ghi cách sắp xếp nhìn thấy trên vùng đo; hình dạng thân được mô tả riêng. Bốn mã CCAH0177/0178/0179/0181 cùng toàn vùng ITS2 246 nt và cùng một nguồn lá.
