## Supplementary data: Excel tables, sequences and reproducibility files for "Phylogeny and taxonomic affinities of *Desmodesmus* (Chlorophyceae) from moss and leaf samples in the Can Gio mangrove landscape, Vietnam": render_morphology64_figures_r19.py

```
from pathlib import Path
from collections import defaultdict
import argparse,csv,json,hashlib,sys

HERE=Path(__file__).resolve().parent
sys.path.insert(0,str(HERE.parents[1]/'B19_CCAH030_ANALYSIS_20261109/structure/pydeps'))
import numpy as np
import matplotlib
matplotlib.use('Agg')
import matplotlib.pyplot as plt
from matplotlib.lines import Line2D
from matplotlib.ticker import FuncFormatter
from PIL import Image

plt.rcParams.update({'font.family':'Arial','font.size':7.7,'pdf.fonttype':42,'svg.fonttype':'none','axes.unicode_minus':False})
WIDTH=17/2.54
COLORS={'T4':'#008479','T5':'#008479','T6':'#d95f02','T7':'#3974b3'}
LEAFCOLORS={'CCAH0177':'#3974b3','CCAH0178':'#138f35','CCAH0179':'#bc2481','CCAH0181':'#df606e'}
ORDER=['T4_ROW','T5_ROW','T6_ROW','T7_NO_FOUR_ROW','T7_ROW']
LABELS=['T4','T5','T6','T7-N','T7-H']

def read(name):
    with (HERE/'tables'/name).open(encoding='utf-8-sig',newline='') as f:return list(csv.DictReader(f,delimiter='\t'))

def sha(p):return hashlib.sha256(Path(p).read_bytes()).hexdigest()
def comma(x,_):return ('%g'%x).replace('.',',')

def export(fig,stem,folder):
    fig.savefig(folder/(stem+'.png'),dpi=300,facecolor='white')
    fig.savefig(folder/(stem+'.pdf'),facecolor='white')
    fig.savefig(folder/(stem+'.svg'),facecolor='white')
    fig.savefig(folder/(stem+'.tif'),dpi=600,facecolor='white',pil_kwargs={'compression':'tiff_lzw'})
    p=folder/(stem+'.tif')
    with Image.open(p) as im:
        if im.mode=='RGBA':
            assert im.getchannel('A').getextrema()==(255,255)
            rgb=im.convert('RGB');rgb.save(p,compression='tiff_lzw',dpi=(600,600))
        else:assert im.mode=='RGB'
    plt.close(fig)

def clean(ax):
    ax.spines[['top','right']].set_visible(False)
    ax.grid(axis='y',color='#e7e9eb',lw=.5,zorder=0)
    ax.yaxis.set_major_formatter(FuncFormatter(comma))
    ax.tick_params(length=3,pad=2)

def render_primary(folder):
    obs=read('PRIMARY64_PROFILE_SOURCE_AND_ARRANGEMENT_R19.tsv')
    fields=read('FIELD16_MORPHOMETRY_ARRANGEMENT_R19.tsv')
    summary=read('TYPE_BY_OBSERVED_ARRANGEMENT_PRIMARY64_R19.tsv')
    fig,axs=plt.subplots(1,3,figsize=(WIDTH,4.65))
    metrics=[('length_um','Dài thân (µm)'),('width_um','Rộng thân (µm)'),('aspect_ratio','Dài/rộng')]
    for j,(ax,(metric,ylabel)) in enumerate(zip(axs,metrics)):
        for x,cls in enumerate(ORDER):
            rr=[r for r in obs if r['type_arrangement_class']==cls]
            color=COLORS[rr[0]['ITS2_analytical_type']]
            yy=[float(r[metric+'_recomputed']) for r in rr]
            xx=x+np.linspace(-.17,.17,len(rr))
            marker='o' if cls!='T7_NO_FOUR_ROW' else 's'
            ax.scatter(xx,yy,s=14,c=color,marker=marker,edgecolors='none',alpha=.85,zorder=3)
            ff=[r for r in fields if r['type_arrangement_class']==cls]
            ax.scatter(x+np.linspace(-.13,.13,len(ff)),[float(r[metric+'_median']) for r in ff],s=25,marker='D',facecolors='white',edgecolors='#222222',linewidths=.65,zorder=5)
            ax.text(x,1.01,str(len(rr))+'/'+str(len(ff)),transform=ax.get_xaxis_transform(),ha='center',va='bottom',fontsize=6.8)
        ax.set_xlim(-.5,4.5);ax.set_xticks(range(5),LABELS);ax.set_ylabel(ylabel);clean(ax)
        ax.text(-.08,1.09,chr(65+j),transform=ax.transAxes,fontweight='bold',fontsize=10)
        ax.tick_params(axis='x',labelsize=6.8)
    fig.suptitle('Hình chiếu thân theo kiểu ITS2 và tổ chức tế bào quan sát',fontsize=9.6,y=.985,fontweight='bold')
    fig.text(.5,.935,'64 hình chiếu / 16 trường ảnh; số trên mỗi lớp: hình chiếu / trường',ha='center',fontsize=7.2)
    handles=[Line2D([],[],marker='o',color='none',markerfacecolor='#555555',markeredgecolor='none',markersize=4,label='Hình chiếu thân'),Line2D([],[],marker='D',color='none',markerfacecolor='white',markeredgecolor='#222222',markersize=4,label='Trung vị trường ảnh')]
    fig.legend(handles=handles,loc='lower center',bbox_to_anchor=(.5,.092),ncol=2,frameon=False,fontsize=7.4)
    fig.text(.5,.057,'T7-N: không thấy hàng bốn rõ; T7-H: tập đoàn hàng bốn.',ha='center',fontsize=7.0)
    fig.text(.5,.025,'T4–T6: có tập đoàn dạng hàng trong vùng đo.',ha='center',fontsize=7.0)
    fig.subplots_adjust(left=.075,right=.99,top=.84,bottom=.245,wspace=.39)
    export(fig,'MORPHOMETRY_PRIMARY64_ARRANGEMENT_R19',folder)

def render_leaf_paired(folder):
    obs=read('PRIMARY64_PROFILE_SOURCE_AND_ARRANGEMENT_R19.tsv')
    leaf=[r for r in obs if r['ITS2_analytical_type']=='T7']
    fields=read('FIELD16_MORPHOMETRY_ARRANGEMENT_R19.tsv')
    fields=[r for r in fields if r['ITS2_type']=='T7']
    fig,axs=plt.subplots(1,3,figsize=(WIDTH,4.5))
    metrics=[('length_um','Dài thân (µm)'),('width_um','Rộng thân (µm)'),('aspect_ratio','Dài/rộng')]
    for j,(ax,(metric,ylabel)) in enumerate(zip(axs,metrics)):
        for ci,code in enumerate(LEAFCOLORS):
            med=[]
            for x,arr in enumerate(['NO_FOUR_CELL_ROW_OBSERVED','ROW_COENOBIA_VISIBLE']):
                rr=[r for r in leaf if r['culture_code']==code and r['arrangement_class_observed']==arr]
                yy=[float(r[metric+'_recomputed']) for r in rr]
                xx=x+(ci-1.5)*.055+np.linspace(-.045,.045,len(rr))
                ax.scatter(xx,yy,s=13,c=LEAFCOLORS[code],alpha=.60,edgecolors='none',marker='o' if x==0 else 's',zorder=3)
                ff=next(r for r in fields if r['culture_code']==code and r['arrangement_class_observed']==arr)
                med.append(float(ff[metric+'_median']))
            ax.plot([0+(ci-1.5)*.055,1+(ci-1.5)*.055],med,c=LEAFCOLORS[code],lw=.9,marker='D',markersize=4,markerfacecolor='white',markeredgewidth=.8,zorder=4)
        ax.set_xlim(-.32,1.32);ax.set_xticks([0,1],['Không thấy\nhàng bốn rõ','Tập đoàn\nhàng bốn']);ax.set_ylabel(ylabel);clean(ax)
        ax.text(-.08,1.04,chr(65+j),transform=ax.transAxes,fontweight='bold',fontsize=10)
        ax.tick_params(axis='x',labelsize=7.0)
    fig.suptitle('Các trường ảnh T7 cùng toàn vùng ITS2 246 nt',fontsize=10,y=.985,fontweight='bold')
    fig.text(.5,.932,'Bốn mã lưu giữ từ một nguồn lá; mỗi mã có hai trường ảnh được chọn',ha='center',fontsize=7.4)
    handles=[Line2D([],[],c=c,marker='D',markerfacecolor='white',markeredgewidth=.8,markersize=4,lw=.8,label=k) for k,c in LEAFCOLORS.items()]
    fig.legend(handles=handles,loc='lower center',bbox_to_anchor=(.5,.12),ncol=4,frameon=False,fontsize=7.2,handlelength=1.3,columnspacing=.9)
    fig.text(.5,.072,'Điểm nhỏ: hình chiếu thân; hình thoi: trung vị trường ảnh.',ha='center',fontsize=7.3)
    fig.text(.5,.029,'Đường nối ghép hai trường cùng mã; không biểu diễn chuyển dạng theo thời gian.',ha='center',fontsize=7.0)
    fig.subplots_adjust(left=.075,right=.99,top=.84,bottom=.28,wspace=.39)
    export(fig,'LEAF_T7_PAIRED_FIELDS_PRIMARY64_R19',folder)

def render_leaf_gallery(folder,source_image_dir):
    obs=read('PRIMARY64_PROFILE_SOURCE_AND_ARRANGEMENT_R19.tsv')
    index=json.loads((HERE/'reproduction_inputs/FROZEN_SOURCE_REVIEW_INDEX_16_R19.json').read_text(encoding='utf-8'))
    lookup={(r['code'],r['field']):r for r in index}
    fieldrows=read('FIELD16_MORPHOMETRY_ARRANGEMENT_R19.tsv')
    images={}
    if source_image_dir:
        needed={r['source_sha256'] for r in fieldrows}
        for p in source_image_dir.rglob('*'):
            if p.is_file() and p.suffix.lower() in ['.png','.jpg','.jpeg','.tif','.tiff']:
                h=sha(p)
                if h in needed:images[h]=p
    fig,axs=plt.subplots(2,4,figsize=(WIDTH,4.6))
    proofs=[]
    for ci,code in enumerate(LEAFCOLORS):
        for ri,arr in enumerate(['NO_FOUR_CELL_ROW_OBSERVED','ROW_COENOBIA_VISIBLE']):
            field=next(r for r in fieldrows if r['culture_code']==code and r['arrangement_class_observed']==arr)
            ix=lookup[(code,field['image_id_as_stored'])]
            p=images.get(field['source_sha256'],Path(field['source_path_as_stored']))
            assert sha(p)==field['source_sha256']
            with Image.open(p) as im:crop=im.convert('RGB').crop(tuple(ix['review_crop_box']))
            footer=max(180,int(crop.width*.16))
            canvas=Image.new('RGB',(crop.width,crop.height+footer),'white');canvas.paste(crop,(0,0))
            assert canvas.crop((0,0,crop.width,crop.height)).tobytes()==crop.tobytes()
            scale=float(next(r for r in obs if r['image_id_as_stored']==field['image_id_as_stored'])['um_per_px_recomputed'])
            bar=5/scale
            x0=25;y0=crop.height+footer*.25
            ax=axs[ri,ci];ax.imshow(canvas,interpolation='none');ax.axis('off');ax.set_anchor('N')
            ax.plot([x0,x0+bar],[y0,y0],color='black',lw=1.5)
            ax.text(x0,crop.height+footer*.68,'5 µm',fontsize=6.8,ha='left',va='center')
            ax.text(.01,1.02,chr(65+ri*4+ci),transform=ax.transAxes,fontweight='bold',fontsize=10)
            if ri==0:ax.set_title(code,fontsize=8.2,pad=9)
            proofs.append(dict(culture_code=code,source_field_as_stored=field['image_id_as_stored'],source_sha256=field['source_sha256'],source_crop_box=ix['review_crop_box'],crop_pixel_sha256=hashlib.sha256(crop.tobytes()).hexdigest(),source_crop_pixels_preserved_before_figure_render=True,added_scale_bar_um=5,scale_bar_native_px=bar,arrangement_class_observed=arr))
    fig.suptitle('Các trường ảnh cùng kiểu ITS2 T7',fontweight='bold',fontsize=10,y=.99)
    fig.text(.5,.925,'A–D: không thấy hàng bốn rõ trong vùng đo',ha='center',fontsize=7.5)
    fig.text(.5,.485,'E–H: tập đoàn dạng hàng bốn',ha='center',fontsize=7.5)
    fig.text(.5,.025,'Các cặp cột là trường ảnh khác nhau của cùng mã lưu giữ; thước mới: 5 µm.',ha='center',fontsize=7)
    fig.subplots_adjust(left=.025,right=.99,top=.84,bottom=.09,hspace=.42,wspace=.13)
    export(fig,'LEAF_T7_OBSERVED_ARRANGEMENT_GALLERY_R19',folder)
    (folder/'LEAF_GALLERY_SOURCE_PIXEL_PROOF_R19.json').write_text(json.dumps(proofs,ensure_ascii=False,indent=2)+'\n',encoding='utf-8')

if __name__=='__main__':
    p=argparse.ArgumentParser();p.add_argument('--source-image-dir',type=Path);a=p.parse_args()
    out=HERE/'figures';out.mkdir(exist_ok=True)
    render_primary(out);render_leaf_paired(out);render_leaf_gallery(out,a.source_image_dir)
    print('Rendered3figures:RGB600dpiTIFF,PDF,SVG,PNG')
```
