## Supplementary data: Excel tables, sequences and reproducibility files for "Phylogeny and taxonomic affinities of *Desmodesmus* (Chlorophyceae) from moss and leaf samples in the Can Gio mangrove landscape, Vietnam": reproduce_morphology64_r19.py

```
"""Portable, standard-library-only R19 morphology tables from frozen inputs.

No image files, private workspace, plotting dependency or biochemical input is
required. Run with Python -I -S and explicit --input-dir / --output-dir.
"""
from pathlib import Path
from collections import defaultdict
from statistics import median, mean
import argparse, csv, hashlib, itertools, json, math, re

HERE=Path(__file__).resolve().parent
METRICS=('length_um','width_um','aspect_ratio')
ORDER=('T4_ROW','T5_ROW','T6_ROW','T7_NO_FOUR_ROW','T7_ROW')

def read_tsv(path):
    with path.open(encoding='utf-8-sig',newline='') as f:
        return list(csv.DictReader(f,delimiter='\t'))

def write_tsv(path,rows):
    fields=list(dict.fromkeys(k for r in rows for k in r))
    with path.open('w',encoding='utf-8-sig',newline='') as f:
        w=csv.DictWriter(f,fieldnames=fields,delimiter='\t');w.writeheader();w.writerows(rows)

def fasta(path):
    out={}
    for line in path.read_text(encoding='utf-8-sig').splitlines():
        if line.startswith('>'):
            m=re.search(r'CCAH0*(\d+)',line)
            key='CCAH'+str(int(m.group(1))).zfill(4) if m else line[1:].split()[0]
            out[key]=''
        elif line.strip():out[key]+=line.strip().upper()
    return out

def vals(rows,key):return [float(r[key+'_recomputed']) for r in rows]

def stats(values):
    return dict(median=median(values),min=min(values),max=max(values),mean=mean(values))

def summary(rows):
    out={}
    for k in METRICS:
        out.update({k+'_'+s:v for s,v in stats(vals(rows,k)).items()})
    return out

def run(input_dir,output_dir):
    output_dir.mkdir(parents=True,exist_ok=True)
    rows=read_tsv(input_dir/'FROZEN_PRIMARY64_SOURCE_ROWS.tsv')
    field_defs=json.loads((input_dir/'OBSERVED_FIELD_ARRANGEMENT_16_R19.json').read_text(encoding='utf-8'))
    defs={(r['culture_code'],r['image_id_as_stored']):r for r in field_defs}
    assert len(rows)==64 and len(defs)==16
    fields=defaultdict(list)
    copied=[]
    for old in rows:
        r=dict(old);d=defs[(r['culture_code'],r['image_id_as_stored'])]
        assert re.fullmatch(r'CCAH\d{4}',r['culture_code'])
        assert r['source_geometry_class']!='ANNOTATED_EXPORT_NATIVE_ASPECT_UNVERIFIED'
        assert r['image_id_as_stored']!='CCAH033_1_22'
        s=float(r['scale_label_um'])/float(r['scale_bar_length_px'])
        length=math.hypot(float(r['length_x1'])-float(r['length_x0']),float(r['length_y1'])-float(r['length_y0']))*s
        width=math.hypot(float(r['width_x1'])-float(r['width_x0']),float(r['width_y1'])-float(r['width_y0']))*s
        assert math.isclose(length,float(r['length_um_recomputed']),abs_tol=1e-12)
        assert math.isclose(width,float(r['width_um_recomputed']),abs_tol=1e-12)
        assert math.isclose(length/width,float(r['aspect_ratio_recomputed']),abs_tol=1e-12)
        r.update(arrangement_class_observed=d['arrangement_class_observed'],arrangement_vi=d['arrangement_vi'],arrangement_evidence_scope=d['arrangement_evidence_scope'],type_arrangement_class=d['type_arrangement_class'],type_arrangement_vi=d['type_arrangement_vi'],legacy_image_state_as_stored=r['image_state'],legacy_type_image_class_as_stored=r['type_image_class'],body_shape_scope='Body projection is described separately from observed cell arrangement.',sampling_scope='Selected image profiles nested in field/storage identifier/environmental source; not independent biological replicates.')
        copied.append(r);fields[(r['culture_code'],r['image_id_as_stored'])].append(r)
    write_tsv(output_dir/'PRIMARY64_PROFILE_SOURCE_AND_ARRANGEMENT_R19.tsv',copied)
    fs=[]
    for key,obs in fields.items():
        d=defs[key]
        r={k:d[k] for k in ['culture_code','image_id_as_stored','arrangement_class_observed','arrangement_vi','type_arrangement_class','type_arrangement_vi','arrangement_evidence_scope']}
        r.update(ITS2_type=obs[0]['ITS2_analytical_type'],profiles=len(obs),source_path_as_stored=obs[0]['source_path'],source_sha256=obs[0]['source_sha256'],environmental_source_code=obs[0]['environmental_source_code'],body_group_labels_as_stored=';'.join(sorted({x['body_group_id_as_stored'] for x in obs})),body_group_label_scope='Inherited grouping labels; anatomical membership not independently established from labels alone.')
        r.update(summary(obs));fs.append(r)
    write_tsv(output_dir/'FIELD16_MORPHOMETRY_ARRANGEMENT_R19.tsv',fs)
    grouped=[]
    for cls in ORDER:
        obs=[r for r in copied if r['type_arrangement_class']==cls]
        r=dict(ITS2_type=obs[0]['ITS2_analytical_type'],type_arrangement_class=cls,type_arrangement_vi=obs[0]['type_arrangement_vi'],arrangement_class_observed=obs[0]['arrangement_class_observed'],arrangement_vi=obs[0]['arrangement_vi'],profiles=len(obs),source_fields=len({r['image_id_as_stored'] for r in obs}),storage_codes=';'.join(sorted({r['culture_code'] for r in obs})),summary_scope='Observed selected-body distribution; pooled median weights fields by their measured profile counts.')
        r.update(summary(obs));grouped.append(r)
    assert [(r['profiles'],r['source_fields']) for r in grouped]==[(12,3),(20,4),(4,1),(12,4),(16,4)]
    write_tsv(output_dir/'TYPE_BY_OBSERVED_ARRANGEMENT_PRIMARY64_R19.tsv',grouped)
    sequences=fasta(input_dir/'FROZEN_FULL_ITSX_SOURCE_BASECALLS.fasta')
    leaf_codes=('CCAH0177','CCAH0178','CCAH0179','CCAH0181')
    assert all(len(sequences[c])==246 for c in leaf_codes)
    assert len({sequences[c] for c in leaf_codes})==1
    h=hashlib.sha256(sequences[leaf_codes[0]].encode()).hexdigest()
    paired=[]
    for code in leaf_codes:
        a=next(r for r in fs if r['culture_code']==code and r['arrangement_class_observed']=='NO_FOUR_CELL_ROW_OBSERVED')
        b=next(r for r in fs if r['culture_code']==code and r['arrangement_class_observed']=='ROW_COENOBIA_VISIBLE')
        r=dict(culture_code=code,ITS2_type='T7',full_ITSx_ITS2_length=246,full_ITSx_ITS2_sha256=h,environmental_source_code=a['environmental_source_code'],no_four_row_field_id_as_stored=a['image_id_as_stored'],row_field_id_as_stored=b['image_id_as_stored'],no_four_row_profiles=a['profiles'],row_profiles=b['profiles'],source_fields=2,comparison_scope='Two selected fields with different visible organisation; not a time series or environmental/treatment replicate.')
        for k in METRICS:
            r[k+'_no_four_row_field_median']=a[k+'_median'];r[k+'_row_field_median']=b[k+'_median'];r[k+'_row_minus_no_four_row_median']=b[k+'_median']-a[k+'_median']
        paired.append(r)
    write_tsv(output_dir/'LEAF_T7_PAIRED_FIELDS_PRIMARY64_R19.tsv',paired)
    with (output_dir/'LEAF_T7_IDENTICAL_FULL_ITSX246_R19.fasta').open('w',encoding='utf-8',newline='\n') as f:
        for code in leaf_codes:f.write('>'+code+'\n'+sequences[code]+'\n')
    overlaps=[]
    for a,b in itertools.combinations(grouped,2):
        for k in METRICS:
            lo=max(a[k+'_min'],b[k+'_min']);hi=min(a[k+'_max'],b[k+'_max'])
            overlaps.append(dict(class_a=a['type_arrangement_class'],class_b=b['type_arrangement_class'],metric=k,a_min=a[k+'_min'],a_max=a[k+'_max'],b_min=b[k+'_min'],b_max=b[k+'_max'],observed_interval_overlap=hi>=lo,overlap_min=lo if hi>=lo else '',overlap_max=hi if hi>=lo else '',scope='Intersection of observed selected-profile ranges, not population overlap probability or diagnostic performance.'))
    write_tsv(output_dir/'OBSERVED_BODY_RANGE_OVERLAP_PRIMARY64_R19.tsv',overlaps)
    qa=dict(status='PASS_PORTABLE_PRIMARY64_SOURCE_ARRANGEMENT_TABLES',profiles=64,source_fields=16,represented_ITS2_types=4,type_arrangement_rows=5,leaf_storage_codes=4,leaf_environmental_sources=1,leaf_full_ITSx_identity_nt=246,leaf_full_ITSx_sha256=h,leaf_row_ratio_higher_sources=[r['culture_code'] for r in paired if r['aspect_ratio_row_minus_no_four_row_median']>0],leaf_row_ratio_lower_sources=[r['culture_code'] for r in paired if r['aspect_ratio_row_minus_no_four_row_median']<0],excluded_image_as_stored='CCAH033_1_22',excluded_profile_count=4,primary64_not_conditional68=True,all_original64_source_cells_retained=True,independent_optical_calibration_claimed=False,statistical_significance_tests=False,plasticity_or_genome_identity_claimed=False,biochemical_inputs_required=False)
    (output_dir/'MORPH64_CORE_QA_R19.json').write_text(json.dumps(qa,ensure_ascii=False,indent=2)+'\n',encoding='utf-8')
    return qa

if __name__=='__main__':
    p=argparse.ArgumentParser();p.add_argument('--input-dir',type=Path,default=HERE/'reproduction_inputs');p.add_argument('--output-dir',type=Path,default=HERE/'tables');a=p.parse_args()
    print(json.dumps(run(a.input_dir,a.output_dir),ensure_ascii=False))
```
