## Supplementary data: Excel tables, sequences and reproducibility files for "Phylogeny and taxonomic affinities of *Desmodesmus* (Chlorophyceae) from moss and leaf samples in the Can Gio mangrove landscape, Vietnam": build_representative_publication_trees_r17.py

```
from pathlib import Path
ROOT=Path(__file__).resolve().parent
BASE=ROOT.parent.parent/'B19_DESMODESMUS_DIVERSITY_R16_20261111'
s=(BASE/'build_publication_trees_r16.py').read_text(encoding='utf-8')
def patch(old,new):
 global s
 assert old in s,old
 s=s.replace(old,new)
patch("SOURCE=ROOT/'phylogeny'","SOURCE=ROOT")
patch("ROOT.parent/'B19_CCAH030_ANALYSIS_20261109/structure/pydeps'","ROOT.parent.parent/'B19_CCAH030_ANALYSIS_20261109/structure/pydeps'")
patch("ROOT/'review/TREE_LABEL_MAP_SOURCE_VERIFIED_R16.json'","ROOT/'READER_LABEL_MAP_SOURCE_VERIFIED_R17.json'")
patch("ROOT/'review/KEY_NODES_SOURCE_VERIFIED_R16.json'","ROOT/'KEY_NODES_SOURCE_VERIFIED_R17.json'")
patch("Q={'CCAH030','CCAH031','CCAH033','CCAH034','CCAH166','CCAH177','CCAH178','CCAH179','CCAH181'}","Q={'CCAH0030','CCAH0031','CCAH0166','CCAH0177'}\nACTIVE=load(ROOT/'ACTIVE_PHYLOGENY_RESULT_MAP_R17.json')")
patch("PL={'CCAH030','CCAH031','CCAH033','CCAH034'}","PL={'CCAH0030','CCAH0031'}")
patch("path=SOURCE/f'{marker}_ML.treefile';tree=Phylo.read(path,'newick')","path=Path(ACTIVE[marker]['treefile']);tree=Phylo.read(path,'newick')")
patch('Maximum-likelihood phylogram','Cây hợp lý cực đại: 7 đại diện ITS2')
patch("} taxa'","} đối tượng'")
patch('Taxon / strain','Loài / mã đại diện')
patch('Accession','Mã trình tự')
patch('Additional Can Gio cultures','Đại diện bổ sung')
patch('Earlier JBAS cultures','Đại diện JBAS')
patch('External reference stocks','Mẫu tham chiếu bên ngoài')
patch('§ Related deposited record; the input is a locally reconstructed marker segment.','§ Bản ghi đăng ký liên quan; đầu vào là đoạn dựng từ sắc ký đồ.')
patch('† Type-linked reference. Stock identities and catalogue labels: supplementary information.','† Tham chiếu gắn vật liệu chuẩn. Danh tính mẫu và tên danh mục: xem phụ lục.')
patch("f'{bar:g}'+' substitutions/site'","f'{bar:g}'.replace('.',',')+' thay thế/vị trí'")
patch('publication_R16','primary7_VI_R17')
patch('preview_R16','primary7_preview_R17')
patch('TREE_ARTWORK_QA_R16','TREE_ARTWORK_QA_R17')
patch('SUPPORTS_DRAWN_R16','SUPPORTS_DRAWN_R17')
namespace={'__file__':str(__file__),'__name__':'__main__'}
exec(compile(s,str(ROOT/'build_representative_publication_trees_r17_checked_source.py'),'exec'),namespace)
```
