## Supplementary data: Excel tables, sequences and reproducibility files for "Phylogeny and taxonomic affinities of *Desmodesmus* (Chlorophyceae) from moss and leaf samples in the Can Gio mangrove landscape, Vietnam": build_UPA_representative_publication_r17.py

```
from pathlib import Path
from collections import defaultdict
from copy import deepcopy
import sys,json,hashlib
O=Path(__file__).resolve().parent;W=O.parent.parent;F=O/'figures';F.mkdir(exist_ok=True);Q=O/'qa';Q.mkdir(exist_ok=True)
sys.path.insert(0,str(W/'B19_CCAH030_ANALYSIS_20261109/structure/pydeps'))
from Bio import Phylo
from PIL import Image
import matplotlib
matplotlib.use('Agg')
import matplotlib.pyplot as plt
plt.rcParams.update({'font.family':'Arial','font.size':8.5,'pdf.fonttype':42,'ps.fonttype':42,'svg.fonttype':'none'})
sha=lambda p:hashlib.sha256(p.read_bytes()).hexdigest()
path=O/'UPA23S_ML.treefile';tree=Phylo.read(path,'newick');before=deepcopy(tree);names={x.name for x in tree.get_terminals()};outgroup=next(n for n in names if n.startswith('NC_008101.1'))
def splits(t):
 allset={x.name for x in t.get_terminals()};a=defaultdict(float)
 for node in t.find_clades():
  if node is t.root:continue
  d={x.name for x in node.get_terminals()};c=allset-d;k=min((tuple(sorted(d)),tuple(sorted(c))),key=lambda x:(len(x),x));a[k]+=node.branch_length or 0
 return a
old=splits(tree);oldpair={(a,b):tree.distance(a,b) for a in names for b in names if a<b};L=next(x.branch_length for x in tree.get_terminals() if x.name==outgroup)
tree.root_with_outgroup(outgroup,outgroup_branch_length=L/2)
# Bio.Phylo can add the new outgroup half to the old pendant length. Explicitly
# split this one original edge into two halves; all other edges are untouched.
assert len(tree.root.clades)==2
for x in tree.root.clades:x.branch_length=L/2
new=splits(tree);assert set(old)==set(new) and max(abs(old[k]-new[k]) for k in old)<1e-12
assert max(abs(tree.distance(a,b)-d) for (a,b),d in oldpair.items())<1e-12
tree.ladderize(reverse=True)
oldmeta=json.loads((W/'B19_DESMODESMUS_DIVERSITY_R15_20261111/article_review/UPA23S_LABEL_SOURCE_VERIFIED_R15.json').read_text(encoding='utf-8'));labels={r['tree_tip']:r for r in oldmeta};source_map=json.loads((O/'UPA_REPRESENTATIVE_SOURCE_MAP_R17.json').read_text(encoding='utf-8'));mapped={r['new_analysis_id']:r['source_id'] for r in source_map};meta=[]
for name in names:
 r=dict(labels[mapped[name]]);r['source_original_tree_tip']=r['tree_tip'];r['tree_tip']=name
 if name.startswith('CCAH'):r['culture_display']=name
 meta.append(r)
mm={r['tree_tip']:r for r in meta};fig=plt.figure(figsize=(170/25.4,100/25.4),dpi=150);ax=fig.add_axes([0,0,1,1]);ax.set_xlim(0,170);ax.set_ylim(100,0);ax.axis('off');tips=tree.get_terminals();ys={t:19+i*60/(len(tips)-1) for i,t in enumerate(tips)};xs={tree.root:0.0}
def coords(c):
 for k in c.clades:xs[k]=xs[c]+(k.branch_length or 0);coords(k)
 if c not in ys:ys[c]=sum(ys[k] for k in c.clades)/len(c.clades)
coords(tree.root);scale=61/max(xs.values());px=lambda n:5+xs[n]*scale;segments=[]
def line(a,b,c,d):ax.plot([a,c],[b,d],c='#171717',lw=.72,zorder=1,solid_capstyle='butt');segments.append([a,b,c,d])
for c in tree.find_clades():
 if c.clades:line(px(c),min(ys[k] for k in c.clades),px(c),max(ys[k] for k in c.clades))
 for k in c.clades:line(px(c),ys[k],px(k),ys[k])
ax.text(5,4,'23S lục lạp (UPA) | Cây hợp lý cực đại',fontsize=9.7,fontweight='bold',va='center');ax.text(5,9,'7 đối tượng | 3 đại diện địa phương | 300 nt | HKY+F+I',fontsize=8.2,va='center');ax.text(70,14,'Loài / mã đại diện',fontsize=8,va='center');ax.text(149,14,'Mã trình tự',fontsize=8,va='center');texts=[]
for t in tips:
 r=mm[t.name];ax.plot([px(t),66.5],[ys[t],ys[t]],color='#bababa',lw=.28,ls=(0,(1,3)),zorder=0)
 if t.name.startswith('CCAH'):ax.scatter([68],[ys[t]],s=16,color='#d55e00',edgecolors='black',linewidths=.35,zorder=5)
 org=r['organism_for_display'].replace('Desmodesmus','D.').replace('Tetradesmus','T.');parts=[]
 if ' cf. ' in org:
  a,b=org.split(' cf. ');parts=[(a,True),(' cf. ',False),(b,True)]
 else:parts=[(org,True)]
 parts.append(('  '+r['culture_display'],False));x=70
 for s,it in parts:
  a=ax.text(x,ys[t],s,fontsize=8.5,fontstyle='italic' if it else 'normal',fontweight='bold' if t.name.startswith('CCAH') and not it and s.strip().startswith('CCAH') else 'normal',va='center');fig.canvas.draw();x+=a.get_window_extent(fig.canvas.get_renderer()).width/fig.dpi*25.4;texts.append(a)
 assert x<145,(t.name,x)
 if r['accession_display']:texts.append(ax.text(149,ys[t],r['accession_display'],fontsize=8,va='center'))
supports=[]
for c in tree.get_nonterminals():
 if c.name and '/' in c.name:
  values=tuple(map(float,c.name.split('/')))
  if max(values)<70:continue
  a=ax.text(px(c)-1,ys[c]-1.5,c.name,fontsize=8,ha='right',va='center',bbox={'facecolor':'white','edgecolor':'none','pad':.24},zorder=5);texts.append(a);supports.append({'support':c.name,'descendants':sorted(x.name for x in c.get_terminals())})
line(5,85,5+.01*scale,85);texts.append(ax.text(5,88,'0,01 thay thế/vị trí',fontsize=7.5,va='center'));ax.scatter([6],[94],s=16,color='#d55e00',edgecolors='black',linewidths=.35);texts.append(ax.text(9,94,'Đại diện CCAH từ sắc ký đồ',fontsize=7.5,va='center'));texts.append(ax.text(88,94,'Hỗ trợ: SH-aLRT / UFBoot (%)',fontsize=7.5,va='center'))
fig.canvas.draw();renderer=fig.canvas.get_renderer();outside=[a.get_text() for a in texts if not fig.bbox.contains(*a.get_window_extent(renderer).get_points()[0]) or not fig.bbox.contains(*a.get_window_extent(renderer).get_points()[1])];assert not outside,outside
stem=F/'UPA23S_primary7_VI_R17'
for ext in ['pdf','svg']:fig.savefig(stem.with_suffix('.'+ext),facecolor='white')
fig.savefig(stem.with_suffix('.png'),dpi=600,facecolor='white');fig.savefig(Q/'UPA23S_primary7_native1000_R17.png',dpi=1000,facecolor='white')
with Image.open(Q/'UPA23S_primary7_native1000_R17.png') as image:image.convert('RGB').save(stem.with_suffix('.tif'),compression='tiff_lzw',dpi=(1000,1000))
plt.close(fig)
qa={'status':'GENERATED_SOURCE_GEOMETRY_VERIFIED_NATIVE_REVIEW_PENDING','source_tree':str(path),'source_sha256':sha(path),'tip_count':7,'local_representatives':3,'source_unrooted_edge_lengths_preserved':True,'all_source_pairwise_distances_preserved':True,'outgroup':outgroup,'root_operation':'Split original NC_008101 pendant edge into two equal halves; all other edges/supports preserved.','scale_mm_per_substitution':scale,'drawn_segments_mm':segments,'supports_drawn':supports,'physical_size_mm':[170,100],'font_taxon_pt':8.5,'font_support_pt':8,'all_text_inside_canvas':True,'reported_model':'HKY+F+I','primary_nt':300,'three_representative_complete_ACGT_sensitivity_nt':288,'plastomes_are_compartment_contexts_not_close_species_anchors':True}
(O/'UPA_PUBLICATION_ARTWORK_QA_R17.json').write_text(json.dumps(qa,ensure_ascii=False,indent=2),encoding='utf-8');(O/'UPA_READER_LABEL_MAP_R17.json').write_text(json.dumps(meta,ensure_ascii=False,indent=2),encoding='utf-8');print(json.dumps(qa,ensure_ascii=False),flush=True)
```
