## Supplementary data: Excel tables, sequences and reproducibility files for "Phylogeny and taxonomic affinities of *Desmodesmus* (Chlorophyceae) from moss and leaf samples in the Can Gio mangrove landscape, Vietnam": finalize_active_AU_completion_map_r17.py

```
from pathlib import Path
from datetime import datetime,timezone
import json,csv,hashlib,re
O=Path(__file__).resolve().parent;T=O/'topology_tests'
load=lambda p:json.loads(p.read_text(encoding='utf-8'));sha=lambda p:hashlib.sha256(p.read_bytes()).hexdigest();dump=lambda p,d:p.write_text(json.dumps(d,ensure_ascii=False,indent=2),encoding='utf-8')
old=T/'FINAL_AU_TWO_MASKS_COMPLETION_R17.json';initial=T/'INITIAL_AU_TWO_MASKS_COMPLETION_R17.json'
if old.exists() and load(old).get('status')=='COMPLETE':
 assert not initial.exists(),'Preserve an existing initial completion file'
 original_hash=sha(old);old.rename(initial);assert sha(initial)==original_hash
active=load(O/'ACTIVE_PHYLOGENY_RESULT_MAP_R17.json');summary=load(T/'FINAL_REPRESENTATIVE_AU_INTERPRETATION_R17.json');rows=list(csv.DictReader((T/'FINAL_REPRESENTATIVE_AU_RESULTS_R17.tsv').open(encoding='utf-8-sig'),delimiter='\t'));panels=[]
for marker,prefixname,ordername,candidatename in [('ITS2','FINAL_AU_AFTER_FREE_REFINEMENT_RELL10000','FINAL_FOUR_CANDIDATES_AFTER_FREE_REFINEMENT_ORDER.json','FINAL_FOUR_CANDIDATES_AFTER_FREE_REFINEMENT.newick'),('ITS2_unmasked_window','AU_THREE_TYPES_RELL10000','FOUR_CANDIDATE_TREE_ORDER_R17.json','FOUR_CANDIDATE_TREES_R17.newick')]:
 folder=T/marker;order=load(folder/ordername);report=folder/(prefixname+'.iqtree');free=Path(order[0]['source']);matrix=O/(marker+'_analysis.fasta');spec=load(folder/'PREPARED_AU_TESTS_R17.json');assert (free==Path(active['ITS2']['treefile'])) if marker=='ITS2' else free.name=='FREE_FIXED_PRIMARY_MODEL.treefile'
 model=re.search(r'Model of substitution:\s*([^\r\n]+)',report.read_text())[1].strip();assert model=='TIM2+F+G4'
 candidates=[{'order':i+1,'hypothesis':r['hypothesis'],'source_tree':r['source'],'source_tree_sha256':sha(Path(r['source'])),'search_logL':r['logL']} for i,r in enumerate(order)]
 record={'marker':marker,'status':'ACTIVE_FINAL_AU_PANEL','model_fixed_from_primary_BIC':'TIM2+G4','reported_model':'TIM2+F+G4','matrix':str(matrix),'matrix_sha256':sha(matrix),'free_tree_used_for_final_panel':str(free),'free_tree_sha256':sha(free),'actual_final_report':str(report),'actual_final_report_sha256':sha(report),'candidate_order_file':str(folder/ordername),'candidate_order_file_sha256':sha(folder/ordername),'four_candidate_tree_file':str(folder/candidatename),'four_candidate_tree_file_sha256':sha(folder/candidatename),'candidates':candidates,'hypothesis_target_groups':spec['hypotheses'],'RELL_replicates':10000,'source_report_results':[r for r in rows if r['alignment']==marker],'not_the_initial_primary_panel':True,'unmasked_AU_free_tree_distinct_from_unmasked_MFP_tree':marker=='ITS2_unmasked_window'}
 dump(folder/'FINAL_AU_PANEL_PROVENANCE_R17.json',record);panels.append(record)
completion={'status':'FINAL_ACTIVE_AU_COMPLETION_REFINED_PRIMARY_AND_FIXED_MODEL_UNMASKED','sealed_utc':datetime.now(timezone.utc).isoformat(),'model_fixed_across_masks':'TIM2+G4 (reported TIM2+F+G4)','constraint_searches':12,'search_seeds':[19030,29030],'RELL_per_final_panel':10000,'panels':panels,'final_result_table':str(T/'FINAL_REPRESENTATIVE_AU_RESULTS_R17.tsv'),'final_result_table_sha256':sha(T/'FINAL_REPRESENTATIVE_AU_RESULTS_R17.tsv'),'initial_pass_completion_preserved_as':str(initial),'initial_pass_completion_sha256':sha(initial),'initial_pass_is_not_active':True,'refinement_explanation':'A better reoptimized AU candidate was used as a free-start; the active primary free search and its fresh support replicates are ITS2_free_refined_ML. Both final candidate sets use the chosen primary model, and no final constrained candidate has higher likelihood than its final free candidate.'}
dump(T/'ACTIVE_AU_COMPLETION_MAP_R17.json',completion);dump(T/'FINAL_AU_TWO_MASKS_COMPLETION_R17.json',completion)
print(completion['status'],[(p['marker'],Path(p['actual_final_report']).name,Path(p['free_tree_used_for_final_panel']).name) for p in panels])
```
