## Supplementary data: Excel tables, sequences and reproducibility files for "Phylogeny and taxonomic affinities of *Desmodesmus* (Chlorophyceae) from moss and leaf samples in the Can Gio mangrove landscape, Vietnam": prepare_and_run_deduplicated_phylogeny_r17.py

```
from pathlib import Path
from datetime import datetime,timezone
from collections import Counter
from concurrent.futures import ThreadPoolExecutor,as_completed
import sys,json,csv,hashlib,subprocess,re,shlex
O=Path(__file__).resolve().parent;R=O.parent;W=R.parent;BASE=W/'B19_DESMODESMUS_DIVERSITY_R16_20261111';R15=W/'B19_DESMODESMUS_DIVERSITY_R15_20261111';P=BASE/'phylogeny';IQ='/opt/bai11/micromamba/envs/profiling/bin/iqtree3'
sys.path.insert(0,str(W/'B19_CCAH030_ANALYSIS_20261109/structure/pydeps'))
from Bio import SeqIO,Phylo
from Bio.Seq import Seq
from Bio.SeqRecord import SeqRecord
sys.stdout.reconfigure(encoding='utf-8')
sha=lambda p:hashlib.sha256(p.read_bytes()).hexdigest()
ssha=lambda s:hashlib.sha256(str(s).encode()).hexdigest()
now=lambda:datetime.now(timezone.utc).isoformat()
dump=lambda p,d:p.write_text(json.dumps(d,ensure_ascii=False,indent=2),encoding='utf-8')
load=lambda p:json.loads(p.read_text(encoding='utf-8'))
linux=lambda p:'/mnt/'+str(p.resolve())[0].lower()+'/'+str(p.resolve())[3:].replace('\\','/')
def fasta(p):return list(SeqIO.parse(p,'fasta'))
def fs(p,rows):SeqIO.write(rows,p,'fasta')
def pref(ids,p):
 a=[x for x in ids if x.startswith(p)];assert len(a)==1,(p,a);return a[0]
def modelinfo(p):
 s=p.read_text(encoding='utf-8');best=re.search(r'Best-fit model according to BIC:\s*(\S+)',s);actual=re.search(r'Model of substitution:\s*([^\r\n]+)',s)
 return {'BIC_best_model':best[1] if best else None,'reported_model_of_substitution':actual[1].strip() if actual else None}
def stats(rows):
 lengths={len(x) for x in rows};assert len(lengths)==1;L=lengths.pop();v=pi=0
 for i in range(L):
  c=Counter(str(x.seq[i]).upper() for x in rows if str(x.seq[i]).upper() in 'ACGT');v+=len(c)>1;pi+=sum(n>=2 for n in c.values())>=2
 return {'taxa':len(rows),'columns':L,'variable_sites':v,'parsimony_informative_sites':pi,'rows':[{'id':x.id,'ACGT':sum(b in 'ACGT' for b in str(x.seq).upper()),'N':str(x.seq).upper().count('N'),'gap':str(x.seq).count('-')} for x in rows]}
REP={'CCAH0016':('CCAH016',['CCAH016']),'CCAH0020':('CCAH020',['CCAH020','CCAH024']),'CCAH0026':('CCAH026',['CCAH026','CCAH027']),'CCAH0030':('CCAH030',['CCAH030','CCAH034']),'CCAH0031':('CCAH031',['CCAH031','CCAH033']),'CCAH0166':('CCAH166',['CCAH166']),'CCAH0177':('CCAH177',['CCAH177','CCAH178','CCAH179','CCAH181'])}
def source_label(code,marker,ids):
 access={'18S':{'CCAH016':'PX503751.1','CCAH020':'PX503752.1','CCAH024':'PX503756.1','CCAH026':'PX503758.1','CCAH027':'PX503759.1'},'ITS2':{'CCAH016':'PX503702.1','CCAH020':'PX503703.1','CCAH024':'PX503707.1','CCAH026':'PX503709.1','CCAH027':'PX503710.1'}}
 return code if code in ids else pref(ids,access[marker][code]+'_')
def normalize_control(id):return re.sub(r'(__CCAH)0*(\d+)(__)',lambda m:m[1]+f'{int(m[2]):04d}'+m[3],id) if id.startswith('REF_') else id
def reduce_nuclear(src,marker):
 rows=fasta(src);ids={x.id for x in rows};selected={source_label(old,marker,ids):canonical for canonical,(old,members) in REP.items()};all_local={source_label(c,marker,ids) for _,members in REP.values() for c in members};out=[];audit=[]
 for x in rows:
  if x.id in all_local and x.id not in selected:continue
  id=selected.get(x.id,normalize_control(x.id));out.append(SeqRecord(x.seq,id=id,description=''));audit.append({'source_id':x.id,'new_analysis_id':id,'bases_sha256_unchanged':ssha(x.seq),'source_file':str(src),'source_file_sha256':sha(src),'role':'LOCAL_ITS2_SEQUENCE_TYPE_REPRESENTATIVE' if x.id in selected else 'EXTERNAL_REFERENCE_CONTROL' if x.id.startswith('REF_') else 'EXTERNAL_REFERENCE_RECORD'})
 assert len(out)==len(rows)-7 and len({x.id for x in out})==len(out)
 return out,audit
def prepare():
 assert not (O/'INPUTS_PREPARED_AND_HASH_LOCKED_R17.json').exists(),'Preserve already prepared inputs'
 windows={x.id:str(x.seq) for x in fasta(P/'ITS2_homologous_window_unaligned.fasta')};ids=set(windows);repmeta=[]
 meta=load(BASE/'review/TREE_LABEL_MAP_SOURCE_VERIFIED_R16.json');mmap={(r['marker'],r['original_tree_leaf']):r for r in meta};newmeta=[]
 for canonical,(old,members) in REP.items():
  strings=[windows[source_label(c,'ITS2',ids)] for c in members];assert len(set(strings))==1
  repmeta.append({'canonical_reader_id':canonical,'selected_original_culture_code':old,'member_culture_codes_retained_in_provenance':members,'grouping_definition':'Exact identity of the frozen ungapped homologous ITS2 sequence window; representative selection is not a claim that all other markers/fullamplicons/cultures are identical.','ITS2_window_length':len(strings[0]),'ITS2_window_sha256':ssha(strings[0]),'members_are_not_relabelled_or_erased_in_source':True})
 nuclear=[('18S',48,943),('ITS2',53,240),('ITS2_unmasked_window',53,259),('ITS2_no_two_duplicate_controls',51,240)];audits=[];matrix=[]
 for job,N,L in nuclear:
  marker='18S' if job=='18S' else 'ITS2';src=P/(job+'_analysis.fasta');rows,audit=reduce_nuclear(src,marker);assert len(rows)==N and all(len(x)==L for x in rows);dest=O/(job+'_analysis.fasta');fs(dest,rows);audits+=audit;matrix.append({'job':job,'source':str(src),'source_sha256':sha(src),'matrix':str(dest),'matrix_sha256':sha(dest),'statistics':stats(rows),'new_alignment_or_column_mask':False})
 for marker in ['18S','ITS2']:
  for suffix in ['input.fasta']+(['homologous_window_unaligned.fasta'] if marker=='ITS2' else []):
   src=P/(marker+'_'+suffix);rows,audit=reduce_nuclear(src,marker);fs(O/(marker+'_'+suffix),rows)
  # Reader labels are canonical; deposited strain strings remain separately.
  srcrows=fasta(P/(marker+'_analysis.fasta'));oldids={x.id for x in srcrows};selected={source_label(old,marker,oldids):canonical for canonical,(old,members) in REP.items()};alllocal={source_label(c,marker,oldids) for _,members in REP.values() for c in members}
  for x in srcrows:
   if x.id in alllocal and x.id not in selected:continue
   rec=dict(mmap[(marker,x.id)]);rec['source_original_tree_leaf']=x.id;rec['original_tree_leaf']=selected.get(x.id,normalize_control(x.id));rec['strain_as_in_source_metadata']=rec.get('strain','')
   if x.id in selected:rec['strain']=selected[x.id];rec['representative_member_cultures']=REP[selected[x.id]][1]
   elif rec['role']=='external_reference_control':rec['strain']=re.sub(r'CCAH0*(\d+)',lambda m:'CCAH'+f'{int(m[1]):04d}',rec['strain'])
   newmeta.append(rec)
 # Three raw-culture representatives plus all four independent plastome contexts.
 upsrc=R15/'plastid_phylogeny/UPA23S_analysis.fasta';allupa=fasta(upsrc);keepcodes={'CCAH020':'CCAH0020','CCAH026':'CCAH0026','CCAH177':'CCAH0177'};upa=[];upmap=[]
 for x in allupa:
  code=x.id.split('__')[0]
  if code.startswith('CCAH') and code not in keepcodes:continue
  id=keepcodes.get(code,x.id);upa.append(SeqRecord(x.seq,id=id,description=''));upmap.append({'source_id':x.id,'new_analysis_id':id,'sequence_sha256':ssha(x.seq),'source_file':str(upsrc),'source_file_sha256':sha(upsrc)})
 assert len(upa)==7 and all(len(x)==300 for x in upa);fs(O/'UPA23S_analysis.fasta',upa)
 only={x.id:str(x.seq) for x in upa if x.id in keepcodes.values()};keep=[i for i in range(300) if all(s[i] in 'ACGT' for s in only.values())];assert keep
 core=[SeqRecord(Seq(''.join(str(x.seq[i]) for i in keep)),id=x.id,description='') for x in upa];fs(O/'UPA23S_all3ACGT_analysis.fasta',core);dump(O/'UPA_THREE_REPRESENTATIVE_COMPLETE_ACGT_COLUMNS_R17.json',{'source_primary300_columns1':[i+1 for i in keep],'core_length':len(keep),'criteria':'A/C/G/T in all three selected raw culture representatives; reference characters retained as observed.','representatives':list(only),'old_all7ACGT275_not_reused':True})
 for job,rows in [('UPA23S',upa),('UPA23S_all3ACGT',core)]:matrix.append({'job':job,'source':str(upsrc),'source_sha256':sha(upsrc),'matrix':str(O/(job+'_analysis.fasta')),'matrix_sha256':sha(O/(job+'_analysis.fasta')),'statistics':stats(rows),'new_alignment':False,'mask':'Existing300-site primary frame; new completeACGT subset based on three representatives.'})
 dump(O/'SEVEN_PRIMARY_UNITS_AND_SOURCE_MEMBERS_R17.json',repmeta);dump(O/'READER_LABEL_MAP_SOURCE_VERIFIED_R17.json',newmeta);dump(O/'ALL_MATRIX_ROW_BASE_IMMUTABILITY_R17.json',audits);dump(O/'UPA_REPRESENTATIVE_SOURCE_MAP_R17.json',upmap)
 design='''# Deduplicated representative-tree and AU design\n\nPrimary nuclear trees retain exactly seven preselected ITS2-window representatives: CCAH0016,0020,0026,0030,0031,0166,0177. The other seven local tips are omitted; all external reference cultures/records remain distinct. Two exact-sequence control stocks are omitted only in the predefined representation sensitivity. Reader IDs use four digits; source culture IDs/accessions/GenBank strain strings remain unchanged provenance. Matrices retain the locked R16 alignment columns and bases.\n\nSix fresh ML jobs use IQ-TREE3, ModelFinder with BIC, seed19030, two threads,1000UFBoot+1000SH-aLRT andBNNI. At most two two-thread jobs run concurrently on the existing4vCPU WSL environment. Plastid300-site and newly computed three-representative completeACGT cores are separate; no concatenation.\n\nThree historical-placement hypotheses on each ITS2 mask: H0016_armatus_core, H0020_armatus_core, H0026_intermedius. Armatus core includes GS2o AB917112, SAG276-4d MK975484, Hokuzan1 LC777096, DQ417547 and localUTEX2551 reference stock; intermedius anchors are FR865703 and LC777097. Each constraint defines one unrooted split with the respective query and all those anchors. Two independent search seeds19030/29030 per hypothesis and mask give12 searches; choose the higher likelihood per hypothesis. All resulting trees must contain exactly the matrix taxa and recover the target split on either side of an original edge.\n\nBoth AU analyses use the model selected by BIC for the new primary ITS2 matrix, fixed across the two masks. Branch lengths/model parameters are optimized under that model; if the independently selected unmasked ML model differs, obtain a free search under the fixed AU model before comparison. The four-candidate panel contains free plus the three selected constrained topologies. Each test uses10000RELL, weightedKH/SH andAU; report scope is limited to the selected reference-core hypotheses, not a conclusive species test. If a constrained likelihood exceeds the free likelihood, refine the free search before testing. No retuning of hypotheses in response to results.\n'''
 (O/'DEDUPLICATED_PRIMARY_AND_AU_DESIGN_R17.md').write_text(design,encoding='utf-8')
 dump(O/'INPUTS_PREPARED_AND_HASH_LOCKED_R17.json',{'status':'READY_FOR_NEW_ML','created_utc':now(),'matrices':matrix,'selected_representatives':repmeta,'source_DNA_unchanged':True,'source_G_or_R16_edited':False,'primary_tree_IS_NOT_pruned_old_topology':True,'old_all14_figures_only_archive_or_SI':True,'AU_design_sha256':sha(O/'DEDUPLICATED_PRIMARY_AND_AU_DESIGN_R17.md')})
 # Previous all14 artwork QA remains valid for those old images but is superseded
 # for primary manuscript use after the author's new representative decision.
 qp=R/'qa/INDEPENDENT_VI_ARTWORK_QA_R17.json'
 if qp.exists():
  q=load(qp);q['status']='PASS_ALL14_ARTWORK_SUPERSEDED_FOR_PRIMARY_BY_SEVEN_REPRESENTATIVE_ANALYSIS';q['primary_artwork_sealed']=False;q['scope_change']='New authorized representative analyses supersede the all14 publication-tree choice; old images/data are preserved as archive or supplementary evidence.';dump(qp,q)
 print(json.dumps({'prepared':[(x['job'],x['statistics']['taxa'],x['statistics']['columns']) for x in matrix]},ensure_ascii=False),flush=True)
def ml_one(job):
 p=O/(job+'_analysis.fasta');rows=fasta(p);ids={x.id for x in rows};prefix=O/(job+'_ML');assert not prefix.with_suffix('.iqtree').exists(),prefix
 out=pref(ids,'LC192133.1') if job=='18S' else pref(ids,'NC_008101.1') if job.startswith('UPA') else pref(ids,'KT778100.1');cmd=['wsl','-d','Ubuntu','--',IQ,'-s',linux(p),'-m','MFP','--merit','BIC','-B','1000','--alrt','1000','--bnni','-T','2','--seed','19030','--prefix',linux(prefix),'-o',out];h=sha(p);status={'job':job,'status':'RUNNING','started_utc':now(),'command':cmd,'command_display':shlex.join(cmd),'matrix_sha256':h,'statistics':stats(rows)};dump(O/(job+'_run_status.json'),status);print(job,'RUNNING',flush=True)
 with (O/(job+'_stdout.log')).open('w',encoding='utf-8') as f:result=subprocess.run(cmd,stdout=f,stderr=subprocess.STDOUT)
 status.update(returncode=result.returncode,finished_utc=now());assert result.returncode==0,(job,result.returncode);tree=Phylo.read(prefix.with_suffix('.treefile'),'newick');assert {t.name for t in tree.get_terminals()}==ids and sha(p)==h
 status.update(status='COMPLETE',model_info=modelinfo(prefix.with_suffix('.iqtree')),tree_sha256=sha(prefix.with_suffix('.treefile')),iqtree_report_sha256=sha(prefix.with_suffix('.iqtree')));dump(O/(job+'_run_status.json'),status);print(job,'COMPLETE',status['model_info'],flush=True);return status
def ml():
 jobs=['ITS2','18S','ITS2_unmasked_window','ITS2_no_two_duplicate_controls','UPA23S','UPA23S_all3ACGT'];done=[]
 with ThreadPoolExecutor(max_workers=2) as pool:
  for future in as_completed([pool.submit(ml_one,j) for j in jobs]):done.append(future.result())
 dump(O/'SIX_FRESH_ML_COMPLETION_R17.json',{'status':'COMPLETE','utc':now(),'maximum_simultaneous_jobs':2,'threads_per_job':2,'completed':done})
if __name__=='__main__':
 mode=sys.argv[1]
 if mode=='prepare':prepare()
 elif mode=='ml':ml()
 else:raise ValueError(mode)
```
