## Supplementary data: Excel tables, sequences and reproducibility files for "Phylogeny and taxonomic affinities of *Desmodesmus* (Chlorophyceae) from moss and leaf samples in the Can Gio mangrove landscape, Vietnam": refine_free_candidate_and_finalize_AU_r17.py

```
from pathlib import Path
from datetime import datetime,timezone
import json,csv,re,hashlib,subprocess,sys,shlex
O=Path(__file__).resolve().parent;T=O/'topology_tests';W=O.parent.parent
sys.path.insert(0,str(W/'B19_CCAH030_ANALYSIS_20261109/structure/pydeps'))
from Bio import Phylo
sys.stdout.reconfigure(encoding='utf-8')
IQ='/opt/bai11/micromamba/envs/profiling/bin/iqtree3';load=lambda p:json.loads(p.read_text(encoding='utf-8'));dump=lambda p,d:p.write_text(json.dumps(d,ensure_ascii=False,indent=2),encoding='utf-8');sha=lambda p:hashlib.sha256(p.read_bytes()).hexdigest();linux=lambda p:'/mnt/'+str(p.resolve())[0].lower()+'/'+str(p.resolve())[3:].replace('\\','/')
def table(p,rows):
 with p.open('w',encoding='utf-8-sig',newline='') as f:w=csv.DictWriter(f,fieldnames=list(rows[0]),delimiter='\t');w.writeheader();w.writerows(rows)
def parse(p,order,marker):
 section=p.read_text(encoding='utf-8').split('USER TREES',1)[1];rows=[]
 for line in section.splitlines():
  if not re.match(r'^\s*\d+\s+-\d',line):continue
  a=[x for x in line.split() if x not in ['+','-']];assert len(a)==10,line;i=int(a[0])-1;rows.append({'alignment':marker,'hypothesis':order[i]['hypothesis'],'tree_index':i+1,'logL':float(a[1]),'deltaL':float(a[2]),'bp_RELL':float(a[3]),'p_KH':float(a[4]),'p_SH':float(a[5]),'p_weighted_KH':float(a[6]),'p_weighted_SH':float(a[7]),'c_ELW':float(a[8]),'p_AU':float(a[9])})
 assert len(rows)==4;return rows
def execute(args,prefix):
 assert not prefix.with_suffix('.iqtree').exists(),prefix
 cmd=['wsl','-d','Ubuntu','--',IQ]+args+['-T','2','--seed','29030','--prefix',linux(prefix)];dump(prefix.with_suffix('.execution.json'),{'status':'RUNNING','command':cmd,'started_utc':datetime.now(timezone.utc).isoformat()})
 with prefix.with_suffix('.stdout.log').open('w',encoding='utf-8') as f:r=subprocess.run(cmd,stdout=f,stderr=subprocess.STDOUT)
 assert r.returncode==0,prefix;dump(prefix.with_suffix('.execution.json'),{'status':'COMPLETE','command':cmd,'returncode':r.returncode,'finished_utc':datetime.now(timezone.utc).isoformat()});return float(re.search(r'Log-likelihood of the tree:\s*([-+0-9.eE]+)',prefix.with_suffix('.iqtree').read_text())[1])
first=[]
for marker in ['ITS2','ITS2_unmasked_window']:
 folder=T/marker;first+=parse(folder/'AU_THREE_TYPES_RELL10000.iqtree',load(folder/'FOUR_CANDIDATE_TREE_ORDER_R17.json'),marker)
table(T/'AU_FIRST_PASS_NUMERICAL_REVIEW_R17.tsv',first)
active={j:{'treefile':str(O/(j+'_ML.treefile')),'report':str(O/(j+'_ML.iqtree')),'model_status_file':str(O/(j+'_run_status.json')),'source':'INITIAL_FRESH_MFP_ML'} for j in ['18S','ITS2','ITS2_unmasked_window','ITS2_no_two_duplicate_controls','UPA23S','UPA23S_all3ACGT']}
folder=T/'ITS2';free=next(r for r in first if r['alignment']=='ITS2' and r['tree_index']==1);best=max((r for r in first if r['alignment']=='ITS2'),key=lambda x:x['logL']);model=load(T/'AU_FIXED_MODEL_SCOPE_R17.json')['primary_BIC_model'];assert model=='TIM2+G4'
if best['logL']>free['logL']+1e-5:
 lines=[s for s in (folder/'AU_THREE_TYPES_RELL10000.trees').read_text().splitlines() if s.strip()];assert len(lines)==4;start=folder/'BETTER_AU_CANDIDATE_AS_FREE_START.tree';start.write_text(lines[best['tree_index']-1]+'\n',encoding='utf-8');prefix=O/'ITS2_free_refined_ML';matrix=O/'ITS2_analysis.fasta';h=sha(matrix)
 print('Bounded free refinement from better AU topology; initial advantage',best['logL']-free['logL'],flush=True)
 ll=execute(['-s',linux(matrix),'-m',model,'-t',linux(start),'-B','1000','--alrt','1000','--bnni','-o','KT778100.1_Tetradesmus_lagerheimii_1221_1'],prefix);assert sha(matrix)==h and ll>=free['logL']-.01
 active['ITS2']={'treefile':str(prefix.with_suffix('.treefile')),'report':str(prefix.with_suffix('.iqtree')),'model_status_file':str(prefix.with_suffix('.execution.json')),'source':'BOUNDED_FREE_SEARCH_FROM_BETTER_AU_CANDIDATE_WITH_FRESH_1000UF_AND_1000SH','model':'TIM2+F+G4','MFP_selection_evidence':str(O/'ITS2_ML.iqtree'),'initial_free_logL':free['logL'],'better_AU_start_logL':best['logL'],'refined_free_logL':ll}
 order=load(folder/'FOUR_CANDIDATE_TREE_ORDER_R17.json');order[0]={'hypothesis':'UNCONSTRAINED_REFINED_FREE_START','source':str(prefix.with_suffix('.treefile')),'logL':ll};panel=folder/'FINAL_FOUR_CANDIDATES_AFTER_FREE_REFINEMENT.newick';panel.write_text('\n'.join(Path(x['source']).read_text().strip() for x in order)+'\n',encoding='utf-8');dump(folder/'FINAL_FOUR_CANDIDATES_AFTER_FREE_REFINEMENT_ORDER.json',order);out=folder/'FINAL_AU_AFTER_FREE_REFINEMENT_RELL10000'
 execute(['-s',linux(matrix),'-m',model,'-t',linux(prefix.with_suffix('.treefile')),'--tree-fix','--trees',linux(panel),'--test','10000','--test-weight','--test-au','--sitelh'],out)
 finalprimary=parse(out.with_suffix('.iqtree'),order,'ITS2')
else:finalprimary=[r for r in first if r['alignment']=='ITS2']
dump(O/'ACTIVE_PHYLOGENY_RESULT_MAP_R17.json',active)
final=finalprimary+[r for r in first if r['alignment']=='ITS2_unmasked_window'];table(T/'FINAL_REPRESENTATIVE_AU_RESULTS_R17.tsv',final)
summary={'status':'COMPLETE_FRESH_REPRESENTATIVE_AU_WITH_BOUNDED_FREE_START_CHECK','model_fixed_across_masks':'TIM2+G4, reported TIM2+F+G4','replicates':10000,'search_seeds':[19030,29030],'constraint_searches':12,'initial_AU_panels_retained':2,'primary_panel_reassessed_after_free_start':True,'initial_heuristic_free_candidate_was_lower_than_reoptimized_intermedius_candidate_by':best['logL']-free['logL'],'active_main_tree':active['ITS2'],'results':[r for r in final if r['tree_index']!=1],'reporting_scope':'Rejection/nonrejection of three predefined reference-core placements. Nonrejection does not establish intermedius or armatus identity. No unqualified species reassignment follows from AU.','source_files':{'initial_primary_report':str(folder/'AU_THREE_TYPES_RELL10000.iqtree'),'final_primary_report':str(folder/'FINAL_AU_AFTER_FREE_REFINEMENT_RELL10000.iqtree'),'unmasked_report':str(T/'ITS2_unmasked_window/AU_THREE_TYPES_RELL10000.iqtree')}}
dump(T/'FINAL_REPRESENTATIVE_AU_INTERPRETATION_R17.json',summary)
print(json.dumps(summary,ensure_ascii=False),flush=True)
```
