## Supplementary data: Excel tables, sequences and reproducibility files for "Phylogeny and taxonomic affinities of *Desmodesmus* (Chlorophyceae) from moss and leaf samples in the Can Gio mangrove landscape, Vietnam": run_deduplicated_AU_r17.py

```
from pathlib import Path
from datetime import datetime,timezone
from concurrent.futures import ThreadPoolExecutor,as_completed
import sys,json,subprocess,hashlib,re,shlex
O=Path(__file__).resolve().parent;OUT=O/'topology_tests';OUT.mkdir(exist_ok=True);W=O.parent.parent
sys.path.insert(0,str(W/'B19_CCAH030_ANALYSIS_20261109/structure/pydeps'))
from Bio import SeqIO,Phylo
IQ='/opt/bai11/micromamba/envs/profiling/bin/iqtree3'
sha=lambda p:hashlib.sha256(p.read_bytes()).hexdigest()
load=lambda p:json.loads(p.read_text(encoding='utf-8'))
dump=lambda p,d:p.write_text(json.dumps(d,ensure_ascii=False,indent=2),encoding='utf-8')
linux=lambda p:'/mnt/'+str(p.resolve())[0].lower()+'/'+str(p.resolve())[3:].replace('\\','/')
now=lambda:datetime.now(timezone.utc).isoformat()
sys.stdout.reconfigure(encoding='utf-8')
def logl(prefix):
 m=re.search(r'Log-likelihood of the tree:\s*([-+0-9.eE]+)',prefix.with_suffix('.iqtree').read_text(encoding='utf-8'));assert m,prefix;return float(m[1])
def run(args,prefix,seed):
 assert not prefix.with_suffix('.iqtree').exists(),prefix
 cmd=['wsl','-d','Ubuntu','--',IQ]+args+['-T','2','--seed',str(seed),'--prefix',linux(prefix)]
 dump(prefix.with_suffix('.execution.json'),{'status':'RUNNING','started_utc':now(),'argv':cmd,'display':shlex.join(cmd),'design_sha256':sha(O/'DEDUPLICATED_PRIMARY_AND_AU_DESIGN_R17.md')})
 with prefix.with_suffix('.stdout.log').open('w',encoding='utf-8') as f:r=subprocess.run(cmd,stdout=f,stderr=subprocess.STDOUT)
 dump(prefix.with_suffix('.execution.json'),{'status':'COMPLETE' if r.returncode==0 else 'FAILED','finished_utc':now(),'argv':cmd,'returncode':r.returncode,'design_sha256':sha(O/'DEDUPLICATED_PRIMARY_AND_AU_DESIGN_R17.md')});assert r.returncode==0,prefix
 return logl(prefix)
primary=load(O/'ITS2_run_status.json');assert primary['status']=='COMPLETE';model=primary['model_info']['BIC_best_model'];assert model
jobs=[];specs={}
for marker in ['ITS2','ITS2_unmasked_window']:
 status=load(O/(marker+'_run_status.json'));assert status['status']=='COMPLETE';matrix=O/(marker+'_analysis.fasta');base=O/(marker+'_ML.treefile');assert sha(matrix)==status['matrix_sha256'] and sha(base)==status['tree_sha256'];ids=[r.id for r in SeqIO.parse(matrix,'fasta')];folder=OUT/marker;folder.mkdir(exist_ok=True)
 def one(p):
  result=[i for i in ids if i.startswith(p)];assert len(result)==1,(p,result);return result[0]
 arm=[one(p) for p in ['AB917112.1','MK975484.1','LC777096.1','DQ417547.1','REF_UTEX2551__CCAH0080']];inter=[one(p) for p in ['FR865703.1','LC777097.1']]
 hypotheses={'H0016_armatus_core':arm+['CCAH0016'],'H0020_armatus_core':arm+['CCAH0020'],'H0026_intermedius':inter+['CCAH0026']}
 for name,group in hypotheses.items():
  assert len(set(group))==len(group) and set(group)<set(ids);others=[i for i in ids if i not in group];p=folder/(name+'.constraint.tree');p.write_text('(('+','.join(group)+'),'+','.join(others)+');\n',encoding='utf-8');tr=Phylo.read(p,'newick');assert {t.name for t in tr.get_terminals()}==set(ids)
  for seed in [19030,29030]:jobs.append({'marker':marker,'hypothesis':name,'group':group,'seed':seed,'matrix':matrix,'constraint':p,'prefix':folder/f'{name}_seed{seed}'})
 freebase=base;freell=logl(O/(marker+'_ML'));extra=False
 if status['model_info']['BIC_best_model']!=model:
  # The same model is required for the AU candidates on each matrix, even when
  # the unmasked matrix selected another model in its independent MFP run.
  prefix=folder/'FREE_FIXED_PRIMARY_MODEL';freell=run(['-s',linux(matrix),'-m',model,'-t',linux(base)],prefix,19030);freebase=prefix.with_suffix('.treefile');extra=True
 specs[marker]={'model_fixed_from_primary_BIC':model,'marker_MFP_BIC_model':status['model_info']['BIC_best_model'],'matrix':str(matrix),'matrix_sha256':sha(matrix),'matrix_taxa':ids,'base_tree':str(freebase),'base_tree_sha256':sha(freebase),'base_logL':freell,'extra_free_search_under_fixed_model':extra,'hypotheses':hypotheses,'seeds':[19030,29030],'RELL':10000}
 dump(folder/'PREPARED_AU_TESTS_R17.json',specs[marker])
dump(OUT/'AU_FIXED_MODEL_SCOPE_R17.json',{'primary_BIC_model':model,'model_fixed_across_two_masks':True,'constraint_jobs':12,'tests_per_mask':3,'candidate_trees_per_test_panel':4,'specifications':specs})
def constraint(job):
 ll=run(['-s',linux(job['matrix']),'-m',model,'-g',linux(job['constraint'])],job['prefix'],job['seed']);t=Phylo.read(job['prefix'].with_suffix('.treefile'),'newick');allids=set(specs[job['marker']]['matrix_taxa']);g=set(job['group']);assert {x.name for x in t.get_terminals()}==allids and any({x.name for x in c.get_terminals()}==g or allids-{x.name for x in c.get_terminals()}==g for c in t.find_clades()),job
 result={'marker':job['marker'],'hypothesis':job['hypothesis'],'seed':job['seed'],'logL':ll,'treefile':str(job['prefix'].with_suffix('.treefile')),'target_split_validated_unrooted':True,'tree_sha256':sha(job['prefix'].with_suffix('.treefile'))};print('CONSTRAINT',job['marker'],job['hypothesis'],job['seed'],ll,flush=True);return result
results=[]
with ThreadPoolExecutor(max_workers=2) as pool:
 for f in as_completed([pool.submit(constraint,j) for j in jobs]):results.append(f.result())
dump(OUT/'TWELVE_CONSTRAINED_SEARCH_RESULTS_R17.json',results)
def aucall(marker):
 spec=specs[marker];folder=OUT/marker;chosen=[{'hypothesis':'UNCONSTRAINED','source':spec['base_tree'],'logL':spec['base_logL']}]
 bestmax=max(x['logL'] for x in results if x['marker']==marker)
 if bestmax>chosen[0]['logL']+.1:
  # A free search from the best constrained starting tree prevents comparing
  # a suboptimal free search against a superior constrained result.
  start=next(x['treefile'] for x in results if x['marker']==marker and x['logL']==bestmax);prefix=folder/'FREE_REFINED_FROM_CONSTRAINED_START';ll=run(['-s',linux(Path(spec['matrix'])),'-m',model,'-t',linux(Path(start))],prefix,29030);assert ll>=bestmax-.1
  chosen[0]={'hypothesis':'UNCONSTRAINED_REFINED','source':str(prefix.with_suffix('.treefile')),'logL':ll}
 for hypothesis in spec['hypotheses']:
  best=max((r for r in results if r['marker']==marker and r['hypothesis']==hypothesis),key=lambda x:x['logL']);assert best['logL']<=chosen[0]['logL']+.1
  chosen.append({'hypothesis':hypothesis,'source':best['treefile'],'logL':best['logL'],'chosen_seed':best['seed']})
 trees=folder/'FOUR_CANDIDATE_TREES_R17.newick';trees.write_text('\n'.join(Path(x['source']).read_text(encoding='utf-8').strip() for x in chosen)+'\n',encoding='utf-8');dump(folder/'FOUR_CANDIDATE_TREE_ORDER_R17.json',chosen);prefix=folder/'AU_THREE_TYPES_RELL10000'
 run(['-s',linux(Path(spec['matrix'])),'-m',model,'-t',linux(Path(chosen[0]['source'])),'--tree-fix','--trees',linux(trees),'--test','10000','--test-weight','--test-au','--sitelh'],prefix,19030)
 assert sha(Path(spec['matrix']))==spec['matrix_sha256'];report={'marker':marker,'status':'COMPLETE','model_fixed_from_primary_BIC':model,'RELL':10000,'candidate_order':chosen,'report_file':str(prefix.with_suffix('.iqtree')),'report_sha256':sha(prefix.with_suffix('.iqtree')),'matrix_sha256':spec['matrix_sha256']};dump(folder/'FINAL_AU_COMPLETION_R17.json',report);print('AU COMPLETE',marker,flush=True);return report
done=[]
with ThreadPoolExecutor(max_workers=2) as pool:
 for f in as_completed([pool.submit(aucall,j) for j in specs]):done.append(f.result())
dump(OUT/'FINAL_AU_TWO_MASKS_COMPLETION_R17.json',{'status':'COMPLETE','utc':now(),'fixed_model':model,'constraint_searches':12,'constrained_seeds':[19030,29030],'panels':done,'no_source_matrix_edited':True,'interpretation_scope':'Three explicit reference-core hypotheses tested at seven representative sequence units, not definitive species delimitation.'})
print('All twelve constraints and two AU panels completed.',flush=True)
```
