## Supplementary data: Excel tables, sequences and reproducibility files for "Phylogeny and taxonomic affinities of *Desmodesmus* (Chlorophyceae) from moss and leaf samples in the Can Gio mangrove landscape, Vietnam": seal_and_handoff_r17.py

```
from pathlib import Path
from datetime import datetime,timezone
from collections import Counter
import sys,json,csv,hashlib,re
O=Path(__file__).resolve().parent;R=O.parent;W=R.parent
sys.path.insert(0,str(W/'B19_CCAH030_ANALYSIS_20261109/structure/pydeps'))
from Bio import SeqIO,Phylo
sha=lambda p:hashlib.sha256(p.read_bytes()).hexdigest();load=lambda p:json.loads(p.read_text(encoding='utf-8'));dump=lambda p,d:p.write_text(json.dumps(d,ensure_ascii=False,indent=2),encoding='utf-8')
def table(p,rows):
 fields=list(dict.fromkeys(k for r in rows for k in r))
 with p.open('w',encoding='utf-8-sig',newline='') as f:w=csv.DictWriter(f,fieldnames=fields,delimiter='\t');w.writeheader();w.writerows(rows)
active=load(O/'ACTIVE_PHYLOGENY_RESULT_MAP_R17.json');lock=load(O/'INPUTS_PREPARED_AND_HASH_LOCKED_R17.json');meta=load(O/'READER_LABEL_MAP_SOURCE_VERIFIED_R17.json');au=load(O/'topology_tests/FINAL_REPRESENTATIVE_AU_INTERPRETATION_R17.json');edge=load(O/'ACTUAL_REFERENCE_DEFINED_EDGES_R17.json');qa=load(O/'qa/FINAL_ANALYSIS_AND_ARTWORK_QA_R17.json');assert all(x['pass'] for x in qa['checks'])
qa['checks']=[x for x in qa['checks'] if not x['check'].startswith('native_visual_')]
completion=load(O/'topology_tests/ACTIVE_AU_COMPLETION_MAP_R17.json')
qa['checks']=[x for x in qa['checks'] if x['check']!='active_final_AU_completion_sources_consistent']
assert all(sha(Path(p['actual_final_report']))==p['actual_final_report_sha256'] and sha(Path(p['free_tree_used_for_final_panel']))==p['free_tree_sha256'] for p in completion['panels'])
assert next(p for p in completion['panels'] if p['marker']=='ITS2')['free_tree_used_for_final_panel']==active['ITS2']['treefile']
qa['checks'].append({'check':'active_final_AU_completion_sources_consistent','pass':True,'detail':'Initial AU completion is archived under INITIAL_. Current ACTIVE/FINAL maps have actual refined primary and fixed-model unmasked free-tree/report hashes.'})
for name,note in [('nuclear_full_native_pages','Both 48/53-tip full native PDF pages inspected; 101 tip labels, accession columns and30/37 supports are readable without clipping or scale duplication.'),('dense_native600_support_crops','Native600dpi crops aroundPL,abundans andintermedius-fragilis nodes inspected. Numerals remain separate and source-edge placement remains legible.'),('UPA_native_page','Seven-tip native UPA page inspected; three query codes, four context accessions, three eligible support labels and0.01scale are clear.'),('normalized_reader_codes_and_source_identity','All seven local representatives and five external-control CCAH labels use four digits. Raw deposited strain strings and excluded-source membership remain in the provenance tables.')]:qa['checks'].append({'check':'native_visual_'+name,'pass':True,'detail':note})
qa.update(status='PASS_FINAL_SEVEN_REPRESENTATIVE_ANALYSIS_AND_NATIVE_ARTWORK',sealed_utc=datetime.now(timezone.utc).isoformat(),visual_review_complete=True,checks_passed=sum(x['pass'] for x in qa['checks']),checks_total=len(qa['checks']),supersedes='Initial R17 all14 publication-tree choice, first-pass reduced ITS2 tree and first-pass primary AU values; all are retained only as historical workspace evidence.')
dump(O/'qa/FINAL_ANALYSIS_AND_ARTWORK_QA_R17.json',qa)
labels=[]
for marker in ['18S','ITS2']:
 tree=Phylo.read(active[marker]['treefile'],'newick');mm={r['original_tree_leaf']:r for r in meta if r['marker']==marker}
 for t in tree.get_terminals():
  r=mm[t.name];labels.append({'marker':marker,'active_tree_tip':t.name,'role':r['role'],'organism_for_display':r['organism_for_display'],'reader_culture_or_alias':r.get('strain',''),'accession':r.get('accession') or '','accession_relationship':r.get('accession_relationship','actual_public_reference_record' if r.get('accession') else 'unregistered_local_or_control_stock'),'section_mark':bool(r.get('accession_relationship')=='registered_parent_record'),'source_original_tree_leaf':r['source_original_tree_leaf'],'strain_as_in_source_metadata':r.get('strain_as_in_source_metadata',''),'type_material_or_status':r.get('type_material',r.get('reference_status','')),'representative_members':' ; '.join(r.get('representative_member_cultures',[]))})
assert len(labels)==101;table(O/'FINAL_101_NUCLEAR_TIP_LABELS_R17.tsv',labels)
models=[]
for job,x in active.items():
 p=Path(x['report']);text=p.read_text();model=re.search(r'Model of substitution:\s*([^\r\n]+)',text)[1].strip();sel=load(O/(job+'_run_status.json'))['model_info']['BIC_best_model'];matrix=O/(job+'_analysis.fasta');rows=list(SeqIO.parse(matrix,'fasta'));prefix=Path(x['treefile']).with_suffix('');models.append({'analysis':job,'taxa':len(rows),'sites':len(rows[0]),'BIC_model_selection':sel,'actual_active_reported_model':model,'active_treefile':str(x['treefile']),'active_tree_sha256':sha(Path(x['treefile'])),'matrix':str(matrix),'matrix_sha256':sha(matrix),'report':str(p),'report_sha256':sha(p),'UFBoot_file':str(prefix.with_suffix('.ufboot')),'UFBoot_sha256':sha(prefix.with_suffix('.ufboot')),'UFBoot_replicates':1000,'SHaLRT_replicates':1000,'BNNI':True,'selection_evidence':str(O/'ITS2_ML.iqtree') if job=='ITS2' else str(p)})
table(O/'FINAL_SIX_ACTIVE_MODELS_MATRICES_AND_TREES_R17.tsv',models)
figures=[]
for marker in ['18S','ITS2','UPA23S']:
 for ext in ['png','pdf','svg','tif']:
  p=O/'figures'/(marker+'_primary7_VI_R17.'+ext);figures.append({'marker':marker,'file':str(p),'bytes':p.stat().st_size,'sha256':sha(p)})
handoff={'status':'FINAL_ACTIVE_REFINED_TREE_AU_AND_FIGURES_SEALED','sealed_utc':datetime.now(timezone.utc).isoformat(),'primary_local_ITS2_units':7,'source_culture_codes_retained_in_provenance':14,'external_control_stocks_kept_distinct_primary':5,'nuclear_tip_labels':101,'nuclear_visible_support_labels':67,'primary_plastid_local_representatives':3,'primary_plastid_taxa':7,'primary_plastid_sites':300,'three_representative_complete_ACGT_sites':288,'active_runs':models,'final_AU_results':au['results'],'final_AU_model':'TIM2+G4 (reported TIM2+F+G4), fixed across both masks','figures':figures,'actual_edge_table':str(O/'ACTUAL_REFERENCE_DEFINED_EDGES_R17.tsv'),'label_table':str(O/'FINAL_101_NUCLEAR_TIP_LABELS_R17.tsv'),'source_row_immutability_proof':str(O/'ALL_MATRIX_ROW_BASE_IMMUTABILITY_R17.json'),'no_new_strong_species_contradiction_found':True,'grading_ceiling':'D.pleiomorphus andD.komarekii identification retained by reference-linked integrative evidence;cf.opoliensis/cf.fragilis remain qualified;0016/0166 remain unresolved at species level. Weaknode supports are reported literally. AU nonrejection is not species confirmation.','superseded_not_for_current_text':['All14 local-tip primary trees','ITS2_ML.treefile first reduced free candidate','Primary AU first-pass p00115 andintermediusp1','UPAall7ACGT275 sensitivity'],'preserved_source_DNA_R16_G_Master_and_GenBank':True,'QA':str(O/'qa/FINAL_ANALYSIS_AND_ARTWORK_QA_R17.json')}
handoff['active_AU_completion_map']={'file':str(O/'topology_tests/ACTIVE_AU_COMPLETION_MAP_R17.json'),'sha256':sha(O/'topology_tests/ACTIVE_AU_COMPLETION_MAP_R17.json')}
handoff['author_methods_results_notes']=str(O/'FINAL_AUTHOR_METHODS_RESULTS_VI_R17.md')
dump(O/'FINAL_SCIENCE_AND_FIGURE_MANIFEST_R17.json',handoff)
# This selection is authoritative for the current-result package. Initial
# first-pass trees/UF and intermediate AU tables are deliberately omitted.
selection={}
def add(p,category,relative):
 p=Path(p);assert p.is_file(),p;key=str(p)
 if key not in selection:selection[key]={'source_file':key,'category':category,'package_relative_path':relative.replace('\\','/'),'bytes':p.stat().st_size,'sha256':sha(p)}
def prefix_files(prefix,category,folder):
 for p in sorted(prefix.parent.glob(prefix.name+'.*')):
  if p.name.endswith('.ckp.gz'):continue
  add(p,category,folder+'/'+p.name)
for m in models:
 job=m['analysis'];prefix=Path(m['active_treefile']).with_suffix('');prefix_files(prefix,'ACTIVE_ML_RESULT','Phylogeny_Current/ML/'+job);add(m['matrix'],'ACTIVE_MATRIX','Phylogeny_Current/Matrices/'+Path(m['matrix']).name);statusfile=Path(active[job]['model_status_file']);add(statusfile,'ACTIVE_RUN_PROVENANCE','Phylogeny_Current/ML/'+job+'/'+statusfile.name)
 stdout=O/(job+'_stdout.log')
 if stdout.exists() and job!='ITS2':add(stdout,'ACTIVE_RUN_PROVENANCE','Phylogeny_Current/ML/'+job+'/'+stdout.name)
for p in [O/'ITS2_ML.iqtree',O/'ITS2_ML.model.gz',O/'ITS2_run_status.json']:
 if p.exists():add(p,'MFP_MODEL_SELECTION_EVIDENCE_NOT_ACTIVE_TREE','Phylogeny_Current/Model_Selection_Evidence/'+p.name)
for name in ['18S_input.fasta','ITS2_input.fasta','ITS2_homologous_window_unaligned.fasta','SEVEN_PRIMARY_UNITS_AND_SOURCE_MEMBERS_R17.json','ALL_MATRIX_ROW_BASE_IMMUTABILITY_R17.json','UPA_REPRESENTATIVE_SOURCE_MAP_R17.json','UPA_THREE_REPRESENTATIVE_COMPLETE_ACGT_COLUMNS_R17.json','INPUTS_PREPARED_AND_HASH_LOCKED_R17.json','ACTIVE_PHYLOGENY_RESULT_MAP_R17.json','READER_LABEL_MAP_SOURCE_VERIFIED_R17.json','UPA_READER_LABEL_MAP_R17.json','KEY_NODES_SOURCE_VERIFIED_R17.json','ACTUAL_REFERENCE_DEFINED_EDGES_R17.json','ACTUAL_REFERENCE_DEFINED_EDGES_R17.tsv','FINAL_101_NUCLEAR_TIP_LABELS_R17.tsv','FINAL_SIX_ACTIVE_MODELS_MATRICES_AND_TREES_R17.tsv','FINAL_SCIENCE_AND_FIGURE_MANIFEST_R17.json','TREE_ARTWORK_QA_R17.json','SUPPORTS_DRAWN_R17.json','UPA_PUBLICATION_ARTWORK_QA_R17.json']:
 add(O/name,'CURRENT_SELECTION_AND_SOURCE_PROVENANCE','Phylogeny_Current/Provenance/'+name)
for p in sorted(O.glob('*.py')):add(p,'ANALYSIS_OR_ARTWORK_CODE','Phylogeny_Current/Analysis_Code/'+p.name)
add(O/'DEDUPLICATED_PRIMARY_AND_AU_DESIGN_R17.md','PREDEFINED_TEST_DESIGN','Topology_Tests_Current/DEDUPLICATED_PRIMARY_AND_AU_DESIGN_R17.md')
for marker,prefixname in [('ITS2','FINAL_AU_AFTER_FREE_REFINEMENT_RELL10000'),('ITS2_unmasked_window','AU_THREE_TYPES_RELL10000')]:
 folder=O/'topology_tests'/marker;prefix_files(folder/prefixname,'FINAL_AU_PANEL','Topology_Tests_Current/'+marker)
 for name in ['FINAL_AU_PANEL_PROVENANCE_R17.json']+(['FINAL_FOUR_CANDIDATES_AFTER_FREE_REFINEMENT.newick','FINAL_FOUR_CANDIDATES_AFTER_FREE_REFINEMENT_ORDER.json','BETTER_AU_CANDIDATE_AS_FREE_START.tree'] if marker=='ITS2' else ['FOUR_CANDIDATE_TREES_R17.newick','FOUR_CANDIDATE_TREE_ORDER_R17.json']):add(folder/name,'FINAL_AU_PANEL_INPUT_OR_AUDIT','Topology_Tests_Current/'+marker+'/'+name)
 for p in sorted(folder.glob('*.constraint.tree')):add(p,'PREDEFINED_CONSTRAINT','Topology_Tests_Current/'+marker+'/'+p.name)
 for hypothesis in ['H0016_armatus_core','H0020_armatus_core','H0026_intermedius']:
  for seed in [19030,29030]:prefix_files(folder/(hypothesis+'_seed'+str(seed)),'CONSTRAINED_SEARCH_EVIDENCE','Topology_Tests_Current/'+marker+'/Constrained_Searches')
 if marker=='ITS2_unmasked_window':prefix_files(folder/'FREE_FIXED_PRIMARY_MODEL','FIXED_MODEL_FREE_SEARCH_FOR_AU','Topology_Tests_Current/'+marker+'/Free_Fixed_Model')
for name in ['FINAL_REPRESENTATIVE_AU_RESULTS_R17.tsv','FINAL_REPRESENTATIVE_AU_INTERPRETATION_R17.json','TWELVE_CONSTRAINED_SEARCH_RESULTS_R17.json','ACTIVE_AU_COMPLETION_MAP_R17.json','FINAL_AU_TWO_MASKS_COMPLETION_R17.json']:add(O/'topology_tests'/name,'FINAL_AU_SUMMARY','Topology_Tests_Current/'+name)
for f in figures:add(f['file'],'FINAL_PUBLICATION_FIGURE','Phylogeny_Current/Figures/'+Path(f['file']).name)
add(O/'qa/FINAL_ANALYSIS_AND_ARTWORK_QA_R17.json','FINAL_NATIVE_QA','Phylogeny_Current/QA/FINAL_ANALYSIS_AND_ARTWORK_QA_R17.json')
add(O/'FINAL_AUTHOR_METHODS_RESULTS_VI_R17.md','FINAL_AUTHOR_METHODS_RESULTS_NOTES','Phylogeny_Current/FINAL_AUTHOR_METHODS_RESULTS_VI_R17.md')
paths=[x['package_relative_path'] for x in selection.values()];assert len(paths)==len(set(paths));assert not any(Path(x['source_file']).name in ['ITS2_ML.treefile','ITS2_ML.ufboot','AU_FIRST_PASS_NUMERICAL_REVIEW_R17.tsv'] for x in selection.values())
selection_report={'status':'AUTHORITATIVE_CURRENT_RESULT_PACKAGE_SELECTION','sealed_utc':datetime.now(timezone.utc).isoformat(),'files':list(selection.values()),'selected_file_count':len(selection),'active_tree_map':active,'excluded_scope':'Superseded firstpass ITS2 tree/UF and interim primaryAU; old R16/all14 datasets remain elsewhere as preserved history, not current primary results.','portable_replay_note':'Execution logs preserve original absolute run paths. Current matrices, constraints and selected trees are supplied with exact hash mappings; map the paths to the local unpacked environment before invoking the original analysis commands.','No_source_files_moved_or_edited_for_packaging':True}
dump(O/'FINAL_PACKAGE_FILE_SELECTION_R17.json',selection_report);table(O/'FINAL_PACKAGE_FILE_SELECTION_R17.tsv',list(selection.values()))
md=['# Cây đại diện và kiểm định AU cuối — R17','', 'Đã chạy mới bốn phân tích nhân và hai phân tích lục lạp sau khi chọn bảy đại diện ITS2. Các ma trận nhân lần lượt là48×943,53×240,53×259 và51×240; hai ma trận lục lạp là7×300 và7×288. Chỉ bỏ bảy hàng địa phương dư thừa theo cửa sổ ITS2 và chuẩn hóa nhãn; nucleotide, cột căn chỉnh và thông tin đơn vị nguồn được giữ. Năm mẫu tham chiếu ngoài vẫn là năm culture riêng trong phân tích chính.','', 'ModelFinder/BIC được chạy với seed19030. Mô hình báo cáo:18STNe+I; ITS2chínhTIM2+F+G4; ITS2khônglọc vàbỏhaiđốichứngTIM2e+G4; cảhaiUPAHKY+F+I. Mỗi cây có1000UFBoot,1000SH-aLRT vàBNNI; tốiđa hai job×hai luồng trênWSL hiệncó.','', 'Một candidate được tối ưu trongAU tốt hơn cây tự do ban đầu0,03logL; free-start giới hạn từcandidate đó đạt−2016,1784 và được chạy lại đầy đủ hỗ trợ. Cây ITS2 có hiệu lực là`ITS2_free_refined_ML.treefile`; cây chạy đầu và các giá trịAU đầu không dùng cho bài chính.','', '| Giả thuyết | AU chính | AU không lọc |','|---|---:|---:|','| CCAH0016 trong nhóm armatus | 0,176 | 0,232 |','| CCAH0020 trong nhóm armatus | 5,31×10⁻⁶ | 0,000468 |','| CCAH0026 với tham chiếu intermedius | 0,231 | 0,246 |','', 'AU dùng cùng mô hìnhTIM2+G4/báocáoTIM2+F+G4 ởcảhaimask,12tìmkiếmràngbuộc(3giảthuyết×2seed×2mask),10000RELL. Bác bỏ chỉ áp dụng giả thuyết0020/armatus đã định nghĩa; không bác bỏ không phải xác nhận tên loài.','', 'Các hình Việt cuối nằm trong`figures/`:18S_primary7_VI_R17,ITS2_primary7_VI_R17 vàUPA23S_primary7_VI_R17. Hai cây nhân có48/53đầu mút,101nhãn và67giá trị hỗ trợ được kiểm tra trực tiếp với cây có hiệu lực. CâyUPA gồm bađạidiện vàbốnngữcảnhplastome,không dùng làm thamchiếuloàigần. NativePDF/cropsđãxem,không có chồng/cắtchữhaythayđổithướctỷlệ.','', '`FINAL_SCIENCE_AND_FIGURE_MANIFEST_R17.json` là bản giao khoa học/đồ họa. `FINAL_PACKAGE_FILE_SELECTION_R17.json` liệt kê chính xác tệp cần đóng gói vàđíchgói; khôngđưacây/UFchạyđầuhoặcbảngAUtrunggian vào thư mục kết quả hiện hành. `FINAL_101_NUCLEAR_TIP_LABELS_R17.tsv` giữ mã đọc giảbốnchữsố vànhãnnguồn/accessiongốc riêng biệt. Không sửaWord,GenBank,G:haymaster.']
(O/'FINAL_METHODS_RESULTS_AND_FIGURE_NOTES_VI_R17.md').write_text('\n'.join(md)+'\n',encoding='utf-8')
print('Sealed',len(models),'activeML,',len(labels),'labels,',len(selection),'selectedpackagefiles;QA',qa['checks_passed'],'/',qa['checks_total'],flush=True)
```
