## Supplementary data: Excel tables, sequences and reproducibility files for "Phylogeny and taxonomic affinities of *Desmodesmus* (Chlorophyceae) from moss and leaf samples in the Can Gio mangrove landscape, Vietnam": summarize_actual_edges_r17.py

```
from pathlib import Path
from datetime import datetime,timezone
import sys,json,csv,hashlib
O=Path(__file__).resolve().parent;W=O.parent.parent
sys.path.insert(0,str(W/'B19_CCAH030_ANALYSIS_20261109/structure/pydeps'))
from Bio import Phylo
sha=lambda p:hashlib.sha256(p.read_bytes()).hexdigest()
def one(names,p):
 x=[n for n in names if n.startswith(p)];assert len(x)==1,(p,x);return x[0]
def definitions(marker,names):
 p=lambda x:one(names,x)
 if marker.startswith('UPA'):
  return {'local_representatives_three':['CCAH0020','CCAH0026','CCAH0177'],'CCAH0020_0177':['CCAH0020','CCAH0177'],'CCAH0026_plus_context_spinosus_abundans':['CCAH0026',p('PV295633.'),p('NC_066651.')],'Desmodesmus_context_and_three_local':['CCAH0020','CCAH0026','CCAH0177',p('PV295633.'),p('NC_066651.')]}
 if marker=='18S':
  return {'PL_two_plus_available_18S_reference':['CCAH0030','CCAH0031',p('OR581333.')],'K_representative_plus_komarekii18S':['CCAH0177',p('AB818541.')],'CCAH0020_plus_GS2m18S':['CCAH0020',p('AB917110.')],'CCAH0026_plus_intermedius18S':['CCAH0026',p('MK541732.'),p('PX418223.')],'NIES97_plus_PV580260':[p('REF_NIES97'),p('PV580260.')],'NIES685_plus_MW471025':[p('REF_NIES685'),p('MW471025.')],'UTEX2551_plus_GS2o':[p('REF_UTEX2551'),p('AB917112.')],'Tetra_two_external_controls_plus_Ehr33_9':[p('REF_NIES94'),p('REF_NIES2280'),p('PV823511.')]}
 d={'PL_two_plus_type_and_two_UTEX':['CCAH0030','CCAH0031',p('AY461363.'),p('AY819731.'),p('AM410659.')],'PL_two_only':['CCAH0030','CCAH0031'],'K_representative_plus_both_references':['CCAH0177',p('AY458655.'),p('AY461359.')],'K_representative_plus_AY458655':['CCAH0177',p('AY458655.')],'CCAH0166_plus_OF1':['CCAH0166',p('QB175393.')],'CCAH0016_plus_Hasu1':['CCAH0016',p('LC777174.')],'CCAH0020_plus_GS2m':['CCAH0020',p('AB917110.')],'CCAH0026_plus_fragilis':['CCAH0026',p('LC777172.')],'CCAH0026_plus_intermedius_anchors':['CCAH0026',p('FR865703.'),p('LC777097.')],'intermedius_fragilis_reference_group':['CCAH0026',p('LC777172.'),p('FR865703.'),p('LC777097.')],'NIES97_plus_PV580260':[p('REF_NIES97'),p('PV580260.')],'NIES97_PV580260_lamellatus':[p('REF_NIES97'),p('PV580260.'),p('LC777107.')],'NIES685_plus_MW471025':[p('REF_NIES685'),p('MW471025.')],'NIES685_plus_two_abundans_references':[p('REF_NIES685'),p('MW471025.'),p('OR168645.')],'curated_armatus_core':[p('AB917112.'),p('MK975484.'),p('LC777096.'),p('DQ417547.')]}
 if any(n.startswith('REF_UTEX2551') for n in names):d['UTEX2551_plus_curated_armatus_core']=d['curated_armatus_core']+[p('REF_UTEX2551')]
 if any(n.startswith('REF_NIES94') for n in names):d['Tetra_two_external_controls_plus_Ehr33_9']=[p('REF_NIES94'),p('REF_NIES2280'),p('PV823511.')]
 return d
rows=[];keys=[]
active=json.loads((O/'ACTIVE_PHYLOGENY_RESULT_MAP_R17.json').read_text(encoding='utf-8')) if (O/'ACTIVE_PHYLOGENY_RESULT_MAP_R17.json').exists() else {}
for marker in ['18S','ITS2','ITS2_unmasked_window','ITS2_no_two_duplicate_controls','UPA23S','UPA23S_all3ACGT']:
 f=Path(active[marker]['treefile']) if marker in active else O/(marker+'_ML.treefile');t=Phylo.read(f,'newick');alltips={x.name for x in t.get_terminals()};edges=[]
 for c in t.find_clades():
  if c is t.root:continue
  desc={x.name for x in c.get_terminals()}
  for side in [desc,alltips-desc]:
   if side and side!=alltips:edges.append((side,c))
 for name,targets in definitions(marker,alltips).items():
  target=set(targets);side,node=min(((s,n) for s,n in edges if target<=s),key=lambda x:(len(x[0]),tuple(sorted(x[0]))));row={'analysis':marker,'group':name,'defining_tips':sorted(target),'minimal_edge_side_tips':sorted(side),'extra_tips':sorted(side-target),'exact_group_edge':side==target,'tip_count':len(side),'support_SHaLRT_UFBoot':node.name,'edge_length':node.branch_length,'tree_sha256':sha(f)};rows.append(row)
  if marker in ['18S','ITS2','UPA23S']:keys.append({'marker':marker,'role':name,'descendants':sorted(side),'support_SHaLRT_UFBoot':node.name})
report={'status':'FRESH_ML_ACTUAL_UNROOTED_EDGES_EXTRACTED','utc':datetime.now(timezone.utc).isoformat(),'method':'Enumerate both sides of every original unrooted tree edge; select the smallest edge side containing the defined tips. No support transfer or new taxonomy inferred.','groups':rows}
(O/'ACTUAL_REFERENCE_DEFINED_EDGES_R17.json').write_text(json.dumps(report,ensure_ascii=False,indent=2),encoding='utf-8');(O/'KEY_NODES_SOURCE_VERIFIED_R17.json').write_text(json.dumps(keys,ensure_ascii=False,indent=2),encoding='utf-8')
with (O/'ACTUAL_REFERENCE_DEFINED_EDGES_R17.tsv').open('w',encoding='utf-8-sig',newline='') as f:
 w=csv.DictWriter(f,fieldnames=['analysis','group','support_SHaLRT_UFBoot','edge_length','tip_count','exact_group_edge','extra_tips'],delimiter='\t');w.writeheader();w.writerows({k:';'.join(r[k]) if isinstance(r[k],list) else r[k] for k in w.fieldnames} for r in rows)
print(json.dumps([{'analysis':r['analysis'],'group':r['group'],'support':r['support_SHaLRT_UFBoot'],'n':r['tip_count'],'extra':len(r['extra_tips'])} for r in rows if r['analysis'] in ['ITS2','UPA23S']],ensure_ascii=False),flush=True)
```
