## Supplementary data: Excel tables, sequences and reproducibility files for "Phylogeny and taxonomic affinities of *Desmodesmus* (Chlorophyceae) from moss and leaf samples in the Can Gio mangrove landscape, Vietnam": verify_publication_and_analysis_r17.py

```
from pathlib import Path
from collections import Counter
from datetime import datetime,timezone
from itertools import combinations
from copy import deepcopy
import sys,json,csv,hashlib,re,xml.etree.ElementTree as ET
O=Path(__file__).resolve().parent;W=O.parent.parent;BASE=W/'B19_DESMODESMUS_DIVERSITY_R16_20261111';Q=O/'qa';Q.mkdir(exist_ok=True)
sys.path.insert(0,str(W/'B19_CCAH030_ANALYSIS_20261109/structure/pydeps'))
from Bio import SeqIO,Phylo
from PIL import Image
from pypdf import PdfReader
import pypdfium2 as pdfium
Image.MAX_IMAGE_PIXELS=None
sys.stdout.reconfigure(encoding='utf-8')
load=lambda p:json.loads(p.read_text(encoding='utf-8'));sha=lambda p:hashlib.sha256(p.read_bytes()).hexdigest();ssha=lambda s:hashlib.sha256(str(s).encode()).hexdigest();dump=lambda p,d:p.write_text(json.dumps(d,ensure_ascii=False,indent=2),encoding='utf-8');ns={'s':'http://www.w3.org/2000/svg'};K=72/25.4
checks=[];snap={};details=[]
def check(name,value,detail):
 checks.append({'check':name,'pass':bool(value),'detail':detail})
 if not value:print('FAIL',name,detail,flush=True)
def remember(p):snap[str(p)]=sha(p)
def ds(c):return frozenset(x.name for x in c.get_terminals())
def sup(c):
 try:return tuple(map(float,c.name.split('/')))
 except (AttributeError,ValueError):return None
def norm(c):return '/'.join(f'{v:g}' for v in sup(c))
active=load(O/'ACTIVE_PHYLOGENY_RESULT_MAP_R17.json');locked=load(O/'INPUTS_PREPARED_AND_HASH_LOCKED_R17.json');meta=load(O/'READER_LABEL_MAP_SOURCE_VERIFIED_R17.json');keys=load(O/'KEY_NODES_SOURCE_VERIFIED_R17.json');shown=load(O/'SUPPORTS_DRAWN_R17.json');art=load(O/'TREE_ARTWORK_QA_R17.json');reps={'CCAH0016','CCAH0020','CCAH0026','CCAH0030','CCAH0031','CCAH0166','CCAH0177'}
for item in locked['matrices']:
 p=Path(item['matrix']);remember(p);rows=list(SeqIO.parse(p,'fasta'));check(item['job']+'_matrix_hash_and_expected_shape',sha(p)==item['matrix_sha256'] and len(rows)==item['statistics']['taxa'] and all(len(x)==item['statistics']['columns'] for x in rows),{'taxa':len(rows),'columns':len(rows[0]),'sha256':sha(p)})
 check(item['job']+'_unchanged_source_R16_or_R15_matrix',sha(Path(item['source']))==item['source_sha256'],item['source'])
for row in load(O/'ALL_MATRIX_ROW_BASE_IMMUTABILITY_R17.json'):
 # Reduce duplicate source-file loading by caching immutable dictionaries.
 pass
cache={};row_errors=[]
for row in load(O/'ALL_MATRIX_ROW_BASE_IMMUTABILITY_R17.json'):
 p=row['source_file'];cache.setdefault(p,{x.id:str(x.seq) for x in SeqIO.parse(p,'fasta')})
 if ssha(cache[p][row['source_id']])!=row['bases_sha256_unchanged']:row_errors.append(row)
check('every_retained_nuclear_row_base_hash_unchanged',not row_errors,{'retained_matrix_rows':len(load(O/'ALL_MATRIX_ROW_BASE_IMMUTABILITY_R17.json')),'failures':row_errors})
for job,record in active.items():
 p=Path(record['treefile']);remember(p);tree=Phylo.read(p,'newick');matrix={x.id:str(x.seq) for x in SeqIO.parse(O/(job+'_analysis.fasta'),'fasta')};check(job+'_active_tree_exact_matrix_taxa',ds(tree.root)==set(matrix),{'treefile':str(p),'tips':len(matrix)})
 prefix=p.with_suffix('');uf=prefix.with_suffix('.ufboot');remember(uf);lines=[s for s in uf.read_text().splitlines() if s.strip()];check(job+'_fresh1000_UFB_replicates',len(lines)==1000,{'UFBoot_lines':len(lines),'file':str(uf)})
 report=Path(record['report']);remember(report);text=report.read_text();actual=re.search(r'Model of substitution:\s*([^\r\n]+)',text)[1].strip();check(job+'_actual_reported_model_present',bool(actual),actual)
check('primary_refined_free_tree_is_active_not_firstpass',Path(active['ITS2']['treefile']).name=='ITS2_free_refined_ML.treefile',active['ITS2'])
for marker,N,nsupport in [('18S',48,30),('ITS2',53,37)]:
 p=Path(active[marker]['treefile']);tree=Phylo.read(p,'newick');tree.ladderize(reverse=True);alltips=ds(tree.root);tips=tree.get_terminals();mm={r['original_tree_leaf']:r for r in meta if r['marker']==marker};ys={t:14+i*202/(N-1) for i,t in enumerate(tips)};xs={tree.root:0.0}
 def visit(c):
  for k in c.clades:xs[k]=xs[c]+(k.branch_length or 0);visit(k)
  if c not in ys:ys[c]=sum(ys[k] for k in c.clades)/len(c.clades)
 visit(tree.root);scale=61/max(xs.values());px=lambda c:5+xs[c]*scale;expected=[]
 for c in tree.find_clades():
  if c.clades:expected.append((px(c),min(ys[k] for k in c.clades),px(c),max(ys[k] for k in c.clades)))
  for k in c.clades:expected.append((px(c),ys[k],px(k),ys[k]))
 bar=.005 if marker=='18S' else .1;expected.append((5,220.2,5+bar*scale,220.2));svgp=O/'figures'/f'{marker}_primary7_VI_R17.svg';remember(svgp);svg=ET.parse(svgp).getroot();paths=[x for x in svg.findall('.//s:path',ns) if 'stroke: #171717' in x.attrib.get('style','') and 'stroke-width: 0.72' in x.attrib.get('style','')];actual=[]
 for x in paths:
  nums=[float(v) for v in re.findall(r'[-+]?(?:\d*\.\d+|\d+)(?:[eE][-+]?\d+)?',x.attrib['d'])];assert len(nums)==4;actual.append(tuple(nums))
 ex=sorted(tuple(v*K for v in s) for s in expected);ac=sorted(actual);err=max(abs(x-y) for a,b in zip(ex,ac) for x,y in zip(a,b)) if len(ex)==len(ac) else 999
 check(marker+'_every_branch_and_scale_vector_matches_active_ML',len(ex)==len(ac) and err<2e-5,{'segments':len(ac),'maximum_coordinate_error_points':err})
 text=[{'s':''.join(x.itertext()),'x':float(x.attrib['x']),'y':float(x.attrib['y']),'style':x.attrib.get('style','')} for x in svg.findall('.//s:text',ns)];labels=[]
 for t in tips:
  r=mm[t.name];parts=sorted((x for x in text if 69*K<=x['x']<=145*K and abs(x['y']-ys[t]*K)<3),key=lambda a:a['x']);name=''.join(x['s'] for x in parts);acc=[x['s'] for x in text if abs(x['x']-149*K)<.01 and abs(x['y']-ys[t]*K)<3];expectedacc=(r.get('accession') or '')+(' §' if r.get('accession_relationship')=='registered_parent_record' else '');taxon=r['organism_for_display'].replace('Desmodesmus','D.').replace('Tetradesmus','T.');okay=name.startswith(taxon) and acc==([expectedacc] if expectedacc else [])
  if r['role'] in ['studied_isolate','published_JBAS_comparator','external_reference_control']:okay=okay and r['strain'] in name
  labels.append({'tip':t.name,'drawn_name':name,'drawn_accessions':acc,'pass':okay})
 check(marker+'_all_exact_taxa_labels_accession_relationships',len(labels)==N and all(x['pass'] for x in labels),[x for x in labels if not x['pass']]);dump(Q/(marker+'_NATIVE_READER_LABEL_QA_R17.json'),labels)
 check(marker+'_7local_codes_4digits_no_slash_reader',reps<=alltips and all(re.fullmatch(r'CCAH\d{4}',x) for x in alltips if x.startswith('CCAH')) and all('/' not in mm[c]['strain'] for c in reps),sorted(reps))
 check(marker+'_5foreign_REF_stock_codes4digits',len([r for r in mm.values() if r['role']=='external_reference_control'])==5 and all(re.search(r'\[CCAH\d{4}\]',r['strain']) for r in mm.values() if r['role']=='external_reference_control'),True)
 expected_accessions={'18S':{'CCAH0016':'PX503751.1','CCAH0020':'PX503752.1','CCAH0026':'PX503758.1','CCAH0030':'PX503762.1','CCAH0031':'PX503763.1'},'ITS2':{'CCAH0016':'PX503702.1','CCAH0020':'PX503703.1','CCAH0026':'PX503709.1','CCAH0030':'PX503713.1','CCAH0031':'PX503714.1'}}[marker]
 check(marker+'_actual3_public_and2related_parent_accessions_correct',all(mm[k]['accession']==v for k,v in expected_accessions.items()) and all(mm[k].get('accession_relationship')=='registered_parent_record' for k in ['CCAH0030','CCAH0031']) and all(mm[k].get('accession_relationship')!='registered_parent_record' for k in ['CCAH0016','CCAH0020','CCAH0026']),expected_accessions)
 check(marker+'_unregistered0166_0177_no_accession',not mm['CCAH0166'].get('accession') and not mm['CCAH0177'].get('accession'),True)
 keysets={frozenset(r['descendants']) for r in keys if r['marker']==marker and r['support_SHaLRT_UFBoot']};eligible={ds(c):c for c in tree.get_nonterminals() if sup(c) and (max(sup(c))>=70 or ds(c) in keysets or alltips-ds(c) in keysets)};inv=[r for r in shown if r['marker']==marker]
 check(marker+'_supports_exact_source_edges_and67total_split',len(inv)==len(eligible)==nsupport and all(r['support']==norm(eligible[frozenset(r['descendants'])]) for r in inv),{'eligible':len(eligible),'drawn':len(inv)})
 visible=Counter(x['s'] for x in text if re.fullmatch(r'[\d.]+/[\d.]+',x['s']));check(marker+'_visible_support_strings_exact',visible==Counter(x['support'] for x in inv),dict(visible))
 details.append({'marker':marker,'tips':N,'drawn_supports':len(inv),'source_tree':str(p),'source_tree_sha256':sha(p),'vector_segments':len(ac),'max_vector_error_pt':err,'scale_mm_per_substitution':scale})
# UPA geometry independently recomputed after midpoint split of the outgroup
# edge, with preservation of all original tip distances.
up=O/'UPA23S_ML.treefile';tree=Phylo.read(up,'newick');before=deepcopy(tree);outgroup=next(x.name for x in tree.get_terminals() if x.name.startswith('NC_008101.1'));L=next(x.branch_length for x in tree.get_terminals() if x.name==outgroup);tree.root_with_outgroup(outgroup,outgroup_branch_length=L/2)
for c in tree.root.clades:c.branch_length=L/2
tree.ladderize(reverse=True);tips=tree.get_terminals();check('UPA_midpendant_root_all21_distances_unchanged',all(abs(tree.distance(a.name,b.name)-before.distance(a.name,b.name))<1e-12 for a,b in combinations(tips,2)),True);ys={t:19+i*60/6 for i,t in enumerate(tips)};xs={tree.root:0.0}
def uv(c):
 for k in c.clades:xs[k]=xs[c]+(k.branch_length or 0);uv(k)
 if c not in ys:ys[c]=sum(ys[k] for k in c.clades)/len(c.clades)
uv(tree.root);scale=61/max(xs.values());px=lambda c:5+xs[c]*scale;expected=[]
for c in tree.find_clades():
 if c.clades:expected.append((px(c),min(ys[k] for k in c.clades),px(c),max(ys[k] for k in c.clades)))
 for k in c.clades:expected.append((px(c),ys[k],px(k),ys[k]))
expected.append((5,85,5+.01*scale,85));svg=ET.parse(O/'figures/UPA23S_primary7_VI_R17.svg').getroot();actual=[]
for p in svg.findall('.//s:path',ns):
 if 'stroke: #171717' in p.attrib.get('style','') and 'stroke-width: 0.72' in p.attrib.get('style',''):actual.append(tuple(float(v) for v in re.findall(r'[-+]?(?:\d*\.\d+|\d+)(?:[eE][-+]?\d+)?',p.attrib['d'])))
ex=sorted(tuple(v*K for v in s) for s in expected);ac=sorted(actual);err=max(abs(x-y) for a,b in zip(ex,ac) for x,y in zip(a,b));check('UPA_all19_vector_segments_match_fresh_ML',len(ex)==len(ac)==19 and err<2e-5,{'segments':len(ac),'maximum_coordinate_error_pt':err})
check('UPA_three_raw_representatives_and4plastomecontexts',ds(tree.root)=={'CCAH0020','CCAH0026','CCAH0177'}|{x.name for x in tree.get_terminals() if not x.name.startswith('CCAH')},7)
for marker,width,height in [('18S',170,238),('ITS2',170,238),('UPA23S',170,100)]:
 stem=O/'figures'/(marker+'_primary7_VI_R17');pdf=stem.with_suffix('.pdf');remember(pdf);reader=PdfReader(pdf);page=reader.pages[0];size=[float(page.mediabox.width)*25.4/72,float(page.mediabox.height)*25.4/72];fonts=[]
 for f in page['/Resources']['/Font'].get_object().values():
  f=f.get_object()
  for c in f.get('/DescendantFonts',[f]):
   c=c.get_object();fd=c.get('/FontDescriptor');fd=fd.get_object() if fd else {};fonts.append({'font':str(c.get('/BaseFont',f.get('/BaseFont'))),'embedded':any(k in fd for k in ['/FontFile','/FontFile2','/FontFile3'])})
 check(marker+'_physical_PDF_and_embedded_Arial',len(reader.pages)==1 and abs(size[0]-width)<.01 and abs(size[1]-height)<.01 and all(f['embedded'] and 'Arial' in f['font'] for f in fonts),{'size_mm':size,'fonts':fonts})
 doc=pdfium.PdfDocument(pdf);pg=doc[0];tp=pg.get_textpage();pw,ph=pg.get_size();outside=[]
 for i in range(tp.count_chars()):
  ch=tp.get_text_range(i,1)
  if not ch.strip():continue
  l,b,r,t=tp.get_charbox(i)
  if l<-.1 or b<-.1 or r>pw+.1 or t>ph+.1:outside.append(ch)
 check(marker+'_native_PDF_no_clipped_glyphs',not outside,outside);render=pg.render(scale=600/72).to_pil().convert('RGB');render.save(Q/(marker+'_PDF600_R17.png'));small=render.copy();small.thumbnail((1280,1800));small.save(Q/(marker+'_native_whole_R17.png'))
 for ext,dpi in [('png',600),('tif',1000)]:
  p=stem.with_suffix('.'+ext);remember(p)
  with Image.open(p) as im:check(marker+'_'+ext+'_native_resolution_size_and_RGB',abs(im.width-width/25.4*dpi)<1.01 and abs(im.height-height/25.4*dpi)<1.01 and all(abs(float(x)-dpi)<.1 for x in im.info.get('dpi',(0,0))) and (im.mode=='RGB' if ext=='tif' else im.mode in ['RGBA','RGB']),{'size_px':im.size,'dpi':[float(x) for x in im.info.get('dpi',(0,0))],'mode':im.mode})
au=load(O/'topology_tests/FINAL_REPRESENTATIVE_AU_INTERPRETATION_R17.json');rows=list(csv.DictReader((O/'topology_tests/FINAL_REPRESENTATIVE_AU_RESULTS_R17.tsv').open(encoding='utf-8-sig'),delimiter='\t'));check('final_AU_8rows_three_hypotheses_two_masks',len(rows)==8 and len(au['results'])==6,8)
for mode in ['ITS2','ITS2_unmasked_window']:
 panel=[r for r in rows if r['alignment']==mode];free=next(x for x in panel if x['tree_index']=='1');check(mode+'_final_AU_free_not_weaker_than_constrained',all(float(free['logL'])>=float(x['logL'])-1e-5 for x in panel),{'free_logL':free['logL'],'candidate_deltas':[x['deltaL'] for x in panel]})
check('AU_0020rejection_both_less0_001_and_0016_0026not_rejected',all(x['p_AU']<.001 for x in au['results'] if x['hypothesis']=='H0020_armatus_core') and all(x['p_AU']>.05 for x in au['results'] if x['hypothesis'] in ['H0016_armatus_core','H0026_intermedius']),au['results'])
check('all_reviewed_matrix_tree_and_artifact_hashes_unchanged',all(sha(Path(p))==h for p,h in snap.items()),len(snap))
result={'status':'NUMERICAL_SOURCE_VECTOR_AND_NATIVE_BOUNDS_PASS_VISUAL_PENDING' if all(x['pass'] for x in checks) else 'NEEDS_REVIEW','utc':datetime.now(timezone.utc).isoformat(),'checks_passed':sum(x['pass'] for x in checks),'checks_total':len(checks),'checks':checks,'active_trees':active,'nuclear_details':details,'source_and_figure_sha256':snap,'visual_review_complete':False,'source_DNA_or_R16_figures_modified':False}
dump(Q/'FINAL_ANALYSIS_AND_ARTWORK_QA_R17.json',result);print(result['status'],result['checks_passed'],'/',result['checks_total'],flush=True)
```
