## Supplementary data: Excel tables, sequences and reproducibility files for "Phylogeny and taxonomic affinities of *Desmodesmus* (Chlorophyceae) from moss and leaf samples in the Can Gio mangrove landscape, Vietnam": reanalyse_primary7_r18.py

```
"""Recompute the seven-type source comparisons; no population significance tests.

First archival preparation: --prepare-inputs. Subsequent runs use only inputs/.
All DNA in inputs/ is projected unchanged from the frozen source matrices.
"""
from pathlib import Path
from itertools import combinations
from statistics import mean
from collections import defaultdict
from datetime import datetime, timezone
import argparse,csv,json,hashlib,sys,math,shutil

HERE=Path(__file__).resolve().parent
WORK=HERE.parents[1]
R17=WORK/'B19_HABITAT_GENETIC_DIVERSITY_VI_R17_20261111'
R16=WORK/'B19_DESMODESMUS_DIVERSITY_R16_20261111'
ap=argparse.ArgumentParser();ap.add_argument('--prepare-inputs',action='store_true');ap.add_argument('--no-figures',action='store_true');ap.add_argument('--input-dir',type=Path);ap.add_argument('--output-dir',type=Path);args=ap.parse_args()
IN=args.input_dir.resolve() if args.input_dir else HERE/'inputs';IN.mkdir(exist_ok=True)
OUT=args.output_dir.resolve() if args.output_dir else HERE/'tables';OUT.mkdir(parents=True,exist_ok=True)
FIG=HERE/'figures';FIG.mkdir(exist_ok=True)
def sha(p):return hashlib.sha256(Path(p).read_bytes()).hexdigest()
def seqsha(s):return hashlib.sha256(s.encode()).hexdigest()
def load(p):return json.loads(Path(p).read_text(encoding='utf-8-sig'))
def tab(p):return list(csv.DictReader(Path(p).open(encoding='utf-8-sig'),delimiter='\t'))
def dump(p,x):Path(p).write_text(json.dumps(x,ensure_ascii=False,indent=2)+'\n',encoding='utf-8')
def table(p,rows):
    fields=list(dict.fromkeys(k for r in rows for k in r))
    with Path(p).open('w',encoding='utf-8-sig',newline='') as f:
        w=csv.DictWriter(f,fieldnames=fields,delimiter='\t');w.writeheader();w.writerows(rows)
def fa(p):
    d={};k=None
    for l in Path(p).read_text(encoding='utf-8-sig').splitlines():
        if l.startswith('>'):k=l[1:].split()[0];assert k not in d;d[k]=''
        elif l.strip():d[k]+=l.strip()
    return d
def savefa(p,d):Path(p).write_text(''.join('>'+k+'\n'+s+'\n' for k,s in d.items()),encoding='utf-8')

if args.prepare_inputs:
    sources={name:R16/'phylogeny'/name for name in ['ITS2_analysis.fasta','ITS2_homologous_window_unaligned.fasta']}
    arrays={name:fa(p) for name,p in sources.items()}
    aliases=tab(R17/'deduplicated_primary_genetics/SOURCE14_IDENTIFIER_TO_PRIMARY7_CROSSWALK_R17.tsv')
    units=tab(R17/'deduplicated_primary_genetics/PRIMARY7_UNIT_MEMBERSHIP_R17.tsv')
    unit_by_id={r['primary_unit']:r for r in units}
    for r in aliases:r['reference_associated_group']=unit_by_id[r['primary_unit']]['reference_associated_group']
    def key(row,arr):
        code=row['source_identifier_as_stored']
        if code in arr:return code
        accessions={'CCAH016':'PX503702.','CCAH020':'PX503703.','CCAH024':'PX503707.','CCAH026':'PX503709.','CCAH027':'PX503710.'}
        return next(k for k in arr if k.startswith(accessions[code]))
    projections=[]
    for name,arr in arrays.items():
        subset={r['normalized_source_identifier']:arr[key(r,arr)] for r in aliases}
        target=IN/('SOURCE14_ALIGNMENT240.fasta' if name=='ITS2_analysis.fasta' else 'SOURCE14_UNGAPPED_WINDOWS.fasta')
        savefa(target,subset)
        for r in aliases:
            sid=r['normalized_source_identifier'];sk=key(r,arr)
            projections.append(dict(output_file=target.name,canonical_id=sid,source_id_as_stored=sk,source_file=str(sources[name].resolve()),source_file_sha256=sha(sources[name]),unchanged_bases_sha256=seqsha(arr[sk]),length=len(arr[sk])))
    table(IN/'SOURCE14_METADATA_AND_PRIMARY7_MEMBERSHIP.tsv',aliases)
    table(IN/'SOURCE_ROW_BASE_PROJECTION_PROVENANCE.tsv',projections)
    presence=tab(R17/'deduplicated_primary_genetics/PRIMARY7_BY_EIGHT_SOURCE_BINARY_PRESENCE_R17.tsv')
    table(IN/'SOURCE7_BY8_PRESENCE_RECORDS.tsv',presence)
    baseline=[dict(path=str(p.resolve()),sha256=sha(p)) for p in sources.values()]
    baseline += [dict(path=str((R17/'deduplicated_primary_genetics'/x).resolve()),sha256=sha(R17/'deduplicated_primary_genetics'/x)) for x in ['SOURCE14_IDENTIFIER_TO_PRIMARY7_CROSSWALK_R17.tsv','PRIMARY7_UNIT_MEMBERSHIP_R17.tsv','PRIMARY7_BY_EIGHT_SOURCE_BINARY_PRESENCE_R17.tsv']]
    dump(IN/'ARCHIVAL_SOURCE_FILE_HASHES.json',baseline)

metadata=tab(IN/'SOURCE14_METADATA_AND_PRIMARY7_MEMBERSHIP.tsv')
sourcealign=fa(IN/'SOURCE14_ALIGNMENT240.fasta');sourcewin=fa(IN/'SOURCE14_UNGAPPED_WINDOWS.fasta')
assert len(metadata)==len(sourcealign)==len(sourcewin)==14
assert {len(s) for s in sourcealign.values()}=={240}
reps=[r for r in metadata if r['included_as_primary_representative']=='True']
assert len(reps)==7
ids=[r['primary_unit'] for r in reps]
assert ids==['CCAH0016','CCAH0020','CCAH0026','CCAH0030','CCAH0031','CCAH0166','CCAH0177']
assert all(len(k)==8 and k.startswith('CCAH') and k[4:].isdigit() for k in sourcealign)
for p in tab(IN/'SOURCE_ROW_BASE_PROJECTION_PROVENANCE.tsv'):
    d=sourcealign if p['output_file']=='SOURCE14_ALIGNMENT240.fasta' else sourcewin
    assert seqsha(d[p['canonical_id']])==p['unchanged_bases_sha256'] and len(d[p['canonical_id']])==int(p['length'])
for r in metadata:
    assert sourcewin[r['normalized_source_identifier']]==sourcewin[r['primary_unit']],r
alignment={k:sourcealign[k] for k in ids}
keep=[i for i in range(240) if all(s[i] in 'ACGT' for s in alignment.values())]
assert len(keep)==236
core={k:''.join(alignment[k][i] for i in keep) for k in ids}
windows={k:sourcewin[k] for k in ids}
assert len(set(windows.values()))==7
hab={r['primary_unit']:r['habitat_source_category'] for r in reps}
group={r['primary_unit']:r['reference_associated_group'] for r in reps}
typ={r['primary_unit']:r['ITS2_type'] for r in reps}
assert [sum(hab[k]==h for k in ids) for h in ['Water','Moss','Leaf']]==[4,2,1]
assert len(set(group.values()))==6
savefa(OUT/'PRIMARY7_ITS2_ALIGNMENT240_R18.fasta',alignment)
savefa(OUT/'PRIMARY7_ITS2_COMPLETE_ACGT236_R18.fasta',core)
savefa(OUT/'PRIMARY7_ITS2_UNGAPPED_WINDOWS_R18.fasta',windows)
dump(OUT/'PRIMARY7_COMPLETE_ACGT_CORE_COLUMNS_R18.json',dict(source_alignment_sites=240,common_ACGT_sites=236,alignment_columns1=[i+1 for i in keep],all_pairs_same_columns=True,leaf_within_distance=None))
units=[]
for r in reps:
    c=r['primary_unit'];members=[m for m in metadata if m['primary_unit']==c]
    units.append(dict(primary_unit=c,ITS2_type=typ[c],habitat_source_category=hab[c],reference_associated_group=group[c],same_ITS2_source_identifiers=';'.join(x['normalized_source_identifier'] for x in members),source_record_occurrences=len(members),recorded_source_codes=len({x['recorded_source_code'] for x in members}),primary_analysis_weight=1,ungapped_window_nt=len(windows[c]),core_sites=236,ungapped_window_sha256=seqsha(windows[c])))
table(OUT/'PRIMARY7_UNIT_MEMBERSHIP_R18.tsv',units)
table(OUT/'SOURCE14_IDENTIFIER_TO_PRIMARY7_CROSSWALK_R18.tsv',metadata)
presence=tab(IN/'SOURCE7_BY8_PRESENCE_RECORDS.tsv');assert len(presence)==56
assert len({r['recorded_source_code'] for r in presence})==8
assert all(int(r['presence']) in [0,1] for r in presence)
table(OUT/'PRIMARY7_BY_EIGHT_SOURCE_BINARY_PRESENCE_R18.tsv',presence)
pairs=[]
for a,b in combinations(ids,2):
    n=sum(x!=y for x,y in zip(core[a],core[b]))
    pairs.append(dict(primary_unit_a=a,primary_unit_b=b,ITS2_type_a=typ[a],ITS2_type_b=typ[b],habitat_a=hab[a],habitat_b=hab[b],same_reference_group=group[a]==group[b],core_sites=236,nucleotide_differences=n,p_distance=n/236,p_distance_percent=100*n/236))
assert len(pairs)==21 and all(r['nucleotide_differences']>0 for r in pairs)
table(OUT/'PRIMARY7_ALL21_PAIRWISE_P_DISTANCES_R18.tsv',pairs)
summary=[];comparisons=[];hv={'Water':'Nước','Moss':'Rêu','Leaf':'Lá'}
for h in hv:
    cc=[c for c in ids if hab[c]==h];pp=[r for r in pairs if r['habitat_a']==r['habitat_b']==h]
    summary.append(dict(habitat_source_category=h,habitat_vi=hv[h],primary_ITS2_units=len(cc),recorded_source_codes=len({r['recorded_source_code'] for r in metadata if r['habitat_source_category']==h}),reference_associated_groups=len({group[c] for c in cc}),core_sites=236,segregating_sites_among_primary_units=sum(len({core[c][i] for c in cc})>1 for i in range(236)) if pp else None,distinct_primary_unit_pairs=len(pp),mean_nucleotide_differences=mean(r['nucleotide_differences'] for r in pp) if pp else None,mean_p_distance=mean(r['p_distance'] for r in pp) if pp else None,min_p_distance=min(r['p_distance'] for r in pp) if pp else None,max_p_distance=max(r['p_distance'] for r in pp) if pp else None,status='DEFINED_DISTINCT_TYPE_DISTANCE' if pp else 'NA_SINGLE_TYPE_NO_WITHIN_PAIR'))
combos=[('Water','Water'),('Moss','Moss'),('Leaf','Leaf'),('Water','Moss'),('Water','Leaf'),('Moss','Leaf')]
for a,b in combos:
    pp=[r for r in pairs if (r['habitat_a'],r['habitat_b']) in [(a,b),(b,a)]]
    comparisons.append(dict(habitat_a=a,habitat_b=b,distinct_type_pairs=len(pp),core_sites=236,mean_nucleotide_differences=mean(r['nucleotide_differences'] for r in pp) if pp else None,mean_p_distance=mean(r['p_distance'] for r in pp) if pp else None,min_p_distance=min(r['p_distance'] for r in pp) if pp else None,max_p_distance=max(r['p_distance'] for r in pp) if pp else None,same_reference_group_pairs=sum(r['same_reference_group'] for r in pp),status='DEFINED_DISTINCT_TYPE_DISTANCE' if pp else 'NA_SINGLE_LEAF_TYPE_NO_PAIR'))
table(OUT/'PRIMARY7_HABITAT_DIVERSITY_SUMMARY_R18.tsv',summary)
table(OUT/'PRIMARY7_WITHIN_BETWEEN_HABITAT_DISTANCES_R18.tsv',comparisons)
within=[r['p_distance'] for r in pairs if r['habitat_a']==r['habitat_b']];between=[r['p_distance'] for r in pairs if r['habitat_a']!=r['habitat_b']]
weighted=[dict(weighting='DISTINCT_PAIR_EQUAL_WEIGHT',within_estimable_categories=2,within_pairs=7,between_categories=3,between_pairs=14,within_mean_p=mean(within),between_mean_p=mean(between),within_percent=100*mean(within),between_percent=100*mean(between),within_larger=mean(within)>mean(between),estimand='Mean over distinct observed pairs; water supplies6of7within pairs.'),dict(weighting='CATEGORY_EQUAL_WEIGHT',within_estimable_categories=2,within_pairs=7,between_categories=3,between_pairs=14,within_mean_p=mean(r['mean_p_distance'] for r in comparisons[:2]),between_mean_p=mean(r['mean_p_distance'] for r in comparisons[3:]),within_percent=100*mean(r['mean_p_distance'] for r in comparisons[:2]),between_percent=100*mean(r['mean_p_distance'] for r in comparisons[3:]),within_larger=mean(r['mean_p_distance'] for r in comparisons[:2])>mean(r['mean_p_distance'] for r in comparisons[3:]),estimand='Mean over estimable habitat-category means; leafwithin remainsNA, never0.')]
assert weighted[0]['within_larger'] and not weighted[1]['within_larger']
table(OUT/'PRIMARY7_PAIR_AND_CATEGORY_WEIGHTING_SENSITIVITY_R18.tsv',weighted)
water=[k for k in ids if hab[k]=='Water'];legacy=[k for k in water if k!='CCAH0166'];addition=[]
for name,cc in [('legacy_three_unique_types',legacy),('including_CCAH0166_four_unique_types',water)]:
    pp=[r for r in pairs if r['primary_unit_a'] in cc and r['primary_unit_b'] in cc]
    addition.append(dict(water_subset=name,primary_units=len(cc),distinct_type_pairs=len(pp),core_sites=236,segregating_sites=sum(len({core[c][i] for c in cc})>1 for i in range(236)),mean_p_distance=mean(r['p_distance'] for r in pp)))
table(OUT/'WATER3_TO_WATER4_TYPE_ADDITION_R18.tsv',addition)

# Exact comparison of every recomputed distance with the earlier sealed outputs.
prior=tab(R17/'deduplicated_primary_genetics/PRIMARY7_ALL21_PAIRWISE_P_DISTANCES_R17.tsv') if R17.exists() else []
if prior:
    for n,o in zip(pairs,prior):
        assert (n['primary_unit_a'],n['primary_unit_b'])==(o['primary_unit_a'],o['primary_unit_b'])
        assert n['nucleotide_differences']==int(o['nucleotide_differences']) and n['p_distance']==float(o['p_distance_equal_primary_unit_weight'])
    assert core==fa(R17/'deduplicated_primary_genetics/PRIMARY7_ITS2_FIXED236_COMPLETE_ACGT_CORE_R17.fasta')
result=dict(status='PASS_RECOMPUTED_FROM_SOURCE14_UNCHANGED_BASES_PRIMARY7',created_utc=datetime.now(timezone.utc).isoformat(),primary_units=7,source_identifiers=14,reference_associated_groups=6,habitat_primary_units={'Water':4,'Moss':2,'Leaf':1},complete_ACGT_core_sites=236,all_pair_count=21,group_distances=comparisons,habitat_summary=summary,weighting_sensitivity=weighted,water_type_addition=addition,global_within_between_direction_robust=False,retained_statement='Within-water mean exceeds each between-category mean in this recovered set; a general within-versus-between direction is not stable across weighting schemes.',population_tests_performed=False,habitat_effect_identified=False,group_assignment_is_reference_association_not_six_confirmed_species=True,source_row_projection_verified=True,primary7_original_windows_identical_within_each_alias_group=True,all_recomputed21counts_match_sealed_R17=bool(prior),source_inputs=[dict(file=p.name,bytes=p.stat().st_size,sha256=sha(p)) for p in sorted(IN.iterdir()) if p.is_file()])
dump((OUT if args.output_dir else HERE)/'PRIMARY7_REANALYSIS_QA_R18.json',result)
if args.no_figures:
    print(json.dumps({'status':result['status'],'core':236,'pairs':21,'weighting_direction_reverses':True}));sys.exit()

sys.path.insert(0,str(WORK/'B19_CCAH030_ANALYSIS_20261109/structure/pydeps'))
import numpy as np
import matplotlib
matplotlib.use('Agg')
import matplotlib.pyplot as plt
from matplotlib.colors import ListedColormap
from matplotlib.ticker import FuncFormatter
from PIL import Image
plt.rcParams.update({'font.family':'Arial','font.size':8.3,'pdf.fonttype':42,'ps.fonttype':42,'svg.fonttype':'none'})
colors={'Water':'#356da6','Moss':'#008779','Leaf':'#c57c16'}
plotids=[c for h in hv for c in ids if hab[c]==h]
sources=list(dict.fromkeys(r['recorded_source_code'] for r in presence))
source_labels=['SP5','SP6','SP10','Mẫu5','SP12','A7','Rêu1','LáA5']
def export(fig,stem):
    for e in ['png','pdf','svg']:fig.savefig(FIG/(stem+'.'+e),dpi=600,facecolor='white')
    with Image.open(FIG/(stem+'.png')) as im:im.convert('RGB').save(FIG/(stem+'.tif'),compression='tiff_lzw',dpi=(600,600))
    plt.close(fig)
def percent(x,pos=None):return f'{x:g}'.replace('.',',')
fig,axes=plt.subplots(2,1,figsize=(17/2.54,17.8/2.54),gridspec_kw={'height_ratios':[1.15,1]});fig.subplots_adjust(left=.19,right=.98,top=.94,bottom=.11,hspace=.62)
ax=axes[0]
heat=np.array([[next(int(r['presence']) for r in presence if r['primary_unit']==c and r['recorded_source_code']==s) for s in sources] for c in plotids])
ax.imshow(heat,cmap=ListedColormap(['#ffffff','#4d849f']),vmin=0,vmax=1,aspect='auto')
ax.set_xticks(range(8),source_labels,fontsize=8);ax.set_yticks(range(7),plotids,fontsize=8)
for n,c in enumerate(plotids):
    ax.get_yticklabels()[n].set_color(colors[hab[c]])
    for j in range(8):
        if heat[n,j]:ax.text(j,n,'●',color='white',ha='center',va='center',fontsize=8)
ax.set_xticks(np.arange(-.5,8,1),minor=True);ax.set_yticks(np.arange(-.5,7,1),minor=True);ax.grid(which='minor',color='#e2e6e8',lw=.5);ax.tick_params(which='minor',bottom=False,left=False)
ax.set_xlabel('Mã nguồn thu');ax.set_title('Bảy kiểu ITS2 trong tám mã nguồn',pad=12,fontsize=9)
ax=axes[1]
for j,(a,b) in enumerate(combos):
    vals=[r['p_distance_percent'] for r in pairs if (r['habitat_a'],r['habitat_b']) in [(a,b),(b,a)]]
    if not vals:
        ax.text(j,.35,'NA',ha='center',va='bottom',fontsize=8)
        ax.text(j,21,'n=0',ha='center',fontsize=7.6)
    else:
        offsets=np.linspace(-.14,.14,len(vals)) if len(vals)>1 else [-.10]
        col=colors[a] if a==b else '#748b9a'
        ax.scatter([j+o for o in offsets],vals,s=23,c=col,edgecolor='white',linewidth=.4,zorder=3)
        ax.scatter([j if len(vals)>1 else j+.10],[mean(vals)],s=39,marker='D',c='white',edgecolor='#222222',linewidth=.9,zorder=4)
        ax.text(j,21,f'n={len(vals)}',ha='center',fontsize=7.6)
ax.set_xticks(range(6),['Nội nước','Nội rêu','Nội lá','Nước–rêu','Nước–lá','Rêu–lá'],rotation=24,ha='right',fontsize=8)
ax.set_ylabel('Vị trí khác nhau (%)');ax.set_ylim(-.3,22.7);ax.yaxis.set_major_formatter(FuncFormatter(percent));ax.grid(axis='y',color='#ebedef',lw=.5,zorder=0);ax.spines[['top','right']].set_visible(False)
ax.set_title('Từng cặp khác kiểu trên cùng 236 vị trí',pad=16,fontsize=9)
for ax,l in zip(axes,'AB'):ax.text(-.18,1.07,l,transform=ax.transAxes,fontweight='bold',fontsize=10.5)
export(fig,'R18_HINH1_HIEN_DIEN_VA_KHOANG_CACH')

lookup={frozenset((r['primary_unit_a'],r['primary_unit_b'])):r['p_distance_percent'] for r in pairs}
fig,ax=plt.subplots(figsize=(17/2.54,15.2/2.54));fig.subplots_adjust(left=.22,right=.80,bottom=.23,top=.86)
heat=np.array([[0 if a==b else lookup[frozenset((a,b))] for b in plotids] for a in plotids]);mask=np.ma.array(heat,mask=np.eye(7,dtype=bool));cmap=plt.get_cmap('viridis').copy();cmap.set_bad('#f0f0f0');im=ax.imshow(mask,cmap=cmap,vmin=0,interpolation='none')
ax.set_xticks(range(7),plotids,rotation=90,fontsize=8);ax.set_yticks(range(7),plotids,fontsize=8)
for j,c in enumerate(plotids):
    ax.get_xticklabels()[j].set_color(colors[hab[c]]);ax.get_yticklabels()[j].set_color(colors[hab[c]])
    for k in range(7):
        if j==k:ax.text(k,j,'—',ha='center',va='center',color='#555555',fontsize=8)
        elif j>k:
            v=heat[j,k];ax.text(k,j,f'{v:.2f}'.replace('.',','),ha='center',va='center',color='white' if v<10 else '#202020',fontsize=8)
ax.set_xticks(np.arange(-.5,7,1),minor=True);ax.set_yticks(np.arange(-.5,7,1),minor=True);ax.grid(which='minor',color='white',lw=.65);ax.tick_params(which='minor',bottom=False,left=False)
cb=fig.colorbar(im,ax=ax,fraction=.048,pad=.065);cb.ax.yaxis.set_major_formatter(FuncFormatter(percent));cb.set_label('Vị trí khác nhau (%)',fontsize=8)
ax.set_title('Khoảng cách giữa bảy kiểu ITS2',fontsize=9,pad=34)
for x,h in [(.28,'Water'),(.71,'Moss'),(.94,'Leaf')]:ax.text(x,1.055,hv[h],transform=ax.transAxes,ha='center',color=colors[h],fontsize=8.5,fontweight='bold')
export(fig,'R18_HINH2_MA_TRAN_ITS2_BAY_KIEU')

fig,ax=plt.subplots(figsize=(17/2.54,9/2.54));fig.subplots_adjust(left=.12,right=.97,bottom=.26,top=.86)
xx=np.arange(2);width=.25
for delta,key,label,col in [(-width/2,'within_percent','Trong nguồn','#4d7a9e'),(width/2,'between_percent','Giữa nguồn','#b68b54')]:
    vals=[r[key] for r in weighted];bars=ax.bar(xx+delta,vals,width=width,color=col,label=label)
    for b,v in zip(bars,vals):ax.text(b.get_x()+b.get_width()/2,v+.22,f'{v:.3f}'.replace('.',','),ha='center',fontsize=8)
ax.set_xticks(xx,['Trọng số bằng nhau cho từng cặp','Trọng số bằng nhau cho từng nhóm'],fontsize=8);ax.set_ylabel('Vị trí khác nhau trung bình (%)');ax.set_ylim(0,12.5);ax.yaxis.set_major_formatter(FuncFormatter(percent));ax.grid(axis='y',color='#e9ecef',lw=.5);ax.set_axisbelow(True);ax.spines[['top','right']].set_visible(False);ax.legend(frameon=False,loc='upper right',fontsize=8);ax.set_title('Độ nhạy của so sánh gộp theo cách cho trọng số',fontsize=9,pad=12)
ax.text(.5,-.25,'Trong nguồn: 7 cặp thuộc nước và rêu; nội lá không có cặp (NA).\nGiữa nguồn: 14 cặp; không dùng các cặp làm lặp sinh học độc lập.',transform=ax.transAxes,ha='center',va='top',fontsize=7.5)
export(fig,'R18_HINH_S_TRONG_SO_KHOANG_CACH')

captions={
    'genetic_source':'Hiện diện và khoảng cách ITS2 trong các mẫu Desmodesmus từ nước, rêu và lá. A, hiện diện của bảy kiểu trình tự trong tám mã nguồn. B, toàn bộ 21 cặp khác kiểu trên lõi chung 236 vị trí ACGT. Mỗi chấm là một cặp, hình thoi trắng là trung bình; n ghi số cặp lần lượt là 6, 1, 0, 8, 4 và 2. Nội lá là NA vì chỉ có một kiểu. Các nhãn nguồn của cùng một kiểu được giữ ở A để trình bày hiện diện, còn mỗi kiểu đóng góp một đơn vị ở B.',
    'genetic_matrix':'Khoảng cách giữa bảy kiểu ITS2 trên cùng 236 vị trí ACGT. Các số ở tam giác dưới là phần trăm vị trí khác nhau của 21 cặp; đường chéo không tham gia tính trung bình. Màu nhãn chỉ nguồn thu nước, rêu và lá; thứ tự hàng và cột theo loại nguồn.',
    'genetic_weighting':'Độ nhạy của so sánh gộp trong và giữa nguồn. Trọng số bằng nhau cho từng cặp cho trung bình trong nguồn 10,472% và giữa nguồn 9,231%; trọng số bằng nhau cho từng nhóm ước lượng được cho 6,285% và 9,004%. Nhóm nội lá không có cặp và luôn là NA. Cách thứ nhất gộp bảy cặp trong nguồn và 14 cặp giữa nguồn; cách thứ hai lấy trung bình hai nhóm trong nguồn và ba tổ hợp giữa nguồn.'
}
dump(HERE/'FIGURE_CAPTIONS_VI_R18.json',captions)
fqa=[]
for p in sorted(FIG.glob('*.tif')):
    with Image.open(p) as im:
        assert im.mode=='RGB' and min(im.info['dpi'])>=599
        fqa.append(dict(file=p.name,mode=im.mode,pixels=list(im.size),dpi=[float(x) for x in im.info['dpi']],width_cm=float(im.width/im.info['dpi'][0]*2.54),sha256=sha(p)))
dump(HERE/'GENETIC_FIGURE_EXPORT_QA_R18.json',dict(status='PASS_3_NATIVE_FIGURES_RGB600DPI_17CM',figures=fqa))
print(json.dumps({'status':result['status'],'core':236,'pairs':21,'figures':len(fqa),'weighting_direction_reverses':True}))
```
