## Supplementary data: Excel tables, sequences and reproducibility files for "Phylogeny and taxonomic affinities of *Desmodesmus* (Chlorophyceae) from moss and leaf samples in the Can Gio mangrove landscape, Vietnam": 00_README_EN_R20.txt

TABLE FORMAT NOTE — 10 December 2026
Former TSV source tables are supplied as XLSX workbooks. Original TSV names in historical descriptions and command-line examples below refer to inputs restored locally by Restore_analysis_tables.py. Table_conversion_index.json maps each source table to its workbook. FILES_SHA256.json is the current archive manifest.

SUPPORTING DATA — ENGLISH R20 PRESENTATION

Reassessing Desmodesmus identifications from the Can Gio mangrove landscape using ITS2 and morphology

The scientific and source payloads are the frozen R19 data. All 754 original
payloads are retained byte-for-byte. The historical R19 manifest is retained at
Provenance/MANIFEST_SHA256_R19.tsv; the root MANIFEST_SHA256.tsv is the sole current manifest
and covers all other members of this R20 ZIP. The inherited README.txt and
PACKAGE_CONTENT_PROVENANCE.json describe the original R19 snapshot.

Primary_Seven_Types/ contains seven distinct homologous ITS2 types, their 14
storage identifiers, inputs and the isolated reproduction core. Habitat/source
labels describe provenance; the material does not provide independent site
replication or a test of habitat effects. Historical within/between-source
summaries retain the weighting sensitivity already described in the article.

Morphology_Current/ contains the primary 64 body projections from 16 fields and
four ITS2 types, with body geometry distinguished from observed arrangement.
The original 68 observations and 17 native image fields remain source archives;
four observations from CCAH033_1_22 are conditional and excluded from primary 64.

ITS2_Structure_Current/R18_recomputed/ contains the authoritative 992 summaries.
The 32 cached fold/input/alignment sources and six active ML analyses are unchanged.
No new RNA prediction, bootstrap, biological analysis or sequence edit was run
to create this English presentation wrapper. Original 68 AB1 files, 98 GenBank
source records and the dated 18-record snapshot remain intact.

Taxonomic_Reassessment_R19/ contains the PL 26 nt evidence and JBAS comparisons.
Presentation_R20/TAXON_AUTHORITIES_VERIFIED_R20.tsv records nomenclatural
authorities and verification limits; it does not change the qualified species
identifications or the labels of any sequence or culture in the frozen cores.
No biochemical experiment, result or reproduction program is included.

The standard-library cores and all their inputs/results are identical to R19,
where isolated -I -S reproduction matched 12 genetic and 7 morphology files and
passed the curated PL 26 nt check. This release rechecks ZIP/unpacked hashes;
it does not claim a new biological run. Commands are in the inherited README.txt.
Publication artwork and the editable English tables are supplied separately.

Collection repository, confirmed by the author for R20: HUFI Institute of
Applied Research and Technology Transfer, Ho Chi Minh City University of
Industry and Trade (HUIT), Ho Chi Minh City, Vietnam.
