## Supplementary data: Excel tables, sequences and reproducibility files for "Phylogeny and taxonomic affinities of *Desmodesmus* (Chlorophyceae) from moss and leaf samples in the Can Gio mangrove landscape, Vietnam": PRESENTATION_README_EN_R20.txt

TABLE FORMAT NOTE — 10 December 2026
Former TSV source tables are supplied as XLSX workbooks. Original TSV names in historical descriptions and command-line examples below refer to inputs restored locally by Restore_analysis_tables.py. Table_conversion_index.json maps each source table to its workbook. FILES_SHA256.json is the current archive manifest.

R20 ENGLISH PRESENTATION AND FROZEN SCIENTIFIC INPUTS

English captions, article wording and table labels are supplied in the separate
R20 article, supplement, artwork ZIP and 05_TABLES_EN_R20.xlsx. Original file
names, source identifiers, coordinate systems, code and scientific table bytes
inside this data package remain as frozen in R19. Historical Vietnamese labels
are provenance. English captions do not add a sample, alter a number, establish
clonality, or turn source categories into replicated habitat contrasts.

Only the current root MANIFEST_SHA256.tsv describes this wrapper. The original
R19 manifest payload is archived under Provenance/ rather than overwritten.
The new material comprises this note, 00_README_EN_R20.txt and the verified taxon
authority TSV. Copyrighted full research/journal papers and manuscripts are not
added. The nomenclatural registry status of fragilis/notatus was not verified;
their Demura 2024 authority was checked in the original descriptions.
