## Supplementary data: Excel tables, sequences and reproducibility files for "Phylogeny and taxonomic affinities of *Desmodesmus* (Chlorophyceae) from moss and leaf samples in the Can Gio mangrove landscape, Vietnam": README.txt

TABLE FORMAT NOTE — 10 December 2026
Former TSV source tables are supplied as XLSX workbooks. Original TSV names in historical descriptions and command-line examples below refer to inputs restored locally by Restore_analysis_tables.py. Table_conversion_index.json maps each source table to its workbook. FILES_SHA256.json is the current archive manifest.

DU LIEU HO TRO BAI19 — R19 / KE HOACH V2

Primary analysis: seven observed ITS2 types (14 storage identifiers are provenance),
and 64 measured body profiles from 16 image fields, representing four ITS2 types.
Habitat labels describe source provenance; no habitat effect or plasticity is tested.
Biochemical experiments/results/code are excluded from this package.

Morphology_Current/tables/ contains the primary64 results. The original68 source
observations and17native image fields remain byte-exact in Source_data/; four
profiles from CCAH033_1_22 are conditional source material, excluded from primary64.
Cell/body geometry and observed cellular arrangement are separate descriptors.

Primary_Seven_Types/ has current R18 genetics, inputs and the portable core.
ITS2_Structure_Current/R18_recomputed/ has the authoritative992 recomputed CBC rows;
the32 cached fold/input/alignment sources are unchanged. Six active ML analyses
and their1000-tree bootstrap files are inherited, not newly rerun in R19.
Taxonomic_Reassessment_R19/ has the JBAS comparison and full26nt PL proof inputs.
The published26nt signature matches CCAH0166; the curated proof helper does not
independently parse the copyrighted source PDF or original AB1. Those underlying
raw AB1 data are separately archived under Source_data/.

Portable cores (Python standard library, isolated interpreter):
python -I -S Primary_Seven_Types/reanalyse_primary7_r18.py --input-dir Primary_Seven_Types/inputs --output-dir reproduced_genetics --no-figures
python -I -S Morphology_Current/reproduce_morphology64_r19.py --input-dir Morphology_Current/reproduction_inputs --output-dir reproduced_morphology
python -I -S Taxonomic_Reassessment_R19/reproduce_PL_proof_portable_R19.py
The first two cores reproduce12 and7 scientific table/FASTA outputs respectively.
Optional plotting scripts require their plotting dependencies. Frozen provenance
may retain historical source path strings; the three portable cores use package
inputs and do not require the authors' C: or G: workspace.

Source_data/GenBank_20261112/ is a date-specific18-record public snapshot. It is
not a request to change names and does not supersede the casewise identification
levels in the manuscript. Copyrighted full papers and private reviews are absent.
03_HINH_XUAT_BAN_BAI_19_R19.zip separately holds publication TIFF/PDF/SVG figures.
MANIFEST_SHA256.tsv covers every other member. The current package is R19; old
R17/R18 archive files remain unchanged outside this new release.
