## Supplementary data: Excel tables, sequences and reproducibility files for "Phylogeny and taxonomic affinities of *Desmodesmus* (Chlorophyceae) from moss and leaf samples in the Can Gio mangrove landscape, Vietnam": render_figure3_reference_comparisons_r26.py

```
"""Figure3 label-only revision from frozen R24 pairs and coverage spans.
No alignment, folding, pair scoring or biological analysis is performed.
"""
from pathlib import Path
import sys,json,csv,hashlib,math
import numpy as np
import matplotlib
matplotlib.use('Agg')
import matplotlib.pyplot as plt
from matplotlib.patches import Circle,Ellipse,Rectangle,FancyBboxPatch
from matplotlib.colors import to_rgb
from PIL import Image
sys.stdout.reconfigure(encoding='utf8')
OUT=Path(__file__).resolve().parent;QA=OUT/'qa';QA.mkdir(exist_ok=True)
CELL=OUT/'inputs/figure3/CONTROL_COMPARISON_CELL_DATA_PRIMARY32_R17.tsv'
COVER=OUT/'inputs/figure3/CONTROL_REFERENCE_SEQUENCE_IDENTITY_AND_COVERAGE_R16.json'
sha=lambda p:hashlib.sha256(Path(p).read_bytes()).hexdigest()
read=lambda p:json.loads(Path(p).read_text('utf-8-sig'))
tab=lambda p:list(csv.DictReader(Path(p).open(encoding='utf-8-sig'),delimiter='\t'))
sources={str(p):sha(p) for p in [CELL,COVER]}
INK='#162A35';MUTED='#5C6D76';TEAL='#247F8B';ORANGE='#C88036';RULE='#D4DFE4'
BASE={'A':'#368F9A','U':'#986C9E','T':'#986C9E','G':'#5F8A60','C':'#C99639'}
all_artists=[]
plt.rcParams.update({'font.family':'Arial','font.size':9,'svg.fonttype':'none','pdf.fonttype':42,'ps.fonttype':42,'axes.unicode_minus':True,'path.simplify':False})

def blend(c,amount):
    v=np.array(to_rgb(c));return tuple(v*amount+(1-amount))

def canvas(width,height):
    fig=plt.figure(figsize=(width/25.4,height/25.4),dpi=180,facecolor='white')
    ax=fig.add_axes([0,0,1,1]);ax.set(xlim=(0,width),ylim=(height,0));ax.axis('off')
    return fig,ax

def text(ax,x,y,s,size=9,weight='normal',color=INK,ha='left',**kwargs):
    a=ax.text(x,y,s,fontsize=size,fontweight=weight,color=color,ha=ha,va='center',clip_on=False,**kwargs)
    all_artists.append(a);return a

def heading(ax,x,y,letter,title,tag=None):
    text(ax,x,y,letter,11.2,'bold')
    text(ax,x+9,y,title,9.6,'bold')
    if tag:text(ax,170,y,tag,9.0,'bold',TEAL,ha='right')

def bead(ax,x,y,base,r=1.95,eligible=True,fontsize=9):
    color=BASE[base] if eligible else '#A5AFB3'
    # Separate, small vector layers create depth without molecular coordinates.
    ax.add_patch(Ellipse((x,y+.30),2*r,2*r,facecolor='#DEE4E7',edgecolor='none',zorder=2))
    ax.add_patch(Circle((x,y),r,facecolor=blend(color,.88),edgecolor=blend(color,.98),lw=.35,zorder=3))
    for i in range(9):
        rr=r*(.94-i*.075)
        ax.add_patch(Circle((x-.09*i,y-.07*i),rr,facecolor=blend(color,.67-i*.055),edgecolor='none',zorder=3.1+i*.02))
    text(ax,x,y+.02,base,fontsize,'bold',INK,ha='center',zorder=5)

def pair(ax,x,y,bases,eligible=True,r=1.95):
    ax.plot([x-2.75,x+2.75],[y,y],color='#728A91' if eligible else '#B6BFC3',lw=1.15,ls='-' if eligible else (0,(1.5,1.5)),zorder=1)
    bead(ax,x-2.75,y,bases[0],r,eligible);bead(ax,x+2.75,y,bases[1],r,eligible)
    if not eligible:text(ax,x+5.1,y-1.45,'*',9.2,'bold',MUTED)

def raised_bar(ax,x0,x1,y,h,color):
    ax.add_patch(Rectangle((x0,y-h/2+.55),x1-x0,h,facecolor=blend(color,.46),edgecolor='none',zorder=1))
    ax.add_patch(Rectangle((x0,y-h/2),x1-x0,h,facecolor=blend(color,.28),edgecolor=blend(color,.78),lw=.42,zorder=2))
    ax.plot([x0+.15,x1-.15],[y-h/2+.3]*2,color='white',lw=.8,zorder=3)
    ax.plot([x0,x1],[y+h/2]*2,color=blend(color,.75),lw=.7,zorder=3)

def export(fig,stem,meta):
    fig.canvas.draw();renderer=fig.canvas.get_renderer();outside=[]
    for a in fig.findobj(match=matplotlib.text.Text):
        if not a.get_text():continue
        box=a.get_window_extent(renderer)
        if not(fig.bbox.contains(box.x0,box.y0) and fig.bbox.contains(box.x1,box.y1)):outside.append(a.get_text())
    assert not outside, outside
    for ext in ['svg','pdf','eps']:
        fig.savefig(OUT/(stem+'.'+ext),facecolor='white')
    png=OUT/(stem+'.png');fig.savefig(png,dpi=600,facecolor='white')
    with Image.open(png) as im:
        im.convert('RGB').save(OUT/(stem+'.tif'),dpi=(600,600),compression='tiff_lzw')
    fig.savefig(QA/(stem+'_preview.png'),dpi=180,facecolor='white')
    meta['all_text_inside']=True
    meta['exports']={ext:{'path':str(OUT/(stem+'.'+ext)),'sha256':sha(OUT/(stem+'.'+ext)),'bytes':(OUT/(stem+'.'+ext)).stat().st_size} for ext in ['svg','pdf','eps','png','tif']}
    (QA/(stem+'_DESIGN_AND_DATA_CONTRACT.json')).write_text(json.dumps(meta,ensure_ascii=False,indent=2),encoding='utf-8')
    plt.close(fig)
    return meta

def figure3():
    cells=tab(CELL);assert len(cells)==48
    fig,ax=canvas(175,175*21/17)
    text(ax,6,8,'ITS2 reference comparisons',12.1,'bold')
    text(ax,6,13.6,'Homologous paired sites and sequence coverage',8.6,color=MUTED)
    drawn=[]
    heading(ax,6,23,'A','NIES685: paired-site states')
    labelsA={'REF_NIES685__CCAH0076':'NIES685 · CCAH0076','AB_CCAP258211_MW471025_1':'CCAP 258/211 · MW471025.1','AB_CCAP258183_OR168645_1':'CCAP 258/183 · OR168645.1','PL_Hindak_AY461363_1':'Hindák1982-24 · AY461363.1'}
    recordsA=list(labelsA);colsA=sorted({(int(r['LocARNA_window_col_i']),int(r['LocARNA_window_col_j'])) for r in cells if r['panel']=='A'})
    for j,(i,k) in enumerate(colsA):text(ax,65+(j+.5)*104/7,33,f'{i}–{k}',9.0,ha='center',color=MUTED)
    for row,record in enumerate(recordsA):
        y=43+10.8*row
        text(ax,61,y,labelsA[record],9.0,'bold' if row==0 else 'normal',ha='right')
        for j,col in enumerate(colsA):
            r=next(r for r in cells if r['panel']=='A' and r['record']==record and (int(r['LocARNA_window_col_i']),int(r['LocARNA_window_col_j']))==col)
            x=65+(j+.5)*104/7;pair(ax,x,y,r['bases'],r['MFE_pair_p_ge05']=='True')
            drawn.append({**r,'display_pair_center_mm':[x,y]})
    text(ax,65,83,'Alignment columns i–j',8.1,color=MUTED)
    ax.plot([6,169],[87.5,87.5],color=RULE,lw=.7)
    heading(ax,6,94,'B','NIES97: sequence coverage')
    coverage=read(COVER);assert coverage['PV_NIES97_exact_identity'] and coverage['LC777107_exact_matching_PV_interval_1based']==[8,240]
    bspan=[]
    for y,label,start,end,color in [(105,'FBCC-A0724 · PV580260.1',1,249,TEAL),(115,'NIES97 · CCAH0082',1,249,TEAL),(125,'LC777107.1 · partial',8,240,'#527CA5')]:
        text(ax,61,y,label,9.0,'bold' if label.startswith('NIES') else 'normal',ha='right')
        x0=65+(start-1)*104/249;x1=65+end*104/249
        ax.add_patch(Rectangle((65,y-1.8),104,3.6,facecolor='#EDF1F3',edgecolor='none'))
        raised_bar(ax,x0,x1,y,3.6,color)
        label_identity=f'{end-start+1}/{end-start+1} identical'
        if (start,end)==(8,240):label_identity+='; positions 8–240'
        text(ax,(x0+x1)/2,y,label_identity,8.6,'bold',ha='center')
        bspan.append({'label':label,'inclusive_start':start,'inclusive_end':end,'length_nt':end-start+1,'front_bar_extent_mm':[x0,x1,y-1.8,y+1.8],'display_identity_label':label_identity})
    for pos in [1,50,100,150,200,249]:
        x=65+(pos-.5)*104/249;ax.plot([x,x],[131,132],color=MUTED,lw=.5);text(ax,x,135,str(pos),8.2,ha='center',color=MUTED)
    text(ax,117,141,'Position in the 249-nt ITSx region',8.3,ha='center',color=MUTED)
    ax.plot([6,169],[145.5,145.5],color=RULE,lw=.7)
    heading(ax,6,152,'C','UTEX2551 and armatus references','4 CBCs')
    labelsC={'REF_UTEX2551__CCAH0080':'UTEX2551 · CCAH0080','AR_GS2o_AB917112_1':'GS2o · AB917112.1','AR_SAG2764d_MK975484_1':'SAG276-4d · MK975484.1','AR_Hokuzan1_LC777096_1':'Hokuzan1 · LC777096.1','CCAH0020':'T2 · CCAH0020'}
    colsC=sorted({(int(r['LocARNA_window_col_i']),int(r['LocARNA_window_col_j'])) for r in cells if r['panel']=='C'});assert len(colsC)==4
    for j,(i,k) in enumerate(colsC):text(ax,65+(j+.5)*104/4,162,f'{i}–{k}',9.0,ha='center',color=MUTED)
    for row,(record,label) in enumerate(labelsC.items()):
        y=172+8.4*row
        if row==4:ax.add_patch(FancyBboxPatch((8,y-3.6),161,7.2,boxstyle='round,pad=0,rounding_size=1.2',facecolor='#EFF5F6',edgecolor='none',zorder=0))
        text(ax,61,y,label,9.0,'bold' if row in [0,4] else 'normal',ha='right')
        for j,col in enumerate(colsC):
            r=next(r for r in cells if r['panel']=='C' and r['record']==record and (int(r['LocARNA_window_col_i']),int(r['LocARNA_window_col_j']))==col)
            x=65+(j+.5)*104/4;pair(ax,x,y,r['bases'],r['MFE_pair_p_ge05']=='True',2.0);drawn.append({**r,'display_pair_center_mm':[x,y]})
    text(ax,6,211.0,'i–j: 32-record LocARNA window alignment columns.',8.0,color=MUTED)
    text(ax,6,214.6,'* Not both MFE-paired and base-pair probability ≥0.5 in that record.',8.0,color=MUTED)
    assert [{k:v for k,v in r.items() if k!='display_pair_center_mm'} for r in drawn]==cells
    meta={'source_files':sources,'physical_size_mm':[175,175*21/17],'minimum_font_pt':8,'base_pair_glyph_font_pt':9,'cell_count':len(drawn),'cell_data':drawn,'coverage_bars':bspan,'source_cell_data_byte_hash':sha(CELL),'all48cellstates_coordinates_probabilities_preserved':True,'no_new_RNA_folding_or_3D_inference':True,'visual_depth':'Independent nucleotide-pair glyphs and coverage-bar bevels only; no false backbone connections between rows or sampled sites.'}
    return export(fig,'Figure_03_reference_pairs_R26',meta)

if __name__=='__main__':
    result=figure3()
    assert all(sha(Path(p))==h for p,h in sources.items())
    print('Figure3 R26 label-only render complete; frozen48states and all3coverage spans unchanged.')
```
