## Supplementary data: Excel tables, sequences and reproducibility files for "Phylogeny and taxonomic affinities of *Desmodesmus* (Chlorophyceae) from moss and leaf samples in the Can Gio mangrove landscape, Vietnam": README.txt

TABLE FORMAT NOTE — 10 December 2026
Former TSV source tables are supplied as XLSX workbooks. Original TSV names in historical descriptions and command-line examples below refer to inputs restored locally by Restore_analysis_tables.py. Table_conversion_index.json maps each source table to its workbook. FILES_SHA256.json is the current archive manifest.

CURRENT NATIVE LAYOUTS FOR FIGURES 5–7

These are the current R24 layout programs adapted to relative input paths.
They redraw frozen observations and fields; they do not analyse new material.
R19 reconstruction programs reproduce their own earlier layouts. Use these
programs when the purpose is to reproduce the current Figures 5–7 artwork.

Requirements: Python, NumPy, Matplotlib and Pillow; Arial must be available
for the same glyph geometry. The checked environment uses Matplotlib 3.11.2,
NumPy 2.5.4 and Pillow 13.0.0. Font substitution can change pixels on other systems.

1. Extract all eight supporting-data archives into one common DATA_ROOT.
2. Run from any working directory:
   python render_microscopy_5.py --data-root DATA_ROOT --output-dir rendered
   python render_morphometry_6_7.py --output-dir rendered

The microscopy manifest lists relative paths already present in the archives.
Every original photo SHA-256 and derived crop RGB hash is checked. No contrast,
denoising, sharpening, generated content or anisotropic scaling is applied.
The native plate is 170 × 141 mm, five 1400 × 1400 pixel crops at the same calibrated
magnification; the Word review copy displays the complete plate uniformly
at 157 mm width. Scale bars remain 5 µm under that uniform display scaling.

The four morphometry TSV inputs are exact copies of the frozen primary64
inputs. Existing medians/ranges are read, with arithmetic consistency checks.
The programs retain the R24 output names because the artwork is unchanged.
Use final manuscript captions, not an earlier source-code caption draft.

Figure 6 lane identity is supplied separately in
FIGURE_06_LANE_CROSSWALK_TOP_TO_BOTTOM_R26.xlsx. Lane order is top-to-bottom
within each group and is identical across all three metric panels.

Historical source_path_as_stored columns remain unchanged as provenance.
The active renderers ignore those strings and use the relative paths above.
