## Supplementary data: Excel tables, sequences and reproducibility files for "Phylogeny and taxonomic affinities of *Desmodesmus* (Chlorophyceae) from moss and leaf samples in the Can Gio mangrove landscape, Vietnam": render_microscopy_5.py

```
"""Equal-magnification microscopy plate from unchanged native source pixels."""
from pathlib import Path
import json,hashlib,sys
sys.stdout.reconfigure(encoding='utf8')
R=Path(__file__).resolve().parent
import argparse
_parser=argparse.ArgumentParser()
_parser.add_argument('--data-root',type=Path,required=True)
_parser.add_argument('--output-dir',type=Path,default=R/'rendered')
_args=_parser.parse_args()
DATA_ROOT=_args.data_root.resolve()
import matplotlib
matplotlib.use('Agg')
import matplotlib.pyplot as plt
from matplotlib.patches import Rectangle,FancyBboxPatch
from PIL import Image

sha=lambda p:hashlib.sha256(Path(p).read_bytes()).hexdigest()
rows=json.loads((R/'inputs/microscopy_panels.json').read_text(encoding='utf8'))
OUT=_args.output_dir.resolve();QA=OUT/'qa';OUT.mkdir(parents=True,exist_ok=True);QA.mkdir(exist_ok=True)
plt.rcParams.update({'font.family':'Arial','font.size':9,'pdf.fonttype':42,'ps.fonttype':42,'svg.fonttype':'none'})
W,H=170,141
fig=plt.figure(figsize=(W/25.4,H/25.4),dpi=160,facecolor='white')
canvas=fig.add_axes([0,0,1,1]);canvas.set(xlim=(0,W),ylim=(H,0));canvas.axis('off')
positions={'A':(.7,8),'B':(59,8),'C':(117.3,8),'D':(29.85,80),'E':(88.15,80)}
colours={'T4':'#B07AA1','T5':'#B07AA1','T6':'#76B7B2','T7':'#59A14F'}
side=52.;reports=[];texts=[]
for row in rows:
    letter=row['panel'];left,top=positions[letter]
    source=DATA_ROOT/row['source_relative_path'];assert sha(source)==row['source_sha256']
    raw=Image.open(source).convert('RGB');crop=raw.crop(tuple(row['crop']))
    assert crop.size==(1400,1400)
    assert hashlib.sha256(crop.tobytes()).hexdigest()==row['crop_rgb_pixel_sha256']
    # Each axis has exactly the same crop size and physical dimensions.
    ax=fig.add_axes([left/W,(H-top-side)/H,side/W,side/H])
    ax.imshow(crop,interpolation='none',resample=False)
    ax.set_axis_off()
    canvas.add_patch(Rectangle((left,top),side,side,fill=False,edgecolor='#CED3D8',lw=.55,zorder=6))
    texts.append(canvas.text(left,top-4.0,letter,fontsize=11,fontweight='bold',ha='left',va='center'))
    texts.append(canvas.text(left+6.1,top-4.0,row['representative'],fontsize=9.2,fontweight='bold',ha='left',va='center'))
    tag=row['type'] if letter not in ('D','E') else ('T7-N' if letter=='D' else 'T7-R')
    texts.append(canvas.text(left+side,top-4,tag,fontsize=9,ha='right',va='center'))
    canvas.plot([left,left+side],[top-1.1,top-1.1],color=colours[row['type']],lw=1.7,solid_capstyle='butt')
    # The calibration bar is outside the photograph; no image pixels are painted over.
    bar_px=5/row['um_per_px'];bar_mm=side*bar_px/crop.width
    sy=top+side+3.5
    canvas.plot([left,left+bar_mm],[sy,sy],color='#111111',lw=1.7,solid_capstyle='butt')
    texts.append(canvas.text(left+bar_mm+2,sy,'5 µm',fontsize=9,ha='left',va='center'))
    reports.append({'panel':letter,'type':row['type'],'representative':row['representative'],
                    'source_path':str(source),'source_sha256':sha(source),'source_image_id':row['source_image_id_as_stored'],
                    'crop_xyxy':row['crop'],'native_crop_path':'Derived in memory from the relative source path',
                    'native_crop_sha256':row['native_crop_sha256'],
                    'crop_rgb_pixel_sha256':hashlib.sha256(crop.tobytes()).hexdigest(),
                    'native_crop_pixels':[1400,1400],'image_box_mm':[left,top,side,side],
                    'source_um_per_px':row['um_per_px'],'source_crop_pixel_density_ppi':1400/(side/25.4),
                    'scale_bar_um':5,'scale_bar_native_pixels':bar_px,'scale_bar_length_mm':bar_mm,
                    'same_magnification_across_all_panels':True,'raw_crop_pixels_changed':False,
                    'intensity_sharpening_denoising_or_AI_processing':False})
fig.canvas.draw();renderer=fig.canvas.get_renderer()
assert all(fig.bbox.contains(t.get_window_extent(renderer).x0,t.get_window_extent(renderer).y0) and fig.bbox.contains(t.get_window_extent(renderer).x1,t.get_window_extent(renderer).y1) for t in texts)
stem=OUT/'Figure_05_microscopy_R24'
for ext in ('svg','pdf','eps'):fig.savefig(stem.with_suffix('.'+ext),facecolor='white')
fig.savefig(stem.with_suffix('.png'),dpi=600,facecolor='white')
fig.savefig(QA/'Figure_05_preview_R24.png',dpi=180,facecolor='white')
with Image.open(stem.with_suffix('.png')) as im:im.convert('RGB').save(stem.with_suffix('.tif'),compression='tiff_lzw',dpi=(600,600))
plt.close(fig)
report={'status':'PASS_NATIVE_SOURCE_GEOMETRY_AND_CALIBRATION_PENDING_INDEPENDENT_VISUAL_REVIEW',
        'physical_size_mm':[W,H],'native_font_pt_min':9,'dpi':600,
        'code_sha256':sha(Path(__file__)),'panels':reports,
        'all_source_crops_square_and_equal_physical_scale':True,'photo_content_is_observed_not_illustrated':True,
        'captions_need_updated_crop_note':True,
        'files':{ext:{'path':str(stem.with_suffix('.'+ext)),'sha256':sha(stem.with_suffix('.'+ext))} for ext in ('png','tif','svg','pdf','eps')}}
(QA/'FIGURE_05_SOURCE_AND_CALIBRATION_R24.json').write_text(json.dumps(report,ensure_ascii=False,indent=2),encoding='utf8')
```
