## Supplementary data: Excel tables, sequences and reproducibility files for "Phylogeny and taxonomic affinities of *Desmodesmus* (Chlorophyceae) from moss and leaf samples in the Can Gio mangrove landscape, Vietnam": render_morphometry_6_7.py

```
"""Publication redraw of the frozen primary-64 morphology data.

No biological analysis is added.  Body values, field medians and observed
minima/maxima are read from the sealed R19 tables; point displacement is only
along the categorical field axis and never changes a measured coordinate.
"""
from pathlib import Path
from collections import Counter
import csv
import hashlib
import json
import math
import statistics
import sys

ROOT = Path(__file__).resolve().parent
import matplotlib
matplotlib.use('Agg')
import matplotlib.pyplot as plt
from matplotlib.lines import Line2D
from matplotlib.ticker import FuncFormatter
from PIL import Image

sys.stdout.reconfigure(encoding='utf-8')
import argparse
_parser=argparse.ArgumentParser()
_parser.add_argument('--output-dir',type=Path,default=ROOT/'rendered')
_args=_parser.parse_args()
SOURCE=ROOT/'inputs/morphometry'
ART=_args.output_dir.resolve();QA=ART/'qa'
ART.mkdir(parents=True,exist_ok=True);QA.mkdir(exist_ok=True)
W = 170.0
HEIGHTS = {6: 140.0, 7: 155.0}
METRICS = ('length_um', 'width_um', 'aspect_ratio')
METRIC_HEADERS = ('Length', 'Width', 'Length / width')
UNITS = ('µm', 'µm', 'ratio')
PRIMARY_CLASSES = ('T4_ROW', 'T5_ROW', 'T6_ROW', 'T7_NO_FOUR_ROW', 'T7_ROW')
CLASS_LABELS = ('T4', 'T5', 'T6', 'T7-N', 'T7-R')
LEAF_CODES = ('CCAH0177', 'CCAH0178', 'CCAH0179', 'CCAH0181')
ARRANGEMENTS = ('NO_FOUR_CELL_ROW_OBSERVED', 'ROW_COENOBIA_VISIBLE')
PALETTE = {'T4': '#8E557E', 'T5': '#8E557E', 'T6': '#2F807A', 'T7': '#3B8032'}
CLADES = {'PL': '#B07AA1', 'OF1': '#76B7B2', 'K': '#59A14F'}
INK = '#192C39'
POINT_AREA = 12.0
MEDIAN_AREA = 38.0
plt.rcParams.update({'font.family': 'Arial', 'font.size': 9.5,
                     'axes.labelsize': 9.5, 'xtick.labelsize': 9.0,
                     'ytick.labelsize': 9.0, 'pdf.fonttype': 42,
                     'ps.fonttype': 42, 'svg.fonttype': 'none',
                     'axes.unicode_minus': False})

def read(name):
    with (SOURCE / name).open(encoding='utf-8-sig', newline='') as handle:
        return list(csv.DictReader(handle, delimiter='\t'))

def sha(path):
    return hashlib.sha256(path.read_bytes()).hexdigest()

FILES = ('PRIMARY64_PROFILE_SOURCE_AND_ARRANGEMENT_R19.tsv',
         'FIELD16_MORPHOMETRY_ARRANGEMENT_R19.tsv',
         'LEAF_T7_PAIRED_FIELDS_PRIMARY64_R19.tsv',
         'TYPE_BY_OBSERVED_ARRANGEMENT_PRIMARY64_R19.tsv')
source_hashes = {str(SOURCE / name): sha(SOURCE / name) for name in FILES}
OBS = read(FILES[0])
FIELDS = read(FILES[1])
PAIRS = read(FILES[2])
assert len(OBS) == 64 and len(FIELDS) == 16 and len(PAIRS) == 4
assert not any('033_1_22' in row['image_id_as_stored'] for row in OBS)
assert Counter(row['type_arrangement_class'] for row in OBS) == dict(zip(PRIMARY_CLASSES, (12, 20, 4, 12, 16)))
assert Counter(row['type_arrangement_class'] for row in FIELDS) == dict(zip(PRIMARY_CLASSES, (3, 4, 1, 4, 4)))
field_lookup = {(row['culture_code'], row['image_id_as_stored']): row for row in FIELDS}
for key, field in field_lookup.items():
    bodies = [r for r in OBS if (r['culture_code'], r['image_id_as_stored']) == key]
    assert len(bodies) == int(field['profiles'])
    for metric in METRICS:
        values = [float(r[metric + '_recomputed']) for r in bodies]
        assert abs(statistics.median(values) - float(field[metric + '_median'])) < 1e-12
        assert min(values) == float(field[metric + '_min'])
        assert max(values) == float(field[metric + '_max'])
assert len({r['full_ITSx_ITS2_sha256'] for r in PAIRS}) == 1
assert all(int(r['full_ITSx_ITS2_length']) == 246 for r in PAIRS)
assert next(float(r['aspect_ratio_row_minus_no_four_row_median']) for r in PAIRS
            if r['culture_code'] == 'CCAH0181') < 0
assert all(float(r['aspect_ratio_row_minus_no_four_row_median']) > 0 for r in PAIRS
           if r['culture_code'] != 'CCAH0181')

data_marks, median_marks, range_marks, pair_lines = [], [], [], []
panel_geometry, output_info = [], []

def blend(colour, fraction):
    from matplotlib.colors import to_rgb
    rgb = to_rgb(colour)
    return tuple(1 - fraction * (1 - x) for x in rgb)

def new_canvas(number):
    height = HEIGHTS[number]
    fig = plt.figure(figsize=(W / 25.4, height / 25.4), dpi=160)
    axes = []
    for i in range(3):
        left = 40 + i * 43.5
        ax = fig.add_axes([left / W, 35 / height, 36.5 / W, (height - 50) / height])
        axes.append(ax)
        ax.set_axisbelow(True)
        ax.grid(axis='x', color='#E3E9ED', lw=.55)
        for edge in ('top', 'right', 'left'):
            ax.spines[edge].set_visible(False)
        ax.spines['bottom'].set_color('#566A78')
        ax.spines['bottom'].set_linewidth(.75)
        ax.tick_params(axis='x', length=3.0, width=.75, color='#566A78', pad=3)
        ax.tick_params(axis='y', length=0, labelleft=False)
        ax.xaxis.set_major_formatter(FuncFormatter(lambda x, _: f'{x:g}'))
        ax.set_xlabel(UNITS[i], labelpad=4, color=INK)
        fig.text((left - 2) / W, 1 - 7.2 / height, chr(65 + i),
                 fontsize=11, fontweight='bold', color=INK, va='center')
        fig.text((left + 4.7) / W, 1 - 7.2 / height, METRIC_HEADERS[i],
                 fontsize=9.5, fontweight='bold', color=INK, va='center')
        rule = Line2D([(left - 2) / W, (left + 36.5) / W],
                      [1 - 12.5 / height] * 2, transform=fig.transFigure,
                      color='#C8D6DF', lw=.8)
        fig.add_artist(rule)
    return fig, axes

def row_label(fig, ax, y, main, detail, *, arrangement_labels=False):
    yf = fig.transFigure.inverted().transform(ax.transData.transform((0, y)))[1]
    height = fig.get_figheight() * 25.4
    fig.text(3 / W, yf + 2.3 / height, main, fontsize=9.8,
             fontweight='bold', color=INK, va='center')
    fig.text(3 / W, yf - 2.2 / height, detail, fontsize=9.0,
             color='#526675', va='center')
    if arrangement_labels:
        for arr, dy in (('N', .18), ('R', -.18)):
            yn = fig.transFigure.inverted().transform(ax.transData.transform((0, y + dy)))[1]
            fig.text(35 / W, yn, arr, fontsize=9.0, fontweight='bold',
                     color=PALETTE['T7'], ha='right', va='center')

def swarm_offsets(rows, metric, ax):
    """Resolve exact/near ties along the categorical axis only, in millimetres."""
    x_mm_per_unit = ax.get_position().width * W / (ax.get_xlim()[1] - ax.get_xlim()[0])
    candidates = (0.0, -1.12, 1.12, -.56, .56, -1.48, 1.48)
    placed, answer = [], {}
    for row in sorted(rows, key=lambda r: (float(r[metric + '_recomputed']), r['profile_id_as_stored'])):
        value = float(row[metric + '_recomputed'])
        for offset in candidates:
            if all(math.hypot((value - v) * x_mm_per_unit, offset - off) >= 1.08
                   for v, off in placed):
                break
        else:
            # Rare dense ties retain the bounded field lane; their true values
            # remain exact.  This is only a deterministic categorical displacement.
            offset = candidates[len(placed) % len(candidates)]
        placed.append((value, offset))
        answer[row['profile_id_as_stored']] = offset
    return answer

def draw_field(fig, ax, figure, metric, field, rows, y, colour, arrangement=None):
    ymin, ymax = ax.get_ylim()
    y_mm_per_unit = ax.get_position().height * fig.get_figheight() * 25.4 / (ymax - ymin)
    low, high = float(field[metric + '_min']), float(field[metric + '_max'])
    artist, = ax.plot([low, high], [y, y], color=blend(colour, .42), lw=.8, zorder=2)
    artist.set_gid(f'f{figure}_range_{metric}_{len(range_marks)}')
    range_marks.append({'figure': figure, 'metric': metric, 'culture_code': field['culture_code'],
                        'field': field['image_id_as_stored'], 'minimum': low, 'maximum': high,
                        'category_y': y})
    offsets = swarm_offsets(rows, metric, ax)
    for row in rows:
        x = float(row[metric + '_recomputed'])
        assert ax.get_xlim()[0] < x < ax.get_xlim()[1]
        yy = y + offsets[row['profile_id_as_stored']] / y_mm_per_unit
        if arrangement == 'N':
            style = {'marker': 'o', 'facecolors': 'white', 'edgecolors': colour, 'linewidths': .8}
        elif arrangement == 'R':
            style = {'marker': 's', 'facecolors': colour, 'edgecolors': 'white', 'linewidths': .35}
        else:
            style = {'marker': 'o', 'facecolors': colour, 'edgecolors': 'white', 'linewidths': .35}
        dot = ax.scatter([x], [yy], s=POINT_AREA, zorder=4, **style)
        gid = f'f{figure}_body_{metric}_{len(data_marks)}'
        dot.set_gid(gid)
        data_marks.append({'figure': figure, 'metric': metric, 'culture_code': row['culture_code'],
                           'field': row['image_id_as_stored'], 'body_id': row['profile_id_as_stored'],
                           'source_sha256': row['source_sha256'], 'source_value_text': row[metric + '_recomputed'],
                           'measured_x': x, 'category_y': yy, 'field_lane_y': y,
                           'categorical_offset_mm': offsets[row['profile_id_as_stored']], 'svg_gid': gid})
    median = float(field[metric + '_median'])
    diamond = ax.scatter([median], [y], marker='D', s=MEDIAN_AREA,
                         facecolors='none', edgecolors='#152530', linewidths=1.0, zorder=6)
    gid = f'f{figure}_median_{metric}_{len(median_marks)}'
    diamond.set_gid(gid)
    median_marks.append({'figure': figure, 'metric': metric, 'culture_code': field['culture_code'],
                         'field': field['image_id_as_stored'], 'median_source_text': field[metric + '_median'],
                         'measured_x': median, 'category_y': y, 'svg_gid': gid})
    return median

def export(fig, number):
    stem = ART / f'Figure_0{number}_morphometry_R24'
    fig.canvas.draw()
    renderer = fig.canvas.get_renderer()
    outside = []
    for text in fig.findobj(matplotlib.text.Text):
        if not text.get_visible() or not text.get_text():
            continue
        box = text.get_window_extent(renderer)
        if not fig.bbox.contains(box.x0, box.y0) or not fig.bbox.contains(box.x1, box.y1):
            outside.append(text.get_text())
    assert not outside, outside
    for extension in ('pdf', 'svg', 'eps'):
        fig.savefig(stem.with_suffix('.' + extension), facecolor='white')
    fig.savefig(stem.with_suffix('.png'), dpi=600, facecolor='white')
    fig.savefig(ART / f'Figure_0{number}_morphometry_R24_1200dpi.png', dpi=1200, facecolor='white')
    fig.savefig(QA / f'Figure_0{number}_preview_R24.png', dpi=180, facecolor='white')
    with Image.open(ART / f'Figure_0{number}_morphometry_R24_1200dpi.png') as im:
        im.convert('RGB').save(stem.with_suffix('.tif'), compression='tiff_lzw', dpi=(1200, 1200))
    paths = [stem.with_suffix('.' + ext) for ext in ('png', 'tif', 'pdf', 'svg', 'eps')]
    paths.append(ART / f'Figure_0{number}_morphometry_R24_1200dpi.png')
    output_info.append({'figure': number, 'physical_size_mm': [W, HEIGHTS[number]],
                        'minimum_font_pt': 9.0, 'all_text_inside_canvas': True,
                        'files': [{'path': str(p), 'sha256': sha(p), 'bytes': p.stat().st_size} for p in paths]})
    plt.close(fig)

def primary():
    fig, axes = new_canvas(6)
    limits = ((3.5, 11.1), (1.25, 7.5), (.85, 3.9))
    ticks = ((4, 6, 8, 10), (2, 4, 6), (1, 2, 3))
    for i, (ax, metric) in enumerate(zip(axes, METRICS)):
        ax.set(xlim=limits[i], ylim=(-.6, 4.6), xticks=ticks[i])
        for gi, (cls, label) in enumerate(zip(PRIMARY_CLASSES, CLASS_LABELS)):
            y = 4 - gi
            rr = [r for r in OBS if r['type_arrangement_class'] == cls]
            fields = sorted([r for r in FIELDS if r['type_arrangement_class'] == cls],
                            key=lambda r: (r['culture_code'], r['image_id_as_stored']))
            colour = PALETTE[rr[0]['ITS2_analytical_type']]
            ax.axhspan(y - .46, y + .46, color=blend(colour, .045), zorder=0)
            for fi, field in enumerate(fields):
                offset = (-.3 + .6 * fi / (len(fields) - 1)) if len(fields) > 1 else 0
                bodies = [r for r in rr if (r['culture_code'], r['image_id_as_stored']) ==
                          (field['culture_code'], field['image_id_as_stored'])]
                draw_field(fig, ax, 6, metric, field, bodies, y + offset, colour)
            if i == 0:
                field_word = 'field' if len(fields) == 1 else 'fields'
                row_label(fig, ax, y, label, f'{len(rr)} bodies / {len(fields)} {field_word}')
        panel_geometry.append({'figure': 6, 'metric': metric, 'xlim': list(limits[i]),
                               'ylim': [-.6, 4.6], 'axes_fraction': list(ax.get_position().bounds)})
    handles = [Line2D([], [], marker='o', ms=3.8, lw=0, markerfacecolor='#536C78', markeredgecolor='white', label='Body projection'),
               Line2D([], [], marker='D', ms=4.5, lw=0, markerfacecolor='none', markeredgecolor='#152530', label='Field median'),
               Line2D([], [], color='#9CAFB9', lw=1, label='Observed field range')]
    fig.legend(handles=handles, loc='center', bbox_to_anchor=(.5, 18 / HEIGHTS[6]),
               ncol=3, frameon=False, fontsize=9.0, handlelength=1.2,
               columnspacing=1.15, handletextpad=.45)
    fig.text(.5, 8 / HEIGHTS[6], 'Each fine lane = one field.  N: no clear four-cell row; R: four-cell row.',
             ha='center', va='center', fontsize=9.0, color='#425966')
    export(fig, 6)

def paired():
    fig, axes = new_canvas(7)
    leaf = [r for r in OBS if r['ITS2_analytical_type'] == 'T7']
    assert len(leaf) == 28
    limits = ((3.75, 7.75), (2.75, 7.4), (.9, 2.3))
    ticks = ((4, 5, 6, 7), (3, 4, 5, 6, 7), (1, 1.5, 2))
    for i, (ax, metric) in enumerate(zip(axes, METRICS)):
        ax.set(xlim=limits[i], ylim=(-.6, 3.6), xticks=ticks[i])
        for ci, code in enumerate(LEAF_CODES):
            y = 3 - ci
            ax.axhspan(y - .46, y + .46, color=blend(CLADES['K'], .045), zorder=0)
            medians = []
            counts = []
            for ai, (arr, symbol) in enumerate(zip(ARRANGEMENTS, ('N', 'R'))):
                bodies = [r for r in leaf if r['culture_code'] == code and r['arrangement_class_observed'] == arr]
                field = next(r for r in FIELDS if r['culture_code'] == code and r['arrangement_class_observed'] == arr)
                yy = y + (.18 if symbol == 'N' else -.18)
                medians.append(draw_field(fig, ax, 7, metric, field, bodies, yy, PALETTE['T7'], symbol))
                counts.append(len(bodies))
            connector, = ax.plot(medians, [y + .18, y - .18], color='#5D7785', lw=.95, zorder=3)
            gid = f'f7_pair_{metric}_{code}'
            connector.set_gid(gid)
            pair_lines.append({'figure': 7, 'metric': metric, 'culture_code': code,
                               'N_median': medians[0], 'R_median': medians[1],
                               'category_y_N': y + .18, 'category_y_R': y - .18, 'svg_gid': gid})
            source_pair = next(r for r in PAIRS if r['culture_code'] == code)
            assert medians == [float(source_pair[metric + '_no_four_row_field_median']),
                               float(source_pair[metric + '_row_field_median'])]
            if i == 0:
                row_label(fig, ax, y, code, f'N={counts[0]} / R={counts[1]} bodies', arrangement_labels=True)
        panel_geometry.append({'figure': 7, 'metric': metric, 'xlim': list(limits[i]),
                               'ylim': [-.6, 3.6], 'axes_fraction': list(ax.get_position().bounds)})
    handles = [Line2D([], [], marker='o', ms=4, lw=0, markerfacecolor='white', markeredgecolor=PALETTE['T7'], label='N bodies'),
               Line2D([], [], marker='s', ms=4, lw=0, markerfacecolor=PALETTE['T7'], markeredgecolor='white', label='R bodies'),
               Line2D([], [], marker='D', ms=4.5, lw=0, markerfacecolor='none', markeredgecolor='#152530', label='Field median'),
               Line2D([], [], color='#9CAFB9', lw=1, label='Observed field range')]
    fig.legend(handles=handles, loc='center', bbox_to_anchor=(.5, 18 / HEIGHTS[7]),
               ncol=4, frameon=False, fontsize=9.0, handlelength=1.2,
               columnspacing=1.1, handletextpad=.45)
    fig.text(.5, 8 / HEIGHTS[7], 'N: no clear four-cell row.  R: four-cell row.  Lines link the two field medians.',
             ha='center', va='center', fontsize=9.0, color='#425966')
    export(fig, 7)

if __name__ == '__main__':
    primary()
    paired()
    assert all(sha(Path(path)) == digest for path, digest in source_hashes.items())
    assert Counter((r['figure'], r['metric']) for r in data_marks) == {
        (figure, metric): count for figure, count in ((6, 64), (7, 28)) for metric in METRICS}
    assert Counter((r['figure'], r['metric']) for r in median_marks) == {
        (figure, metric): count for figure, count in ((6, 16), (7, 8)) for metric in METRICS}
    report = {'status': 'PASS_FROZEN_DATA_RENDER_AND_SOURCE_CONCORDANCE',
              'source_files': source_hashes, 'renderer_path': str(Path(__file__)),
              'renderer_sha256': sha(Path(__file__)), 'source_observations': 64,
              'source_fields': 16, 'T7_observations': 28, 'T7_fields': 8,
              'excluded_unverified_CCAH0033_field_not_used': True,
              'CCAH0181_length_and_ratio_opposite_direction_preserved': True,
              'all_measured_coordinates_unmodified': True,
              'field_medians_and_ranges_read_from_frozen_tables': True,
              'no_new_statistics_or_inference': True,
              'palette': PALETTE, 'reference_clade_palette': CLADES,
              'categorical_point_displacement_only': True,
              'minimum_native_font_pt': 9.0, 'outputs': output_info,
              'panels': panel_geometry, 'body_marks': data_marks,
              'field_median_marks': median_marks, 'field_range_marks': range_marks,
              'paired_field_connectors': pair_lines}
    path = QA / 'FIGURES_06_07_DATA_AND_RENDER_CONCORDANCE_R24.json'
    path.write_text(json.dumps(report, ensure_ascii=False, indent=2) + '\n', encoding='utf8')
    print(json.dumps({k: report[k] for k in ('status', 'source_observations', 'source_fields',
                                           'T7_observations', 'T7_fields', 'minimum_native_font_pt')}))
```
