## Supplementary data: Excel tables, sequences and reproducibility files for "Phylogeny and taxonomic affinities of *Desmodesmus* (Chlorophyceae) from moss and leaf samples in the Can Gio mangrove landscape, Vietnam": README.txt

R26 provenance clarification

Read HISTORICAL_SOURCE_VS_ACTIVE_MATRIX_CLARIFICATION_R26.json before interpreting the source hashes in the historical R17 provenance JSON. historical_pre_dedup_inputs contains the exact five distinct source files whose hashes were recorded before reduction; current active matrices remain in Phylogeny_Current/Matrices in Supplementary material 2. Six matrix-stage records distinguish historical source from active matrix, including the two plastid subsets derived from one source. All 205 retained nuclear matrix rows are checked directly against their historical sources and the recorded per-sequence hashes. Original source metadata are documentary history and are not rewritten. No tree, alignment, sequence or biological analysis was rerun.
