## Supplementary data: Excel tables, sequences and reproducibility files for "Phylogeny and taxonomic affinities of *Desmodesmus* (Chlorophyceae) from moss and leaf samples in the Can Gio mangrove landscape, Vietnam": verify_provenance_overlay.py

```
"""Verify historical source hashes separately from active matrix hashes.

Usage: python verify_provenance_overlay.py --package-root PATH
PATH is the common directory into which Supplementary materials 2-9 were extracted.
No source file is changed; no biological analysis is run.
"""
import argparse
import hashlib
import json
import os
from pathlib import Path


def read_bytes(path):
    path = Path(path).resolve()
    if os.name == 'nt' and not str(path).startswith('\\\\?\\'):
        path = Path('\\\\?\\' + str(path))
    return path.read_bytes()


def sha(data):
    return hashlib.sha256(data).hexdigest()


def fasta(data):
    records = {}
    key = None
    for line in data.decode('utf-8-sig').splitlines():
        if line.startswith('>'):
            key = line[1:].split()[0]
            records[key] = ''
        elif line.strip():
            records[key] += line.strip()
    return records


parser = argparse.ArgumentParser(description=__doc__)
parser.add_argument('--package-root', type=Path, required=True)
args = parser.parse_args()
here = Path(__file__).resolve().parent
ledger = json.loads(read_bytes(here / 'HISTORICAL_SOURCE_VS_ACTIVE_MATRIX_CLARIFICATION_R26.json'))
sources = {}
current = {}
for row in ledger['records']:
    historical = read_bytes(here / row['historical_source_supplied_relative_path'])
    active = read_bytes(args.package_root / row['current_active_matrix_path'])
    assert sha(historical) == row['historical_source_sha256'], row['job']
    assert sha(active) == row['current_active_matrix_sha256'], row['job']
    sources[row['historical_source_sha256']] = fasta(historical)
    current[row['historical_source_sha256']] = fasta(active)
for row in ledger['retained_row_proof']:
    historical_sequence = sources[row['source_sha256']][row['source_id_as_recorded']]
    active_sequence = current[row['source_sha256']][row['canonical_or_reference_analysis_id']]
    assert historical_sequence == active_sequence
    assert sha(active_sequence.encode()) == row['sequence_hash']
print(json.dumps({'status': 'PASS', 'matrix_stage_hash_pairs': len(ledger['records']),
                  'unchanged_nuclear_rows': len(ledger['retained_row_proof']),
                  'files_mutated': False, 'biological_analysis_rerun': False}))
```
