## Supplementary data: Excel tables, sequences and reproducibility files for "Phylogeny and taxonomic affinities of *Desmodesmus* (Chlorophyceae) from moss and leaf samples in the Can Gio mangrove landscape, Vietnam": README.txt

TABLE FORMAT NOTE — 10 December 2026
Former TSV source tables are supplied as XLSX workbooks. Original TSV names in historical descriptions and command-line examples below refer to inputs restored locally by Restore_analysis_tables.py. Table_conversion_index.json maps each source table to its workbook. FILES_SHA256.json is the current archive manifest.

Cached ITS2 structure replay — R26

This folder is self-contained. It needs Python 3.9 or later and the Python standard library only. It does not need ViennaRNA, LocARNA, Biopython, an internet connection, or any older workspace directory.

From this folder run:
  python replay_structure32_cached.py

From any other folder, give the path to the script. Inputs and outputs default to the inputs/ and output/ directories next to the script. Optional arguments:
  python replay_structure32_cached.py --input-dir PATH --output-dir PATH

The replay reads the unchanged cached predictions at 25 and 37 degrees C, fixed LocARNA coordinate alignments, and the source-specific per-base quality tables. It recomputes the scoring decisions and summaries. It does not predict new folds, realign sequences, edit bases, or pool quality across culture aliases.

Expected results:
  32 records; 496 pairs per context; 992 pair-context summaries;
  67,975 shared-pair rows checked against the historical source tables;
  7,794 eligible changed-pair rows;
  61 armatus-boundary comparisons; 0 changed CBC totals and 18 changed hemi-CBC totals.

Output filenames retain R18 identifiers to permit direct byte comparison with the frozen tables in Supplementary material 2:
  PRIMARY32_RECOMPUTED_BOTH_MODES_CBC_SUMMARY_R18.tsv
  PRIMARY32_RECOMPUTED_ELIGIBLE_CHANGED_PAIRS_R18.tsv
  PRIMARY32_RECOMPUTED_ARMATUS_BOUNDARY_SENSITIVITY_R18.tsv
  STRUCTURE32_PORTABLE_REPLAY_QA_R26.json

All three output TSV files reproduce the current R25 package byte-for-byte. Input hashes and original paths, recorded as provenance only, are in INPUT_ORIGIN_LEDGER_R26.json. Source paths embedded inside historical cache metadata are documentary strings and are never opened by this scorer. Only the explicitly supplied local input files are read.

The original scorer used a LOCKED_WINDOW_FOLDS_R16 metadata file outside the release package. This portable version reads the equivalent original source-role and quality-unit fields already embedded in the frozen 32-record cache. SCORER_DERIVATION_R26.json records this bounded adaptation; the scoring rules and numeric algorithms are unchanged.

The alternative 241-nt cached predictions were recovered from the original R16 analysis, not generated anew for this revision:
  B19_DESMODESMUS_DIVERSITY_R16_20261111/ITS2_structure/ALT_R15_241NT_ARMATUS_BOUNDARY_FOLDS_R16.json
Their SHA-256 is recorded in INPUT_ORIGIN_LEDGER_R26.json. These cached alternative predictions are projected onto the unchanged current 239-nt common span, exactly as in the original sensitivity comparison. The full-context and 25/37-degree checks remain part of the replay.

Display culture codes in the manuscript have four digits, for example CCAH0030. Original source-unit keys, raw image names, deposited strain strings and external stock identifiers remain as stored in the immutable evidence. They must not be globally renamed.

Scope: cached prediction/scoring reproducibility only. Raw trace evidence, prediction provenance, model settings and the other portable cores remain in the original Supplementary materials. Historical source code is documentary provenance and should not be confused with the runnable entry points supplied here.
