## Supplementary data: Excel tables, sequences and reproducibility files for "Phylogeny and taxonomic affinities of *Desmodesmus* (Chlorophyceae) from moss and leaf samples in the Can Gio mangrove landscape, Vietnam": README.md

# Portable PEE tree-background export

This program reproduces the publication-format background processing for Figures 1 and 2. The two PDFs under `source/native/` are the copied pre-conversion native figures. They contain the existing vector branches, labels, support values and decorative raster gradients. No raw chromatogram or biological input is needed for this formatting step.

## Dependencies

Use Python 3.11 or later (NumPy 2.3.5 requires Python >=3.11). The exact versions tested here are pinned in `requirements.txt`: pypdf 6.21.4, Pillow 13.0.0 and NumPy 2.3.5. Install with:

```text
python -m pip install -r requirements.txt
```

PDFium is optional and used only for rendering/comparison. To repeat that QA, install `requirements-validation.txt` instead.

## Reproduce the two exports

Run from this directory. Output files and receipts must not already exist.

```text
python vectorise_tree_backgrounds.py --input source/native/Figure_01.pdf --output rebuilt/Figure_01.pdf --receipt rebuilt/Figure_01_receipt.json
python vectorise_tree_backgrounds.py --input source/native/Figure_02.pdf --output rebuilt/Figure_02.pdf --receipt rebuilt/Figure_02_receipt.json
```

An optional `--compare-pdf path/to/accepted/Figure_01.pdf` compares with the corresponding accepted publication PDF. It requires matching page content streams, extracted text, page/crop geometry, and a maximum RGB-channel difference of at most 1/255 at a rendered width of 1800 pixels. `--preview path/to/output.png` saves a QA rendering. Neither option changes the conversion.

## Algorithm and limits

The replacement algorithm is retained from `vectorise_tree_backgrounds_candidate_r31.py`, including the `sha`, `arr` and `render` helper names. Each raster background must have identical rows, no soft mask and an endpoint-linear RGB deviation below 2/255. Its resource is replaced by a Form XObject containing PDF type-2 axial shading with a type-2 interpolation function. Replaced raster streams are removed as unreferenced objects. The page content stream, extracted text and page/crop boxes must remain exact; no Image XObjects or orphan Image dictionaries may remain. The program refuses to overwrite an existing output.

This exporter is limited to the supplied single-page figures. It is not a general photograph/vector converter. It does not infer trees, align sequences, alter topology, branch lengths, support, labels or positions, improve label font sizes, or change scientific interpretation. PDF byte hashes can differ with serialization or library versions; compare the content/text/geometry and render criteria rather than requiring whole-file byte identity.

`EXPECTED_EXPORTS.json` identifies input hashes, accepted output hashes and the unchanged page-content hashes. `validation/` contains the two tested outputs, render previews and JSON receipts from the recorded environment. The bundle manifest records every payload. This extension is intended to be appended under `R31_PEE/` in a new supplementary-code archive; it does not replace any of the 50 prior members or the eight original supporting archives.
