## Supplementary data: Excel tables, sequences and reproducibility files for "Phylogeny and taxonomic affinities of *Desmodesmus* (Chlorophyceae) from moss and leaf samples in the Can Gio mangrove landscape, Vietnam": vectorise_tree_backgrounds.py

```
"""Replace horizontal decorative raster gradients with native PDF axial shading.

Adapted from vectorise_tree_backgrounds_candidate_r31.py. The PDF replacement
algorithm and sha/arr/render helper names are retained; only CLI/I-O and optional
comparison/reporting replace project-specific paths and the hard-coded loop.
"""
from pathlib import Path
import argparse
import datetime
import hashlib
import importlib.metadata
import json
import numpy as np
from PIL import Image
from pypdf import PdfReader, PdfWriter
from pypdf.generic import ArrayObject, BooleanObject, DecodedStreamObject, DictionaryObject, FloatObject, NameObject, NumberObject

def sha(p):
    return hashlib.sha256(Path(p).read_bytes()).hexdigest()

def arr(v):
    return ArrayObject([FloatObject(float(x)) for x in v])

def render(p):
    import pypdfium2 as pdfium  # Optional: only for render comparison.
    doc = pdfium.PdfDocument(str(p))
    page = doc[0]
    bitmap = page.render(scale=1800/page.get_width(), fill_color=(255,255,255,255))
    im = bitmap.to_pil().convert("RGB").copy()
    bitmap.close(); page.close(); doc.close()
    return im

def vectorise(source, target):
    source = Path(source).resolve()
    target = Path(target).resolve()
    if source == target:
        raise ValueError("Input and output must be different files")
    if target.exists():
        raise FileExistsError("Output exists; choose a new output filename")
    if len(PdfReader(source).pages) != 1:
        raise ValueError("This exporter supports the supplied single-page figures only")
    target.parent.mkdir(parents=True, exist_ok=True)
    reader = PdfReader(source)
    source_page = reader.pages[0]
    source_content = source_page.get_contents().get_data()
    source_hash = sha(source)
    writer = PdfWriter(clone_from=str(source))
    page = writer.pages[0]
    resources = page["/Resources"]
    objects = resources["/XObject"]
    replacements = []
    for im in source_page.images:
        name = "/" + im.name.rsplit(".",1)[0]
        original = source_page["/Resources"]["/XObject"][name].get_object()
        assert original["/Subtype"] == "/Image" and "/SMask" not in original
        pixels = np.asarray(im.image.convert("RGB"))
        assert np.all(pixels == pixels[0:1,:,:]), "Not a purely horizontal decorative gradient"
        start, end = pixels[0,0], pixels[0,-1]
        ideal = np.linspace(start.astype(float), end.astype(float), pixels.shape[1])
        endpoint_linear_error = float(np.max(np.abs(pixels[0].astype(float)-ideal)))
        assert endpoint_linear_error < 2, endpoint_linear_error
        function = DictionaryObject({NameObject("/FunctionType"): NumberObject(2),
            NameObject("/Domain"): arr([0,1]), NameObject("/C0"): arr(start/255),
            NameObject("/C1"): arr(end/255), NameObject("/N"): NumberObject(1)})
        shading = DictionaryObject({NameObject("/ShadingType"): NumberObject(2),
            NameObject("/ColorSpace"): NameObject("/DeviceRGB"),
            NameObject("/Coords"): arr([0,0,1,0]),
            NameObject("/Function"): writer._add_object(function),
            NameObject("/Extend"): ArrayObject([BooleanObject(True),BooleanObject(True)])})
        form = DecodedStreamObject()
        form.update({NameObject("/Type"): NameObject("/XObject"), NameObject("/Subtype"): NameObject("/Form"),
            NameObject("/FormType"): NumberObject(1), NameObject("/BBox"): arr([0,0,1,1]),
            NameObject("/Resources"): DictionaryObject({NameObject("/Shading"): DictionaryObject({NameObject("/G"): writer._add_object(shading)})})})
        form.set_data(b"q\n/G sh\nQ\n")
        objects[NameObject(name)] = writer._add_object(form)
        replacements.append({"resource_name": name, "old_pixels": list(im.image.size),
            "all_rows_equal": True, "old_rgb_endpoints": [start.tolist(),end.tolist()],
            "old_gradient_max_deviation_from_linear_rgb_0_255": endpoint_linear_error,
            "new_object": "Form XObject with native PDF axial shading type2 / interpolation function type2"})
    # Remove the replaced, now unreachable old Image streams from the PDF file.
    writer.compress_identical_objects(remove_duplicates=True, remove_unreferenced=True)
    with target.open("xb") as f:
        writer.write(f)
    new_page = PdfReader(target).pages[0]
    assert new_page.get_contents().get_data() == source_content, "Page content bytes changed"
    assert list(new_page.mediabox) == list(source_page.mediabox)
    assert list(new_page.cropbox) == list(source_page.cropbox)
    assert new_page.extract_text() == source_page.extract_text()
    assert len(new_page.images) == 0, "A bitmap remains"
    assert b"/Subtype /Image" not in target.read_bytes(), "An orphan Image dictionary remains"
    assert sha(source) == source_hash, "Source PDF was modified"
    return {
        "input_name": source.name,
        "input_sha256": source_hash,
        "output_name": target.name,
        "output_sha256": sha(target),
        "output_bytes": target.stat().st_size,
        "page_points": list(map(float, new_page.mediabox)),
        "cropbox_points": list(map(float, new_page.cropbox)),
        "page_content_stream_byte_exact": True,
        "page_content_sha256": hashlib.sha256(source_content).hexdigest(),
        "extracted_text_exact": True,
        "extracted_text_sha256": hashlib.sha256(new_page.extract_text().encode("utf-8")).hexdigest(),
        "page_and_crop_boxes_exact": True,
        "remaining_image_xobjects": len(new_page.images),
        "no_orphan_image_dictionary": True,
        "input_unchanged": True,
        "replaced_only_background_xobjects": replacements,
    }


def main():
    parser = argparse.ArgumentParser(description=__doc__)
    parser.add_argument("--input", required=True, type=Path)
    parser.add_argument("--output", required=True, type=Path)
    parser.add_argument("--receipt", type=Path, help="Write a new JSON test receipt")
    parser.add_argument("--compare-pdf", type=Path, help="Optional accepted PDF for a 1800-pixel PDFium comparison; requires pypdfium2")
    parser.add_argument("--preview", type=Path, help="Optional output PNG; requires pypdfium2")
    args = parser.parse_args()
    for extra in (args.receipt, args.preview):
        if extra is not None and extra.exists():
            parser.error("Receipt/preview already exists; choose a new filename")
    protected = [p.resolve() for p in (args.input, args.output, args.receipt, args.preview, args.compare_pdf) if p is not None]
    if len(protected) != len(set(protected)):
        parser.error("Input, output, reference, receipt and preview paths must be distinct")
    if args.compare_pdf is not None or args.preview is not None:
        import pypdfium2  # Fail before writing if optional dependency is absent.
    result = vectorise(args.input, args.output)
    if args.compare_pdf is not None:
        reference_page = PdfReader(args.compare_pdf).pages[0]
        output_page = PdfReader(args.output).pages[0]
        assert output_page.get_contents().get_data() == reference_page.get_contents().get_data(), "Accepted page content differs"
        assert output_page.extract_text() == reference_page.extract_text(), "Accepted extracted text differs"
        assert list(output_page.mediabox) == list(reference_page.mediabox)
        assert list(output_page.cropbox) == list(reference_page.cropbox)
        before_arr = np.asarray(render(args.compare_pdf)).astype(np.int16)
        after_im = render(args.output)
        after_arr = np.asarray(after_im).astype(np.int16)
        assert before_arr.shape == after_arr.shape, "Rendered dimensions differ"
        diff = np.abs(before_arr - after_arr)
        assert int(diff.max()) <= 1, "Render differs by more than 1/255 per RGB channel"
        result["accepted_comparison"] = {
            "reference_name": args.compare_pdf.name,
            "reference_sha256": sha(args.compare_pdf),
            "page_content_and_text_exact": True,
            "geometry_exact": True,
            "render_pixels": list(after_im.size),
            "maximum_absolute_rgb_channel_difference": int(diff.max()),
            "mean_absolute_rgb_channel_difference": float(diff.mean()),
            "fraction_pixels_any_channel_difference": float(np.any(diff, axis=2).mean()),
            "tolerance_rgb_0_255": 1,
        }
    if args.preview is not None:
        args.preview.parent.mkdir(parents=True, exist_ok=True)
        render(args.output).save(args.preview)
        result["preview"] = {"name": args.preview.name, "sha256": sha(args.preview)}
    result["created_utc"] = datetime.datetime.now(datetime.timezone.utc).isoformat()
    result["operation"] = "Decorative-background-only PDF axial shading conversion"
    result["scientific_scope"] = "No tree inference, topology, labels, support, page content or geometry edit"
    result["dependencies"] = {p: importlib.metadata.version(p) for p in ("pypdf", "Pillow", "numpy")}
    if args.compare_pdf is not None or args.preview is not None:
        result["dependencies"]["pypdfium2"] = importlib.metadata.version("pypdfium2")
    if args.receipt is not None:
        args.receipt.parent.mkdir(parents=True, exist_ok=True)
        with args.receipt.open("x", encoding="utf-8") as stream:
            stream.write(json.dumps(result, ensure_ascii=False, indent=2) + "\n")
    print(json.dumps(result, ensure_ascii=False, indent=2))


if __name__ == "__main__":
    main()
```
