## Supplementary data: Excel tables, sequences and reproducibility files for "Phylogeny and taxonomic affinities of *Desmodesmus* (Chlorophyceae) from moss and leaf samples in the Can Gio mangrove landscape, Vietnam": README_PART_02.txt

TABLE FORMAT NOTE — 10 December 2026
Former TSV source tables are supplied as XLSX workbooks. Original TSV names in historical descriptions and command-line examples below refer to inputs restored locally by Restore_analysis_tables.py. Table_conversion_index.json maps each source table to its workbook. FILES_SHA256.json is the current archive manifest.

SUPPLEMENTARY MATERIAL 2
Taxonomic reassessment and morphology of cultured Desmodesmus from the Can Gio mangrove landscape

Authors: Thanh-Tri Do; Nguyen-Thao-Hien Tran; Ha-Anh-Lan Nguyen; Van-Toan-Em Quach; Thanh-Cong Nguyen; Thi-My-Ngoc Bui; Hoang-Dung Tran

Analytical tables, sequence reads, alignments, trees, structural and morphometric inputs, portable reproduction cores, provenance and associated image evidence.

This archive is an independent ZIP file, not a volume requiring a special
joining program. Extract Supplementary materials 2–9 into the same directory.
No individual source file is split. All 758 R20 source payloads are retained
byte-for-byte across the eight archives. SOURCE_PAYLOAD_MANIFEST_R21.tsv in
Supplementary material 2 maps every original path to its current extraction
path, archive, byte count and SHA-256. Historical R20 root instructions and
presentation metadata are preserved under Provenance/R20/; scientific folders
and source-file paths remain unchanged.

The current study retains seven ITS2 types/14 culture identifiers and the
primary 64 cell-body projections/16 fields. Original 68-profile observations
remain conditional source evidence. Body geometry and observed arrangement
are distinct. The package does not add biological replication, infer habitat
effects or change any sequence, species qualifier or GenBank record.

The archived isolated reproduction cores and inputs are unchanged from R20:
12 genetic and seven morphology outputs previously reproduced byte-exactly,
and the curated PL-signature check passed. This packaging operation only
checks source/member hashes and does not constitute a new biological run.

Rights: author-generated work is supplied under CC BY 4.0. Preserved third-party
records and web provenance retain their original source attribution and terms;
they are not blanket relicensed. Previously published JBAS work is explicitly
credited in the article and source ledgers. No JBAS paper or copied JBAS figure
is added here. No biochemical experimental dataset or program is included.

MANIFEST_SHA256_PART_02.tsv covers every other member of this archive.
Supplementary material 1 supplies the associated supplementary methods,
figures and interpretation.
