## Supplementary data: Excel tables, sequences and reproducibility files for "Phylogeny and taxonomic affinities of *Desmodesmus* (Chlorophyceae) from moss and leaf samples in the Can Gio mangrove landscape, Vietnam": README_restore_tables.txt

Restoring TSV inputs for the archived reproducibility programs

The supplement distributes all 103 original TSV files as one-to-one
XLSX workbooks. Each Data sheet starts with the original first row at A1.
All raw table values are stored as text, preserving numeric precision,
identifiers, leading zeros, missing-value labels and empty fields.

Table_conversion_index.json records each original relative TSV path, its XLSX
path, dimensions, original SHA256 and serialization settings. It contains no
raw TSV payload. The current package manifest is FILES_SHA256.json.
The former FILES_SHA256.tsv is supplied as a historical XLSX checksum index
under Revision_20261210/Historical_package_indexes/. Its descriptor is marked
historical_checksum_index. The helper restores that historical TSV locally
along with the other tables; it is not a current-package validator.

Requirements: Python 3.10 or newer. The helper uses only the standard library.
Extract the complete supplement to a local folder first. From any directory:

python "path/to/Restore_analysis_tables.py" --source-root "path/to/extracted_supplement" --output-root "path/to/new_working_directory"

The output directory must not exist and must be separate from the source
directory. The helper first reads the actual saved XLSX Data cells and verifies
all 103 reconstructed TSV SHA256 values. It then copies the other package files
unchanged to the new directory and restores the TSVs at their original relative
paths. It does not modify the submission package or run any scientific program.

Use the existing portable analysis instructions from the new working directory.
The old programs retain their original TSV input paths. TSV byte identity also
retains the original TSV hashes recorded in historical nested manifests.

To check reconstruction without writing TSVs or creating a working directory:

python "path/to/Restore_analysis_tables.py" --source-root "path/to/extracted_supplement" --verify-only

If the conversion index is stored under a different relative filename, add
--index "relative/path/to/index.json". A changed cell, numeric conversion,
formula, missing field or serialization mismatch causes verification to fail.
The helper reports a per-table SHA256 receipt in the new working directory as
TSV_restoration_receipt.json. It preserves XLSX workbooks in that directory.
