## Supplementary data: Excel tables, sequences and reproducibility files for "Phylogeny and taxonomic affinities of *Desmodesmus* (Chlorophyceae) from moss and leaf samples in the Can Gio mangrove landscape, Vietnam": README_Supplementary_data.txt

Start with Excel_tables/ for the three readable summary workbooks. All 103 former TSV files, including the former checksum index, are supplied as complete XLSX workbooks. Their locations, source checksums and exact serialization settings are recorded in Table_conversion_index.json.

Supplementary Data — current revision 10 December 2026
Phylogeny and taxonomic affinities of Desmodesmus (Chlorophyceae) from moss and leaf samples in the Can Gio mangrove landscape, Vietnam

One consolidated ZIP accompanies one Supplementary Information Word document. The current Word document contains Tables S1–S9 and Figures S1–S7. Read Revision_20261210/Revision_readme.txt for the interpretation and numbering map.

Original sequences, alignments, inferred trees, chromatograms and microscopy files are unchanged. Each former TSV table is represented by a real Excel Data worksheet containing its complete original cell values; the values are stored as text to preserve precision, identifiers and missing-value labels. A verified restoration adapter recreates byte-identical TSV inputs in a separate working directory when the original programs require them. CSV files retain their existing format. Root README_PART_02–09 and other older source indexes describe packaging history only. Their nomenclature, figure numbering and source-group summaries do not override the revised manuscript and Supplementary Information.

Current changes are in Revision_20261210/: exact pairwise counts from the 246-column structural alignment, a 53-record exact PL motif scan from the UNFILTERED 259-column matrix, 18S coverage, provenance corrections, live public-record comparisons, a culture/accession crosswalk and five deposited ITS records (QB496974–QB496978). The local seven-type core has 236 positions; the filtered main ITS2 tree matrix has 53 sequences and 240 columns. These datasets and their denominators are distinct. No new ML, AU or folding analysis was run for this revision. Earlier source-category means/weighting figures are preserved outputs and are not used to infer habitat effects.

Current publication annotations: Figure_1_current.pdf, Figure_2_current.pdf and Current_Figure_S3.png. Tree topology and branch geometry are unchanged. The S3 annotation changes only a monochrome text strip; all microscopy pixels outside that strip and all raw microscopy files are unchanged. Annotation scripts use pypdf, Pillow, ReportLab and Poppler (pdftoppm); the microscopy annotation accepts a font-file path (Arial was used for the supplied output). Scripts for original analyses remain in their source directories.

GenBank_ITS_records/ contains the five longer deposited ITS records of CCAH0166, CCAH0177, CCAH0178, CCAH0179 and CCAH0181, assigned QB496974–QB496978, together with exact analysed ITS2 subsets and their coordinates. Strain fields use CCAH plus four digits with no suffix. All five full sequences match their verified original AB1 segments exactly. The records represent two ITS2 types, not five independent environmental samples. The four A5 culture codes came from one Tamarindus indica leaf sample; A7 is a separate Ficus sp. leaf sample with collection date not provided. Current_source_and_accession_overlay.json supersedes historical freshwater/A7 source labels without altering raw data or analyses. Existing public strain strings are retained as provenance. NCBI scheduled public release of the five new records for 15-Dec-2026; accession assignment is distinguished from public availability.

FILES_SHA256.json indexes every payload except the manifest itself. PACKAGING_SOURCES.xlsx records the previous consolidated archive and the present revision. The former root TSV checksum index is preserved as Revision_20261210/Historical_package_indexes/FILES_SHA256_before_XLSX_conversion.xlsx; it documents the archive before this format conversion and does not validate the present archive. Historical root indexes are retained under Revision_20261210/Historical_package_indexes/. Extract the ZIP once into one folder.


Local workstation paths in metadata and execution logs have been normalized to historical source identifiers. Metadata_path_normalization.json maps original and public metadata checksums. The global FILES_SHA256.json validates the final archive; nested legacy indexes retain their original historical scope. No scientific numerical values, alignments, trees, chromatograms or microscopy pixels were changed by this packaging cleanup. An intermediate workstation-only figure-layout helper is retained in the project archive outside this submission; the final vector figures and portable annotation scripts are supplied here.


To run the original reproducibility programs, first follow README_restore_tables.txt. Restore_analysis_tables.py verifies the actual saved workbook cells against every original TSV SHA256 and creates a separate working copy with restored inputs; it does not run any scientific analysis. Historical table names and hashes in old code, indexes and logs remain original identifiers. No TSV files are distributed in this publication archive.
