## Supplementary data: Excel tables, sequences and reproducibility files for "Phylogeny and taxonomic affinities of *Desmodesmus* (Chlorophyceae) from moss and leaf samples in the Can Gio mangrove landscape, Vietnam": README_SUPPLEMENTARY_MATERIAL_10.txt

TABLE FORMAT NOTE — 10 December 2026
Former TSV source tables are supplied as XLSX workbooks. Original TSV names in historical descriptions and command-line examples below refer to inputs restored locally by Restore_analysis_tables.py. Table_conversion_index.json maps each source table to its workbook. FILES_SHA256.json is the current archive manifest.

SUPPLEMENTARY MATERIAL 10

Extract Supplementary materials 2–10 into one DATA_ROOT. The eight original
archives (materials 2–9) retain their original bytes, input sequences, traces,
images, results and historical manifests. This material adds R26_portable/.

structure32/ contains a Python standard-library scorer and its cached inputs.
It replays the reported independently folded structures and source-quality
criteria, rather than running new folding or aligning sequences. See its README.
The recovered 241-nt boundary cache is an original retained input.

provenance/ distinguishes historical source matrices from the active
analysis matrices. The original historical provenance JSONs remain unchanged.
artwork_5_7/ supplies current relative-path layouts; use DATA_ROOT for raw photos.
Figure_06_lane_crosswalk.xlsx identifies all 16 field lanes from top to bottom.
artwork_3/ supplies the revised Figure 3 labels and its preserved plotting inputs.
GenBank_20261113/ preserves the official public efetch XML for all six updated
records. Original strain strings in public records are retained as provenance;
the article displays four-digit CCAH identifiers without culture suffixes.

The manifest in this material covers its own payload. The source manifest in
material 2 covers the original eight archives. Neither manifest is represented
as a new biological analysis or as a replacement of original measurements.
