## Supplementary data: Excel tables, sequences and reproducibility files for "Phylogeny and taxonomic affinities of *Desmodesmus* (Chlorophyceae) from moss and leaf samples in the Can Gio mangrove landscape, Vietnam": Restore_analysis_tables.py

```
#!/usr/bin/env python3
"""Restore legacy TSV inputs from real XLSX cells and serialization metadata.

Python 3.10+; standard library only. No scientific program is executed.
"""
from __future__ import annotations

import argparse
import csv
import hashlib
import io
import json
import os
from pathlib import Path, PurePosixPath
import posixpath
import re
import shutil
import sys
import xml.etree.ElementTree as ET
from zipfile import ZipFile

NS = "http://schemas.openxmlformats.org/spreadsheetml/2006/main"
REL = "http://schemas.openxmlformats.org/officeDocument/2006/relationships"


def filesystem_path(value, strict=False):
    """Use extended Windows paths internally; public paths remain relative."""
    p = Path(value).expanduser()
    if os.name == "nt" and not str(p).startswith("\\\\?\\"):
        text = str(p.absolute())
        p = Path("\\\\?\\UNC\\" + text[2:] if text.startswith("\\\\") else "\\\\?\\" + text)
    return p.resolve(strict=strict)


def sha256_file(path):
    h = hashlib.sha256()
    with path.open("rb") as f:
        for block in iter(lambda: f.read(1024 * 1024), b""):
            h.update(block)
    return h.hexdigest()


def relative_path(value):
    """Accept only portable, package-relative paths."""
    value = str(value).replace("\\", "/")
    p = PurePosixPath(value)
    if not value or p.is_absolute() or ":" in value or ".." in p.parts:
        raise ValueError(f"Unsafe package-relative path: {value!r}")
    return p


def contained(root, value):
    p = root.joinpath(*relative_path(value).parts).resolve()
    if not p.is_relative_to(root):
        raise ValueError(f"Path escapes package: {value!r}")
    return p


def ooxml_text(node):
    # Join plain/rich text, excluding optional phonetic annotations.
    chunks = []
    for child in node:
        if child.tag == f"{{{NS}}}t":
            chunks.append(child.text or "")
        elif child.tag == f"{{{NS}}}r":
            chunks.extend(t.text or "" for t in child.findall(f"{{{NS}}}t"))
    s = "".join(chunks)
    # A single pass preserves escaped literal patterns (_x005F_x000D_).
    s = re.sub(r"_x([0-9A-Fa-f]{4})_", lambda m: chr(int(m[1], 16)), s)
    if any(0xD800 <= ord(c) <= 0xDFFF for c in s):
        s = s.encode("utf-16", "surrogatepass").decode("utf-16")
    return s


class XlsxReader:
    """Small streaming OOXML reader that rejects data type conversion."""

    def __init__(self, path, sheet):
        self.z = ZipFile(path)
        wb = ET.fromstring(self.z.read("xl/workbook.xml"))
        rels = {
            e.attrib["Id"]: e.attrib["Target"]
            for e in ET.fromstring(self.z.read("xl/_rels/workbook.xml.rels"))
        }
        sheets = wb.find(f"{{{NS}}}sheets")
        target = next((s for s in sheets if s.attrib["name"] == sheet), None)
        if target is None:
            raise ValueError(f"Missing worksheet {sheet!r} in {path.name}")
        ref = rels[target.attrib[f"{{{REL}}}id"]]
        self.part = ref.lstrip("/") if ref.startswith("/") else posixpath.normpath("xl/" + ref)
        if self.part.startswith("../"):
            raise ValueError("Invalid worksheet relationship")
        self.shared = []
        if "xl/sharedStrings.xml" in self.z.namelist():
            with self.z.open("xl/sharedStrings.xml") as f:
                for _, node in ET.iterparse(f, events=("end",)):
                    if node.tag == f"{{{NS}}}si":
                        self.shared.append(ooxml_text(node))
                        node.clear()

    def close(self):
        self.z.close()

    def rows(self, row_count, widths):
        next_row = 1
        last_xml_row = 0
        with self.z.open(self.part) as f:
            for _, node in ET.iterparse(f, events=("end",)):
                if node.tag != f"{{{NS}}}row":
                    continue
                row_number = int(node.attrib.get("r", next_row))
                if row_number <= last_xml_row:
                    raise ValueError(f"Unexpected Data row {row_number}")
                last_xml_row = row_number
                while next_row < min(row_number, row_count + 1):
                    yield [""] * widths[next_row - 1]
                    next_row += 1
                logical_row = row_number <= row_count
                width = widths[row_number - 1] if logical_row else 0
                row = [""] * width
                seen = set()
                for cell in node.findall(f"{{{NS}}}c"):
                    coordinate = cell.attrib["r"]
                    m = re.fullmatch(r"([A-Z]+)(\d+)", coordinate)
                    if not m or int(m[2]) != row_number:
                        raise ValueError(f"Invalid cell coordinate {coordinate}")
                    col = 0
                    for ch in m[1]:
                        col = col * 26 + ord(ch) - 64
                    if col in seen:
                        raise ValueError(f"Unexpected Data cell {coordinate}")
                    seen.add(col)
                    if cell.find(f"{{{NS}}}f") is not None:
                        raise ValueError(f"Formula forbidden in raw Data: {coordinate}")
                    kind = cell.attrib.get("t", "n")
                    v = cell.find(f"{{{NS}}}v")
                    if kind == "inlineStr":
                        inline = cell.find(f"{{{NS}}}is")
                        value = ooxml_text(inline) if inline is not None else ""
                    elif kind == "s":
                        value = self.shared[int(v.text)]
                    elif kind == "str":
                        value = v.text or "" if v is not None else ""
                    elif kind == "n" and (v is None or v.text is None):
                        value = ""
                    else:
                        raise ValueError(f"Non-text raw Data cell {coordinate} (type {kind})")
                    if col > width:
                        if value != "":
                            raise ValueError(f"Nonempty Data cell outside logical table: {coordinate}")
                    else:
                        row[col - 1] = value
                if logical_row:
                    yield row
                    next_row += 1
                node.clear()
        while next_row <= row_count:
            yield [""] * widths[next_row - 1]
            next_row += 1


def boolean(value):
    if isinstance(value, bool):
        return value
    if str(value).lower() in ("true", "false"):
        return str(value).lower() == "true"
    raise ValueError(f"Invalid boolean metadata: {value!r}")


def descriptors(index):
    if isinstance(index, list):
        return index
    for key in ("tables", "entries", "files", "conversions"):
        if isinstance(index.get(key), list):
            return index[key]
    raise ValueError("Conversion index must contain a list of table descriptors")


def restore_one(root, item, output=None):
    source = str(relative_path(item["source_tsv"]))
    if source == "FILES_SHA256.tsv" and item.get("role") != "historical_checksum_index":
        raise ValueError("The original root TSV manifest must be labelled historical_checksum_index")
    workbook = contained(root, item["workbook"])
    count = int(item["rows"])
    widths = item.get("row_field_counts", [int(item["columns"])] * count)
    if isinstance(widths, int):
        widths = [widths] * count
    widths = [int(x) for x in widths]
    if len(widths) != count or any(x < 0 for x in widths):
        raise ValueError(f"Invalid field counts for {source}")
    if item.get("storage", "text") != "text" or item["encoding"].lower().replace("-", "") != "utf8":
        raise ValueError(f"Unsupported storage/encoding for {source}")
    ending = {"LF": "\n", "CRLF": "\r\n", "\n": "\n", "\r\n": "\r\n"}.get(item["newline"])
    if ending is None or int(item["quoting"]) not in (csv.QUOTE_MINIMAL, csv.QUOTE_ALL):
        raise ValueError(f"Unsupported serializer for {source}")
    before = sha256_file(workbook)
    reader = XlsxReader(workbook, item.get("sheet", "Data"))
    digest = hashlib.sha256()
    byte_count = 0

    def emit(b):
        nonlocal byte_count
        digest.update(b)
        byte_count += len(b)
        if output is not None:
            output.write(b)

    try:
        if boolean(item["bom"]):
            emit(b"\xef\xbb\xbf")
        for i, row in enumerate(reader.rows(count, widths), 1):
            buf = io.StringIO(newline="")
            csv.writer(buf, delimiter="\t", quotechar='"', doublequote=True,
                       quoting=int(item["quoting"]), lineterminator=ending).writerow(row)
            text = buf.getvalue()
            if i == count and not boolean(item["final_newline"]):
                text = text[:-len(ending)]
            emit(text.encode("utf-8"))
    finally:
        reader.close()
    actual = digest.hexdigest()
    if actual != item["source_sha256"].lower():
        raise ValueError(f"Restored SHA256 mismatch for {source}: {actual}")
    if sha256_file(workbook) != before:
        raise ValueError(f"Workbook changed while reading: {workbook.name}")
    return {"source_tsv": source, "workbook": str(relative_path(item["workbook"])),
            "workbook_sha256": before, "restored_sha256": actual,
            "rows": count, "cells": sum(widths), "bytes": byte_count,
            "all_data_cells_text_or_empty": True, "byte_exact": True}


def main(argv=None):
    p = argparse.ArgumentParser(description=__doc__)
    p.add_argument("--source-root", type=Path, required=True, help="Extracted supplement root (read only)")
    p.add_argument("--index", default="Table_conversion_index.json", help="Relative conversion-index path")
    p.add_argument("--output-root", type=Path, help="NEW local work directory; must not exist")
    p.add_argument("--verify-only", action="store_true", help="Read actual XLSX cells and check every original TSV hash without writing TSVs")
    p.add_argument("--expected-count", type=int, default=103)
    p.add_argument("--report", type=Path, help="Optional verification receipt path outside the source package")
    args = p.parse_args(argv)
    root = filesystem_path(args.source_root, strict=True)
    indexpath = contained(root, args.index)
    items = descriptors(json.loads(indexpath.read_text(encoding="utf-8-sig")))
    if len(items) != args.expected_count:
        p.error(f"Expected {args.expected_count} tables; index has {len(items)}")
    sources = [str(relative_path(i["source_tsv"])) for i in items]
    workbooks = [str(relative_path(i["workbook"])) for i in items]
    if len(set(sources)) != len(items) or len(set(workbooks)) != len(items):
        raise ValueError("Conversion index has duplicate source/workbook paths")
    if any(PurePosixPath(x).suffix.lower() != ".tsv" for x in sources) or any(
            PurePosixPath(x).suffix.lower() != ".xlsx" for x in workbooks):
        raise ValueError("Conversion descriptors must map .tsv paths to .xlsx paths")
    if not args.verify_only and args.output_root is None:
        p.error("Specify --output-root NEW_DIRECTORY or --verify-only")
    dest = filesystem_path(args.output_root) if args.output_root is not None else None
    if dest is not None and (dest.exists() or dest.is_relative_to(root) or root.is_relative_to(dest)):
        raise ValueError("Output must be a new directory separate from the source tree")
    report_path = filesystem_path(args.report) if args.report is not None else None
    if report_path is not None and report_path.is_relative_to(root):
        raise ValueError("Verification report must be outside the read-only source tree")
    if any(x.is_symlink() for x in root.rglob("*")):
        raise ValueError("Extract the archive without symbolic links")
    if not args.verify_only and any(contained(root, name).exists() for name in sources):
        raise ValueError("Source already contains legacy TSVs; use the Excel-only submission package")
    results = []
    # Preflight every saved workbook before creating the local working copy.
    for i, item in enumerate(items, 1):
        results.append(restore_one(root, item))
        print(f"Verified {i}/{len(items)}: {item['source_tsv']}", file=sys.stderr, flush=True)
    if not args.verify_only:
        shutil.copytree(root, dest)
        for item in items:
            target = contained(dest, item["source_tsv"])
            target.parent.mkdir(parents=True, exist_ok=True)
            with target.open("xb") as f:
                restore_one(dest, item, f)
    receipt = {"format": "B19_XLSX_TSV_RESTORE_1", "status": "PASS",
               "table_count": len(results), "total_cells": sum(x["cells"] for x in results),
               "conversion_index_sha256": sha256_file(indexpath),
               "mode": "verify_only" if args.verify_only else "new_local_working_copy",
               "restored_from": "actual saved XLSX Data cells; no embedded TSV payload",
               "scientific_programs_executed": False, "tables": results}
    if not args.verify_only:
        (dest / "TSV_restoration_receipt.json").write_text(json.dumps(receipt, ensure_ascii=False, indent=2) + "\n", encoding="utf-8")
    if report_path is not None:
        report_path.parent.mkdir(parents=True, exist_ok=True)
        report_path.write_text(json.dumps(receipt, ensure_ascii=False, indent=2) + "\n", encoding="utf-8")
    print(json.dumps({"status": "PASS", "tables": len(results), "cells": receipt["total_cells"],
                      "mode": receipt["mode"]}, ensure_ascii=False))
    return 0


if __name__ == "__main__":
    try:
        raise SystemExit(main())
    except (ValueError, OSError, KeyError, ET.ParseError) as exc:
        print(f"ERROR: {exc}", file=sys.stderr)
        raise SystemExit(2)
```
