## Supplementary data: Excel tables, sequences and reproducibility files for "Phylogeny and taxonomic affinities of *Desmodesmus* (Chlorophyceae) from moss and leaf samples in the Can Gio mangrove landscape, Vietnam": edit_supplement_annotation.py

```
from pathlib import Path
from zipfile import ZipFile
from PIL import Image,ImageFont,ImageDraw,ImageChops
from io import BytesIO
from hashlib import sha256
import json
W=Path(__file__).parent;raw=(W/'Sources/Former_Figure_S5.png').read_bytes()
im=Image.open(BytesIO(raw)).convert('RGB');assert im.size==(2007,1380)
box=(0,670,2007,735);crop=im.crop(box)
assert all(r==g==b for r,g,b in crop.getdata()),'Annotation strip must contain no coloured microscopy pixels'
new=im.copy();draw=ImageDraw.Draw(new);draw.rectangle(box,fill='white')
import sys
font=ImageFont.truetype(sys.argv[1] if len(sys.argv)>1 else r'C:\Windows\Fonts\arial.ttf',34)
caption='E–G: four-cell rows; H: loose four-cell arrangement'
bb=draw.textbbox((0,0),caption,font=font);width=bb[2]-bb[0]
draw.text(((im.width-width)/2,683),caption,font=font,fill='black')
assert ImageChops.difference(im.crop((0,0,2007,670)),new.crop((0,0,2007,670))).getbbox() is None
assert ImageChops.difference(im.crop((0,735,2007,1380)),new.crop((0,735,2007,1380))).getbbox() is None
out=W/'Rebuilt_Figure_S3.png';new.save(out)
(W/'Rebuilt_Figure_S3_receipt.json').write_text(json.dumps({'source_member':'word/media/image5.png','source_sha256':sha256(raw).hexdigest(),'output_sha256':sha256(out.read_bytes()).hexdigest(),'changed_rectangle':box,'old_annotation':'E–H: four-cell coenobial rows','new_annotation':caption,'all_pixels_outside_monochrome_annotation_strip_identical':True,'raw_microscopy_files_modified':False},ensure_ascii=False,indent=2),encoding='utf8')
```
