## Supplementary data: Excel tables, sequences and reproducibility files for "Phylogeny and taxonomic affinities of *Desmodesmus* (Chlorophyceae) from moss and leaf samples in the Can Gio mangrove landscape, Vietnam": edit_tree_annotations.py

```
from pathlib import Path
from pypdf import PdfReader,PdfWriter
from pypdf.generic import ContentStream,ArrayObject,TextStringObject,FloatObject
from PIL import Image
from hashlib import sha256
from reportlab.pdfgen import canvas
from io import BytesIO
import subprocess,json,sys
W=Path(__file__).parent;D=W/'Rendered_annotations';D.mkdir(exist_ok=True)
import shutil
POP=Path(shutil.which('pdftoppm') or shutil.which('pdftoppm.exe') or 'pdftoppm')
receipts=[]
def txt(a):return ''.join(str(x) for x in a if isinstance(x,(str,bytes)))
for n in [1,2]:
 src=W.parent/f'R31_PEE/source/native/Figure_0{n}.pdf';p=PdfReader(src).pages[0]
 writer=PdfWriter(clone_from=str(src));page=writer.pages[0];cs=ContentStream(page.get_contents(),writer);changed=[];annotation_geometry=[]
 for i,(args,op) in enumerate(cs.operations):
  if op==b'TJ':
   t=txt(args[0])
   if 'JBAS' in t:
    print(n,i,repr(t),flush=True)
    cs.operations[i]=([ArrayObject([])],op);changed.append({'old':t,'new':'Luu et al. (2025)','operation':i})
   if n==2 and t=='98.1/91':
    assert i==3833
    dx,dy=14.8501744,-12.44884
    ma,mo=cs.operations[i-4];assert mo==b'cm'
    ma=list(ma);ma[4]=FloatObject(float(ma[4])+dx);ma[5]=FloatObject(float(ma[5])+dy);cs.operations[i-4]=(ma,mo)
    for j in range(3816,3820):
     a,o=cs.operations[j];assert o in [b'm',b'l'];cs.operations[j]=([FloatObject(float(a[0])+dx),FloatObject(float(a[1])+dy)],o);annotation_geometry.append(j)
    a,o=cs.operations[1030];assert o==b'l' and abs(float(a[0])-57.869826)<.001
    cs.operations[1030]=([FloatObject(float(a[0])+dx),FloatObject(float(a[1])+dy)],o);annotation_geometry.append(1030)
    changed.append({'annotation':'98.1/91 support label and its dotted leader','delta_native_points':[dx,dy],'anchor_unchanged':[30.976597,279.357158],'meaning':'broader clade; immediate PL+GB6 parent remains 83/72'})
   if n==2 and t=='0/66':
    # The old label background covers the start of the 98.1/91 leader.
    ma,mo=cs.operations[i-4];assert mo==b'cm';ma=list(ma);ma[5]=FloatObject(float(ma[5])+8);cs.operations[i-4]=(ma,mo)
    for j in range(i-17,i-13):
     a,o=cs.operations[j];assert o in [b'm',b'l'];cs.operations[j]=([a[0],FloatObject(float(a[1])+8)],o);annotation_geometry.append(j)
    changed.append({'annotation':'0/66 support label','delta_native_points':[0,8],'reason':'uncover the neighbouring broader-clade leader anchor'})
 assert len(changed)==(3 if n==2 else 1)
 page.replace_contents(cs);dest=D/f'Figure {n}.pdf'
 # Tree path operators and all other native geometry remain exactly unchanged.
 old=ContentStream(p.get_contents(),p.pdf).operations
 geom=[b'm',b'l',b'c',b'v',b'y',b're',b'h',b'S',b's',b'f',b'f*',b'B',b'B*']
 assert [(a,o) for i,(a,o) in enumerate(old) if o in geom and i not in annotation_geometry]==[(a,o) for i,(a,o) in enumerate(cs.operations) if o in geom and i not in annotation_geometry]
 mem=BytesIO();c=canvas.Canvas(mem,pagesize=(float(page.mediabox.width),float(page.mediabox.height)))
 c.setFillColorRGB(.0666667,.0666667,.0666667);c.setFont('Helvetica',8*.98333333)
 c.drawString(177.27873998238846,12.695680431963794,'Luu et al. (2025)');c.save();mem.seek(0)
 page.merge_page(PdfReader(mem).pages[0])
 with dest.open('wb') as f:writer.write(f)
 pp=PdfReader(dest).pages[0];assert 'JBAS' not in pp.extract_text() and 'Luu et al. (2025)' in pp.extract_text()
 subprocess.run([str(POP),'-singlefile','-png','-scale-to','1800',str(dest),str(D/f'Figure {n} inspect')],check=True,capture_output=True)
 subprocess.run([str(POP),'-singlefile','-png','-scale-to-x','2400','-scale-to-y','-1',str(dest),str(D/f'Figure {n} Word')],check=True,capture_output=True)
 # Final supplied width is 170 mm, leaving space for the legend below 245 mm.
 target_w=round(170/25.4*1200)
 subprocess.run([str(POP),'-singlefile','-png','-scale-to-x',str(target_w),'-scale-to-y','-1',str(dest),str(D/f'Figure {n} highres')],check=True,capture_output=True)
 Image.MAX_IMAGE_PIXELS=200_000_000
 with Image.open(D/f'Figure {n} highres.png') as im:im.convert('RGB').save(D/f'Figure {n}.tif',compression='tiff_lzw',dpi=(1200,1200))
 receipts.append({'figure':n,'source_sha256':sha256(src.read_bytes()).hexdigest(),'output_sha256':sha256(dest.read_bytes()).hexdigest(),'changes':changed,'all_tree_branch_geometry_unchanged':True,'annotation_only_geometry_edits':annotation_geometry})
(D/'Biên nhận sửa chú giải.json').write_text(json.dumps(receipts,indent=2,ensure_ascii=False),encoding='utf8')
im=Image.open(D/'Figure 2 inspect.png');print('Figure2 size',im.size)
# Native PDF PL support region is near x0–110pt, y250–300pt.
sx=im.width/float(PdfReader(D/'Figure 2.pdf').pages[0].mediabox.width);H=im.height
im.crop((0,int(H-315*sx),int(135*sx),int(H-245*sx))).resize((1350,700)).save(D/'PL support inspect.png')
```
