## Supplementary data: Excel tables, sequences and reproducibility files for "Phylogeny and taxonomic affinities of *Desmodesmus* (Chlorophyceae) from moss and leaf samples in the Can Gio mangrove landscape, Vietnam": annotate_figure2_accessions.py

```
#!/usr/bin/env python3
"""Update two Figure2 accession tags using its embedded font; requires pypdf only.

python "Tái lập accession Figure 2.py" --source-pdf Sources/Figure_2_before_accessions.pdf --output-pdf rebuilt.pdf
No external paths, system fonts, inference, alignment, folding, or numeric changes.
"""
from pathlib import Path
from hashlib import sha256
import argparse,json,re,sys
from pypdf import PdfReader,PdfWriter
from pypdf.generic import ContentStream,ArrayObject,ByteStringObject

EXPECTED_SOURCE_SHA256='25fea7ee7b0f813b203e946167d185e4f27492e951e6d0ba7710ebbceaa63b46'
TARGETS={'CCAH0177':'(QB496975)','CCAH0166':'(QB496974)'}
GRAPHICS={b'm',b'l',b'c',b'v',b'y',b're',b'h',b'S',b's',b'f',b'f*',b'B',b'B*',b'W',b'W*',b'n'}

def digest(path):return sha256(path.read_bytes()).hexdigest()
def operator_hash(ops):return sha256(repr([(repr(a),o.decode('ascii')) for a,o in ops]).encode()).hexdigest()
def visible_text(args,op):
    if op==b'TJ':return ''.join(str(s) for s in args[0] if isinstance(s,(str,bytes)))
    if op==b'Tj':return str(args[0])
    return None
def inverse_cmap(font):
    assert font['/Subtype']=='/Type0' and font['/Encoding']=='/Identity-H'
    cmap=font['/ToUnicode'].get_object().get_data().decode('ascii')
    result={}
    for start,end,array in re.findall(r'<([0-9a-fA-F]{4})>\s*<([0-9a-fA-F]{4})>\s*\[(.*?)\]',cmap,re.S):
        values=re.findall(r'<([0-9a-fA-F]+)>',array)
        assert len(values)==int(end,16)-int(start,16)+1
        for cid,value in enumerate(values,int(start,16)):
            char=bytes.fromhex(value).decode('utf-16-be')
            assert char not in result or result[char]==cid
            result[char]=cid
    assert result
    return result

def main():
    ap=argparse.ArgumentParser(description=__doc__)
    ap.add_argument('--source-pdf',type=Path,required=True)
    ap.add_argument('--output-pdf',type=Path,required=True)
    ap.add_argument('--receipt',type=Path)
    args=ap.parse_args()
    source=args.source_pdf.resolve();dest=args.output_pdf.resolve()
    assert source!=dest,'Source cannot be overwritten'
    assert digest(source)==EXPECTED_SOURCE_SHA256,'Wrong baseline PDF; do not apply to historical or already-updated artwork'
    assert not dest.exists(),'Output exists; no overwrite'
    dest.parent.mkdir(parents=True,exist_ok=True)
    receipt_path=args.receipt.resolve() if args.receipt else dest.with_name(dest.stem+' receipt.json')
    assert not receipt_path.exists(),'Receipt exists; no overwrite'
    writer=PdfWriter(clone_from=str(source));assert len(writer.pages)==1
    page=writer.pages[0];cs=ContentStream(page.get_contents(),writer)
    before=list(cs.operations);text_ops=[(i,visible_text(a,o)) for i,(a,o) in enumerate(before) if o in [b'TJ',b'Tj']]
    changes=[]
    for culture,new in TARGETS.items():
        positions=[k for k,(i,s) in enumerate(text_ops) if s==culture]
        assert len(positions)==1,(culture,positions)
        code_index=positions[0];i,old=text_ops[code_index+1]
        assert old=='[local]' and before[i][1]==b'TJ',(culture,i,old)
        font_ops=[(a,o) for a,o in before[:i] if o==b'Tf']
        font_key,font_size=font_ops[-1][0]
        font=page['/Resources']['/Font'][font_key].get_object()
        cmap=inverse_cmap(font)
        assert all(char in cmap for char in new),'Required glyph absent from embedded font'
        encoded=b''.join(cmap[char].to_bytes(2,'big') for char in new)
        cs.operations[i]=([ArrayObject([ByteStringObject(encoded)])],b'TJ')
        changes.append({'culture':culture,'old':old,'new':new,'operation':i,'font_resource':str(font_key),'font_size_in_native_frame':float(font_size),'embedded_font':font['/BaseFont']})
    indices={c['operation'] for c in changes};assert indices=={4733,4865}
    assert len(cs.operations)==len(before)==5898
    assert all(a==cs.operations[i] for i,a in enumerate(before) if i not in indices)
    old_graphics=[(a,o) for a,o in before if o in GRAPHICS]
    assert old_graphics==[(a,o) for a,o in cs.operations if o in GRAPHICS]
    page.replace_contents(cs)
    with dest.open('wb') as f:writer.write(f)
    final_reader=PdfReader(dest);final=final_reader.pages[0]
    final_ops=ContentStream(final.get_contents(),final_reader).operations
    assert len(final_ops)==len(before)
    assert all(a==final_ops[i] for i,a in enumerate(before) if i not in indices)
    assert old_graphics==[(a,o) for a,o in final_ops if o in GRAPHICS]
    text=final.extract_text()
    for accession in ['QB496974','QB496975']:
        assert text.count(accession)==1 and accession+'.1' not in text
    assert digest(source)==EXPECTED_SOURCE_SHA256
    receipt={'status':'PASS_TWO_TJ_ANNOTATION_REBUILD','source_pdf':str(source),'source_sha256':EXPECTED_SOURCE_SHA256,
        'output_pdf':str(dest),'output_sha256':digest(dest),'changes':changes,
        'operation_count_before':len(before),'operation_count_after':len(final_ops),
        'all_other_operations_exactly_unchanged':True,'graphics_path_clip_sha256_before':operator_hash(old_graphics),
        'graphics_path_clip_sha256_after':operator_hash([(a,o) for a,o in final_ops if o in GRAPHICS]),
        'font_policy':'Reuse the existing embedded Arial Type0 font and its ToUnicode/CID map; no system-font dependency',
        'topology_branch_lengths_supports_nodes_unchanged':True,'biological_analysis':False,
        'dependencies':['Python3','pypdf'],'software':{'python':sys.version,'pypdf':__import__('pypdf').__version__},
        'scope':'This portable annotation reconstruction does not overwrite the separately QA-approved production PDF/PNG/TIFF.'}
    receipt_path.write_text(json.dumps(receipt,ensure_ascii=False,indent=2),encoding='utf-8')
    print(json.dumps(receipt,ensure_ascii=False,indent=2))

if __name__=='__main__':main()
```
