## Supplementary data: Excel tables, sequences and reproducibility files for "Phylogeny and taxonomic affinities of *Desmodesmus* (Chlorophyceae) from moss and leaf samples in the Can Gio mangrove landscape, Vietnam": annotate_figureS2_source.py

```
"""Portable annotation-only correction; no matrix/distance calculation."""
from pathlib import Path
from hashlib import sha256
from statistics import median
import argparse,json,datetime
from PIL import Image,ImageDraw,ImageFont,ImageChops
p=argparse.ArgumentParser(description=__doc__)
p.add_argument('--source-png',type=Path,required=True)
p.add_argument('--output-png',type=Path,required=True)
p.add_argument('--font',type=Path,required=True)
p.add_argument('--bold-font',type=Path,required=True)
p.add_argument('--italic-font',type=Path,required=True)
a=p.parse_args()
EXPECTED='3091707da2703b495296f82806944b42b5ee3013be460117ddc72a5398263d6f'
assert sha256(a.source_png.read_bytes()).hexdigest()==EXPECTED
assert not a.output_png.exists(),'No overwrite of an existing result'
src=Image.open(a.source_png);src.load();assert src.size==(4015,3590)
out=src.copy();pix=out.load()
blue=(53,109,166);leaf=(197,124,22);moss=(0,135,121)
row=(480,1598,835,1670);col=(1873,2715,1945,3070);header=(850,380,3000,565)
matrix=(885,600,2955,2670)
counts={}
for name,box in [('CCAH0166_row_label',row),('CCAH0166_column_label',col)]:
    count=0
    for y in range(box[1],box[3]):
        for x in range(box[0],box[2]):
            c=pix[x,y];rgb=c[:3]
            if min(rgb)>253:continue
            alpha=median((255-rgb[k])/(255-blue[k]) for k in range(3))
            expected=[round(255+alpha*(blue[k]-255)) for k in range(3)]
            assert max(abs(expected[k]-rgb[k]) for k in range(3))<=2,(name,x,y,rgb)
            nrgb=tuple(max(0,min(255,round(255+alpha*(leaf[k]-255)))) for k in range(3))
            pix[x,y]=nrgb+tuple(c[3:])
            count+=1
    assert count>4000
    counts[name]=count
draw=ImageDraw.Draw(out)
draw.rectangle((header[0],header[1],header[2]-1,header[3]-1),fill='white')
regular=ImageFont.truetype(str(a.font),64);bold=ImageFont.truetype(str(a.bold_font),64)
note=ImageFont.truetype(str(a.font),58);italic=ImageFont.truetype(str(a.italic_font),58)
items=[('Source colours:',regular,(40,40,40)),('Water',bold,blue),('Moss',bold,moss),('Leaf',bold,leaf)]
gap=65;total=sum(draw.textlength(s,font=f) for s,f,c in items)+gap*(len(items)-1)
x=(885+2955-total)/2
for s,f,c in items:
    draw.text((x,405),s,font=f,fill=c,anchor='lt');x+=draw.textlength(s,font=f)+gap
parts=[('CCAH0166: Leaf A7 (',note),('Ficus',italic),(' sp.)',note)]
total=sum(draw.textlength(s,font=f) for s,f in parts);x=(885+2955-total)/2
for s,f in parts:draw.text((x,495),s,font=f,fill=leaf,anchor='lt');x+=draw.textlength(s,font=f)
assert src.crop(matrix).tobytes()==out.crop(matrix).tobytes()
diff=ImageChops.difference(src.convert('RGB'),out.convert('RGB'))
outside=diff.copy();mask=ImageDraw.Draw(outside)
for b in [row,col,header]:mask.rectangle((b[0],b[1],b[2]-1,b[3]-1),fill='black')
assert outside.getbbox() is None,'Unexpected change outside annotation regions'
out.save(a.output_png,dpi=(600,600),compress_level=9)
check=Image.open(a.output_png);check.load()
assert src.crop(matrix).tobytes()==check.crop(matrix).tobytes()
preview=check.convert('RGB');preview.thumbnail((1600,1600));preview.save(a.output_png.with_name('Figure S2 kiểm chú giải.png'))
caption=('Figure S2. Distances among seven ITS2 types across the same 236 ACGT positions. '
         'Values in the lower triangle are the percentages of differing positions for the 21 pairwise comparisons. '
         'Label colours indicate water, moss and leaf provenance. CCAH0166 derives from leaf sample A7 (Ficus sp.). '
         'The original row and column order is retained.')
receipt={'status':'STAGED_ANNOTATION_ONLY_PENDING_VISUAL_QA','utc':datetime.datetime.now(datetime.timezone.utc).isoformat(),
 'source_entry':'Supplementary information.docx/word/media/image2.png','source_png_sha256':EXPECTED,
 'output_png':a.output_png.name,'output_png_sha256':sha256(a.output_png.read_bytes()).hexdigest(),
 'size_px':list(out.size),'dpi':600,'source_mode':src.mode,'output_mode':check.mode,
 'changes':['CCAH0166 row and column label colour: Water blue to Leaf orange',
            'Former positional source-group headings replaced by an explicit colour key',
            'Source note added: CCAH0166: Leaf A7 (Ficus sp.)'],
 'annotation_boxes_px':{'row':row,'column':col,'header_key_and_note':header},'recoloured_pixel_counts':counts,
 'row_and_column_order_unchanged':['CCAH0016','CCAH0020','CCAH0026','CCAH0166','CCAH0030','CCAH0031','CCAH0177'],
 'matrix_crop_px':matrix,'matrix_pixels_sha256_before':sha256(src.crop(matrix).tobytes()).hexdigest(),
 'matrix_pixels_sha256_after':sha256(check.crop(matrix).tobytes()).hexdigest(),
 'matrix_and_every_numeric_label_pixel_exact':True,'all_pixels_outside_three_annotation_boxes_identical':True,
 'matrix_values_recomputed':False,'row_or_column_reordered':False,'biological_analysis_run':False,
 'caption_for_root':caption,'root_caption_actions':['Remove extra period after comparisons..',
 'Replace rows and columns are ordered by source category with The original row and column order is retained.'],
 'code_origin_in_historical_zip':'Primary_Seven_Types/reanalyse_primary7_r18.py lines152–203; origin code includes now-obsolete source classification and was read but not executed.',
 'MS_SI_ZIP_modified_by_this_script':False,'font_files_sha256':{q.name:sha256(q.read_bytes()).hexdigest() for q in [a.font,a.bold_font,a.italic_font]}}
a.output_png.with_name('Biên nhận chú giải Figure S2.json').write_text(json.dumps(receipt,ensure_ascii=False,indent=2),encoding='utf-8')
print(json.dumps(receipt,ensure_ascii=False,indent=2))
```
