## Supplementary data: Excel tables, sequences and reproducibility files for "Phylogeny and taxonomic affinities of *Desmodesmus* (Chlorophyceae) from moss and leaf samples in the Can Gio mangrove landscape, Vietnam": README.txt

Annotation updates only; no tree inference or distance calculation is run by these scripts.
Figure 2: python annotate_figure2_accessions.py --source-pdf Sources/Figure_2_before_accessions.pdf --output-pdf Figure_2_rebuilt.pdf
Requires Python 3 and pypdf. The source PDF is hash-locked and supplies the embedded font. Only the CCAH0166 and CCAH0177 accession labels change. Tree geometry and support labels remain identical. Rendering of the two updated strings can differ slightly between font renderers.
Figure S2: python annotate_figureS2_source.py --source-png Sources/Figure_S2_before_source_correction.png --output-png Figure_S2_rebuilt.png --font /path/to/arial.ttf --bold-font /path/to/arialbd.ttf --italic-font /path/to/ariali.ttf
Requires Python 3, Pillow and the indicated fonts. Font checksums are recorded in FigureS2_annotation_check.json. The matrix, all numeric labels and row/column order are unchanged; CCAH0166 is labelled as leaf sample A7 (Ficus sp.).
The supplied Figure_2_current.pdf and Figure_S2_current.png are the final publication renderings.
