## Supplementary data: Excel tables, sequences and reproducibility files for "Phylogeny and taxonomic affinities of *Desmodesmus* (Chlorophyceae) from moss and leaf samples in the Can Gio mangrove landscape, Vietnam": README_records.txt

TABLE FORMAT NOTE — 10 December 2026
Former TSV source tables are supplied as XLSX workbooks. Original TSV names in historical descriptions and command-line examples below refer to inputs restored locally by Restore_analysis_tables.py. Table_conversion_index.json maps each source table to its workbook. FILES_SHA256.json is the current archive manifest.

Five ITS records deposited under SUB16700229 and assigned QB496974–QB496978.
Read Accession_and_ITS2_coordinates.xlsx for the accession/strain/length/ITS2 mapping. Coordinates are one-based inclusive.
Deposited_ITS_sequences.fasta contains the longer quality-trimmed sequences (595/566/586/555/587 nt). ITS1 and LSU are partial; complete ITS is not claimed.
Analysed_ITS2_subsets.fasta preserves the exact 248/246 nt segments used for phylogeny and structure. These are subsets of the deposited records, not separate accessions.
A7 is the author-confirmed Ficus sp. leaf sample (gua/si xanh), not freshwater and not identified as a mangrove tree. Its collection date is not provided. A5 is a Tamarindus indica leaf sample, collected 12-Feb-2025.
Old source labels, dates, internal tip identifiers and draft statuses in historical source files are superseded by the current overlay; their original bytes and all analysis inputs/results remain unchanged.
NCBI scheduled public release for 15-Dec-2026. Record VERSION values are reproduced exactly as supplied, without inventing a .1 suffix.
