## Supplementary data: Excel tables, sequences and reproducibility files for "Phylogeny and taxonomic affinities of *Desmodesmus* (Chlorophyceae) from moss and leaf samples in the Can Gio mangrove landscape, Vietnam": README_Supplementary_data.txt

TABLE FORMAT NOTE — 10 December 2026
Former TSV source tables are supplied as XLSX workbooks. Original TSV names in historical descriptions and command-line examples below refer to inputs restored locally by Restore_analysis_tables.py. Table_conversion_index.json maps each source table to its workbook. FILES_SHA256.json is the current archive manifest.

Supplementary Data
Identification of Desmodesmus (Chlorophyceae) strains from moss and leaves in Can Gio, Vietnam

One consolidated archive contains all 866 distinct payload files from the previous nine data containers. Every original payload is unchanged. Relative paths are preserved; extract this single ZIP into one directory.
The numbered source-container names in PACKAGING_SOURCES.tsv record packaging history; they are not additional upload files.
Narrative methods, Tables S1–S9 and Figures S1–S9 are in Supplementary information.docx.
FILES_SHA256.tsv records file-level SHA256 checksums and source containers. The current main nuclear ITS2 matrix has 53 taxa and 240 sites. Completed sensitivity files without PZ661814.1 are at Update_20261209/PZ_sensitivity/; that search used 52 taxa, a fresh default starting-tree search, and no new AU test. No biological analyses were run during consolidation.
