## Supplementary data: Excel tables, sequences and reproducibility files for "Phylogeny and taxonomic affinities of *Desmodesmus* (Chlorophyceae) from moss and leaf samples in the Can Gio mangrove landscape, Vietnam": Revision_readme.txt

Current interpretation and publication annotations: 10 December 2026.
Read the revised main manuscript and Supplementary Information first. Earlier source-group means, weighting comparisons and their figures remain in their historical source folders as preserved calculation outputs; they are not used for habitat inference in the revised article. Table S4 now gives pairwise differences in the 246-column structural alignment; Table S5 lists exact PL-motif matches in the unfiltered 53-record/259-column panel. The common 236-position seven-type core and the filtered 240-column phylogenetic matrix are distinct datasets. Current Fig. S1–S7 correspond to former S1, S2, S5, S6, S7, S8 and S9. Tree annotation changes do not alter topology or branch lengths. Original microscopy, chromatograms, sequence matrices and tree inputs are retained unchanged. Five longer ITS records were deposited under SUB16700229 and assigned QB496974–QB496978; all analysed ITS2 subsequences remain identical. The source of CCAH0166 is corrected to Ficus sp. leaf sample A7, with collection date not provided. Read Current_source_and_accession_overlay.json and GenBank_ITS_records/ for current metadata and accession mapping. Figure 2 now labels the representative ITS records QB496974 and QB496975; the 18S and UPA labels are unchanged. Figure S2 uses the corrected source label and colour for CCAH0166; matrix values, pixels and ordering remain unchanged. Figure_annotation_sources/ contains the annotation-only scripts and baseline figures.
