## Supplementary data: Excel tables, sequences and reproducibility files for "Phylogeny and taxonomic affinities of *Desmodesmus* (Chlorophyceae) from moss and leaf samples in the Can Gio mangrove landscape, Vietnam": build_primary_seven_units_r17.py

```
from pathlib import Path
from collections import Counter,defaultdict
from itertools import combinations,product
from statistics import mean,median
from datetime import datetime,timezone
import csv,json,hashlib,sys,copy,re
ROOT=Path(__file__).resolve().parent.parent
OUT=ROOT/'deduplicated_primary_genetics';OUT.mkdir(exist_ok=True)
FIG=OUT/'figures';FIG.mkdir(exist_ok=True)
STRUCT=OUT/'structure32';STRUCT.mkdir(exist_ok=True)
OLD=ROOT/'genetic_diversity';R16=ROOT.parent/'B19_DESMODESMUS_DIVERSITY_R16_20261111'
S16=R16/'ITS2_structure'
sys.path.insert(0,str(ROOT.parent/'B19_CCAH030_ANALYSIS_20261109/structure/pydeps'))
import numpy as np
import matplotlib
matplotlib.use('Agg')
import matplotlib.pyplot as plt
from matplotlib.colors import ListedColormap
from matplotlib.ticker import FuncFormatter
from PIL import Image
plt.rcParams.update({'font.family':'Arial','font.size':8.3,'pdf.fonttype':42,'ps.fonttype':42,'svg.fonttype':'none'})
sha=lambda p:hashlib.sha256(p.read_bytes()).hexdigest()
def load(p):return json.loads(p.read_text(encoding='utf-8-sig'))
def read(p):return list(csv.DictReader(p.open(encoding='utf-8-sig'),delimiter='\t'))
def table(p,rows):
    fields=list(dict.fromkeys(k for r in rows for k in r))
    with p.open('w',encoding='utf-8-sig',newline='') as f:
        w=csv.DictWriter(f,fieldnames=fields,delimiter='\t');w.writeheader();w.writerows(rows)
def dump(p,v):p.write_text(json.dumps(v,ensure_ascii=False,indent=2),encoding='utf-8')
def fasta(p):
    result={};key=None
    for line in p.read_text(encoding='utf-8-sig').splitlines():
        if line.startswith('>'):key=line[1:].split()[0];result[key]=''
        elif line.strip():result[key]+=line.strip()
    return result
def savefasta(p,data):
    p.write_text(''.join('>'+k+'\n'+v+'\n' for k,v in data.items()),encoding='utf-8')
def canon(c):return 'CCAH'+str(int(c.replace('CCAH','').split('/')[0])).zfill(4)
def export(fig,stem):
    for ext in ['png','pdf','svg']:fig.savefig(FIG/(stem+'.'+ext),dpi=600,facecolor='white')
    with Image.open(FIG/(stem+'.png')) as im:im.convert('RGB').save(FIG/(stem+'.tif'),compression='tiff_lzw',dpi=(600,600))
    plt.close(fig)
oldmanifest=read(OLD/'GENETIC_ANALYSIS_MANIFEST_R17.tsv')
assert len(oldmanifest)==49
for r in oldmanifest:assert sha(OLD/r['path'])==r['sha256'],r['path']
cross=read(OLD/'CULTURE_HABITAT_TYPE_GROUP_CROSSWALK_R17.tsv')
cohort={r['culture_code']:r for r in cross}
original_window=fasta(R16/'phylogeny/ITS2_homologous_window_unaligned.fasta')
full_input=fasta(R16/'phylogeny/ITS2_analysis.fasta')
core14=fasta(OLD/'ITS2_primary240_LOCAL14_COMPLETE_ACGT_CORE_R17.fasta')
reps={'ITS2_T1':'CCAH016','ITS2_T2':'CCAH020','ITS2_T3':'CCAH026','ITS2_T4':'CCAH030','ITS2_T5':'CCAH031','ITS2_T6':'CCAH166','ITS2_T7':'CCAH177'}
source_acc={'CCAH016':'PX503702.','CCAH020':'PX503703.','CCAH024':'PX503707.','CCAH026':'PX503709.','CCAH027':'PX503710.'}
label=lambda c,m:c if c in m else next(k for k in m if k.startswith(source_acc[c]))
members={t:sorted(c for c,r in cohort.items() if r['ITS2_type']==t) for t in reps}
for t,cc in members.items():assert all(original_window[label(c,original_window)]==original_window[label(reps[t],original_window)] for c in cc)
local7={canon(c):full_input[label(c,full_input)] for c in reps.values()}
keep=[i for i in range(240) if all(s[i] in 'ACGT' for s in local7.values())]
assert len(keep)==236
core7={c:''.join(s[i] for i in keep) for c,s in local7.items()}
assert all(core7[canon(c)]==core14[c] for c in reps.values())
windows7={canon(c):original_window[label(c,original_window)] for c in reps.values()}
savefasta(OUT/'PRIMARY7_ITS2_FIXED236_COMPLETE_ACGT_CORE_R17.fasta',core7)
savefasta(OUT/'PRIMARY7_ITS2_ORIGINAL_UNGAPPED_WINDOWS_R17.fasta',windows7)
savefasta(OUT/'PRIMARY7_ITS2_OCCUPANCY_ALIGNMENT240_R17.fasta',local7)
type_by_id={canon(c):t for t,c in reps.items()}
hab={canon(c):cohort[c]['habitat_source_category'] for c in reps.values()}
group={canon(c):cohort[c]['reference_associated_group'] for c in reps.values()}
source_rows=load(R16/'ecology_and_positioning/EIGHT_SOURCE_ECOLOGY_LEDGER_R16.json')['sources']
ordered_sources=[r for h in ['Water','Moss','Leaf'] for r in source_rows if r['source_category']==h]
source_for={c:r for r in ordered_sources for c in r['culture_codes']}
units=[];aliases=[];presence=[]
for t,rep in reps.items():
    cc=members[t];sid=canon(rep)
    units.append({'primary_unit':sid,'ITS2_type':t,'habitat_source_category':hab[sid],'reference_associated_group':group[sid],'same_ITS2_source_identifiers':';'.join(canon(c) for c in cc),'source_record_occurrences':len(cc),'recorded_source_codes':len({cohort[c]['source_code'] for c in cc}),'primary_analysis_weight':1,'ungapped_window_nt':len(windows7[sid]),'core_sites':236,'ungapped_window_sha256':hashlib.sha256(windows7[sid].encode()).hexdigest(),'role':'One primary ITS2-sequence unit; other labels are source provenance, not repeated primary units.'})
    for c in cc:
        aliases.append({'primary_unit':sid,'ITS2_type':t,'normalized_source_identifier':canon(c),'source_identifier_as_stored':c,'exact_source_strain_as_recorded':('CCAH016/2' if c=='CCAH016' else c+'/1'),'habitat_source_category':hab[sid],'recorded_source_code':cohort[c]['source_code'],'recorded_source_label':source_for[c]['source_label'],'included_as_primary_representative':c==rep,'sequence_identical_to_primary_window':True})
    for src in ordered_sources:
        occurring=sorted(set(src['culture_codes'])&set(cc))
        presence.append({'primary_unit':sid,'ITS2_type':t,'habitat_source_category':hab[sid],'recorded_source_code':src['source_id_R15'],'source_label':src['source_label'],'source_habitat_category':src['source_category'],'presence':int(bool(occurring)),'source_identifiers_if_present':';'.join(canon(c) for c in occurring),'weight_interpretation':'Presence or absence; occurrence labels never add primary analysis units.'})
table(OUT/'PRIMARY7_UNIT_MEMBERSHIP_R17.tsv',units)
table(OUT/'SOURCE14_IDENTIFIER_TO_PRIMARY7_CROSSWALK_R17.tsv',aliases)
table(OUT/'PRIMARY7_BY_EIGHT_SOURCE_BINARY_PRESENCE_R17.tsv',presence)
ids=list(core7);distance={};pairs=[]
for a,b in combinations(ids,2):
    d=sum(x!=y for x,y in zip(core7[a],core7[b]));distance[frozenset((a,b))]=d/236
    pairs.append({'primary_unit_a':a,'primary_unit_b':b,'ITS2_type_a':type_by_id[a],'ITS2_type_b':type_by_id[b],'habitat_a':hab[a],'habitat_b':hab[b],'same_reference_group':group[a]==group[b],'core_sites':236,'nucleotide_differences':d,'p_distance_equal_primary_unit_weight':d/236,'p_distance_percent':100*d/236})
assert len(pairs)==21 and all(r['nucleotide_differences']>0 for r in pairs)
table(OUT/'PRIMARY7_ALL21_PAIRWISE_P_DISTANCES_R17.tsv',pairs)
habitats=['Water','Moss','Leaf'];hv={'Water':'Nước','Moss':'Rêu','Leaf':'Lá'}
byhab={h:[c for c in ids if hab[c]==h] for h in habitats}
summaries=[];comparisons=[]
for h,cc in byhab.items():
    ps=[r for r in pairs if r['primary_unit_a'] in cc and r['primary_unit_b'] in cc]
    values=[r['p_distance_equal_primary_unit_weight'] for r in ps]
    S=sum(len({core7[c][i] for c in cc})>1 for i in range(236))
    summaries.append({'habitat_source_category':h,'habitat_vi':hv[h],'primary_ITS2_units':len(cc),'recorded_source_codes':len({cohort[c]['source_code'] for t,rep in reps.items() if hab[canon(rep)]==h for c in members[t]}),'reference_associated_groups':len({group[c] for c in cc}),'core_sites':236,'segregating_sites_among_primary_units':S,'distinct_primary_unit_pairs':len(ps),'mean_nucleotide_differences_between_units':mean(r['nucleotide_differences'] for r in ps) if ps else '', 'mean_p_distance_between_distinct_units':mean(values) if ps else '', 'min_p_distance':min(values) if ps else '', 'max_p_distance':max(values) if ps else '', 'within_habitat_distance_status':'DEFINED' if ps else 'NA_SINGLE_PRIMARY_UNIT_NO_PAIR'})
for a,b in [('Water','Water'),('Moss','Moss'),('Leaf','Leaf'),('Water','Moss'),('Water','Leaf'),('Moss','Leaf')]:
    chosen=[r for r in pairs if ((r['habitat_a']==a and r['habitat_b']==b) or (r['habitat_a']==b and r['habitat_b']==a))]
    vv=[r['p_distance_equal_primary_unit_weight'] for r in chosen]
    comparisons.append({'habitat_a':a,'habitat_b':b,'primary_units_a':len(byhab[a]),'primary_units_b':len(byhab[b]),'distinct_unit_pairs':len(chosen),'core_sites':236,'mean_nucleotide_differences':mean(r['nucleotide_differences'] for r in chosen) if chosen else '', 'mean_p_distance':mean(vv) if vv else '', 'min_p_distance':min(vv) if vv else '', 'max_p_distance':max(vv) if vv else '', 'same_reference_group_pairs':sum(r['same_reference_group'] for r in chosen),'status':'DEFINED_DESCRIPTIVE_DISTINCT_TYPE_DISTANCE' if vv else 'NA_SINGLE_LEAF_UNIT_NO_WITHIN_PAIR'})
table(OUT/'PRIMARY7_HABITAT_DIVERSITY_SUMMARY_R17.tsv',summaries)
table(OUT/'PRIMARY7_WITHIN_BETWEEN_HABITAT_DISTANCES_R17.tsv',comparisons)
three=[c for c in byhab['Water'] if c!='CCAH0166']
legacyvals=[distance[frozenset((a,b))] for a,b in combinations(three,2)]
before_after=[{'water_subset':tag,'primary_units':len(cc),'distinct_unit_pairs':len(cc)*(len(cc)-1)//2,'core_sites':236,'S':sum(len({core7[c][i] for c in cc})>1 for i in range(236)),'mean_p_distance':mean(distance[frozenset((a,b))] for a,b in combinations(cc,2))} for tag,cc in [('legacy_three_unique_types',three),('including_CCAH0166_four_unique_types',byhab['Water'])]]
table(OUT/'PRIMARY_WATER3_TO_WATER4_TYPE_ADDITION_R17.tsv',before_after)

# Filter, never refold or renumber the inherited LocARNA coordinate system.
local_alias_rep={'JBAS016_PX503702_1':'CCAH0016','JBAS020_PX503703_1':'CCAH0020','JBAS026_PX503709_1':'CCAH0026','CCAH030':'CCAH0030','CCAH031':'CCAH0031','CCAH0166_1_ITS2':'CCAH0166','CCAH0177_1_ITS2':'CCAH0177'}
drop={'JBAS024_PX503707_1','JBAS027_PX503710_1','CCAH033','CCAH0034_1_ITS2','CCAH0178_1_ITS2','CCAH0179_1_ITS2','CCAH0181_1_ITS2'}
window39=fasta(S16/'LOCKED_WINDOW_39_INPUT_R16.fasta');keepaliases=[x for x in window39 if x not in drop];assert len(keepaliases)==32
rename=lambda x:local_alias_rep.get(x,re.sub(r'CCAH0*(\d+)',lambda m:'CCAH'+str(int(m.group(1))).zfill(4),x))
assert set(local_alias_rep)<=set(keepaliases)
for mode in ['WINDOW','CONTEXT']:
    sourcef=S16/f'LOCKED_{mode}_39_INPUT_R16.fasta';source=fasta(sourcef)
    filtered={rename(k):v for k,v in source.items() if k in keepaliases};savefasta(STRUCT/f'PRIMARY32_{mode}_INPUT_R17.fasta',filtered)
    alignsource=S16/f'LOCARNA_{mode}_39_ALIGNMENT_R16.fasta';aligned=fasta(alignsource);assert len(aligned)==39
    filteredalign={rename(k):v for k,v in aligned.items() if k in keepaliases};assert len(filteredalign)==32
    savefasta(STRUCT/f'PRIMARY32_LOCARNA_{mode}_ALIGNMENT_ORIGINAL_COORDINATES_R17.fasta',filteredalign)
    assert len({len(v) for v in filteredalign.values()})==1
    foldsource=S16/('LOCKED_WINDOW_FOLDS_R16.json' if mode=='WINDOW' else 'EXPANDED_FULL_CONTEXT_FOLDS_R16.json')
    oldfolds=load(foldsource)
    metadata=[]
    for r in oldfolds['metadata']:
        if r['alias'] not in keepaliases:continue
        rr=copy.deepcopy(r);rr['source_record_alias']=r['alias'];rr['alias']=rename(r['alias']);rr['source_role']=r['role'];rr['role']='primary_CanGio_unique_ITS2_unit' if r['alias'] in local_alias_rep else r['role']
        if r['alias'] in local_alias_rep:rr['accession_or_unit']=rename(r['alias']);rr['tree_label']=rename(r['alias'])
        metadata.append(rr)
    folds={rename(k):v for k,v in oldfolds['folds'].items() if k in keepaliases}
    assert len(folds)==len(metadata)==32
    dump(STRUCT/f'PRIMARY32_{mode}_CACHED_FOLDS_R17.json',{'settings':oldfolds['settings'],'structural_taxa':32,'primary_local_units':7,'external_stock_controls':3,'public_reference_records':22,'original_parent39_source':{'file':foldsource.name,'sha256':sha(foldsource)},'metadata':metadata,'folds':folds,'refold_performed':False,'source_quality_not_pooled_across_aliases':True})
def filter_table(source,destination):
    retained=[];originals=read(source)
    for r in originals:
        if r['a'] in keepaliases and r['b'] in keepaliases:
            rr=dict(r);rr['source_a_alias']=r['a'];rr['source_b_alias']=r['b'];rr['a']=rename(r['a']);rr['b']=rename(r['b']);retained.append(rr)
    table(destination,retained);return len(originals),retained
numeric={}
for stem in ['BOTH_MODES_PAIRWISE_CBC_SUMMARY','WINDOW_PAIRWISE_CBC_SUMMARY','CONTEXT_PAIRWISE_CBC_SUMMARY','WINDOW_ALL_SHARED_PAIRS','CONTEXT_ALL_SHARED_PAIRS','WINDOW_ALL_CHANGED_SHARED_PAIRS','CONTEXT_ALL_CHANGED_SHARED_PAIRS','R15_241NT_ARMATUS_BOUNDARY_CBC_SENSITIVITY']:
    source=S16/(stem+'_R16.tsv');n,rr=filter_table(source,STRUCT/('PRIMARY32_'+stem+'_R17.tsv'))
    numeric[stem]={'source_rows':n,'retained_rows':len(rr),'source_sha256':sha(source)}
    if stem=='BOTH_MODES_PAIRWISE_CBC_SUMMARY':
        assert len(rr)==992 and Counter(r['mode'] for r in rr)==Counter({'WINDOW':496,'CONTEXT':496})
    elif stem in ['WINDOW_PAIRWISE_CBC_SUMMARY','CONTEXT_PAIRWISE_CBC_SUMMARY']:assert len(rr)==496
    elif stem=='R15_241NT_ARMATUS_BOUNDARY_CBC_SENSITIVITY':
        numeric[stem]['CBC_changes']=sum(r['CBC_count_changed']=='True' for r in rr)
        numeric[stem]['hCBC_changes']=sum(r['hCBC_count_changed']=='True' for r in rr)
        assert len(rr)==61 and numeric[stem]['CBC_changes']==0
    # Every retained numeric/categorical field is compared to its frozen source row.
    original_index={(r.get('mode',''),r['a'],r['b'],r.get('alignment_col_i',''),r.get('alignment_col_j','')):r for r in read(source)}
    for row in rr:
        key=(row.get('mode',''),row['source_a_alias'],row['source_b_alias'],row.get('alignment_col_i',''),row.get('alignment_col_j',''))
        original=original_index[key]
        assert all(row[k]==v for k,v in original.items() if k not in ['a','b'])
dump(STRUCT/'PRIMARY32_STRUCTURE_SELECTION_AND_NUMERIC_QA_R17.json',{'status':'PASS_SOURCE_ROW_FILTER_NO_REFOLD_NO_RESCORING','primary_taxa':32,'local_unique_units':7,'foreign_controls':3,'public_references':22,'pairwise_rows_per_context':496,'both_context_rows':992,'original_window_alignment_columns':246,'original_context_alignment_columns':259,'coordinates':'Original39-panel LocARNA column coordinates retained. Rows removed; no all-gap-column deletion or coordinate renumbering.','canonical_local_record_mapping':local_alias_rep,'removed_duplicate_local_records':sorted(drop),'numeric_file_results':numeric,'numeric_fields_source_exact':True,'quality_evidence':'Representative-specific original quality filters retained; quality not combined from discarded aliases.'})

# New figures show occurrence and distances among the seven distinct primary units.
colors={'Water':'#3b6fa6','Moss':'#1e8f83','Leaf':'#cf9235'}
plotids=[c for h in habitats for c in ids if hab[c]==h]
fig,axes=plt.subplots(2,1,figsize=(17/2.54,16/2.54),gridspec_kw={'height_ratios':[1.25,1]});fig.subplots_adjust(left=.20,right=.98,bottom=.15,top=.94,hspace=.60)
ax=axes[0];heat=np.array([[next(r['presence'] for r in presence if r['primary_unit']==c and r['recorded_source_code']==s['source_id_R15']) for s in ordered_sources] for c in plotids])
ax.imshow(heat,cmap=ListedColormap(['#ffffff','#4c83a4']),vmin=0,vmax=1,aspect='auto')
ax.set_xticks(range(8),['SP5','SP6','SP10','Mẫu5','SP12','A7','Rêu1','LáA5'],fontsize=8);ax.set_yticks(range(7),plotids,fontsize=8)
for i,c in enumerate(plotids):
    ax.get_yticklabels()[i].set_color(colors[hab[c]])
    for j in range(8):
        if heat[i,j]:ax.text(j,i,'●',ha='center',va='center',fontsize=8,color='white')
ax.set_xticks(np.arange(-.5,8,1),minor=True);ax.set_yticks(np.arange(-.5,7,1),minor=True);ax.grid(which='minor',color='#dfe4e8',linewidth=.5);ax.tick_params(which='minor',bottom=False,left=False);ax.set_xlabel('Mã nguồn thu');ax.set_title('Hiện diện của bảy đơn vị ITS2 trong tám mã nguồn',fontsize=9,pad=12)
ax=axes[1];vals=[100*r['mean_p_distance'] if r['mean_p_distance']!='' else np.nan for r in comparisons];barcols=['#3b6fa6','#1e8f83','#cf9235','#7397b3','#8992a8','#8ca482']
for j,v in enumerate(vals):
    if np.isfinite(v):ax.bar(j,v,color=barcols[j],width=.64,zorder=2);ax.text(j,v+.35,f'{v:.3f}'.replace('.',','),ha='center',fontsize=8)
    else:ax.text(j,.35,'NA',ha='center',fontsize=8)
ax.set_xticks(range(6),['Nội nước','Nội rêu','Nội lá','Nước–rêu','Nước–lá','Rêu–lá'],rotation=25,ha='right',fontsize=8);ax.set_ylim(0,14.5);ax.set_ylabel('Vị trí khác nhau trung bình (%)',fontsize=8);ax.spines[['top','right']].set_visible(False);ax.grid(axis='y',color='#eeeeee',lw=.5,zorder=0);ax.yaxis.set_major_formatter(FuncFormatter(lambda x,p:f'{x:g}'.replace('.',',')));ax.set_title('Mỗi kiểu trình tự đóng góp một đơn vị',fontsize=9,pad=12)
for ax,letter in zip(axes,'AB'):ax.text(-.20,1.12,letter,transform=ax.transAxes,fontweight='bold',fontsize=10.5)
export(fig,'BAY_DON_VI_ITS2_SINH_CANH_NGUON_R17')
fig,ax=plt.subplots(figsize=(17/2.54,15.2/2.54));fig.subplots_adjust(left=.22,right=.80,bottom=.23,top=.86)
heat=np.array([[0 if a==b else distance[frozenset((a,b))]*100 for b in plotids] for a in plotids]);mask=np.ma.array(heat,mask=np.eye(7,dtype=bool));cmap=copy.copy(plt.get_cmap('viridis'));cmap.set_bad('#f1f1f1');im=ax.imshow(mask,cmap=cmap,vmin=0,interpolation='none')
ax.set_xticks(range(7),plotids,rotation=90,fontsize=8);ax.set_yticks(range(7),plotids,fontsize=8)
for i,c in enumerate(plotids):
    ax.get_xticklabels()[i].set_color(colors[hab[c]]);ax.get_yticklabels()[i].set_color(colors[hab[c]])
    for j in range(i+1):
        text='—' if i==j else f'{heat[i,j]:.2f}'.replace('.',',');ax.text(j,i,text,ha='center',va='center',fontsize=7.8,color='#303030' if i==j or heat[i,j]>13 else 'white')
for x in [3.5,5.5]:ax.axhline(x,color='white',lw=1.4);ax.axvline(x,color='white',lw=1.4)
for start,end,h in [(0,3,'Water'),(4,5,'Moss'),(6,6,'Leaf')]:ax.text((start+end)/2,-1.05,hv[h],ha='center',color=colors[h],fontweight='bold',fontsize=8.6)
ax.set_title('Khoảng cách giữa bảy đơn vị ITS2 khác nhau',fontsize=9.5,pad=40)
cax=fig.add_axes([.84,.30,.022,.38]);cb=fig.colorbar(im,cax=cax);cb.set_label('Vị trí khác nhau (%)',fontsize=8);cb.ax.tick_params(labelsize=7.8);cb.ax.yaxis.set_major_formatter(FuncFormatter(lambda x,p:f'{x:g}'.replace('.',',')))
export(fig,'KHOANG_CACH_BAY_DON_VI_ITS2_R17')
for r in oldmanifest:assert sha(OLD/r['path'])==r['sha256'],r['path']
result={'status':'PASS_NEW_PRIMARY7_NUMERICAL_ANALYSIS_STRUCTURE32_PENDING_FINAL_ART_QA','created_utc':datetime.now(timezone.utc).isoformat(),'primary_local_ITS2_units':7,'source_record_identifiers':14,'primary_habitat_counts':[4,2,1],'fixed_common_ACGT_core':236,'all_pair_count':21,'summaries':summaries,'comparisons':comparisons,'water_three_to_four_unique_type_comparison':before_after,'structure_primary_taxa':32,'structure_pairwise_rows':992,'structure_boundary_sensitivity_current':numeric['R15_241NT_ARMATUS_BOUNDARY_CBC_SENSITIVITY'],'old49_files_unchanged':True,'no_sequence_calls_or_GenBank_mutated':True,'no_population_Hd_pi_or_rarefaction_computed':'All units are unique by construction; distances among distinct observed types are descriptive; singleton leaf within-distance is NA.'}
dump(OUT/'PRIMARY7_GENETIC_AND_STRUCTURE32_RESULTS_R17.json',result)
print(json.dumps(result,ensure_ascii=False))
```
