## Supplementary data: Excel tables, sequences and reproducibility files for "Phylogeny and taxonomic affinities of *Desmodesmus* (Chlorophyceae) from moss and leaf samples in the Can Gio mangrove landscape, Vietnam": score_locked_panels_r16.py

```
"""Score independent window and ITSx-delimited/partial-context MFE panels."""
from pathlib import Path
import json,csv,itertools
from structure_common_r16 import ROOT,R16,R15,WORK,sha,seqsha,fasta,write_fasta,table
WC={'AU','UA','GC','CG'};CAN=WC|{'GU','UG'}

def main():
    qafile=ROOT/'LOCKED_STRUCTURAL_INPUT_AND_LOCARNA_QA_R16.json';inputqa=json.loads(qafile.read_text());assert inputqa['status']=='PASS'
    assert all(sha(x['path'])==x['sha256'] for x in inputqa['source_hashes'])
    win=json.loads((ROOT/'LOCKED_WINDOW_FOLDS_R16.json').read_text());context=json.loads((ROOT/'EXPANDED_FULL_CONTEXT_FOLDS_R16.json').read_text())
    data={'WINDOW':win['folds'],'CONTEXT':context['folds']};meta={m['alias']:m for m in win['metadata']};ids=list(meta)
    assert len(ids)==39 and all(set(data[m])==set(ids) for m in data)
    aligned={};b2c={};c2b={};pt={}
    for mode in data:
        aa={k:'' for k in ids}
        for line in (ROOT/('locarna_'+mode.lower())/'results/result.aln').read_text().splitlines():
            sp=line.split()
            if len(sp)>=2 and sp[0] in aa:aa[sp[0]]+=sp[1].upper()
        assert len(set(map(len,aa.values())))==1
        for k,s in aa.items():assert s.replace('-','')==data[mode][k]['37']['sequence'],(mode,k)
        aligned[mode]=aa;b2c[mode]={k:{i+1:c+1 for i,c in enumerate(j for j,b in enumerate(s) if b!='-')} for k,s in aa.items()}
        c2b[mode]={k:{v:i for i,v in mm.items()} for k,mm in b2c[mode].items()}
        pt[mode]={k:{t:{(b2c[mode][k][p['i']],b2c[mode][k][p['j']]):p for p in data[mode][k][t]['mfe_pairs']} for t in ['25','37']} for k in ids}
        write_fasta(ROOT/f'LOCARNA_{mode}_39_ALIGNMENT_R16.fasta',{k:s.replace('U','T') for k,s in aa.items()})
    oldqfile=WORK/'B19_THREE_STRAINS_R05_20261109/its2/ITS2_base_trace_support.tsv'
    oldq={k:{} for k in ['CCAH030','CCAH031','CCAH033']}
    for r in csv.DictReader(oldqfile.open(encoding='utf-8-sig'),delimiter='\t'):oldq[r['code']][int(r['core_position'])+4]=r
    newqfile=R15/'sequence_QC/region_sequences/ITS2_per_base_quality_and_strand.tsv'
    newq={}
    for r in csv.DictReader(newqfile.open(encoding='utf-8-sig'),delimiter='\t'):newq.setdefault(r['source_unit'],{})[int(r['ITS2_position_1based'])]=r
    qmapfile=R16/'phylogeny/NEW_ITS2_FULL_HMM_AND_WINDOW_PER_BASE_QUALITY.tsv'
    bylabel={m['tree_label']:k for k,m in meta.items()};qmap_count=0
    for r in csv.DictReader(qmapfile.open(encoding='utf-8-sig'),delimiter='\t'):
        assert r['analysis_label'] in bylabel
        k=bylabel[r['analysis_label']];p=int(r['ITS2_position_1based']);q=newq[meta[k]['accession_or_unit']][p]
        assert all(r[f]==q[f] for f in ['F_Q','R_Q','analysis_base','F_raw_AB1_position_1based','basecall_source_sha256'])
        if r['within_unmasked_homologous_window']=='True':
            wi=int(r['homologous_unaligned_position_1based']);assert wi==p-meta[k]['window_offset_within_context_0based']
            assert data['WINDOW'][k]['37']['sequence'][wi-1]==r['analysis_base'].replace('T','U')
        qmap_count+=1
    controlqfile=R16/'reference_controls/CONTROL_ITS2_FULL_HMM_PER_BASE_Q.tsv'
    controlq={}
    for r in csv.DictReader(controlqfile.open(encoding='utf-8-sig'),delimiter='\t'):
        controlq.setdefault(r['label'],{})[int(r['ITS2_region_position1'])]=r
    controlmap=R16/'phylogeny/CONTROL_FULL_HMM_WINDOW_AND_MATRIX_PER_BASE_Q.tsv';control_qmap_count=0
    for r in csv.DictReader(controlmap.open(encoding='utf-8-sig'),delimiter='\t'):
        if r['label'] not in bylabel:continue
        k=bylabel[r['label']];assert meta[k]['role']=='external_control';p=int(r['ITS2_region_position1']);q=controlq[r['label']][p]
        assert all(r[f]==q[f] for f in ['F_PhredQ','R_PhredQ','analysis_base','F_raw_AB1_position1'])
        if r['within_common_focal_window']=='True':
            wi=p-meta[k]['window_offset_within_context_0based'];assert data['WINDOW'][k]['37']['sequence'][wi-1]==r['analysis_base'].replace('T','U')
        control_qmap_count+=1
    def fullpos(mode,k,p):return p+meta[k]['window_offset_within_context_0based'] if mode=='WINDOW' else p
    def quality(mode,k,pair):
        pp=[fullpos(mode,k,pair[x]) for x in ['i','j']]
        out={'quality_class':'PUBLIC_REFERENCE_CONSENSUS_Q_UNKNOWN','pair_quality_pass':True,'both_positions_bidirectional_Q20_agreement':'UNKNOWN','FQ_i':'','FQ_j':'','RQ_i':'','RQ_j':'','Fraw_i':'','Fraw_j':'','Rraw_i':'','Rraw_j':''}
        if k in oldq:
            rows=[oldq[k].get(p) for p in pp];out['quality_class']='LEGACY_R05_FQ30_RQ20_AGREEMENT'
            ok=all(r and int(r['forward_Q'])>=30 and r['reverse_Q']!='' and int(r['reverse_Q'])>=20 and r['bidirectional_agreement']=='True' for r in rows)
            out['pair_quality_pass']=ok;out['both_positions_bidirectional_Q20_agreement']=ok
            for end,r in zip(['i','j'],rows):
                if not r:continue
                for target,source in [('FQ','forward_Q'),('RQ','reverse_Q'),('Fraw','forward_raw_position'),('Rraw','reverse_raw_position')]:out[target+'_'+end]=r[source]
        elif meta[k]['role']=='new_CanGio_candidate':
            rows=[newq[meta[k]['accession_or_unit']][p] for p in pp]
            ok=all(int(r['F_Q'])>=30 and r['F_base']==r['analysis_base'] and r['analysis_base'] in 'ACGT' for r in rows)
            bi=all(r['R_Q']!='' and int(r['R_Q'])>=20 and r['F_base']==r['R_RC_base']==r['analysis_base'] for r in rows)
            out['quality_class']='NEW_OBSERVED_FORWARD_Q30_WITH_ACTUAL_REVERSE_STATUS';out['pair_quality_pass']=ok;out['both_positions_bidirectional_Q20_agreement']=bi
            for end,r in zip(['i','j'],rows):
                for target,source in [('FQ','F_Q'),('RQ','R_Q'),('Fraw','F_raw_AB1_position_1based'),('Rraw','R_raw_AB1_position_1based')]:out[target+'_'+end]=r[source]
        elif meta[k]['role']=='external_control':
            rows=[controlq[meta[k]['tree_label']][p] for p in pp]
            ok=all(int(r['F_PhredQ'])>=30 and r['F_source_base']==r['analysis_base'] and r['analysis_base'] in 'ACGT' for r in rows)
            bi=all(r['R_PhredQ']!='' and int(r['R_PhredQ'])>=20 and r['F_source_base']==r['R_RC_base']==r['analysis_base'] for r in rows)
            out['quality_class']='EXTERNAL_CONTROL_OBSERVED_FORWARD_Q30_WITH_ACTUAL_REVERSE_STATUS';out['pair_quality_pass']=ok;out['both_positions_bidirectional_Q20_agreement']=bi
            for end,r in zip(['i','j'],rows):
                for target,source in [('FQ','F_PhredQ'),('RQ','R_PhredQ'),('Fraw','F_raw_AB1_position1'),('Rraw','R_raw_AB1_position1')]:out[target+'_'+end]=r[source]
        return out
    def classify(x,y):
        n=sum(i!=j for i,j in zip(x,y))
        if n==2 and x in WC and y in WC:return 'CBC'
        if n==1 and x in CAN and y in CAN:return 'hCBC'
        return 'other_pair_change' if n else 'unchanged'
    def domain(mode,k,p):
        stems=data[mode][k]['37']['top_level_stems_1based']
        return next((['I','II','III','IV'][n] if len(stems)==4 else 'B'+str(n+1) for n,(a,b) in enumerate(stems) if a<=p['i']<p['j']<=b),'external')
    def cross(mode,a,b,p,q,temp):
        other='CONTEXT' if mode=='WINDOW' else 'WINDOW'
        pp=[]
        for k,z in [(a,p),(b,q)]:
            ii,jj=[fullpos(mode,k,z[v]) for v in ['i','j']]
            if other=='WINDOW':ii-=meta[k]['window_offset_within_context_0based'];jj-=meta[k]['window_offset_within_context_0based']
            if ii not in b2c[other][k] or jj not in b2c[other][k]:return False,False
            col=(b2c[other][k][ii],b2c[other][k][jj]);pp.append((col,pt[other][k][temp].get(col)))
        same_homology=pp[0][0]==pp[1][0]
        return same_homology, bool(same_homology and all(x[1] and x[1]['probability']>=.5 for x in pp))
    all_summary=[];all_pairlookup={};all_changes={}
    for mode in data:
        rows_all=[];changes=[];summaries=[];lookup={}
        for a,b in itertools.combinations(ids,2):
            shared=set(pt[mode][a]['37'])&set(pt[mode][b]['37']);rows=[]
            for col in sorted(shared):
                p,q=pt[mode][a]['37'][col],pt[mode][b]['37'][col];qa,qb=quality(mode,a,p),quality(mode,b,q)
                prob=min(p['probability'],q['probability']);eligible=prob>=.5 and p['bases'] in CAN and q['bases'] in CAN and qa['pair_quality_pass'] and qb['pair_quality_pass']
                temp=col in pt[mode][a]['25'] and col in pt[mode][b]['25'] and min(pt[mode][a]['25'][col]['probability'],pt[mode][b]['25'][col]['probability'])>=.5
                same_homology,cross37=cross(mode,a,b,p,q,'37');_,cross25=cross(mode,a,b,p,q,'25')
                row={'mode':mode,'a':a,'b':b,'alignment_col_i':col[0],'alignment_col_j':col[1],'a_i':p['i'],'a_j':p['j'],'a_pair':p['bases'],'a_domain':domain(mode,a,p),'a_full_context_i':fullpos(mode,a,p['i']),'a_full_context_j':fullpos(mode,a,p['j']),'b_i':q['i'],'b_j':q['j'],'b_pair':q['bases'],'b_domain':domain(mode,b,q),'b_full_context_i':fullpos(mode,b,q['i']),'b_full_context_j':fullpos(mode,b,q['j']),'min_pair_probability_37':prob,'eligible_p_ge05_and_applicable_quality':eligible,'same_mode_25C_pair_retained':temp,'other_mode_homology_retained':same_homology,'other_mode_37C_pair_retained':cross37,'other_mode_25C_pair_retained':cross25,'joint_both_modes_both_temperatures':temp and cross37 and cross25,'change_class':classify(p['bases'],q['bases'])}
                row.update({'a_'+k:v for k,v in qa.items()});row.update({'b_'+k:v for k,v in qb.items()});rows.append(row);rows_all.append(row)
                if row['change_class']!='unchanged':changes.append(row)
            calls=[r for r in rows if r['eligible_p_ge05_and_applicable_quality'] and r['change_class'] in ['CBC','hCBC']]
            nongap=[(x,y) for x,y in zip(aligned[mode][a],aligned[mode][b]) if x in 'ACGU' and y in 'ACGU']
            s={'mode':mode,'a':a,'b':b,'a_role':meta[a]['role'],'b_role':meta[b]['role'],'a_scope':meta[a]['scope'],'b_scope':meta[b]['scope'],'a_length':data[mode][a]['37']['length'],'b_length':data[mode][b]['37']['length'],'alignment_columns':len(aligned[mode][a]),'nongap_ACGU_overlap':len(nongap),'mismatches':sum(x!=y for x,y in nongap),'gap_columns':sum((x=='-')!=(y=='-') for x,y in zip(aligned[mode][a],aligned[mode][b])),'shared_MFE_pairs_37':len(shared),'eligible_pairs_37':sum(r['eligible_p_ge05_and_applicable_quality'] for r in rows),'eligible_CBC':sum(r['change_class']=='CBC' for r in calls),'eligible_hCBC':sum(r['change_class']=='hCBC' for r in calls),'temperature_robust_eligible_pairs':sum(r['eligible_p_ge05_and_applicable_quality'] and r['same_mode_25C_pair_retained'] for r in rows),'temperature_robust_CBC':sum(r['change_class']=='CBC' and r['same_mode_25C_pair_retained'] for r in calls),'temperature_robust_hCBC':sum(r['change_class']=='hCBC' and r['same_mode_25C_pair_retained'] for r in calls),'other_mode_robust_eligible_pairs':sum(r['eligible_p_ge05_and_applicable_quality'] and r['other_mode_37C_pair_retained'] for r in rows),'other_mode_robust_CBC':sum(r['change_class']=='CBC' and r['other_mode_37C_pair_retained'] for r in calls),'other_mode_robust_hCBC':sum(r['change_class']=='hCBC' and r['other_mode_37C_pair_retained'] for r in calls),'joint_robust_eligible_pairs':sum(r['eligible_p_ge05_and_applicable_quality'] and r['joint_both_modes_both_temperatures'] for r in rows),'joint_robust_CBC':sum(r['change_class']=='CBC' and r['joint_both_modes_both_temperatures'] for r in calls),'joint_robust_hCBC':sum(r['change_class']=='hCBC' and r['joint_both_modes_both_temperatures'] for r in calls),'public_reference_Phred_unknown':meta[a]['role'] in ['public_JBAS','curated_reference'] or meta[b]['role'] in ['public_JBAS','curated_reference']}
            summaries.append(s);lookup[frozenset([a,b])]=(s,rows)
        table(ROOT/f'{mode}_ALL_SHARED_PAIRS_R16.tsv',rows_all);table(ROOT/f'{mode}_ALL_CHANGED_SHARED_PAIRS_R16.tsv',changes);table(ROOT/f'{mode}_PAIRWISE_CBC_SUMMARY_R16.tsv',summaries)
        newtarget=[r for r in summaries if {r['a_role'],r['b_role']}=={'new_CanGio_candidate','curated_reference'}]
        table(ROOT/f'{mode}_NEW_LOCAL_REFERENCE_CBC_SUMMARY_R16.tsv',newtarget)
        localtarget=[r for r in summaries if (r['a_role']=='curated_reference')!=(r['b_role']=='curated_reference')]
        table(ROOT/f'{mode}_ALL_LOCAL_REFERENCE_CBC_SUMMARY_R16.tsv',localtarget)
        table(ROOT/f'{mode}_CONTROL_REFERENCE_AND_LOCAL_CBC_SUMMARY_R16.tsv',[r for r in summaries if 'external_control' in [r['a_role'],r['b_role']]])
        table(ROOT/f'{mode}_EXACT_HYO_COMPARISONS_R16.tsv',[r for r in summaries if 'IN_Hyo_LC777161_1' in [r['a'],r['b']]])
        all_summary+=summaries;all_pairlookup[mode]=lookup;all_changes[mode]=changes
    table(ROOT/'BOTH_MODES_PAIRWISE_CBC_SUMMARY_R16.tsv',all_summary)
    # Compare the legacy focal trio on the same target-specific quality/pair mask.
    commons=[];focals=['CCAH030','CCAH031','CCAH033'];public=[k for k in ids if meta[k]['role']=='public_JBAS']
    for mode in data:
        for b in public:
            shared=set.intersection(*(set(pt[mode][k]['37']) for k in focals+[b]));eligible=[]
            for col in shared:
                pp=[pt[mode][k]['37'][col] for k in focals+[b]]
                if min(p['probability'] for p in pp)<.5 or not all(p['bases'] in CAN for p in pp):continue
                if not all(quality(mode,k,pt[mode][k]['37'][col])['pair_quality_pass'] for k in focals):continue
                eligible.append(col)
            for a in focals:
                rows=[r for r in all_pairlookup[mode][frozenset([a,b])][1] if (r['alignment_col_i'],r['alignment_col_j']) in eligible]
                commons.append({'mode':mode,'focal':a,'public':b,'common_eligible_pairs':len(eligible),'CBC':sum(r['change_class']=='CBC' for r in rows),'hCBC':sum(r['change_class']=='hCBC' for r in rows),'joint_robust_CBC':sum(r['change_class']=='CBC' and r['joint_both_modes_both_temperatures'] for r in rows),'joint_robust_hCBC':sum(r['change_class']=='hCBC' and r['joint_both_modes_both_temperatures'] for r in rows)})
    table(ROOT/'LEGACY_FOCAL_PUBLIC_COMMON_PAIR_CBC_R16.tsv',commons)
    # Exact sequence identities are a separate observation, not a species test.
    identity=[]
    for mode in data:
        groups={}
        for k in ids:groups.setdefault(data[mode][k]['37']['sequence'],[]).append(k)
        for n,(seq,keys) in enumerate(groups.items(),1):
            for k in keys:identity.append({'mode':mode,'sequence_group':n,'record':k,'role':meta[k]['role'],'length':len(seq),'RNA_sequence_sha256':seqsha(seq),'identical_records':';'.join(keys)})
    table(ROOT/'EXACT_SEQUENCE_GROUPS_R16.tsv',identity)
    # SECONDARY frozenR15 241nt predictions projected to the current239nt common span.
    alt=json.loads((ROOT/'ALT_R15_241NT_ARMATUS_BOUNDARY_FOLDS_R16.json').read_text())['records'];altpt={};outside={}
    for k,r in alt.items():
        off=r['primary_window_offset_within_alt_0based'];altpt[k]={};outside[k]={}
        for t,gg in r['folds'].items():
            aa={};outside[k][t]=0
            for p0 in gg['mfe_pairs']:
                p=dict(p0);p['i']-=off;p['j']-=off
                if p['i'] not in b2c['WINDOW'][k] or p['j'] not in b2c['WINDOW'][k]:outside[k][t]+=1;continue
                aa[b2c['WINDOW'][k][p['i']],b2c['WINDOW'][k][p['j']]]=p
            altpt[k][t]=aa
    sensitivity=[]
    for a,b in itertools.combinations(ids,2):
        if a not in altpt and b not in altpt:continue
        ap=altpt.get(a,pt['WINDOW'][a]);bp=altpt.get(b,pt['WINDOW'][b]);shared=set(ap['37'])&set(bp['37']);rr=[]
        for col in shared:
            p,q=ap['37'][col],bp['37'][col]
            if min(p['probability'],q['probability'])<.5 or p['bases'] not in CAN or q['bases'] not in CAN:continue
            if not quality('WINDOW',a,p)['pair_quality_pass'] or not quality('WINDOW',b,q)['pair_quality_pass']:continue
            stable=col in ap['25'] and col in bp['25'] and min(ap['25'][col]['probability'],bp['25'][col]['probability'])>=.5
            _,full37=cross('WINDOW',a,b,p,q,'37');_,full25=cross('WINDOW',a,b,p,q,'25')
            rr.append({'class':classify(p['bases'],q['bases']),'joint':stable and full37 and full25})
        primary=all_pairlookup['WINDOW'][frozenset([a,b])][0]
        cbc=sum(x['class']=='CBC' for x in rr);hemi=sum(x['class']=='hCBC' for x in rr)
        sensitivity.append({'a':a,'b':b,'secondary_241prediction_eligible_pairs_within_current_span':len(rr),'secondary_CBC':cbc,'secondary_hCBC':hemi,'secondary_joint_full_context25_37_CBC':sum(x['class']=='CBC' and x['joint'] for x in rr),'secondary_joint_full_context25_37_hCBC':sum(x['class']=='hCBC' and x['joint'] for x in rr),'primary_current_R16_239_CBC':primary['eligible_CBC'],'primary_current_R16_239_hCBC':primary['eligible_hCBC'],'CBC_count_changed':cbc!=primary['eligible_CBC'],'hCBC_count_changed':hemi!=primary['eligible_hCBC']})
    table(ROOT/'R15_241NT_ARMATUS_BOUNDARY_CBC_SENSITIVITY_R16.tsv',sensitivity)
    (ROOT/'R15_241NT_ARMATUS_EXTRA_PAIRED_POSITIONS_OUTSIDE_CURRENT_SPAN_R16.json').write_text(json.dumps(outside,indent=2),encoding='utf8')
    required=inputqa['source_hashes']+[{'path':str(oldqfile),'sha256':sha(oldqfile)},{'path':str(newqfile),'sha256':sha(newqfile)},{'path':str(controlqfile),'sha256':sha(controlqfile)}]
    assert all(sha(x['path'])==x['sha256'] for x in required)
    method={'status':'PASS','taxa':39,'pairwise_comparisons_per_mode':741,'window_alignment_columns':len(next(iter(aligned['WINDOW'].values()))),'context_alignment_columns':len(next(iter(aligned['CONTEXT'].values()))),'new_full_HMM_quality_bases_coordinate_checked':qmap_count,'external_control_quality_bases_coordinate_checked':control_qmap_count,'window_primary':'CurrentR16parent60unfilteredhomologouswindowsplusHyo238ntidentityalias;GS2o/SAG239primary;R15old241secondarysensitivity;nooccupancymasking;independentMFE37C;pairp>=.5;source-specificquality','context_secondary':'ITSx-delimitedfullregionswhenavailable;LCreferencesareexplicitlypartialavailablecontexts;independentMFE37C;samequalitycriteria','joint_robust':'Samehomologouspairbothmodesindependentlyaligned;MFEpairp>=.5inbothmodesatboth25and37C','old_focal_quality':'OriginalR05FQ>=30,RQ>=20,bidirectionalagreement;missingqualityinHMMflanksexcluded','new_quality':'ObservedFQ>=30andbaseagreementwithanalysisatbothends;actualreverseQ/supportreportedseparately;noinventedreversevalidation','public_reference_quality':'NoPhredavailable;callsconditionalonrecordbasecalls','CBC':'BothbasessubstitutebetweenAU/UA/GC/CG','hCBC':'OnebasesubstitutesbetweencanonicalAU/UA/GC/CG/GU/UG','source_hashes':required,'sources_unchanged':True,'species_identity_requires_integrative_evidence':True}
    (ROOT/'CBC_METHOD_QUALITY_AND_COORDINATE_QA_R16.json').write_text(json.dumps(method,ensure_ascii=False,indent=2),encoding='utf8')
    targets=[s for s in all_summary if (s['a']=='CCAH0166_1_ITS2' or s['b']=='CCAH0166_1_ITS2') and ('curated_reference' in [s['a_role'],s['b_role']])]
    print(json.dumps({'QC':'PASS','comparisons':len(all_summary),'align_columns':{m:len(next(iter(aligned[m].values()))) for m in data},'166_to_references':[{k:r[k] for k in ['mode','a','b','eligible_pairs_37','eligible_CBC','eligible_hCBC','joint_robust_CBC','joint_robust_hCBC']} for r in targets]},ensure_ascii=False))

if __name__=='__main__':main()
```
