## Supplementary data: Excel tables, sequences and reproducibility files for "Phylogeny and taxonomic affinities of *Desmodesmus* (Chlorophyceae) from moss and leaf samples in the Can Gio mangrove landscape, Vietnam": structure_common_r16.py

```
from pathlib import Path
import os,sys,json,csv,hashlib
ROOT=Path(__file__).resolve().parent;R16=ROOT.parent;WORK=R16.parent;R15=WORK/'B19_DESMODESMUS_DIVERSITY_R15_20261111'
os.environ['OMP_NUM_THREADS']='1';os.environ['OPENBLAS_NUM_THREADS']='1'
sys.path.insert(0,str(WORK/'B19_CCAH030_ANALYSIS_20261109/structure/pydeps'))
import RNA,numpy as np
from Bio import SeqIO

def sha(p):return hashlib.sha256(Path(p).read_bytes()).hexdigest()
def seqsha(s):return hashlib.sha256(s.encode()).hexdigest()
def fasta(p):return {r.id:str(r.seq).upper() for r in SeqIO.parse(p,'fasta')}
def write_fasta(p,records):p.write_text(''.join('>'+k+'\n'+s+'\n' for k,s in records.items()),encoding='utf8')
def table(p,rows):
    with p.open('w',encoding='utf-8-sig',newline='') as f:
        w=csv.DictWriter(f,fieldnames=list(rows[0]),delimiter='\t');w.writeheader();w.writerows(rows)
def fold(seq,temp):
    seq=seq.replace('T','U');RNA.params_load_RNA_Turner2004();md=RNA.md();md.temperature=temp;md.dangles=2;md.noLP=0
    fc=RNA.fold_compound(seq,md);ss,mfe=fc.mfe();fc.exp_params_rescale(mfe);_,ensemble=fc.pf();centroid,dist=fc.centroid();bpp=np.asarray(fc.bpp())
    stack=[];pairs=[];branches=[]
    for j,c in enumerate(ss):
        if c=='(':stack.append(j)
        elif c==')':
            i=stack.pop();pairs.append((i,j))
            if not stack:branches.append((i,j))
    assert not stack
    return {'temperature_C':temp,'sequence':seq,'length':len(seq),'GC_pct':100*(seq.count('G')+seq.count('C'))/len(seq),'dot_bracket':ss,'mfe_kcal_mol':mfe,'ensemble_free_energy_kcal_mol':ensemble,'mfe_probability':fc.pr_structure(ss),'centroid_structure':centroid,'centroid_distance':dist,'top_level_stem_count':len(branches),'top_level_stems_1based':[[i+1,j+1] for i,j in branches],'mfe_pairs':[{'i':i+1,'j':j+1,'bases':seq[i]+seq[j],'probability':float(bpp[i+1,j+1])} for i,j in sorted(pairs)]}
def linux(p):
    s=str(Path(p).resolve()).replace('\\','/');return '/mnt/'+s[0].lower()+s[2:]
```
