## Supplementary data: Excel tables, sequences and reproducibility files for "Phylogeny and taxonomic affinities of *Desmodesmus* (Chlorophyceae) from moss and leaf samples in the Can Gio mangrove landscape, Vietnam": render_canonical_source_trace_proof_r17.py

```
from pathlib import Path
import sys,json,hashlib,csv
ROOT=Path(__file__).resolve().parent.parent;OUT=ROOT/'deduplicated_primary_genetics';PKG=ROOT.parent/'B19_DESMODESMUS_DIVERSITY_R16_20261111/packaging/Supplementary_Data_R16'
sys.path.insert(0,str(ROOT.parent/'B19_CCAH030_ANALYSIS_20261109/structure/pydeps'))
from Bio import SeqIO
import numpy as np
import matplotlib
matplotlib.use('Agg')
import matplotlib.pyplot as plt
from matplotlib.ticker import FuncFormatter
from PIL import Image
plt.rcParams.update({'font.family':'Arial','font.size':8,'pdf.fonttype':42,'ps.fonttype':42,'svg.fonttype':'none'})
sha=lambda p:hashlib.sha256(p.read_bytes()).hexdigest()
proofpath=ROOT/'genetic_diversity/PL_SNP17_F_R_RAW_TRACE_QUALITY_PROOF_R17.json';proof=json.loads(proofpath.read_text(encoding='utf-8'))
canon=lambda c:'CCAH'+str(int(c.replace('CCAH',''))).zfill(4)
rows=[];signals=[]
for old in proof['culture_rows']:
    source=canon(old['culture_code']);primary='CCAH0030' if old['consensus_allele']=='T' else 'CCAH0031'
    row={'primary_unit':primary,'normalized_source_identifier':source,'source_identifier_as_stored':old['culture_code'],**{k:v for k,v in old.items() if k!='culture_code'}}
    rows.append(row)
    for direction in ['F','R']:
        p=PKG/old[direction+'_trace_path'];assert sha(p)==old[direction+'_trace_sha256']
        read=SeqIO.read(p,'abi');i=old[direction+'_raw_position_1based']-1;raw=read.annotations['abif_raw'];ploc=raw['PLOC2'];assert read.letter_annotations['phred_quality'][i]==old[direction+'_Q']
        start=ploc[i-8];end=ploc[i+8];order=raw['FWO_1'].decode();peak=ploc[i];channels={b:np.array(raw['DATA'+str(k+9)][start:end+1],dtype=float) for k,b in enumerate(order)}
        signals.append({'source':source,'primary':primary,'direction':direction,'Q':old[direction+'_Q'],'allele':old['consensus_allele'],'read':read,'index':i,'ploc':ploc,'peak':peak,'start':start,'end':end,'channels':channels})
fig,axes=plt.subplots(4,2,figsize=(17/2.54,18.5/2.54));fig.subplots_adjust(left=.08,right=.985,bottom=.07,top=.94,hspace=.54,wspace=.23)
colors={'A':'#24863c','C':'#2865bb','G':'#151515','T':'#cb3434'}
for ax,s,letter in zip(axes.flat,signals,'ABCDEFGH'):
    amp=max(max(y) for y in s['channels'].values());x=np.arange(s['start'],s['end']+1)-s['peak']
    for b in 'ACGT':ax.plot(x,s['channels'][b]/amp,color=colors[b],lw=.75)
    ax.axvline(0,color='#888888',ls=':',lw=.6);ax.set_ylim(-.02,1.2);ax.set_yticks([0,.5,1]);ax.set_xticks([]);ax.tick_params(labelsize=7.5);ax.yaxis.set_major_formatter(FuncFormatter(lambda x,p:f'{x:g}'.replace('.',',')));ax.spines[['top','right']].set_visible(False)
    for j in range(s['index']-6,s['index']+7):
        b=str(s['read'].seq[j]);ax.text(s['ploc'][j]-s['peak'],1.10,b,ha='center',fontsize=8 if j==s['index'] else 7.5,fontweight='bold' if j==s['index'] else 'normal',color=colors.get(b,'gray'))
    ax.set_title(f"Nguồn {s['source']} {s['direction']} · Q{s['Q']} · {s['allele']}",fontsize=8.2,pad=7);ax.text(-.13,1.26,letter,transform=ax.transAxes,fontweight='bold',fontsize=10)
for ax in axes[:,0]:ax.set_ylabel('Tín hiệu tương đối',fontsize=8)
fig.text(.5,.025,'Hai kiểu chính CCAH0030 và CCAH0031 được đối chiếu từ tám tệp đọc nguồn.',ha='center',fontsize=8)
stem=OUT/'figures/SNP17_HAI_KIEU_BAY_DON_VI_NGUON_DOC_R17'
for ext in ['png','pdf','svg']:fig.savefig(stem.with_suffix('.'+ext),dpi=600,facecolor='white')
with Image.open(stem.with_suffix('.png')) as im:im.convert('RGB').save(stem.with_suffix('.tif'),compression='tiff_lzw',dpi=(600,600))
plt.close(fig)
with (OUT/'PRIMARY2_PL_TYPES_EIGHT_SOURCE_AB1_SNP17_PROOF_R17.tsv').open('w',encoding='utf-8-sig',newline='') as f:
    w=csv.DictWriter(f,fieldnames=list(rows[0]),delimiter='\t');w.writeheader();w.writerows(rows)
result={'status':'PASS_RAW_AB1_PROOF_REUSED_WITH_CANONICAL_DISPLAY_LABELS','primary_PL_units':2,'primary_unit_ids':['CCAH0030','CCAH0031'],'supporting_source_identifiers':4,'supporting_AB1_files_already_in_baseline68':8,'new_AB1_files_added':0,'source_proof_sha256':sha(proofpath),'source_original_calls_changed':False,'source_label_rules':'Display labels use four-digit CCAH identifiers. Original exact filenames,read coordinates and hashes remain unchanged as provenance. CCAH0034 supports the sameITS2type asCCAH0030;CCAH0033 supports the sameITS2type asCCAH0031.','rows':rows,'figure_status':'PENDING_VISUAL_QA'}
(OUT/'PRIMARY2_PL_TYPES_EIGHT_SOURCE_AB1_SNP17_PROOF_R17.json').write_text(json.dumps(result,ensure_ascii=False,indent=2),encoding='utf-8')
print(json.dumps({'status':result['status'],'primary_PL_units':2,'AB1files':8}))
```
