## Supplementary data: Excel tables, sequences and reproducibility files for "Phylogeny and taxonomic affinities of *Desmodesmus* (Chlorophyceae) from moss and leaf samples in the Can Gio mangrove landscape, Vietnam": recheck_moss_variant_raw_ab1_r18.py

```
from pathlib import Path
import sys,json,hashlib,csv
HERE=Path(__file__).resolve().parent;WORK=HERE.parents[1]
sys.path.insert(0,str(WORK/'B19_CCAH030_ANALYSIS_20261109/structure/pydeps'))
from Bio import SeqIO
def sha(p):return hashlib.sha256(Path(p).read_bytes()).hexdigest()
old=WORK/'B19_HABITAT_GENETIC_DIVERSITY_VI_R17_20261111/deduplicated_primary_genetics/PRIMARY2_PL_TYPES_EIGHT_SOURCE_AB1_SNP17_PROOF_R17.json'
source=json.loads(old.read_text(encoding='utf-8-sig'))
base=WORK/'B19_DESMODESMUS_DIVERSITY_R16_20261111/packaging/Supplementary_Data_R16'
rows=[]
for r in source['rows']:
    for strand in ['F','R']:
        p=base/r[strand+'_trace_path'];assert sha(p)==r[strand+'_trace_sha256']
        rec=SeqIO.read(p,'abi');pos=int(r[strand+'_raw_position_1based']);called=str(rec.seq)[pos-1]
        assert called==r[strand+'_raw_called_base']
        qual=int(rec.letter_annotations['phred_quality'][pos-1]);assert qual==int(r[strand+'_Q'])
        genomic=called if strand=='F' else called.translate(str.maketrans('ACGT','TGCA'))
        assert genomic==r['consensus_allele']
        raw=rec.annotations['abif_raw'];channels=[list(raw['DATA'+str(k)]) for k in range(9,13)]
        signalhash=hashlib.sha256(json.dumps(channels,separators=(',',':')).encode()).hexdigest()
        rows.append(dict(primary_unit=r['primary_unit'],source_identifier=r['normalized_source_identifier'],strand=strand,window_position1=17,ITSx_position1=21,raw_AB1_position1=pos,raw_called_base=called,consensus_orientation_base=genomic,PhredQ=qual,raw_file_as_stored=r[strand+'_trace_path'],raw_file_sha256=sha(p),raw_sequence_sha256=hashlib.sha256(str(rec.seq).encode()).hexdigest(),four_signal_channels_sha256=signalhash))
assert len(rows)==8 and len({r['raw_file_sha256'] for r in rows})==8
assert len({r['raw_sequence_sha256'] for r in rows})==8 and len({r['four_signal_channels_sha256'] for r in rows})==8
assert [r['PhredQ'] for r in rows if r['strand']=='F']==[55]*4
assert [r['PhredQ'] for r in rows if r['strand']=='R']==[45,52,52,61]
out=HERE/'tables/PL_VARIANT17_EIGHT_RAW_AB1_READS_RECHECKED_R18.tsv'
with out.open('w',encoding='utf-8-sig',newline='') as f:
    w=csv.DictWriter(f,fieldnames=list(rows[0]),delimiter='\t');w.writeheader();w.writerows(rows)
qa=dict(status='PASS_RECHECKED_EIGHT_RAW_AB1_CALLS_PHRED_AND_UNIQUE_SIGNALS',primary_units=2,supporting_source_codes=4,raw_AB1_files=8,unique_file_hashes=8,unique_raw_sequence_hashes=8,unique_four_channel_signal_hashes=8,window_position1=17,ITSx_position1=21,CCAH0030_CCAH0034_allele='T',CCAH0031_CCAH0033_allele='C',forward_Q=[55]*4,reverse_Q=[45,52,52,61],environmental_replicates_inferred=False,source_proof_sha256=sha(old),rows=rows)
(HERE/'MOSS_VARIANT_RAW_AB1_REVALIDATION_R18.json').write_text(json.dumps(qa,ensure_ascii=False,indent=2)+'\n',encoding='utf-8')
print(json.dumps({k:v for k,v in qa.items() if k!='rows'},ensure_ascii=False))
```
