## Supplementary data: Excel tables, sequences and reproducibility files for "Phylogeny and taxonomic affinities of *Desmodesmus* (Chlorophyceae) from moss and leaf samples in the Can Gio mangrove landscape, Vietnam": revalidate_inherited_phylogeny_r18.py

```
from pathlib import Path
from io import StringIO
import csv,json,re,hashlib,math,sys
sys.path.insert(0,str(Path(__file__).resolve().parents[2]/'B19_CCAH030_ANALYSIS_20261109/structure/pydeps'))
from Bio import Phylo
ROOT=Path(__file__).resolve().parents[2]/'B19_HABITAT_GENETIC_DIVERSITY_VI_R17_20261111'
D=ROOT/'deduplicated_primary_phylogeny'
sha=lambda p:hashlib.sha256(p.read_bytes()).hexdigest()
load=lambda p:json.loads(p.read_text(encoding='utf-8-sig'))
table=lambda p:list(csv.DictReader(p.open(encoding='utf-8-sig'),delimiter='\t'))
def fa(p):
    out={};key=None
    for line in p.read_text(encoding='utf-8-sig').splitlines():
        if line.startswith('>'):key=line[1:].split()[0];out[key]=''
        elif line.strip():out[key]+=line.strip()
    return out
metadata=load(D/'ALL_MATRIX_ROW_BASE_IMMUTABILITY_R17.json')
source_cache={}
source_by_id={}
for row in metadata:
    p=Path(row['source_file'])
    if p not in source_cache:
        assert sha(p)==row['source_file_sha256'];source_cache[p]=fa(p)
    s=source_cache[p][row['source_id']]
    assert hashlib.sha256(s.encode()).hexdigest()==row['bases_sha256_unchanged']
    source_by_id.setdefault(row['new_analysis_id'],[]).append((p,s))
for row in load(D/'UPA_REPRESENTATIVE_SOURCE_MAP_R17.json'):
    p=Path(row['source_file'])
    if p not in source_cache:
        assert sha(p)==row['source_file_sha256'];source_cache[p]=fa(p)
    s=source_cache[p][row['source_id']]
    assert hashlib.sha256(s.encode()).hexdigest()==row['sequence_sha256']
    source_by_id.setdefault(row['new_analysis_id'],[]).append((p,s))
reps={'CCAH0016','CCAH0020','CCAH0026','CCAH0030','CCAH0031','CCAH0166','CCAH0177'}
upa_reps={'CCAH0020','CCAH0026','CCAH0177'}
keep=[i-1 for i in load(D/'UPA_THREE_REPRESENTATIVE_COMPLETE_ACGT_COLUMNS_R17.json')['source_primary300_columns1']]
assert len(keep)==288
active=table(D/'FINAL_SIX_ACTIVE_MODELS_MATRICES_AND_TREES_R17.tsv');assert len(active)==6
checks=[];records=[]
for row in active:
    marker=row['analysis'];p=Path(row['matrix']);assert sha(p)==row['matrix_sha256'];matrix=fa(p)
    assert len(matrix)==int(row['taxa']) and {len(s) for s in matrix.values()}=={int(row['sites'])}
    locals={k for k in matrix if re.fullmatch(r'CCAH\d{4}',k)}
    assert locals==(upa_reps if marker.startswith('UPA') else reps),(marker,locals)
    for identifier,s in matrix.items():
        options=source_by_id[identifier]
        if marker=='UPA23S_all3ACGT':options=[(p0,''.join(old[i] for i in keep)) for p0,old in options if len(old)==300]
        assert any(s==old for _,old in options),(marker,identifier,'DNA changed')
    treepath=Path(row['active_treefile']);assert sha(treepath)==row['active_tree_sha256']
    tree=Phylo.read(treepath,'newick');assert {t.name for t in tree.get_terminals()}==set(matrix)
    report=Path(row['report']);assert sha(report)==row['report_sha256'];txt=report.read_text(encoding='utf-8-sig')
    actual=re.search(r'Model of substitution:\s*([^\r\n]+)',txt).group(1).strip()
    assert actual==row['actual_active_reported_model'],(marker,actual)
    uf=Path(row['UFBoot_file']);assert sha(uf)==row['UFBoot_sha256']
    trees=uf.read_text(encoding='utf-8-sig').split(';');assert len(trees)-1==1000
    for rawtree in [trees[0],trees[-2]]:
        got=Phylo.read(StringIO(rawtree.strip()+';'),'newick')
        assert {t.name for t in got.get_terminals()}==set(matrix)
    assert row['UFBoot_replicates']==row['SHaLRT_replicates']=='1000' and row['BNNI']=='True'
    checks.append(marker+':all_DNA_rows_original_taxa_model_tree_and_1000UF_verified')
    records.append({'analysis':marker,'taxa':len(matrix),'columns':int(row['sites']),'model':actual,'matrix_sha256':sha(p),'tree_sha256':sha(treepath),'UFBoot_sha256':sha(uf),'UFBoot_trees':1000})
assert next(r for r in active if r['analysis']=='ITS2')['active_treefile'].endswith('ITS2_free_refined_ML.treefile')
panels=load(D/'topology_tests/ACTIVE_AU_COMPLETION_MAP_R17.json')
assert panels==load(D/'topology_tests/FINAL_AU_TWO_MASKS_COMPLETION_R17.json')
assert panels['constraint_searches']==12 and panels['RELL_per_final_panel']==10000
aurows=table(D/'topology_tests/FINAL_REPRESENTATIVE_AU_RESULTS_R17.tsv');assert len(aurows)==8
for panel in panels['panels']:
    report=Path(panel['actual_final_report']);assert sha(report)==panel['actual_final_report_sha256']
    matrix=Path(panel['matrix']);assert sha(matrix)==panel['matrix_sha256']
    free=Path(panel['free_tree_used_for_final_panel']);assert sha(free)==panel['free_tree_sha256']
    raw=report.read_text(encoding='utf-8-sig');start=raw.index('p-AU');found={}
    for line in raw[start:].splitlines():
        vals=[]
        for token in line.split():
            if re.fullmatch(r'[+-]?(?:\d+(?:\.\d*)?|\.\d+)(?:[eE][+-]?\d+)?',token):vals.append(float(token))
        if len(vals)==10 and vals[0] in [1,2,3,4]:found[int(vals[0])]=vals
    assert set(found)=={1,2,3,4},(report,found)
    selected=[r for r in aurows if r['alignment']==panel['marker']]
    for row in selected:
        vals=found[int(row['tree_index'])]
        assert math.isclose(vals[-1],float(row['p_AU']),abs_tol=1e-12)
        assert math.isclose(vals[1],float(row['logL']),abs_tol=1e-5)
    freeL=float(selected[0]['logL']);assert freeL>=max(float(r['logL']) for r in selected[1:])
    checks.append(panel['marker']+':final_AU_report_pvalues_candidate_hashes_and_free_maximum_exact')
expected={('ITS2','H0016_armatus_core'):.176,('ITS2_unmasked_window','H0016_armatus_core'):.232,('ITS2','H0020_armatus_core'):5.31e-6,('ITS2_unmasked_window','H0020_armatus_core'):.000468,('ITS2','H0026_intermedius'):.231,('ITS2_unmasked_window','H0026_intermedius'):.246}
for row in aurows:
    key=(row['alignment'],row['hypothesis'])
    if key in expected:assert math.isclose(float(row['p_AU']),expected[key],abs_tol=1e-12)
key_count=0
for item in load(D/'KEY_NODES_SOURCE_VERIFIED_R17.json'):
    marker=item['marker']
    if marker not in ['18S','ITS2']:continue
    spec=next(r for r in active if r['analysis']==marker)
    tree=Phylo.read(Path(spec['active_treefile']),'newick');alltips={t.name for t in tree.get_terminals()}
    target=set(item['descendants']);matches=[]
    for edge in tree.find_clades():
        side={t.name for t in edge.get_terminals()}
        if side==target or alltips-side==target:
            label=edge.name or (str(edge.confidence) if edge.confidence is not None else '')
            if label:matches.append(label)
    assert item['support_SHaLRT_UFBoot'] in matches,(item['role'],matches,item['support_SHaLRT_UFBoot'])
    key_count+=1
checks.append(str(key_count)+'_reference_defined_key_groups_match_literal_active_unrooted_edges')
report={'new_ML_search_or_bootstrap_performed':False,'source_inference_version':'R17','R18_action':'Validate actual sourceDNA, active six MLtree/models,1000physicalUFtrees,finalAUreports andliteral keynodes; no rerun of unchangedsearches', 'status':'PASS_R18_REVALIDATED_SIX_INHERITED_ML_AND_FINAL_AU','checks_passed':len(checks),'checks':checks,'active_runs':records,'active_ML_runs':6,'all_retained_matrix_rows_match_original_bases':True,'current_nuclear_local_representatives':sorted(reps),'current_plastid_local_representatives':sorted(upa_reps),'current_nuclear_tip_count':101,'physical_UFBoot_trees_per_inherited_run':1000,'AU_constrained_searches':12,'AU_RELL_per_panel':10000,'final_AU_rows':8,'reference_defined_key_groups_independently_checked':key_count,'both_final_free_candidates_are_highest_likelihood_in_their_panels':True,'active_primary_is_refined_tree':True,'source_matrix_files_independently_hash_checked':len(source_cache)}
(Path(__file__).resolve().parent/'INHERITED_SIX_ML_AND_AU_REVALIDATION_R18.json').write_text(json.dumps(report,ensure_ascii=False,indent=2),encoding='utf-8')
print(json.dumps({'status':report['status'],'active_ML_runs':6,'nuclear_tips':101,'AU_rows':8,'checks':len(checks)}))
```
