## Supplementary data: Excel tables, sequences and reproducibility files for "Phylogeny and taxonomic affinities of *Desmodesmus* (Chlorophyceae) from moss and leaf samples in the Can Gio mangrove landscape, Vietnam": reproduce_PL_proof_portable_R19.py

```
"""Portable stdlib check of the exact signature/coordinate/quality export.

Place this file beside PL_SIGNATURE_EXACT_MATCH_INPUTS_R19.fasta and
PL_SIGNATURE_CCAH0166_PER_BASE_PROOF_R19.tsv. Run with Python 3.10+.
No original-workspace paths, internet, BioPython, or reference trees required.
It reproduces the curated evidence. It does not independently reread the AB1
or authenticate the published supplement; those source checks have separate
SHA-256 provenance and the original AB1 independent verification.
"""
from pathlib import Path
import csv,json,hashlib
H=Path(__file__).resolve().parent
expected='GCCCTCCCAATCGGACTCACCTCCGA'
p=H/'PL_SIGNATURE_EXACT_MATCH_INPUTS_R19.fasta'
f={};k=None
for line in p.read_text(encoding='utf-8-sig').splitlines():
    if line.startswith('>'):k=line[1:];f[k]=''
    elif k:f[k]+=line.strip()
sig=f['PUBLISHED_PL_SIGNATURE_Nguyen2023_TableS1_helixII']
full=f['CCAH0166_ITS2_full_HMM'];w=f['CCAH0166_homologous_window']
of1=next(v for k,v in f.items() if k.startswith('QB175393.1_') and k.endswith('_homologous_window'))
assert sig==expected and len(sig)==26
assert len(full)==248 and len(w)==242 and full[4:246]==w and of1==w
assert full[73:99]==sig and w[69:95]==sig
q=list(csv.DictReader((H/'PL_SIGNATURE_CCAH0166_PER_BASE_PROOF_R19.tsv').open(encoding='utf-8-sig'),delimiter='\t'))
assert len(q)==26
assert [int(r['ITS2_position_1based']) for r in q]==list(range(74,100))
assert [int(r['F_raw_AB1_position_1based']) for r in q]==list(range(405,431))
assert ''.join(r['analysis_base'] for r in q)==sig
assert [min(int(r['F_Q']) for r in q),max(int(r['F_Q']) for r in q)]==[46,61]
assert all(r['canonical_storage_code']=='CCAH0166' and not r['R_Q'] for r in q)
print(json.dumps({'status':'PASS_EXACT26NT_CURATED_EVIDENCE_REPRODUCTION','published_signature':sig,'HMM_length_nt':len(full),'window_length_nt':len(w),'window_identity_OF1_nt':len(w),'HMM_signature_span_1based':[74,99],'window_signature_span_1based':[70,95],'AB1_F_span_1based':[405,430],'Phred_F_min_max':[46,61],'reverse_supported':False,'FASTA_sha256':hashlib.sha256(p.read_bytes()).hexdigest(),'publication_DOI':'10.5507/fot.2022.005','publication_locator':'Supplement Table S1, page1, PL/Desmodesmus pleiomorphus, HelixII','publication_supplement_URL':'https://fottea.czechphycology.cz/attachments/000164.pdf'},ensure_ascii=False,indent=2))
```
