## Supplementary data: Excel tables, sequences and reproducibility files for "Phylogeny and taxonomic affinities of *Desmodesmus* (Chlorophyceae) from moss and leaf samples in the Can Gio mangrove landscape, Vietnam": compare_existing_and_new.py

```
from pathlib import Path
import sys,json,csv,hashlib,datetime
O=Path(__file__).resolve().parent;S=O.parent/'SUPP02'
sys.path.insert(0,str(O.parent.parent.parent/'B19_CCAH030_ANALYSIS_20261109/structure/pydeps'))
from Bio import Phylo
def sha(p):return hashlib.sha256(p.read_bytes()).hexdigest()
original=S/'Phylogeny_Current/ML/ITS2/ITS2_free_refined_ML.treefile'
new=O/'ITS2_without_PZ661814_ML.treefile'
trees={'original53':Phylo.read(original,'newick'),'withoutPZ52':Phylo.read(new,'newick')}
names={k:{n.name for n in t.get_terminals()} for k,t in trees.items()};common=names['original53']&names['withoutPZ52']
assert len(common)==52 and len(names['original53']-common)==1
def support(c):return c.name if c.name is not None else str(c.confidence) if c.confidence is not None else None
def edges(t,alltips):
    rs=[]
    for c in t.find_clades():
        if c is t.root:continue
        desc={x.name for x in c.get_terminals()}
        for side in [desc,alltips-desc]:
            rs.append({'tips':side,'support':support(c),'edge_length':c.branch_length})
    return rs
edge={k:edges(t,names[k]) for k,t in trees.items()}
def one(prefix):
    ns=[s for s in common if s.startswith(prefix)];assert len(ns)==1,(prefix,ns);return ns[0]
arm=[one(x) for x in ['AB917112.','MK975484.','LC777096.','DQ417547.','REF_UTEX2551']]
inter=[one('FR865703.'),one('LC777097.')]
frag=one('LC777172.')
onrefs=[one(x) for x in ['AB917110.','LC777174.','LC777154.','LC777120.','LC777163.']]
groups={'T1_CCAH0016_Hasu1':['CCAH0016',one('LC777174.')],'T2_CCAH0020_GS2m':['CCAH0020',one('AB917110.')],'T3_CCAH0026_fragilis':['CCAH0026',frag],'T3_CCAH0026_intermedius_anchors':['CCAH0026']+inter,'intermedius_fragilis_T3_four':['CCAH0026',frag]+inter,'ON_references_and_T1_T2':onrefs+['CCAH0016','CCAH0020'],'armatus_core_with_UTEX2551':arm,'T1_plus_armatus_core':['CCAH0016']+arm,'T2_plus_armatus_core':['CCAH0020']+arm,'T4_T5_PL_references':['CCAH0030','CCAH0031',one('AY461363.'),one('AY819731.'),one('AM410659.')],'T6_OF1':['CCAH0166',one('QB175393.')],'T7_komarekii':['CCAH0177',one('AY458655.'),one('AY461359.')],'fragilis_plus_intermedius_references':[frag]+inter}
out=[]
for group,ns in groups.items():
    target=set(ns)
    for key in trees:
        candidates=[r for r in edge[key] if target<=r['tips']]
        r=min(candidates,key=lambda r:(len(r['tips']),tuple(sorted(r['tips']))))
        exactproject=[r2 for r2 in edge[key] if (r2['tips']&common)==target]
        projected=r['tips']&common
        sup=r['support'];v=[float(x) for x in sup.split('/')] if sup and '/' in sup else []
        out.append({'group':group,'tree':key,'defining_tips':sorted(target),'minimal_raw_edge_tipset':sorted(r['tips']),'raw_tip_count':len(r['tips']),'minimal_common52_edge_tipset':sorted(projected),'common52_tip_count':len(projected),'extra_common52_tips':sorted(projected-target),'exact_raw_tipset':r['tips']==target,'exact_common52_tipset':projected==target,'exact_common52_edge_exists':bool(exactproject),'support_SHaLRT_UFBoot':sup,'edge_length':r['edge_length'],'weak_by_one_or_both_common_thresholds80_95':bool(v and(v[0]<80 or v[1]<95)),'support_is_not_transferred_to_unobserved_exact_group':True})
def canon(s):
    c=common-s
    return tuple(sorted(min([s,c],key=lambda x:(len(x),tuple(sorted(x))))))
split={}
for key in trees:
    d={}
    for r in edge[key]:
        side=r['tips']&common
        if not 1<len(side)<len(common)-1:continue
        cp=canon(side);d.setdefault(cp,[]).append({'support':r['support'],'edge_length':r['edge_length'],'source_raw_tipset':sorted(r['tips'])})
    split[key]=d
a,b=set(split['original53']),set(split['withoutPZ52'])
stats={'comparison_basis':'Unrooted edge splits projected onto identical52-tip common set; original53 support retained with rawtipset metadata. Projection is only comparison bookkeeping, not a sensitivity rerun.','original_projected_nontrivial_splits':len(a),'fresh52_nontrivial_splits':len(b),'shared_nontrivial_splits':len(a&b),'original_only':len(a-b),'new_only':len(b-a),'symmetric_difference_unweighted_RF':len(a^b),'zero_length_resolutions_included':True,'no_bootstrap_probability_transfer':True}
changed=[]
for kind,ss,key in [('original_only',a-b,'original53'),('new_only',b-a,'withoutPZ52')]:
    for s in sorted(ss):changed.append({'change':kind,'canonical_common52_tipset':list(s),'original_edge_records':split[key][s]})
report={'status':'FRESH_52x240_RUN_COMPLETE_AND_COMPARED','utc':datetime.datetime.now(datetime.timezone.utc).isoformat(),'original_tree_sha256':sha(original),'fresh_tree_sha256':sha(new),'tipset_comparison':stats,'groups':out,'changed_splits':changed,'caution':'Deep and near-zero-edge rearrangements may reflect low information/search variation; single deletion sensitivity is not a species-delimitation or AU test.'}
(O/'TREE_COMPARISON.json').write_text(json.dumps(report,ensure_ascii=False,indent=2),encoding='utf-8')
cols=list(out[0])
with (O/'TREE_COMPARISON_GROUPS.tsv').open('w',encoding='utf-8',newline='') as f:
    w=csv.DictWriter(f,fieldnames=cols,delimiter='\t');w.writeheader();w.writerows({k:';'.join(v) if isinstance(v,list) else v for k,v in r.items()} for r in out)

# Recover UPA only from existing outputs, without any additional biological run.
up=[]
for marker in ['UPA23S','UPA23S_all3ACGT']:
    p=S/f'Phylogeny_Current/ML/{marker}/{marker}_ML.treefile';t=Phylo.read(p,'newick');alltips={c.name for c in t.get_terminals()};ee=edges(t,alltips)
    pids=[n for n in alltips if n.startswith('NC_066651.') or n.startswith('PV295633.')]
    for label,targets in [('CCAH0020_CCAH0177',['CCAH0020','CCAH0177']),('local3',['CCAH0020','CCAH0026','CCAH0177']),('CCAH0026_with_abundans_spinosus',['CCAH0026']+pids),('Desmodesmus_context_and_local3',['CCAH0020','CCAH0026','CCAH0177']+pids)]:
        target=set(targets);r=min([r for r in ee if target<=r['tips']],key=lambda r:(len(r['tips']),tuple(sorted(r['tips']))))
        up.append({'analysis':marker,'columns':300 if marker=='UPA23S' else 288,'group':label,'targets':sorted(target),'minimal_edge_tipset':sorted(r['tips']),'exact_group_edge':r['tips']==target,'exact_group_support_SHaLRT_UFBoot':r['support'] if r['tips']==target else None,'support_of_minimal_containing_edge_SHaLRT_UFBoot':r['support'],'tree_path':str(p.relative_to(O.parent)),'tree_sha256':sha(p)})
(O/'UPA_EXISTING_EVIDENCE.json').write_text(json.dumps({'rows':up,'species_claim_ceiling':'Only three local representatives and four plastome contexts. T2-T7 pair moderately supported in both matrices; deeper topology changes. Not independent species-level confirmation; no mossT4/T5 UPA examined.','A5_methods_candidate':'Leaf sample A5 was collected from Tamarindus indica at Dan Xay on 12 February 2025. The source strain list records isolation on 8 April 2025 and lists W-Mel for A5/C1, A5/C2, A5/C4 and A5/C7; the collection registry separately records BBM as the maintenance medium.','A5_scope':'Do not substitute BBM for the recorded isolation/culture-medium field; exact isolation method is not established solely by that medium entry. Leaf coordinates remain unverified.'},ensure_ascii=False,indent=2),encoding='utf-8')
print(json.dumps({'stats':stats,'groups':[{'group':r['group'],'tree':r['tree'],'n':r['raw_tip_count'],'exact':r['exact_raw_tipset'],'common_exact':r['exact_common52_tipset'],'support':r['support_SHaLRT_UFBoot']} for r in out],'UPA':up},ensure_ascii=False))
```
