## Supplementary data: Excel tables, sequences and reproducibility files for "Phylogeny and taxonomic affinities of *Desmodesmus* (Chlorophyceae) from moss and leaf samples in the Can Gio mangrove landscape, Vietnam": run_pz_sensitivity_linux.py

```
from pathlib import Path
import sys,os,json,time,hashlib,subprocess,fcntl,datetime
O=Path(__file__).resolve().parent
def now():return datetime.datetime.now(datetime.timezone.utc).isoformat()
def save(name,d):
    (O/name).write_text(json.dumps(d,ensure_ascii=False,indent=2))
def sha(p):return hashlib.sha256(p.read_bytes()).hexdigest()
R=Path('/opt/bai11/micromamba/envs/profiling/bin/iqtree3')
I=O/'ITS2_without_PZ661814_52x240.fasta'
prep=json.loads((O/'INPUT_PREPARATION.json').read_text())
assert R.is_file() and sha(R)=='47c31055c46b3e5070841781a7f04b7c65888b3313735fd605ccf4d543ed408f'
assert sha(I)==prep['input_sha256']
mem={a:int(b.split()[0]) for a,b in (s.split(':',1) for s in Path('/proc/meminfo').read_text().splitlines())}
assert mem['MemAvailable']>=2*1024*1024,'WSL_RAM_HEADROOM_BELOW_2GIB'
conflicts=[]
for p in Path('/proc').iterdir():
    if not p.name.isdigit():continue
    try:
        cmd=(p/'cmdline').read_bytes().replace(b'\0',b' ').decode('utf-8','replace')
        if any(s in cmd.lower() for s in ['iqtree','rnafold','mlocarna','spades','blastp','blastn','mmseq','bowtie','minimap','fastp','controller']):
            if 'run_pz_sensitivity_linux.py' not in cmd and 'preflight_linux_probe.py' not in cmd:conflicts.append({'pid':p.name,'cmd':cmd})
    except (FileNotFoundError,PermissionError):pass
assert not conflicts,conflicts
lease_file=(O/'B19_PZ_2THREADS.lock').open('a+')
fcntl.flock(lease_file,fcntl.LOCK_EX|fcntl.LOCK_NB)
lease={'status':'HELD','owner':'B19_PZ_SENSITIVITY_20261208','pid':os.getpid(),'threads':2,'memory_available_kB':mem['MemAvailable'],'started_utc':now(),'scope':'Exactly one fresh52x240 ML search; no AU; no model selection; no source modifications','runtime_sha256':sha(R),'input_sha256':sha(I)}
save('ACTIVE_LEASE.json',lease)
with (O/'RUN_STARTED.json').open('x') as f:json.dump(lease,f,indent=2)
cmd=[str(R),'-s',str(I),'-m','TIM2+G4','-B','1000','--alrt','1000','--bnni','-o','KT778100.1_Tetradesmus_lagerheimii_1221_1','-T','2','--seed','29030','--prefix',str(O/'ITS2_without_PZ661814_ML')]
save('COMMAND.json',{'utc':now(),'argv':cmd,'environment_overrides':{'OMP_NUM_THREADS':'2','OPENBLAS_NUM_THREADS':'1','MKL_NUM_THREADS':'1'},'fresh_search_default_start':True,'original_final_run_had_specific_free_start_tree':True})
env=os.environ.copy();env.update(OMP_NUM_THREADS='2',OPENBLAS_NUM_THREADS='1',MKL_NUM_THREADS='1')
start=time.monotonic();exitcode=None
try:
    with (O/'IQTREE_STDOUT.log').open('w') as so,(O/'IQTREE_STDERR.log').open('w') as se:
        p=subprocess.Popen(cmd,stdout=so,stderr=se,env=env,cwd=O)
        lease['iqtree_pid']=p.pid;save('ACTIVE_LEASE.json',lease)
        try:exitcode=p.wait(timeout=900)
        except subprocess.TimeoutExpired:
            p.terminate()
            try:p.wait(timeout=10)
            except subprocess.TimeoutExpired:p.kill();p.wait()
            exitcode=p.returncode
            raise RuntimeError('OWNED_JOB_TIME_CAP_900S')
    status='COMPLETE' if exitcode==0 else 'FAILED'
    save('EXECUTION_RECEIPT.json',{'status':status,'returncode':exitcode,'finished_utc':now(),'elapsed_seconds':time.monotonic()-start,'argv':cmd,'runtime_sha256':sha(R),'input_sha256':sha(I),'fresh_tree_exists':(O/'ITS2_without_PZ661814_ML.treefile').is_file()})
finally:
    lease.update(status='RELEASED',released_utc=now(),returncode=exitcode,elapsed_seconds=time.monotonic()-start)
    save('ACTIVE_LEASE.json',lease);save('LEASE_RELEASE_RECEIPT.json',lease)
    fcntl.flock(lease_file,fcntl.LOCK_UN);lease_file.close()
print(json.dumps({'status':'COMPLETE' if exitcode==0 else 'FAILED','returncode':exitcode,'elapsed_seconds':time.monotonic()-start}))
```
