## Supplementary data: Excel tables, sequences and reproducibility files for "Phylogeny and taxonomic affinities of *Desmodesmus* (Chlorophyceae) from moss and leaf samples in the Can Gio mangrove landscape, Vietnam": READ_THIS_UPDATE.txt

Additional results already reported in the 8 December 2026 Phycologia manuscript.
No analyses were run while preparing this archive on 9 December 2026.
Primary ITS2: 53 taxa x 240 sites; primary tree retained. Sensitivity: PZ661814.1 removed, 52 taxa x the same 240 sites.
IQ-TREE 3.1.3; TIM2+G4 (reported TIM2+F+G4); seed 29030; 2 threads; 1000 SH-aLRT and 1000 ultrafast bootstrap replicates; --bnni.
The 52-taxon run used a fresh default starting-tree search. Differences cannot be attributed solely to taxon removal. No AU test was run on the 52-taxon matrix.
T2/GS2m: 97.6/90. Exact T3/fragilis pair: not recovered. Broader T3/fragilis/Hokuzan2/FR865703 group: 89.8/92. T6/OF1: 94.9/100. T7/komarekii: 94.4/100.
Original Supplementary Material 10 payloads are unchanged. Its earlier manifest covers the original payloads; MANIFEST_UPDATE.json covers this addition.
