## Supplementary figures and images for "Phylogeny and taxonomic affinities of *Desmodesmus* (Chlorophyceae) from moss and leaf samples in the Can Gio mangrove landscape, Vietnam"

### CCAH030_1_04.png

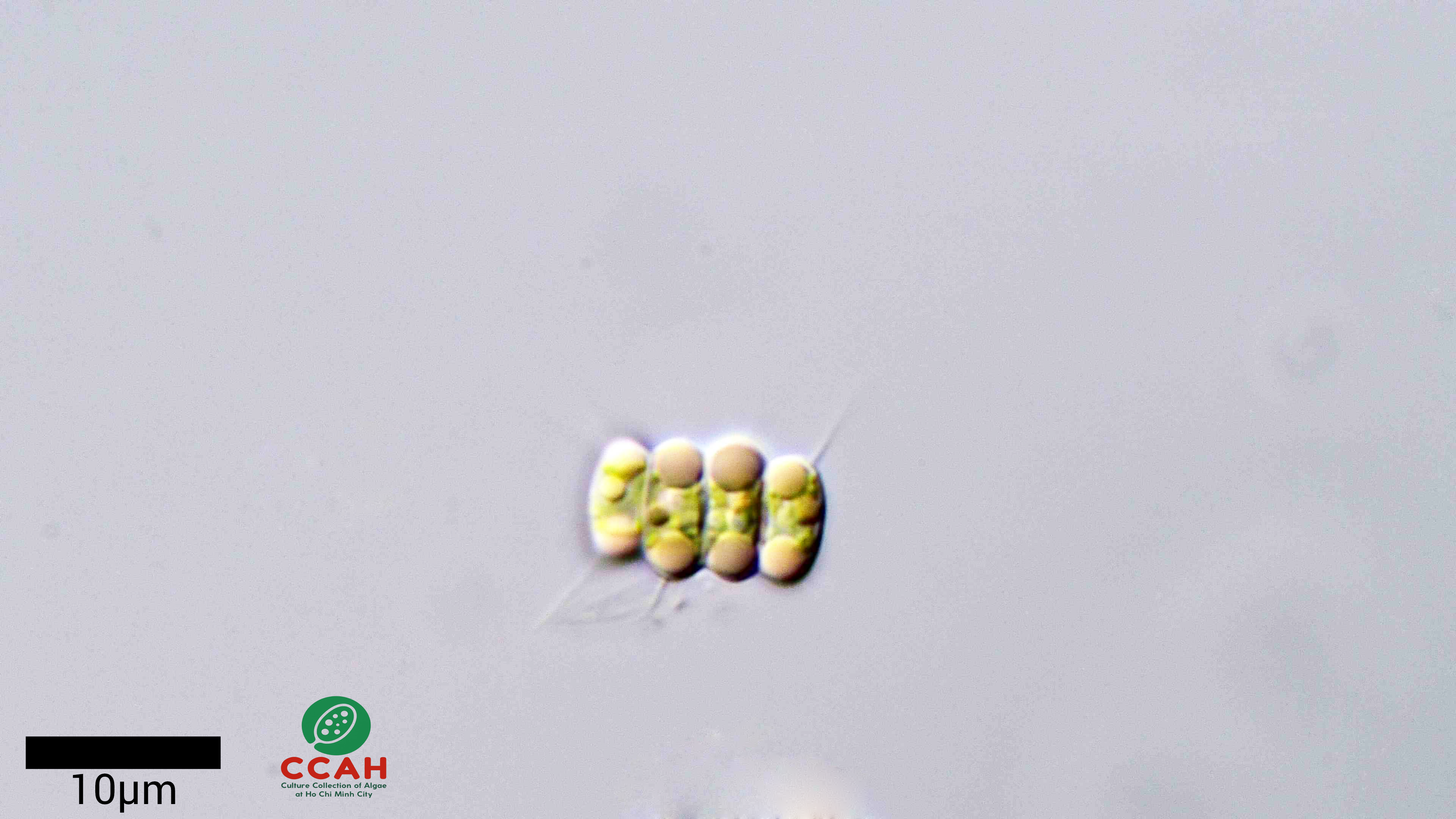

### CCAH030_1_05.png

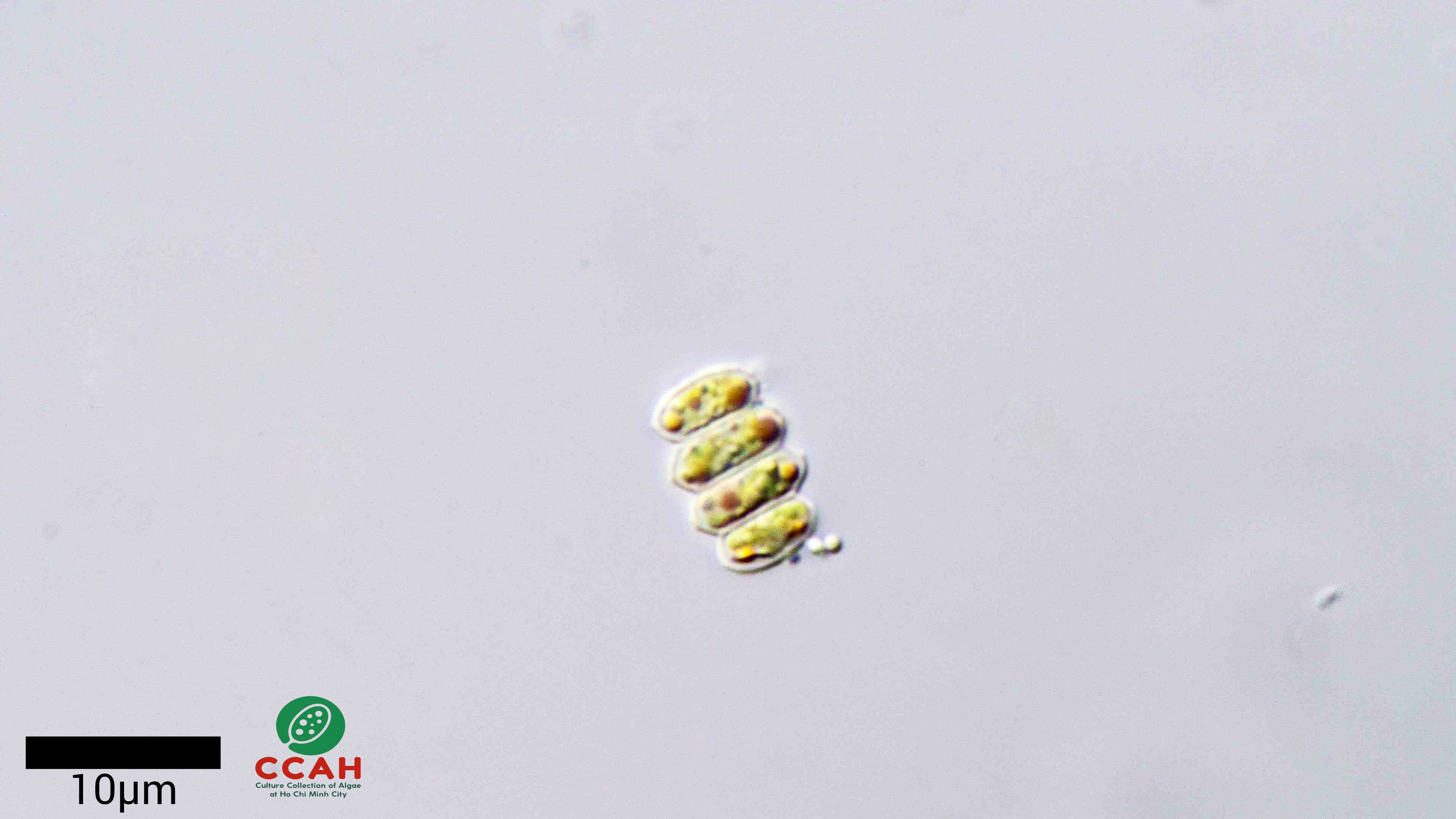

### CCAH031_1_01.png

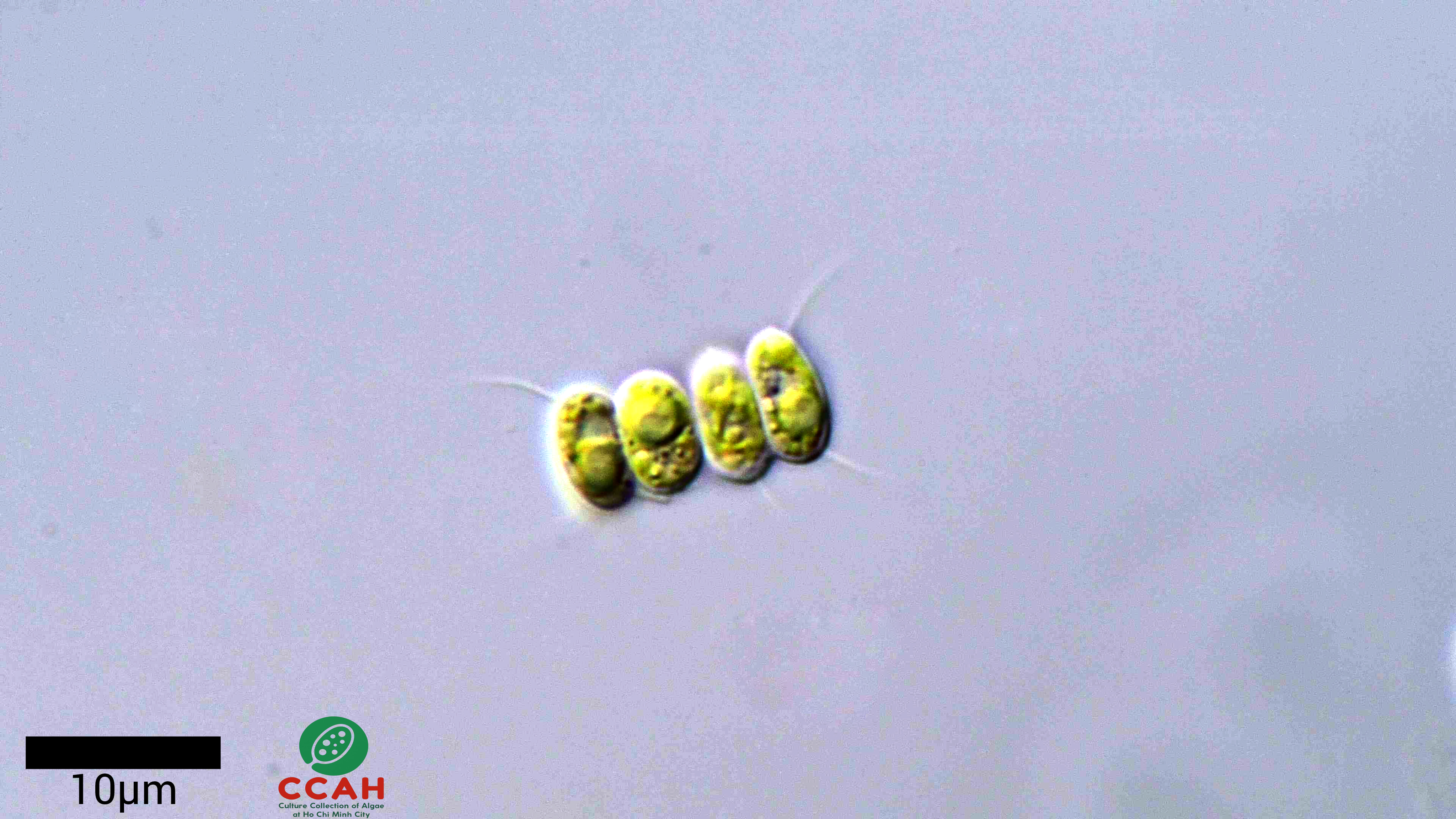

### CCAH031_1_02.png

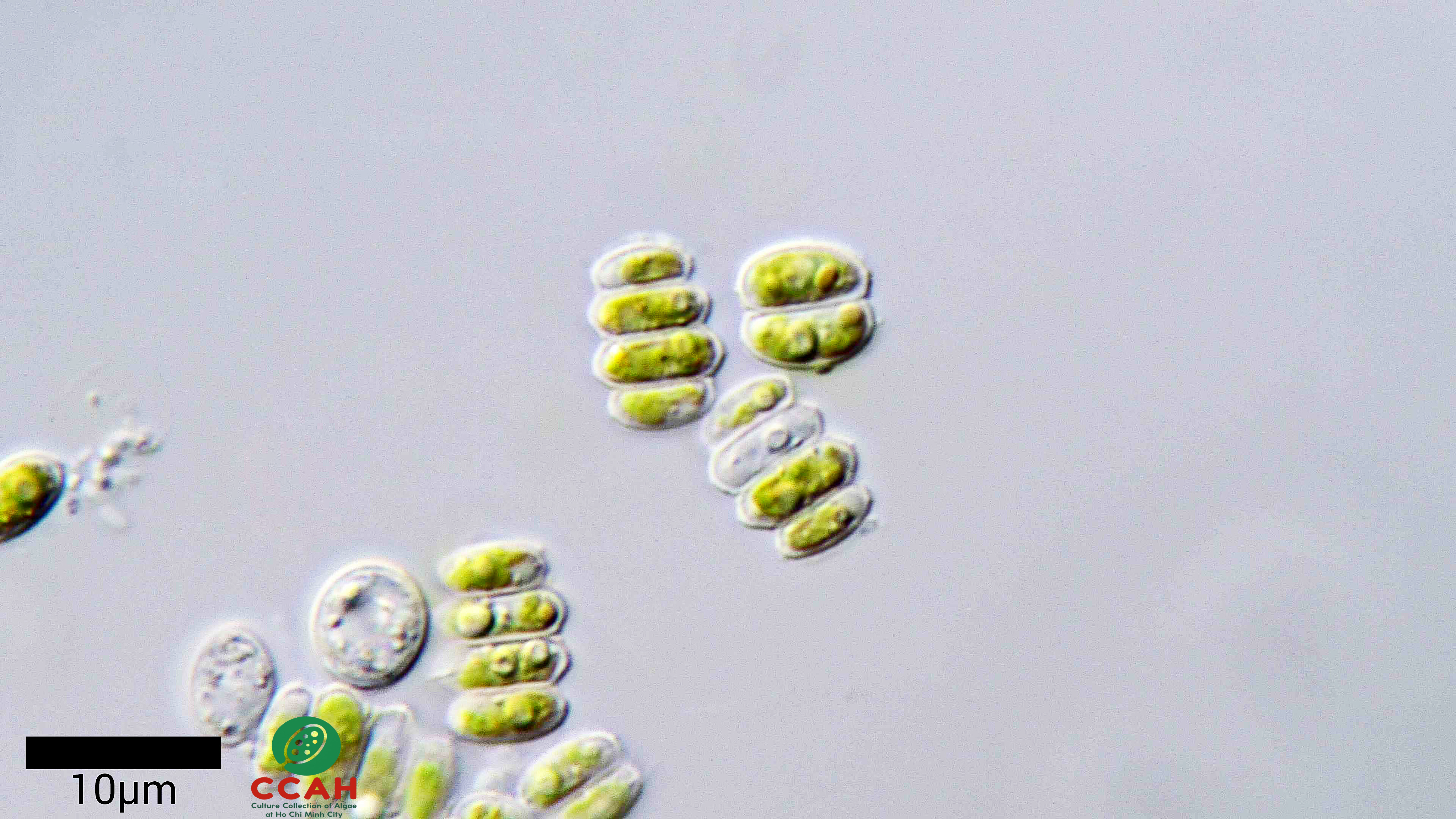

### CCAH033_1_13.jpg

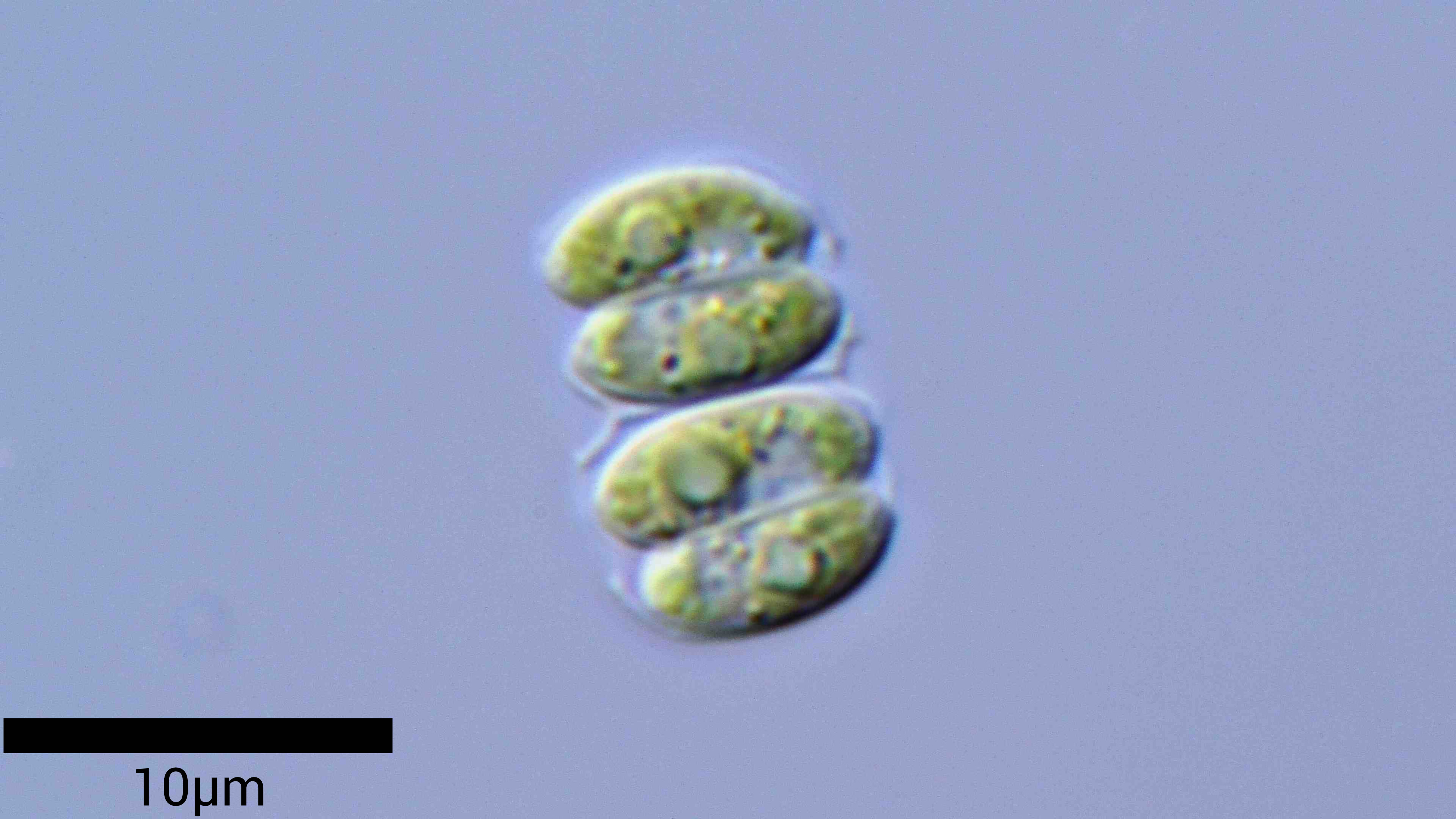

### CCAH033_1_21.jpg

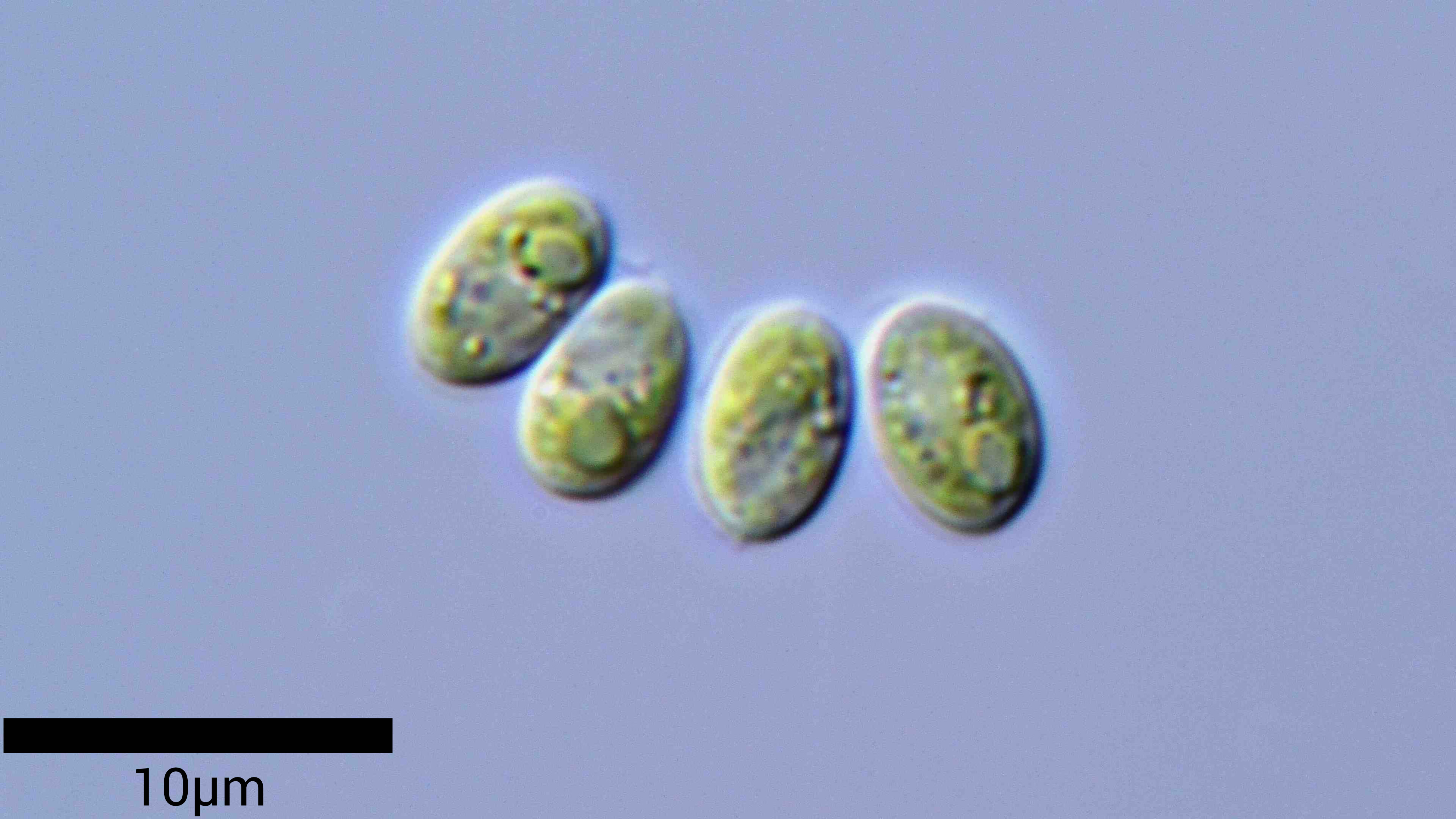

### CCAH033_1_22.png

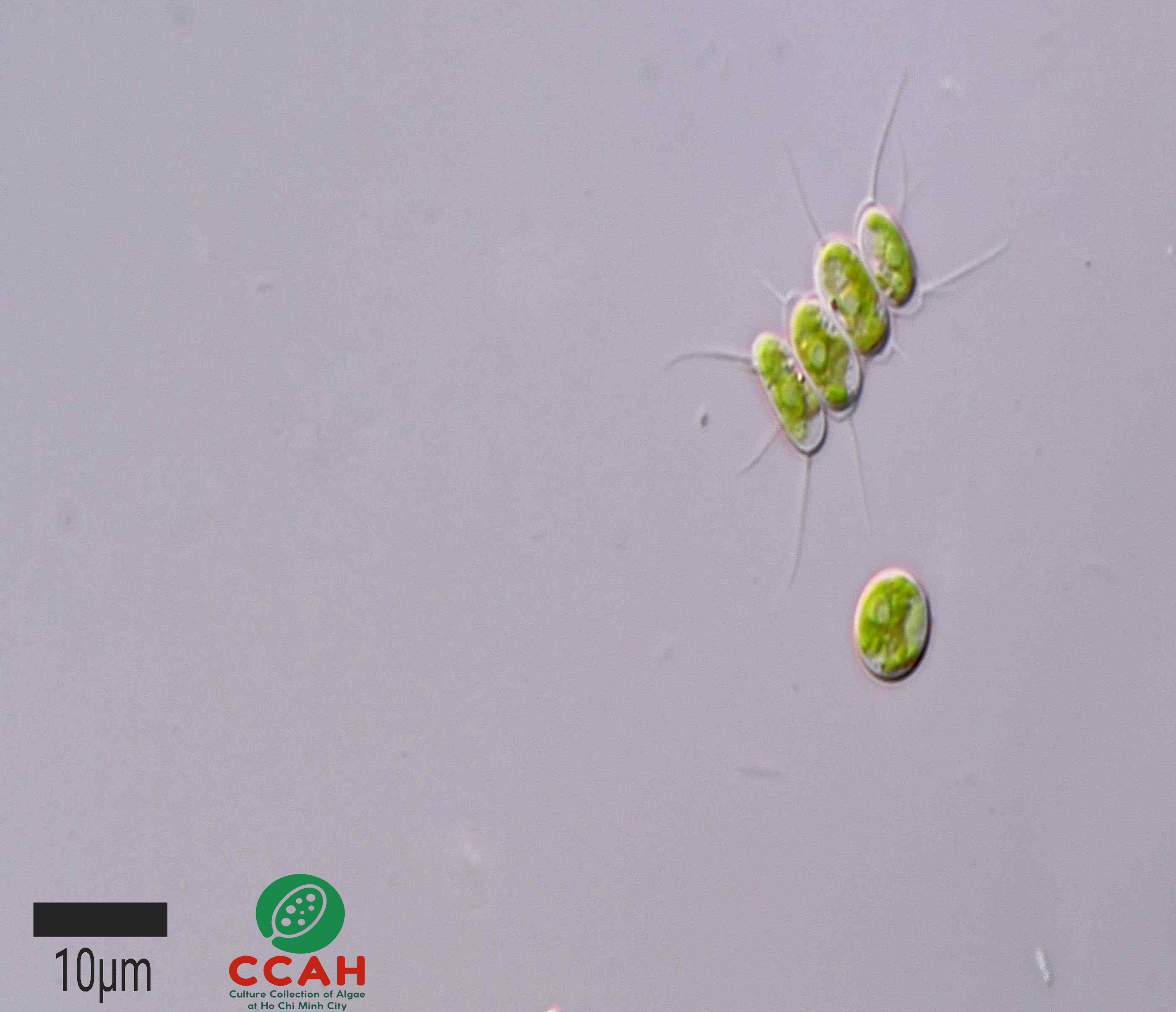

### CCAH034_1_012.png

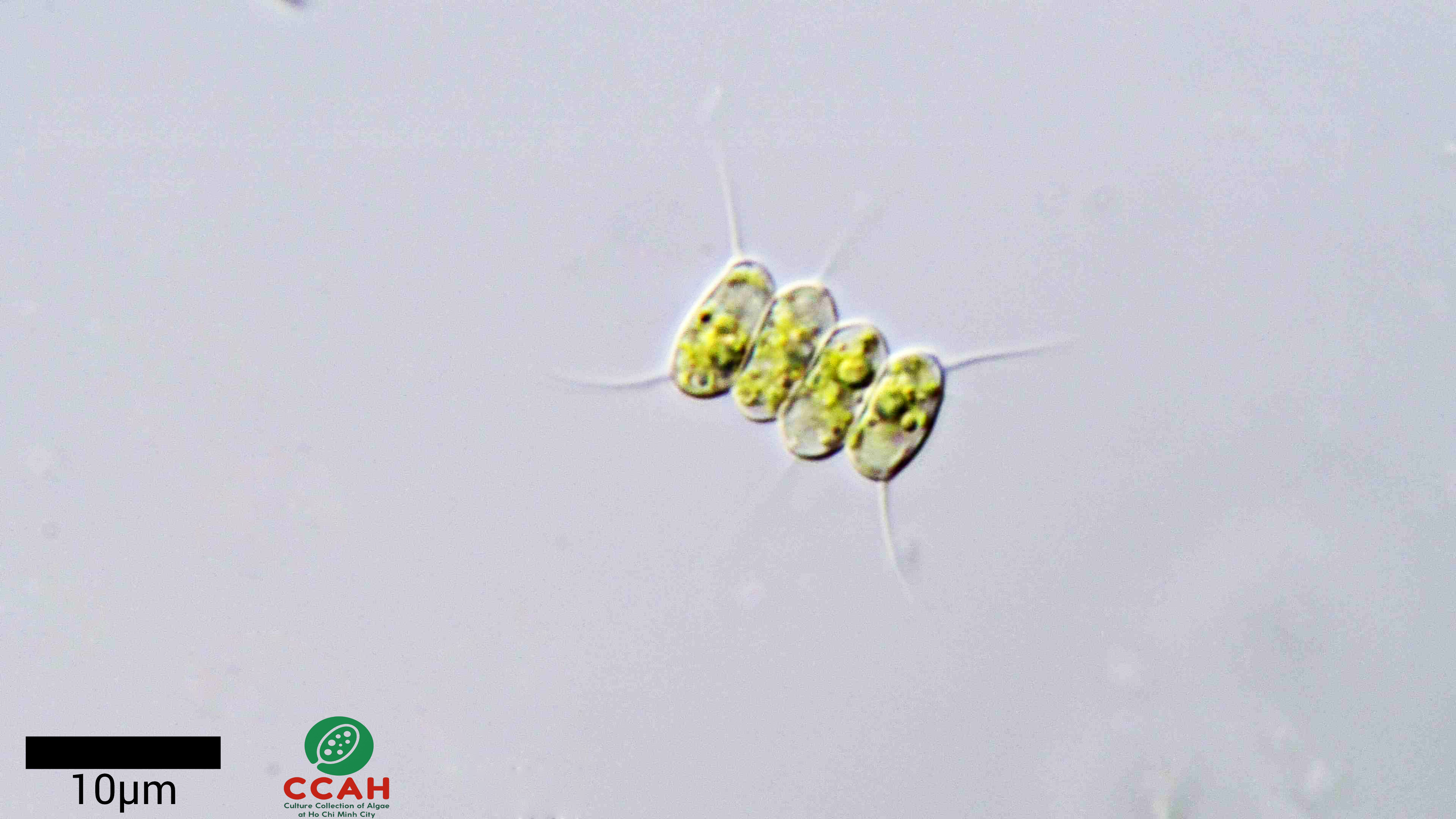

### CCAH166_1_011.png

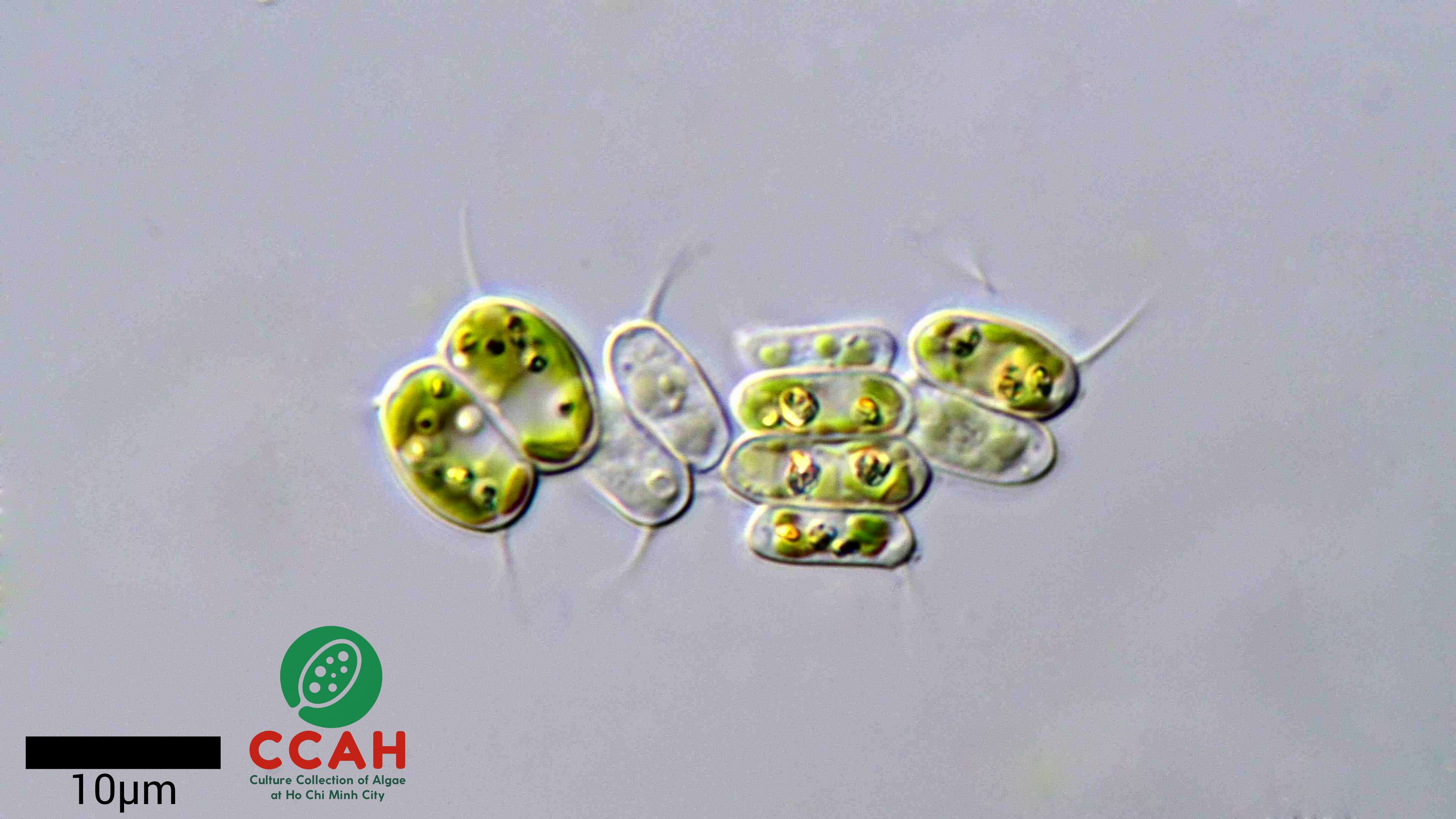

### CCAH166_1_011_axis_overlay_crop.png

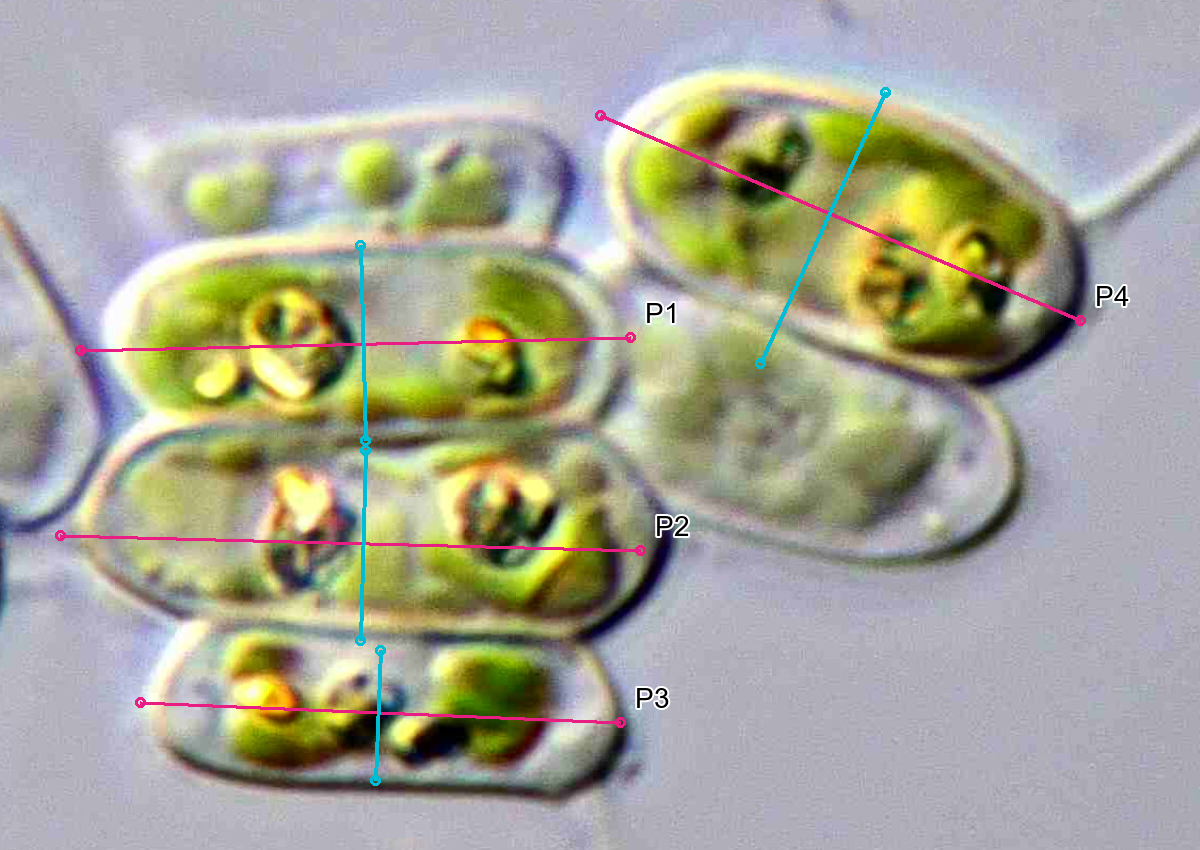

### CCAH166_1_011_axis_overlay_full.png

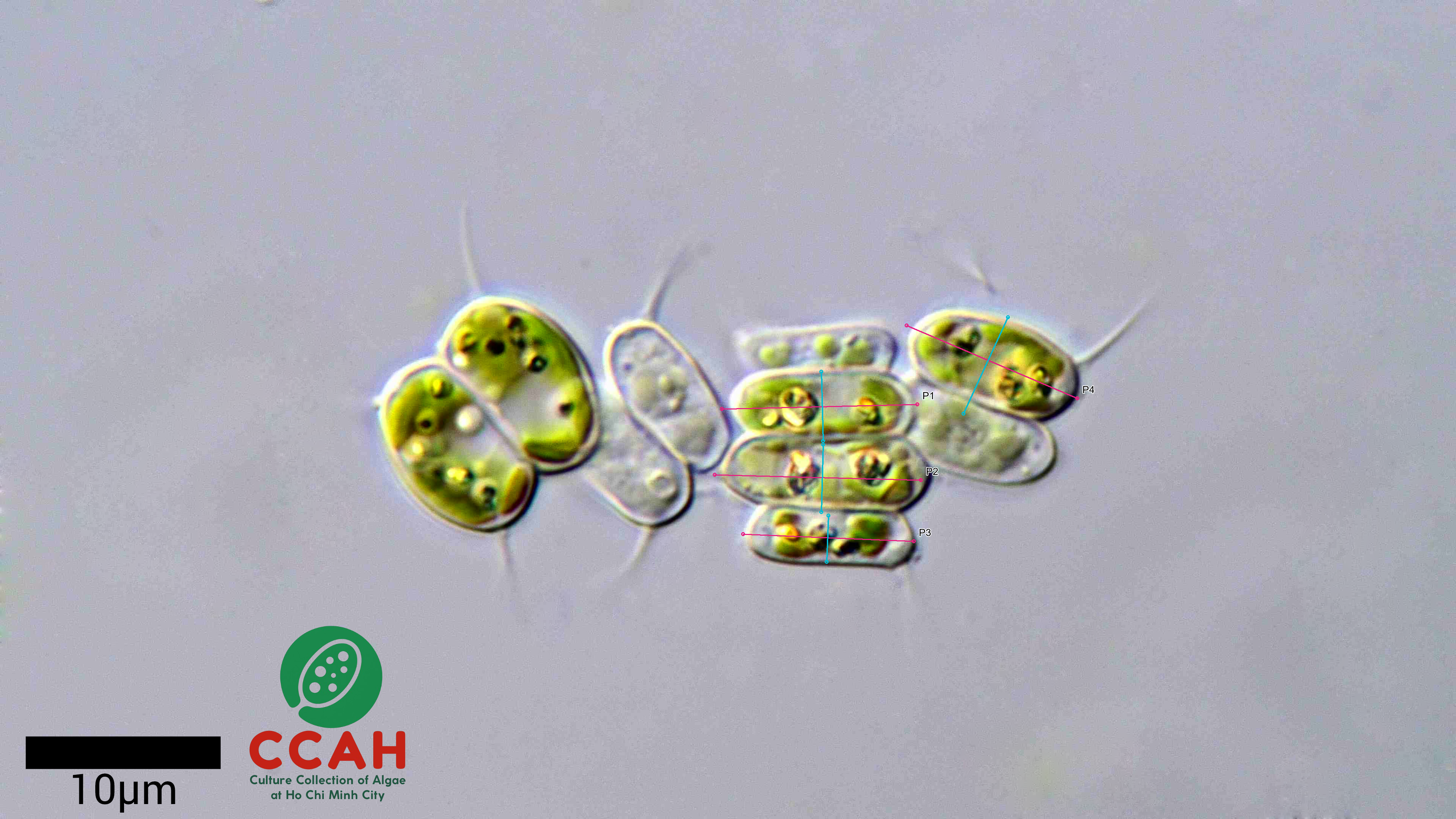

### CCAH177_1_004.jpg

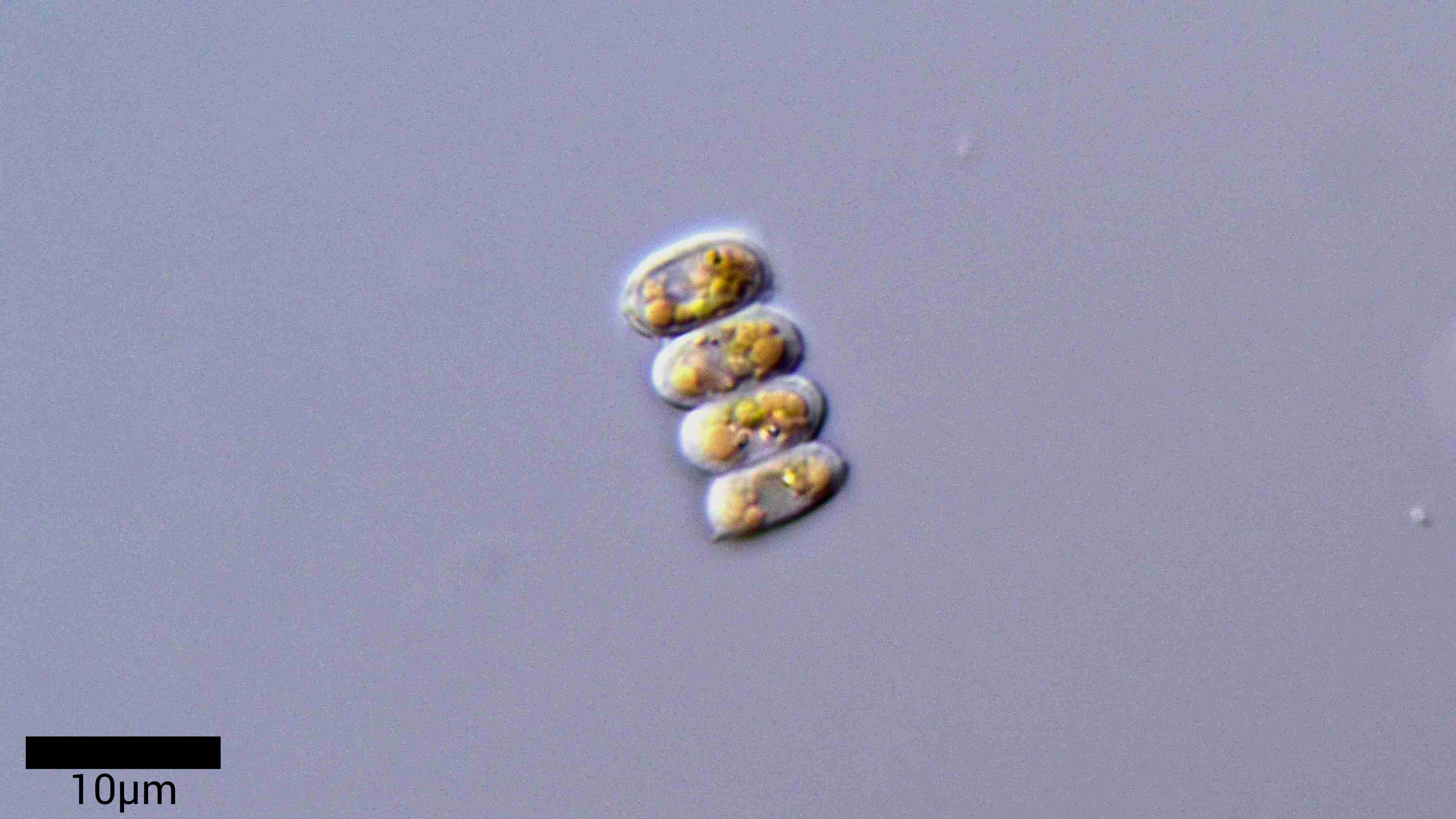

### CCAH177_1_004_C4_axis_overlay_crop.png

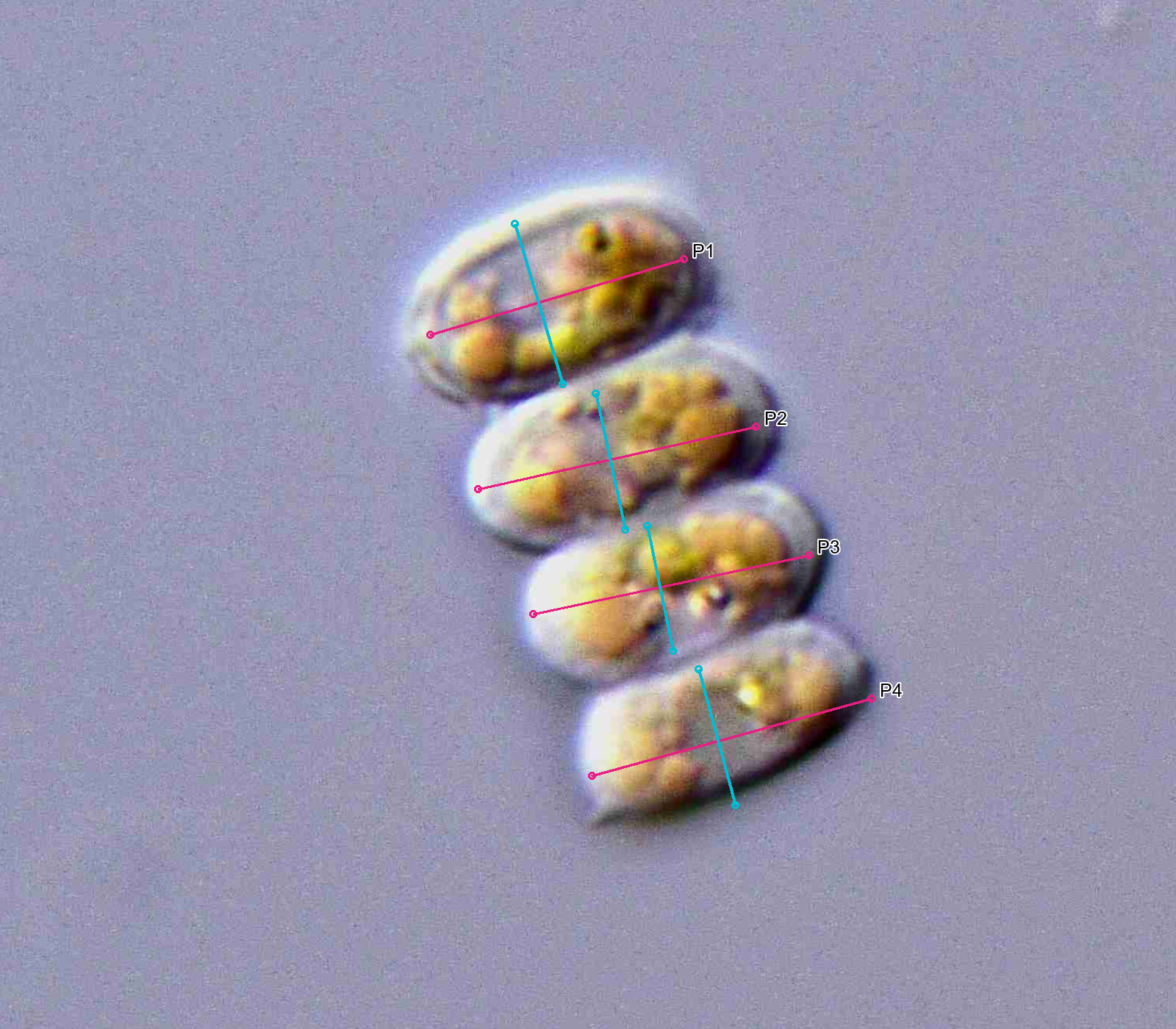

### CCAH177_1_004_C4_axis_overlay_full.png

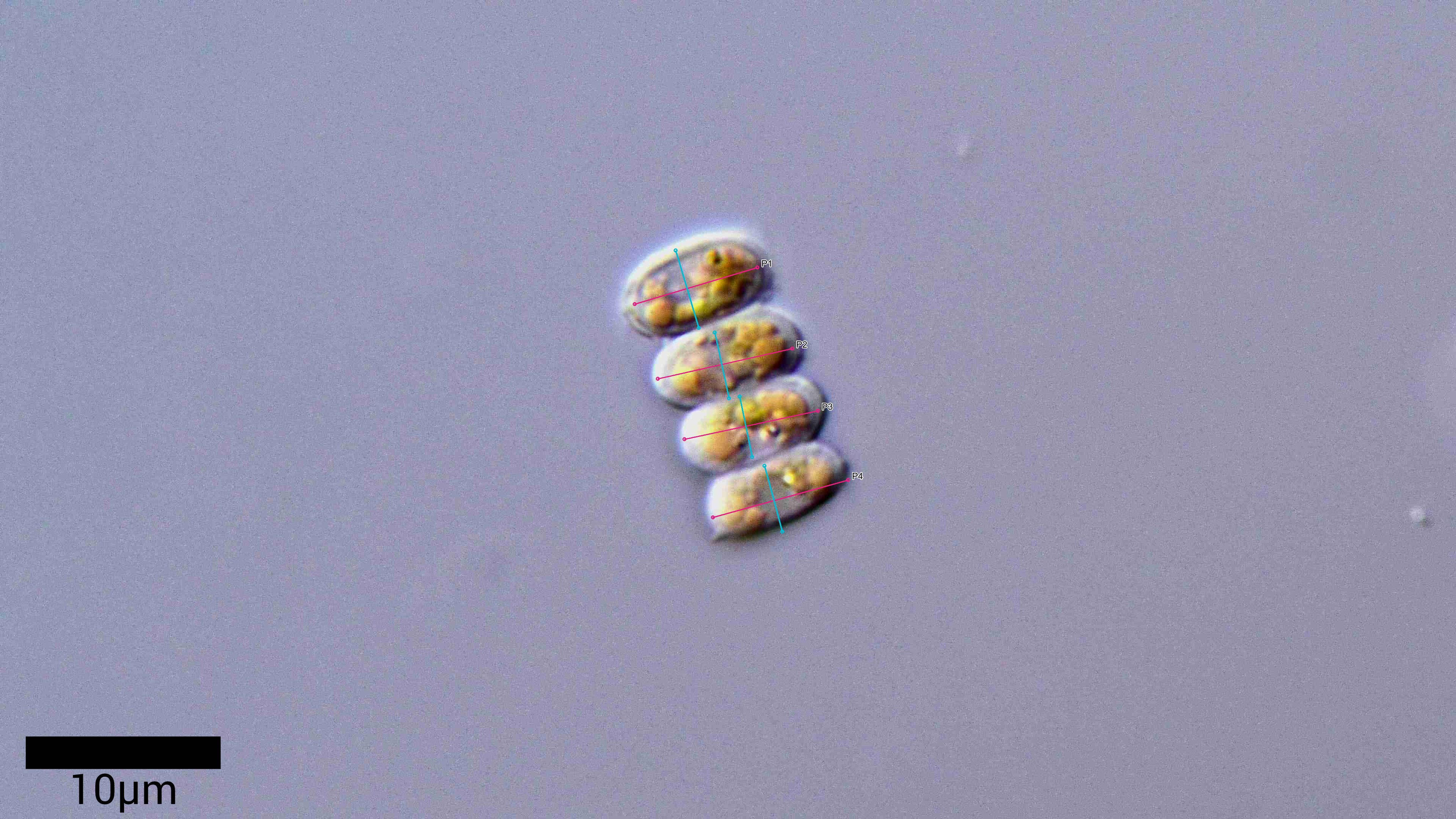

### CCAH177_1_004_source_scale.png

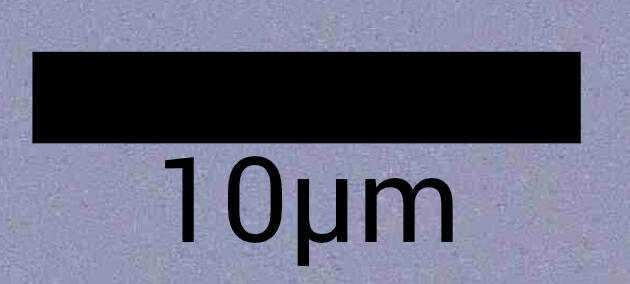

### CCAH177_1_024.jpg

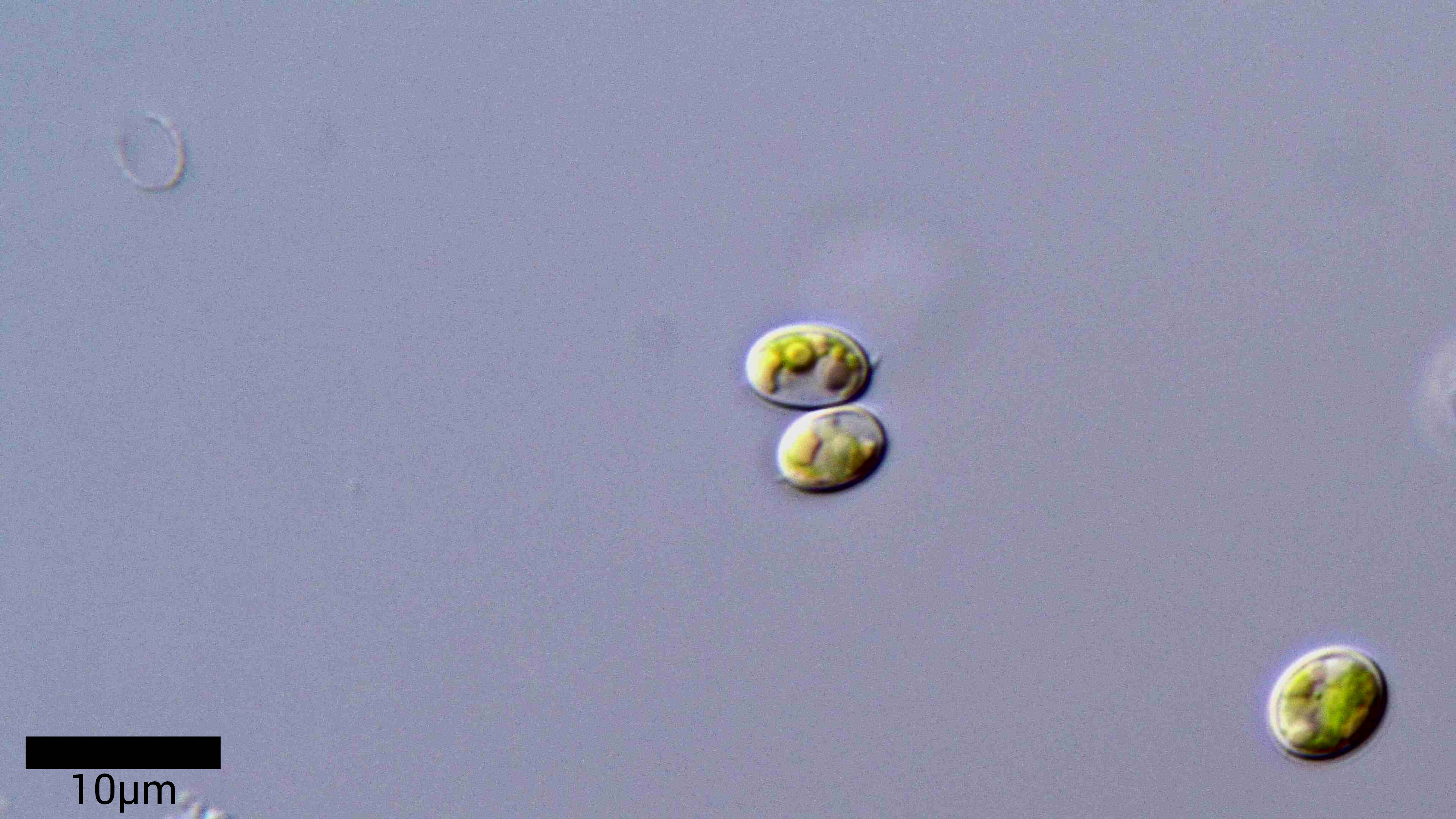

### CCAH178_1_001.jpg

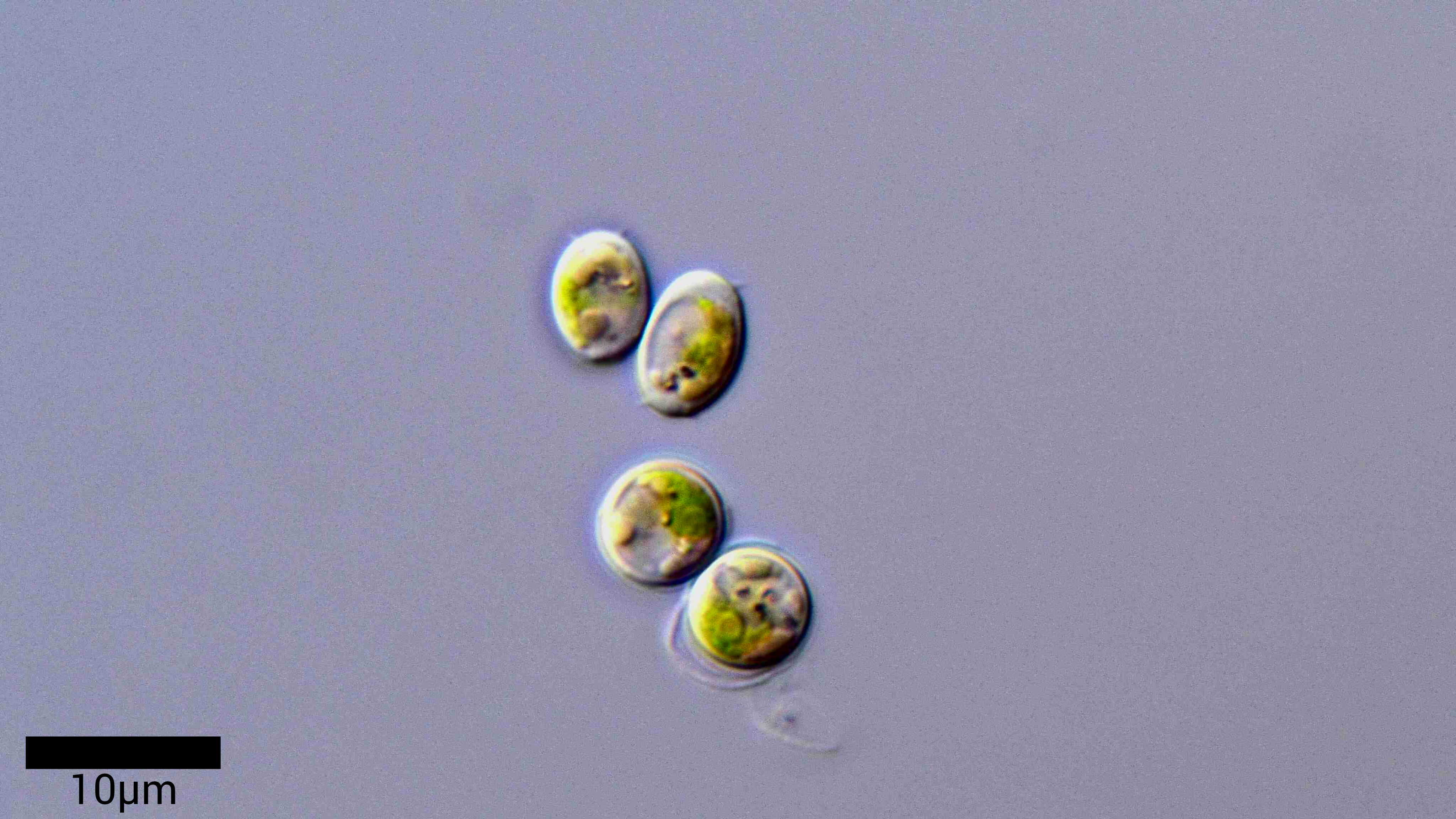

### CCAH178_1_004.jpg

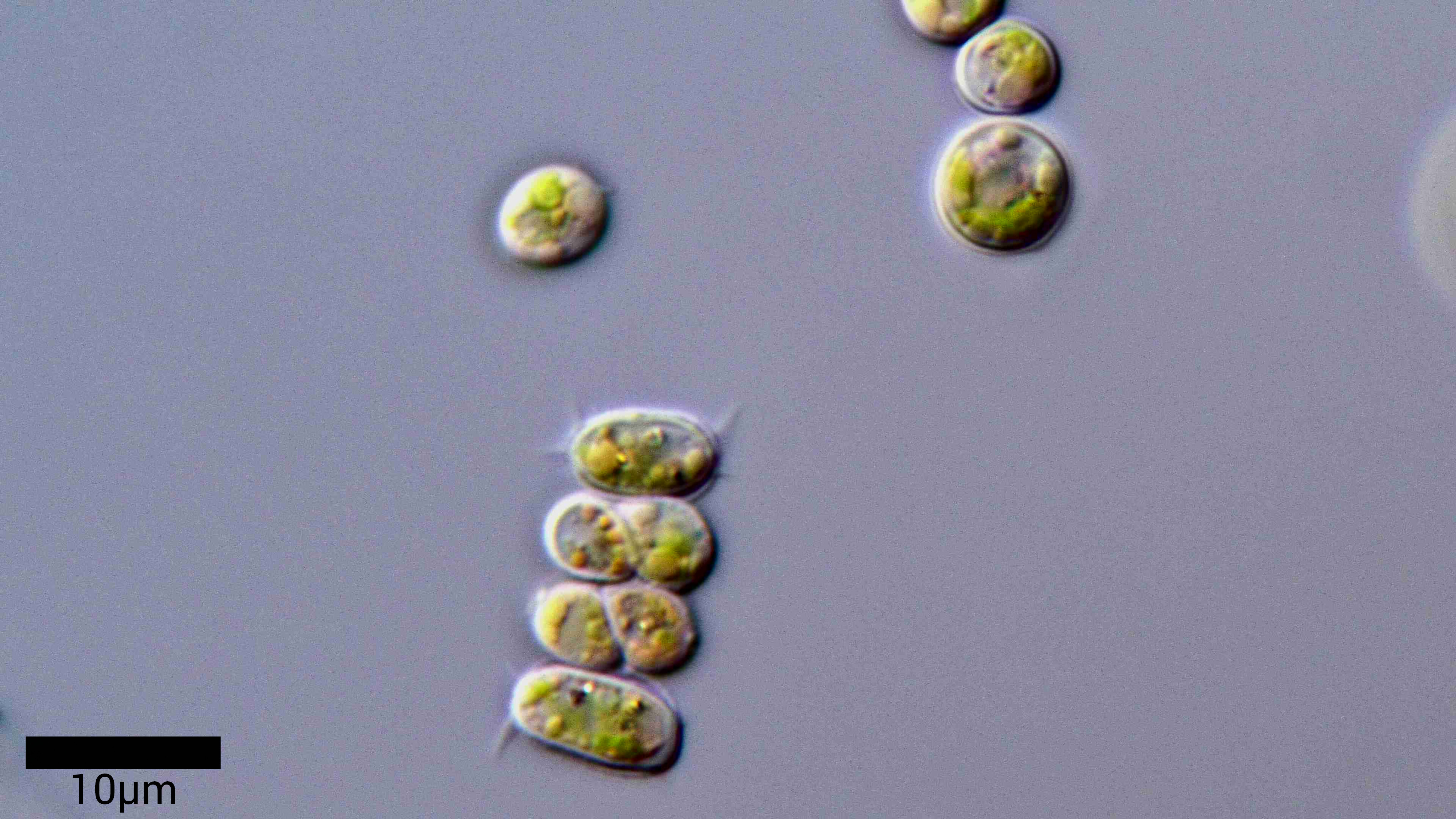

### CCAH178_1_004_C4_axis_overlay_crop.png

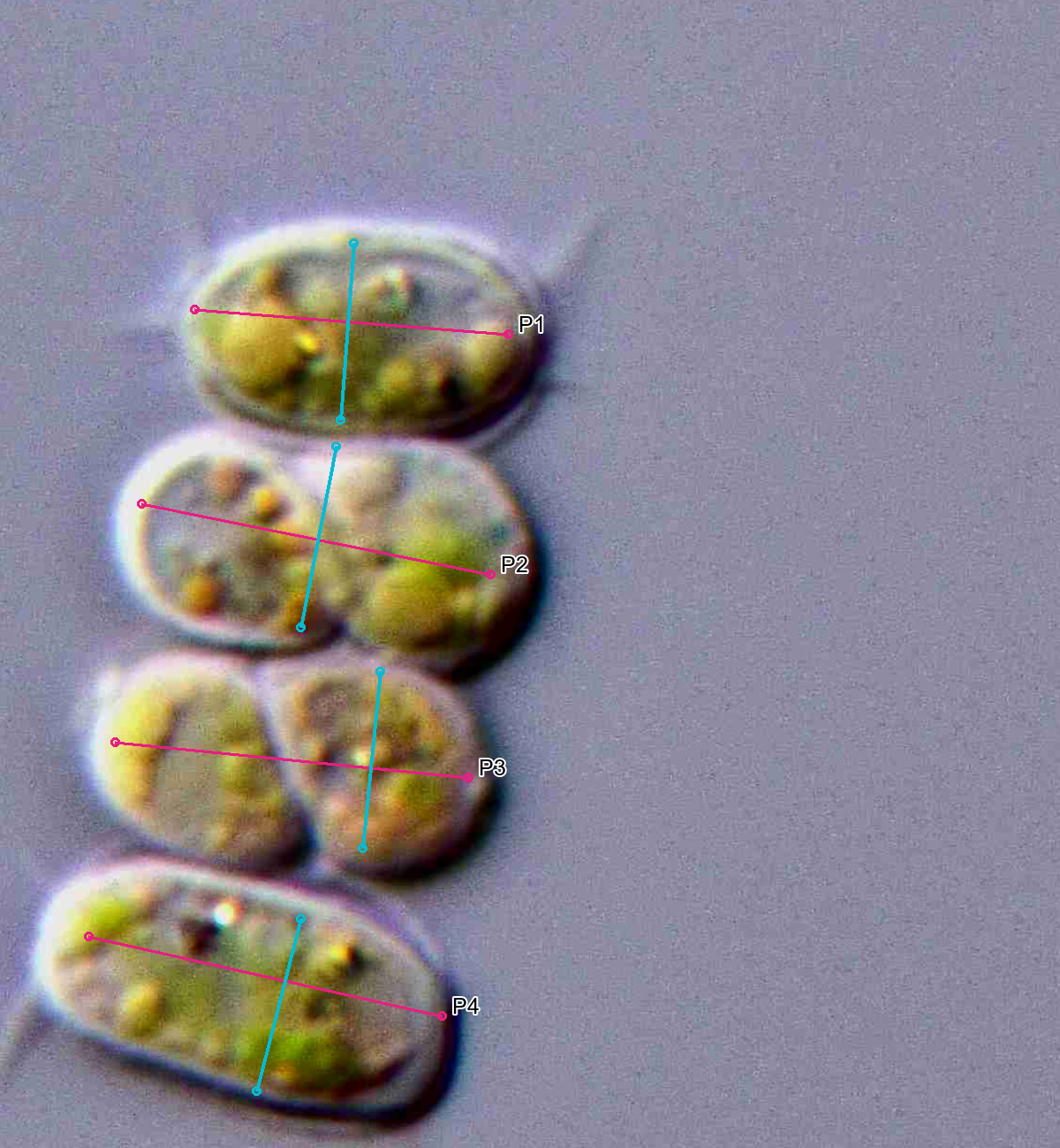

### CCAH178_1_004_C4_axis_overlay_full.png

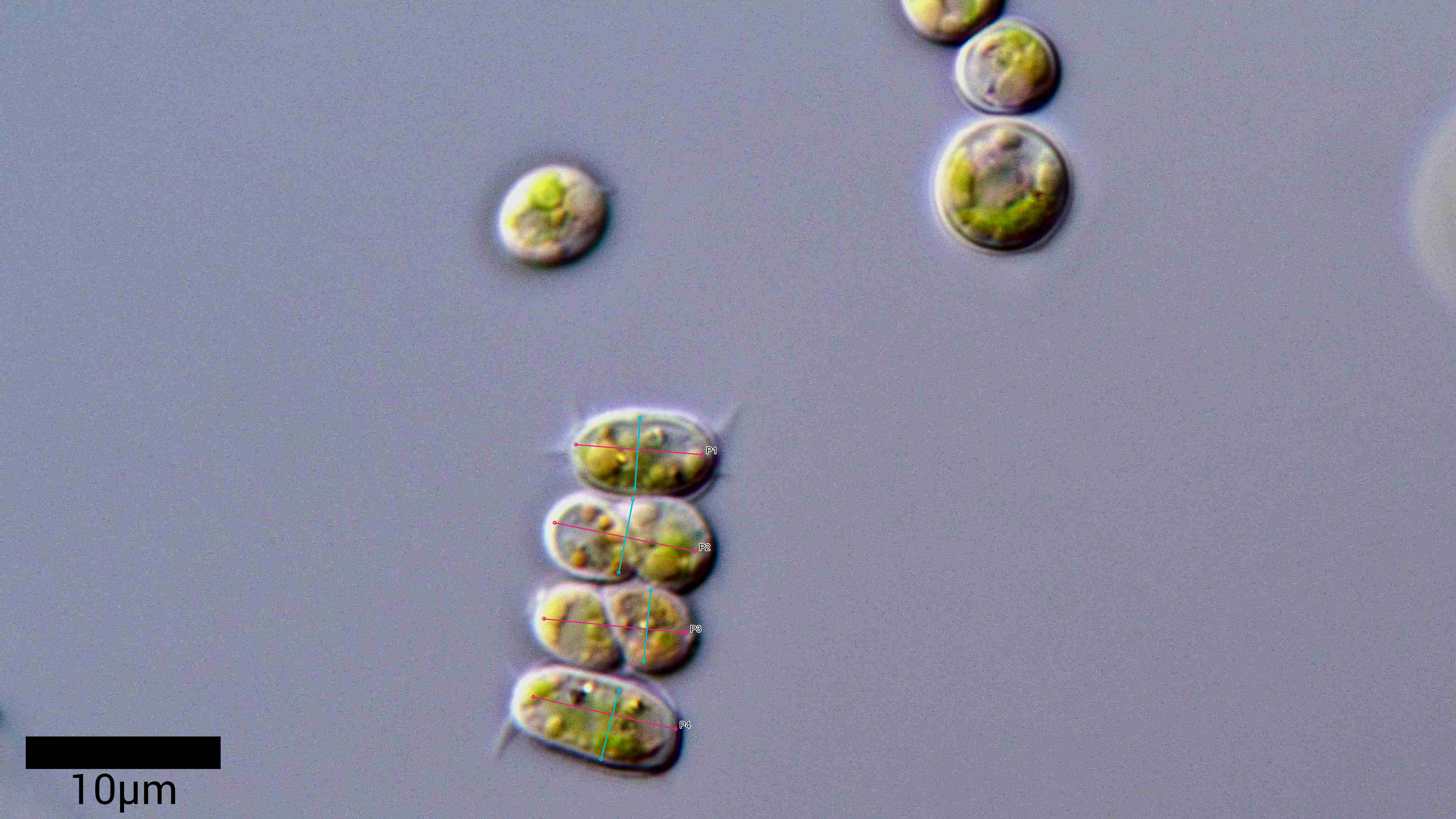

### CCAH178_1_004_source_scale.png

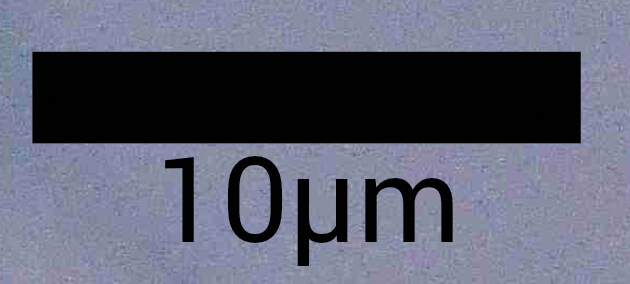

### CCAH179_1_001.jpg

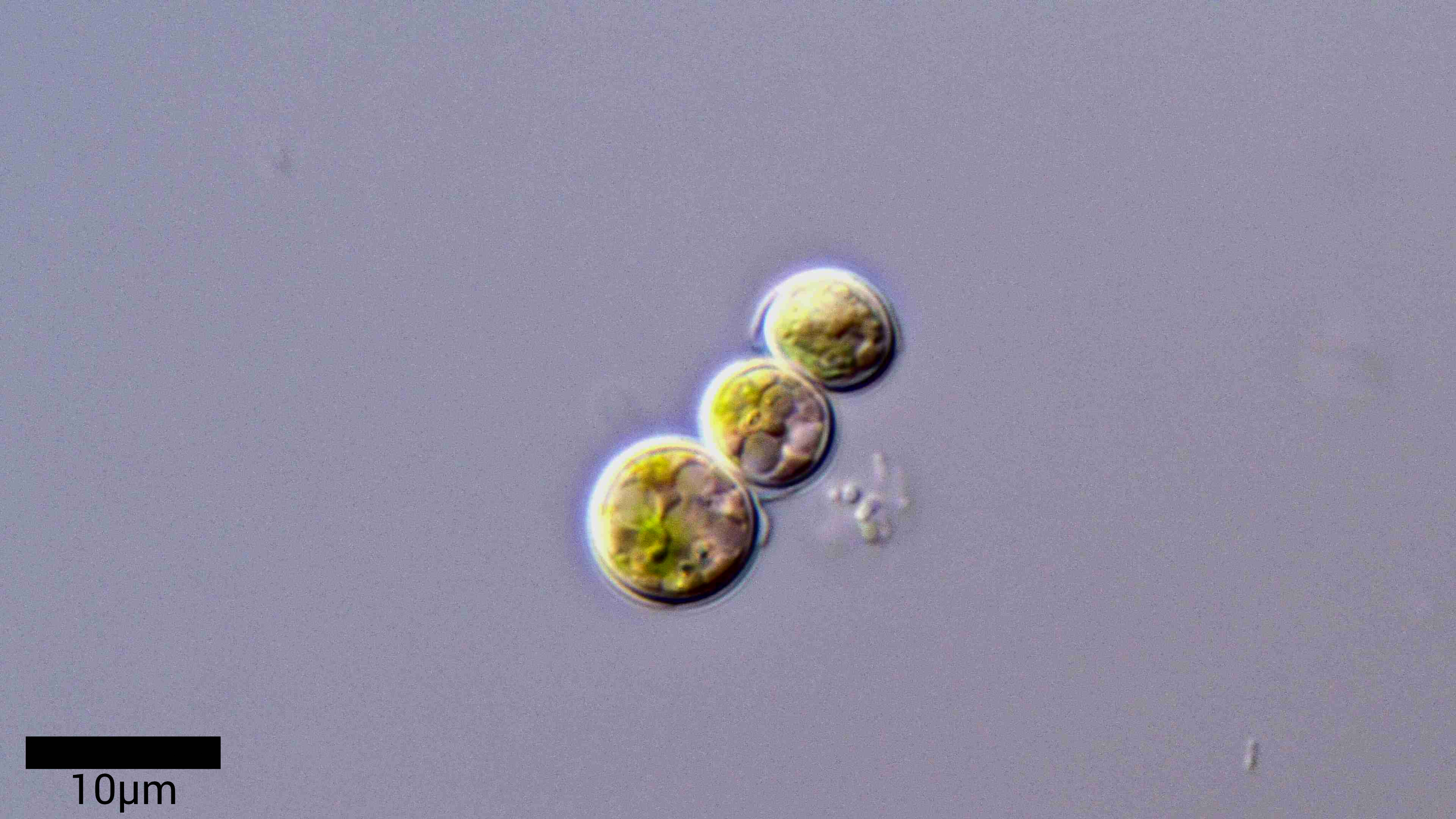

### CCAH179_1_010.jpg

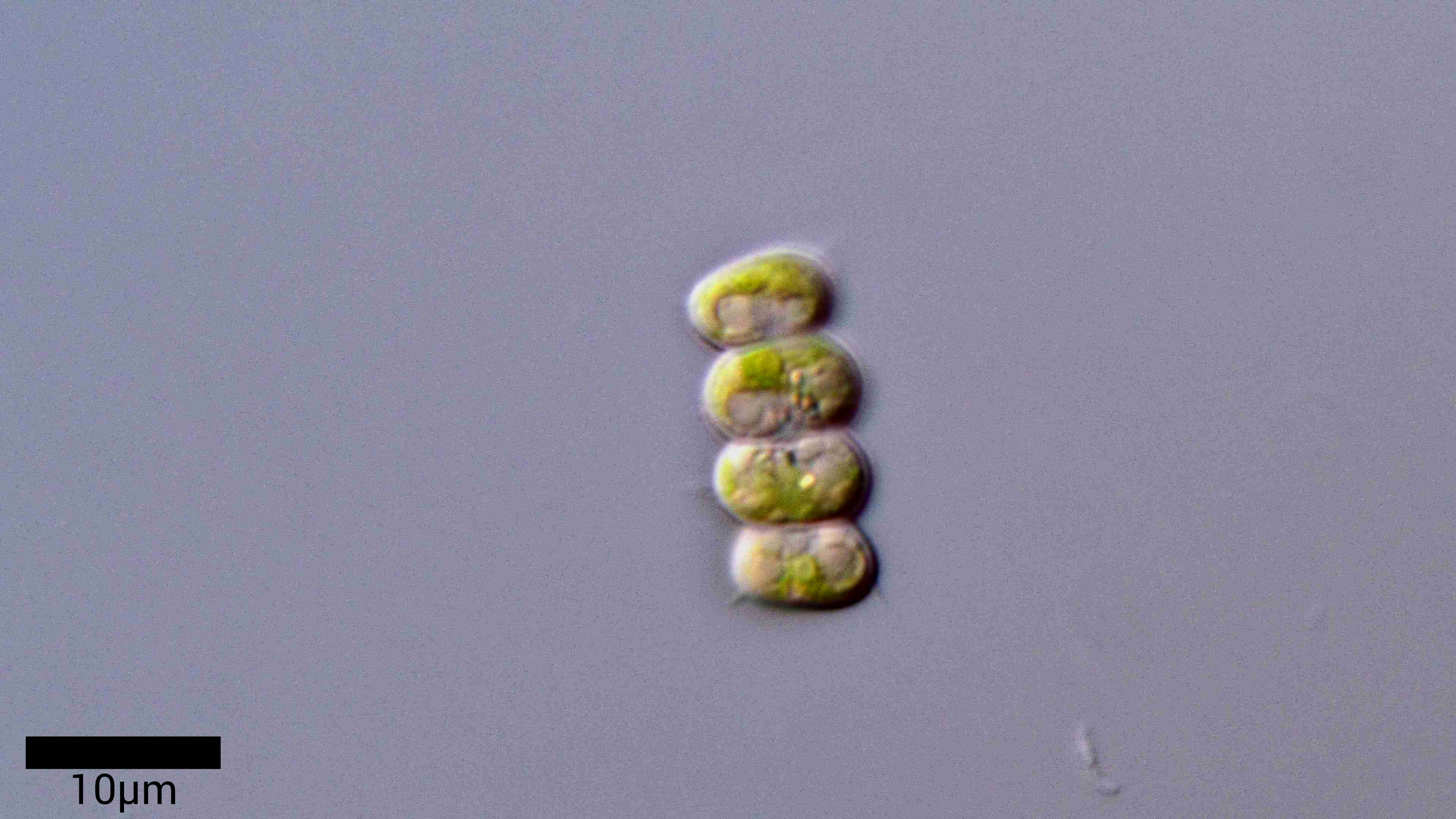

### CCAH179_1_010_C4_axis_overlay_crop.png

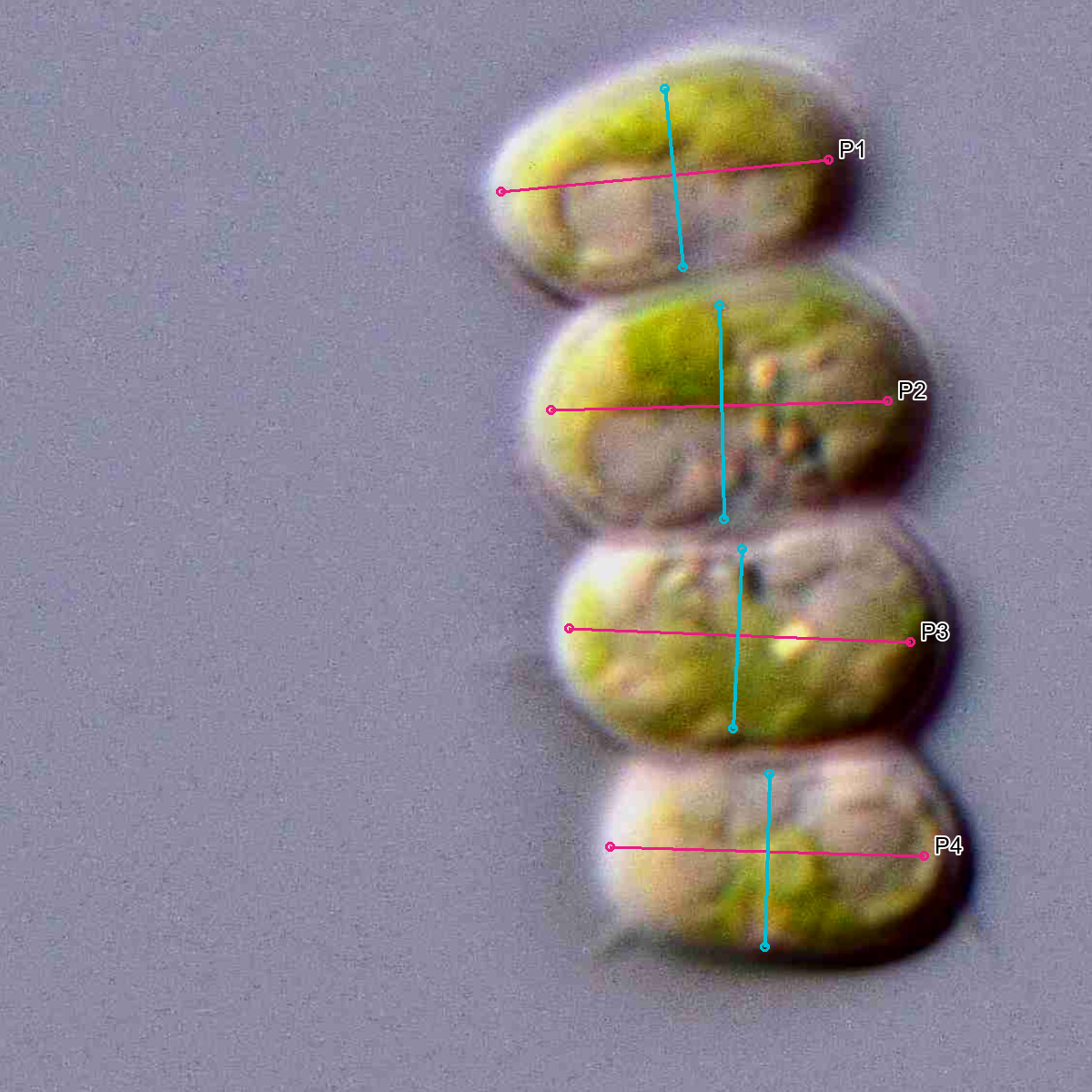

### CCAH179_1_010_C4_axis_overlay_full.png

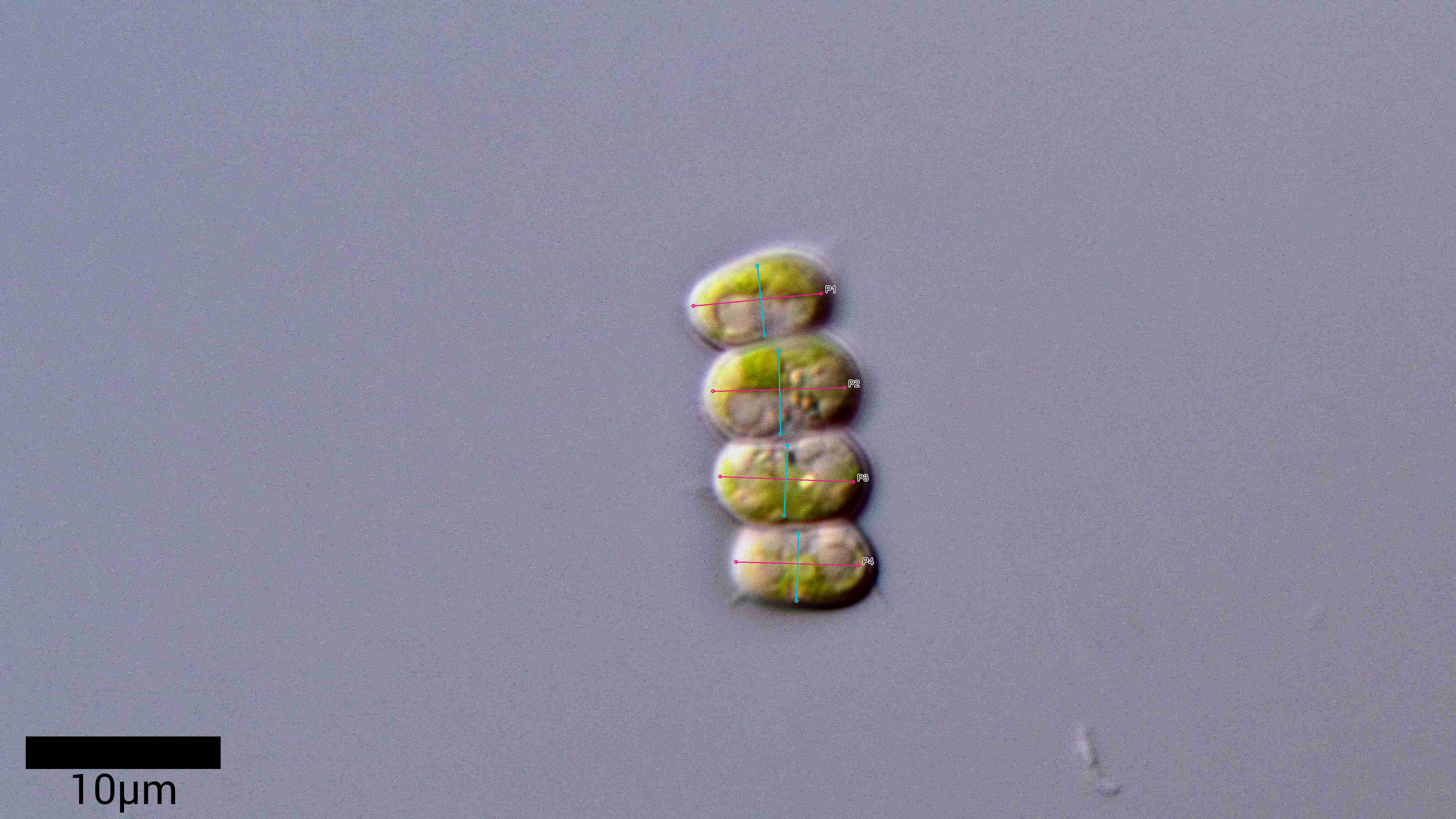

### CCAH179_1_010_source_scale.png

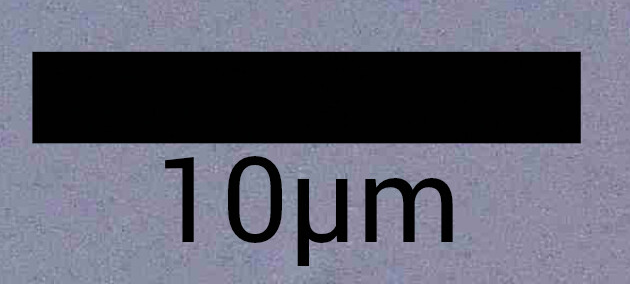

### CCAH181_1_001.jpg

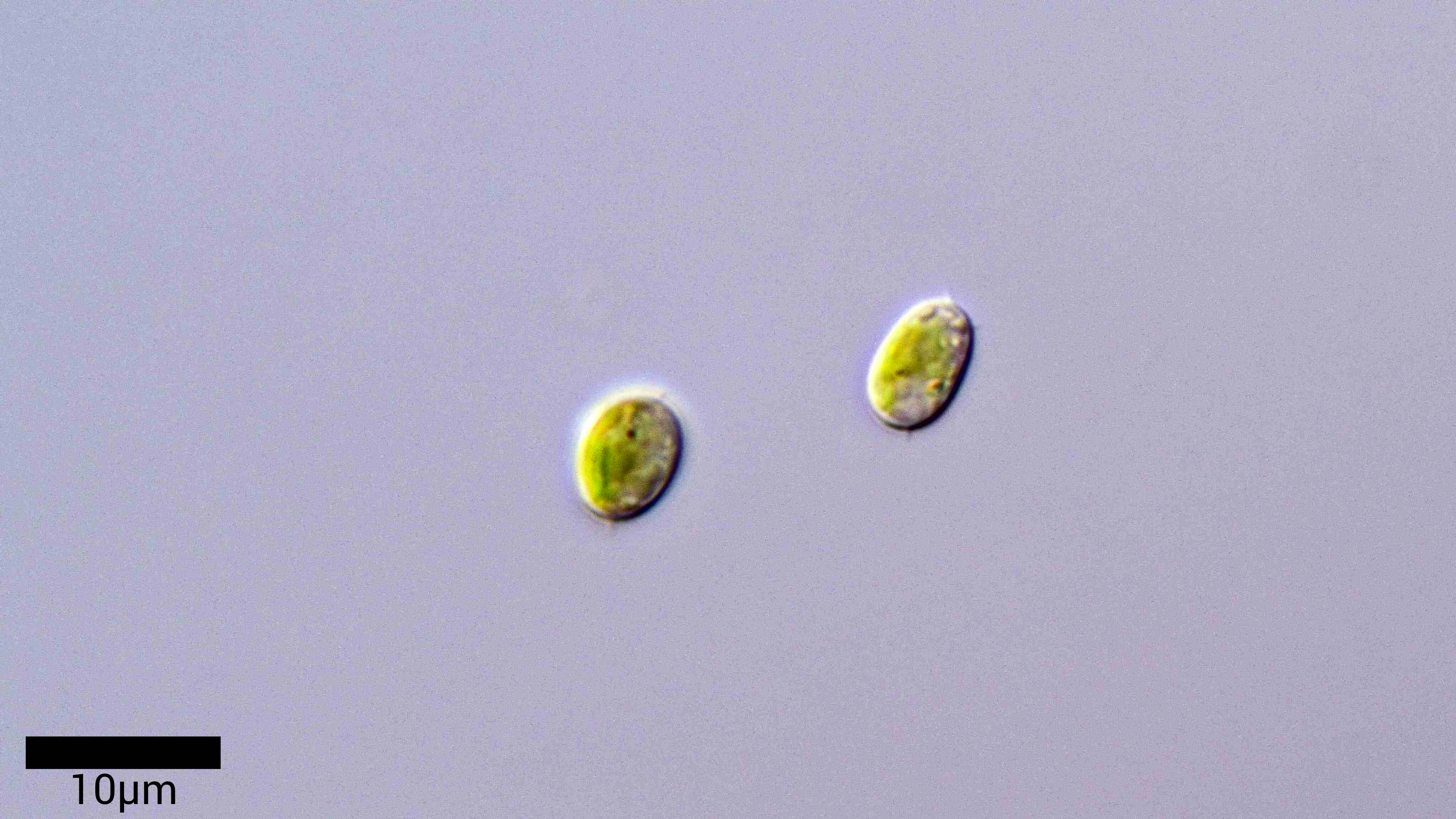

### CCAH181_1_002.jpg

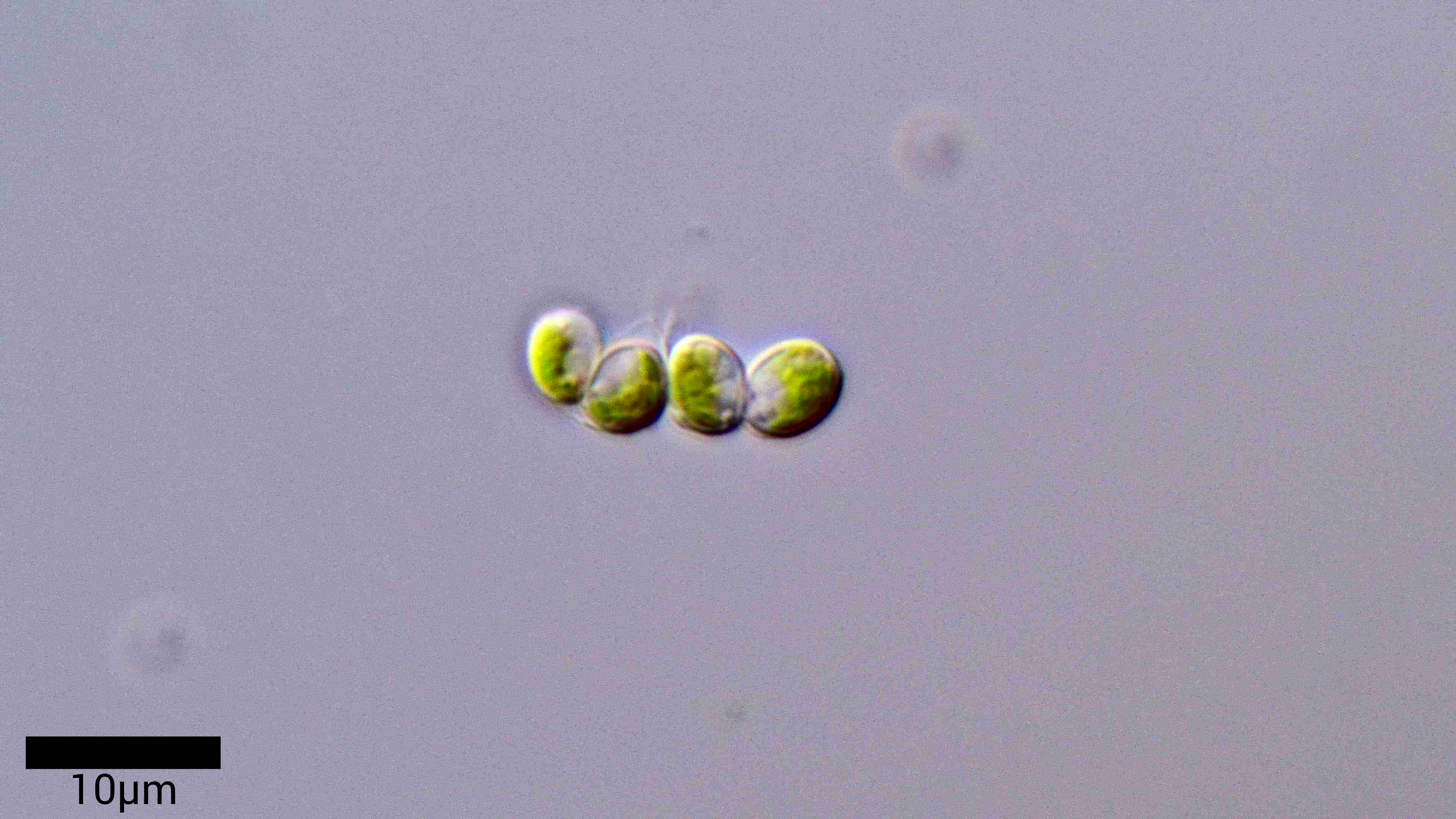

### CCAH181_1_002_C4_axis_overlay_crop.png

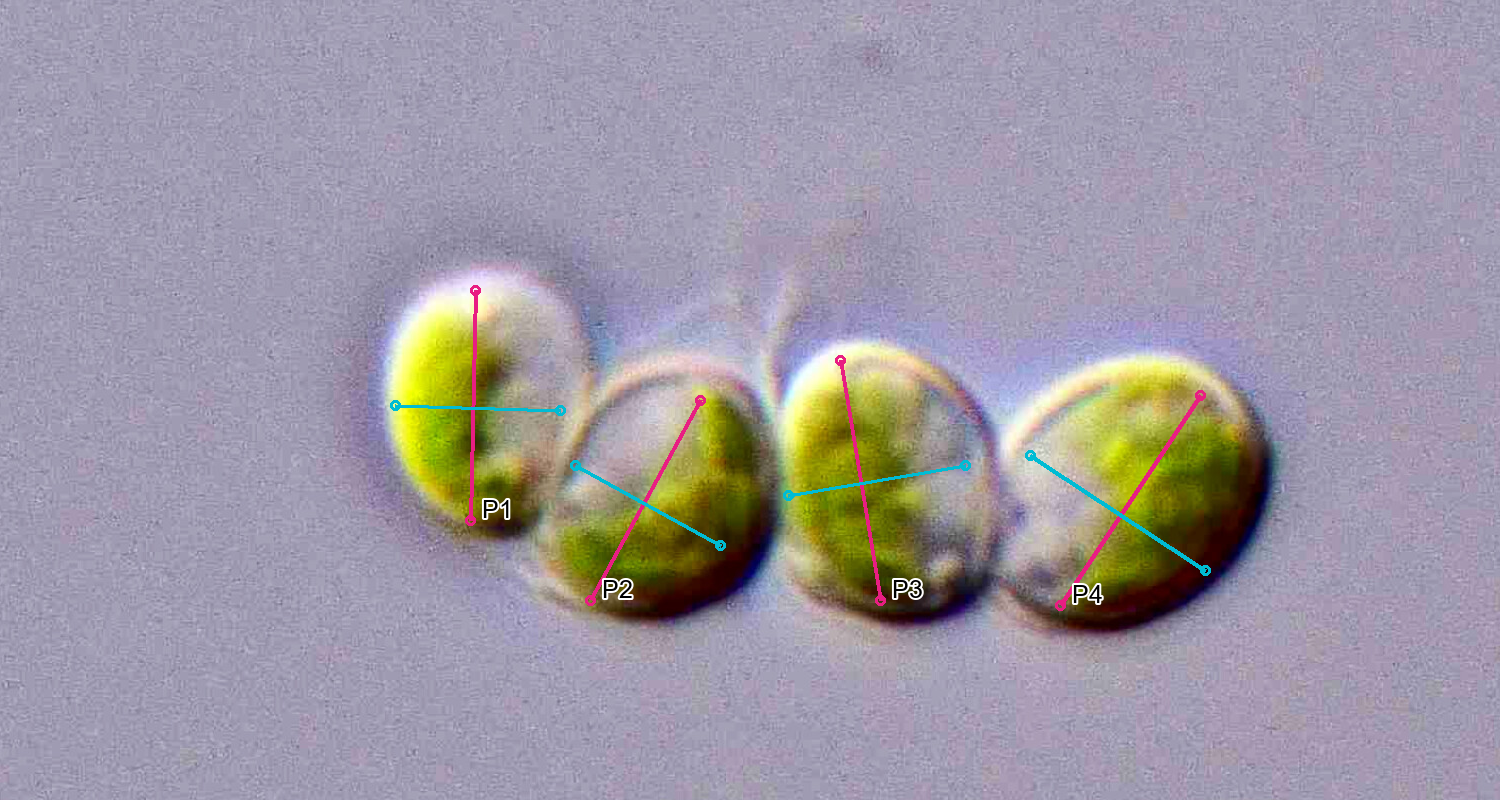

### CCAH181_1_002_C4_axis_overlay_full.png

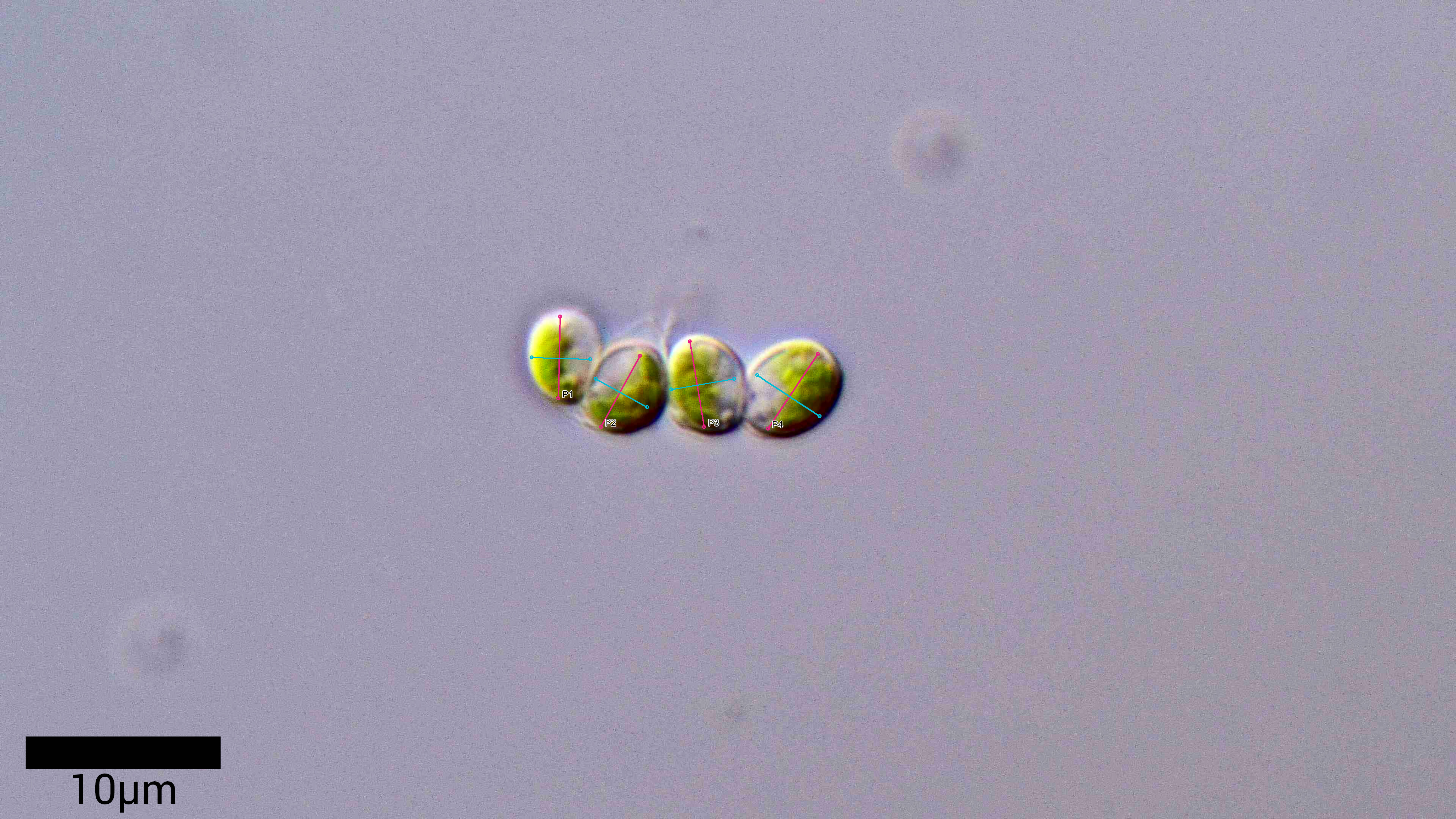

### CCAH181_1_002_source_scale.png

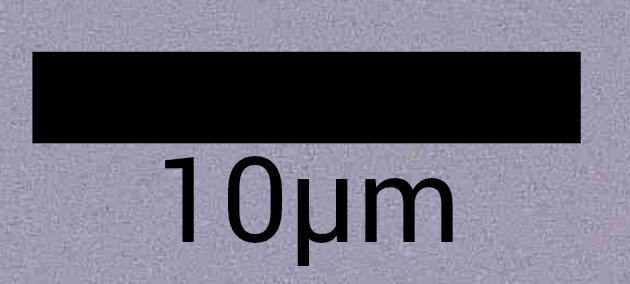

### Current_Figure_S3.png

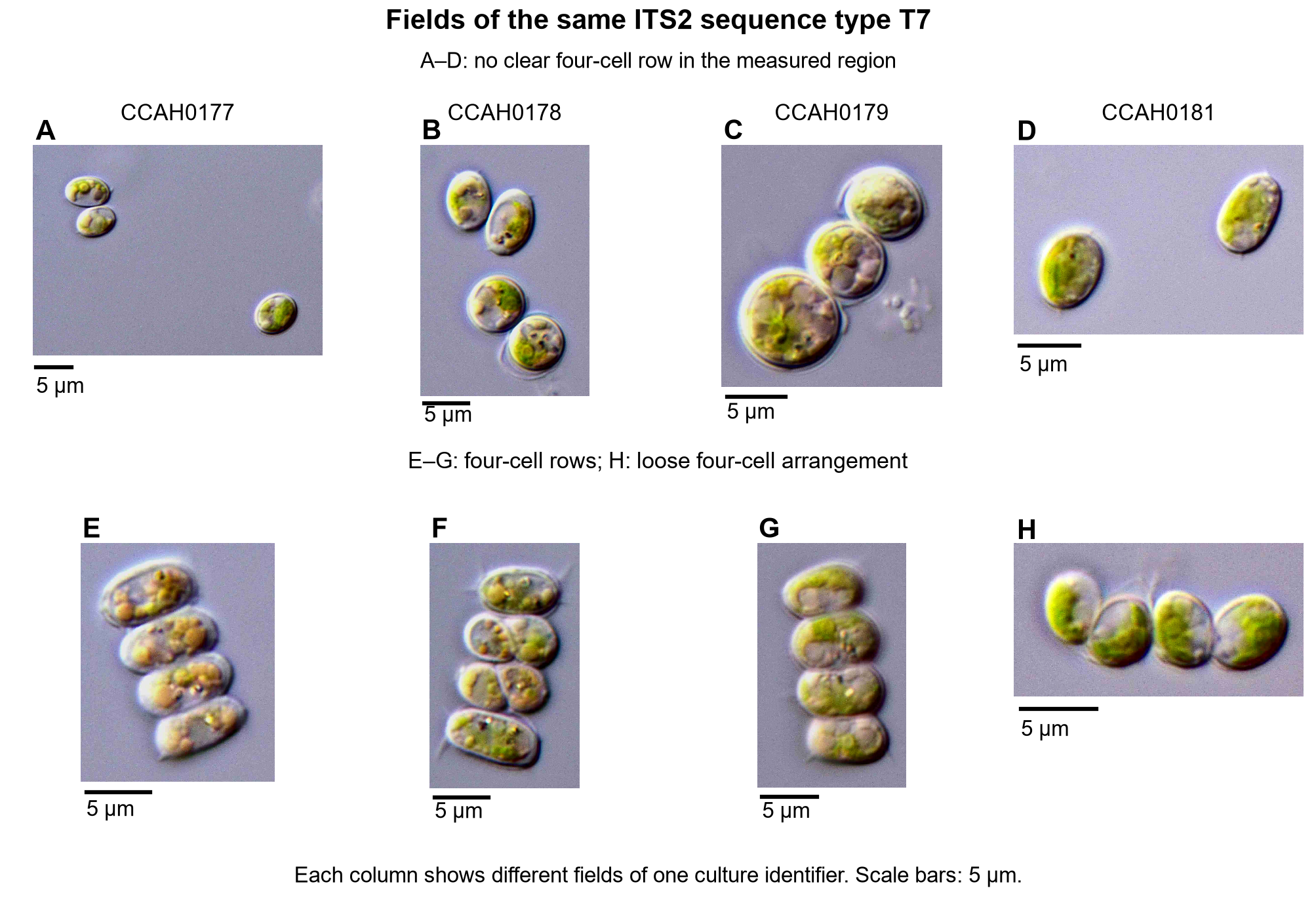

### Figure_01.pdf

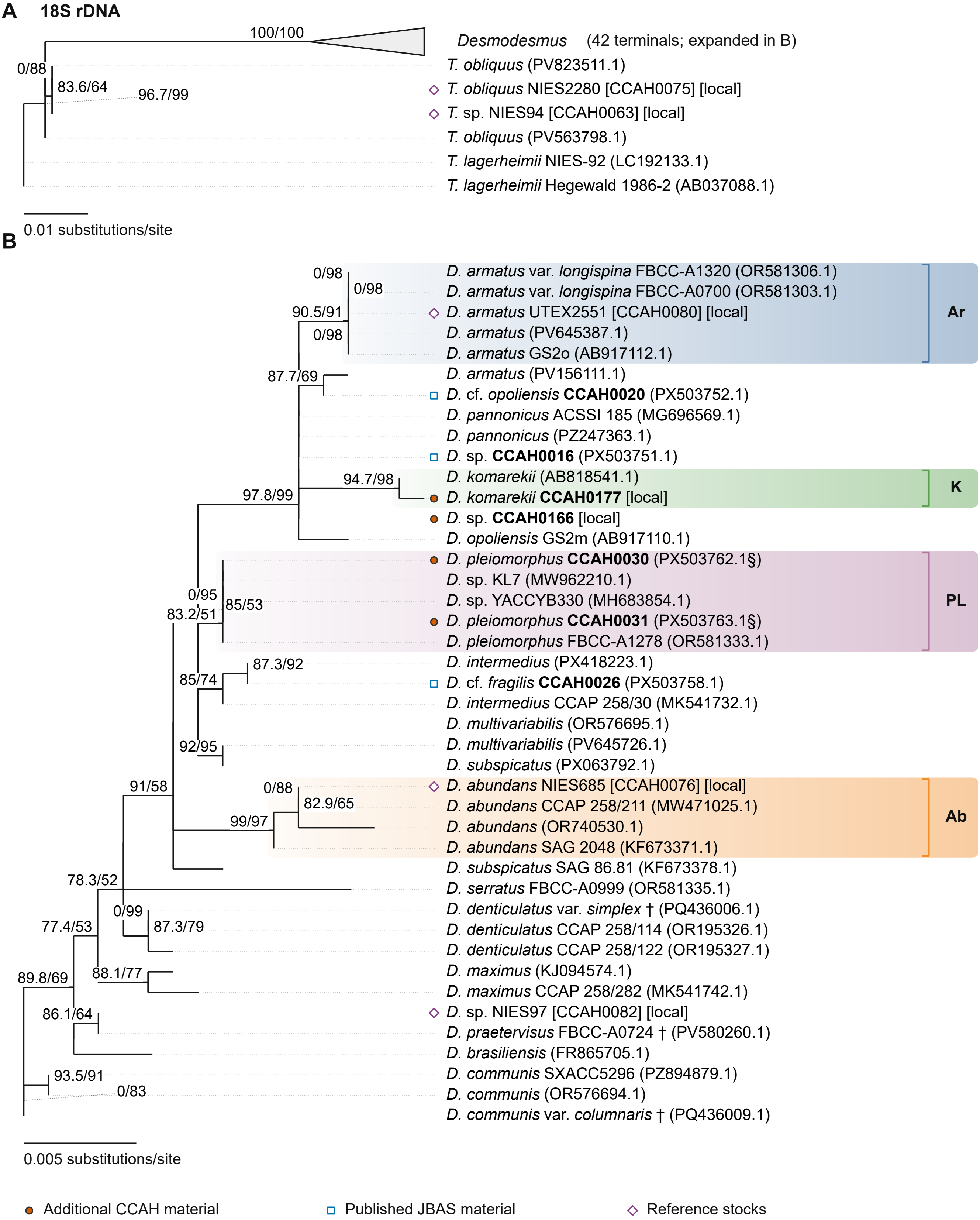

**A** **18S rDNA**
100/100
*Desmodesmus* (42 terminals; expanded in B)
0/88
*T. obliquus* (PV823511.1)
83.6/64
96.7/99
*T. obliquus* NIES2280 [CCAH0075] [local]
*T.* sp. NIES94 [CCAH0063] [local]
*T. obliquus* (PV563798.1)
*T. lagerheimii* NIES-92 (LC192133.1)
*T. lagerheimii* Hegewald 1986-2 (AB037088.1)
0.01 substitutions/site
**B**
0/98
0/98
90.5/91
0/98
*D. armatus* var. *longispina* FBCC-A1320 (OR581306.1)
*D. armatus* var. *longispina* FBCC-A0700 (OR581303.1)
*D. armatus* UTEX2551 [CCAH0080] [local]
*D. armatus* (PV645387.1)
*D. armatus* GS2o (AB917112.1)
**Ar**
87.7/69
*D. armatus* (PV156111.1)
*D.* cf. *opoliensis* **CCAH0020** (PX503752.1)
*D. pannonicus* ACSSI 185 (MG696569.1)
*D. pannonicus* (PZ247363.1)
*D.* sp. **CCAH0016** (PX503751.1)
97.8/99
94.7/98
*D. komarekii* (AB818541.1)
*D. komarekii* **CCAH0177** [local]
**K**
*D.* sp. **CCAH0166** [local]
*D. opoliensis* GS2m (AB917110.1)
0/95
85/53
83.2/51
*D. pleiomorphus* **CCAH0030** (PX503762.1§)
*D.* sp. KL7 (MW962210.1)
*D.* sp. YACCYB330 (MH683854.1)
*D. pleiomorphus* **CCAH0031** (PX503763.1§)
*D. pleiomorphus* FBCC-A1278 (OR581333.1)
**PL**
87.3/92
85/74
*D. intermedius* (PX418223.1)
*D.* cf. *fragilis* **CCAH0026** (PX503758.1)
*D. intermedius* CCAP 258/30 (MK541732.1)
*D. multivariabilis* (OR576695.1)
92/95
*D. multivariabilis* (PV645726.1)
*D. subspicatus* (PX063792.1)
91/58
0/88
82.9/65
99/97
*D. abundans* NIES685 [CCAH0076] [local]
*D. abundans* CCAP 258/211 (MW471025.1)
*D. abundans* (OR740530.1)
*D. abundans* SAG 2048 (KF673371.1)
**Ab**
*D. subspicatus* SAG 86.81 (KF673378.1)
78.3/52
*D. serratus* FBCC-A0999 (OR581335.1)
0/99
87.3/79
77.4/53
*D. denticulatus* var. *simplex* † (PQ436006.1)
*D. denticulatus* CCAP 258/114 (OR195326.1)
*D. denticulatus* CCAP 258/122 (OR195327.1)
88.1/77
89.8/69
*D. maximus* (KJ094574.1)
*D. maximus* CCAP 258/282 (MK541742.1)
86.1/64
*D.* sp. NIES97 [CCAH0082] [local]
*D. praetervisus* FBCC-A0724 † (PV580260.1)
*D. brasiliensis* (FR865705.1)
93.5/91
0/83
*D. communis* SXACC5296 (PZ894879.1)
*D. communis* (OR576694.1)
*D. communis* var. *columnaris* † (PQ436009.1)
0.005 substitutions/site
Additional CCAH material
Published JBAS material
Reference stocks

### Figure_1_current.pdf

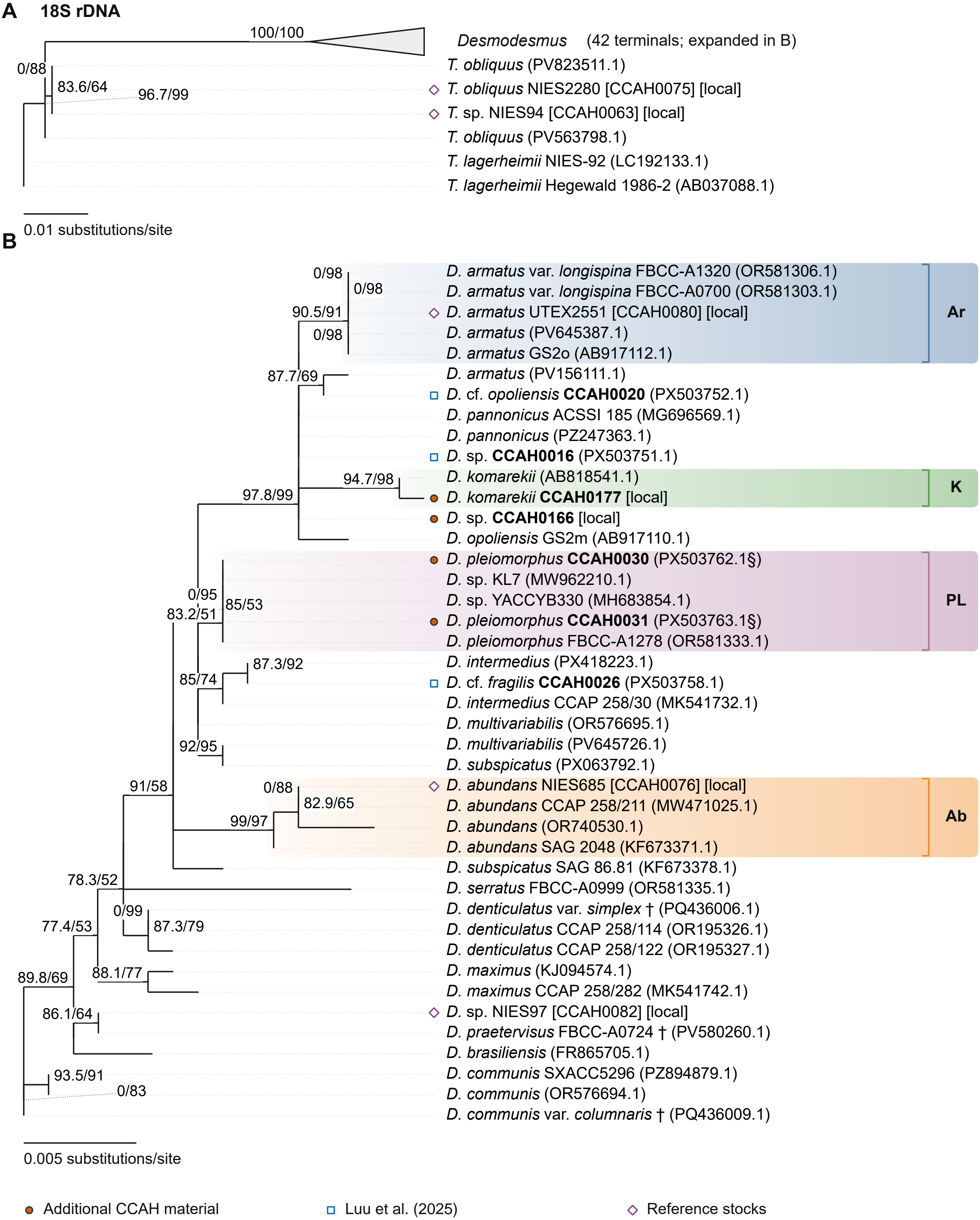

A 18S rDNA
100/100
0/88
83.6/64
96.7/99
Desmodesmus (42 terminals; expanded in B)
T. obliquus (PV823511.1)
T. obliquus NIES2280 [CCAH0075] [local]
T. sp. NIES94 [CCAH0063] [local]
T. obliquus (PV563798.1)
T. lagerheimii NIES-92 (LC192133.1)
T. lagerheimii Hegewald 1986-2 (AB037088.1)
0.01 substitutions/site
B
0/98
0/98
90.5/91
0/98
87.7/69
94.7/98
97.8/99
0/95
85/53
83.2/51
87.3/92
85/74
92/95
91/58
0/88
82.9/65
99/97
78.3/52
0/99
87.3/79
77.4/53
88.1/77
89.8/69
86.1/64
93.5/91
0/83
D. armatus var. longispina FBCC-A1320 (OR581306.1)
D. armatus var. longispina FBCC-A0700 (OR581303.1)
D. armatus UTEX2551 [CCAH0080] [local]
D. armatus (PV645387.1)
D. armatus GS2o (AB917112.1)
Ar
D. armatus (PV156111.1)
D. cf. opoliensis CCAH0020 (PX503752.1)
D. pannonicus ACSSI 185 (MG696569.1)
D. pannonicus (PZ247363.1)
D. sp. CCAH0016 (PX503751.1)
D. komarekii (AB818541.1)
D. komarekii CCAH0177 [local]
K
D. sp. CCAH0166 [local]
D. opoliensis GS2m (AB917110.1)
D. pleiomorphus CCAH0030 (PX503762.1§)
D. sp. KL7 (MW962210.1)
D. sp. YACCYB330 (MH683854.1)
D. pleiomorphus CCAH0031 (PX503763.1§)
D. pleiomorphus FBCC-A1278 (OR581333.1)
PL
D. intermedius (PX418223.1)
D. cf. fragilis CCAH0026 (PX503758.1)
D. intermedius CCAP 258/30 (MK541732.1)
D. multivariabilis (OR576695.1)
D. multivariabilis (PV645726.1)
D. subspicatus (PX063792.1)
D. abundans NIES685 [CCAH0076] [local]
D. abundans CCAP 258/211 (MW471025.1)
D. abundans (OR740530.1)
D. abundans SAG 2048 (KF673371.1)
Ab
D. subspicatus SAG 86.81 (KF673378.1)
D. serratus FBCC-A0999 (OR581335.1)
D. denticulatus var. simplex † (PQ436006.1)
D. denticulatus CCAP 258/114 (OR195326.1)
D. denticulatus CCAP 258/122 (OR195327.1)
D. maximus (KJ094574.1)
D. maximus CCAP 258/282 (MK541742.1)
D. sp. NIES97 [CCAH0082] [local]
D. praetervisus FBCC-A0724 † (PV580260.1)
D. brasiliensis (FR865705.1)
D. communis SXACC5296 (PZ894879.1)
D. communis (OR576694.1)
D. communis var. columnaris † (PQ436009.1)
0.005 substitutions/site
Additional CCAH material
Luu et al. (2025)
Reference stocks

### Figure_01_preview.png

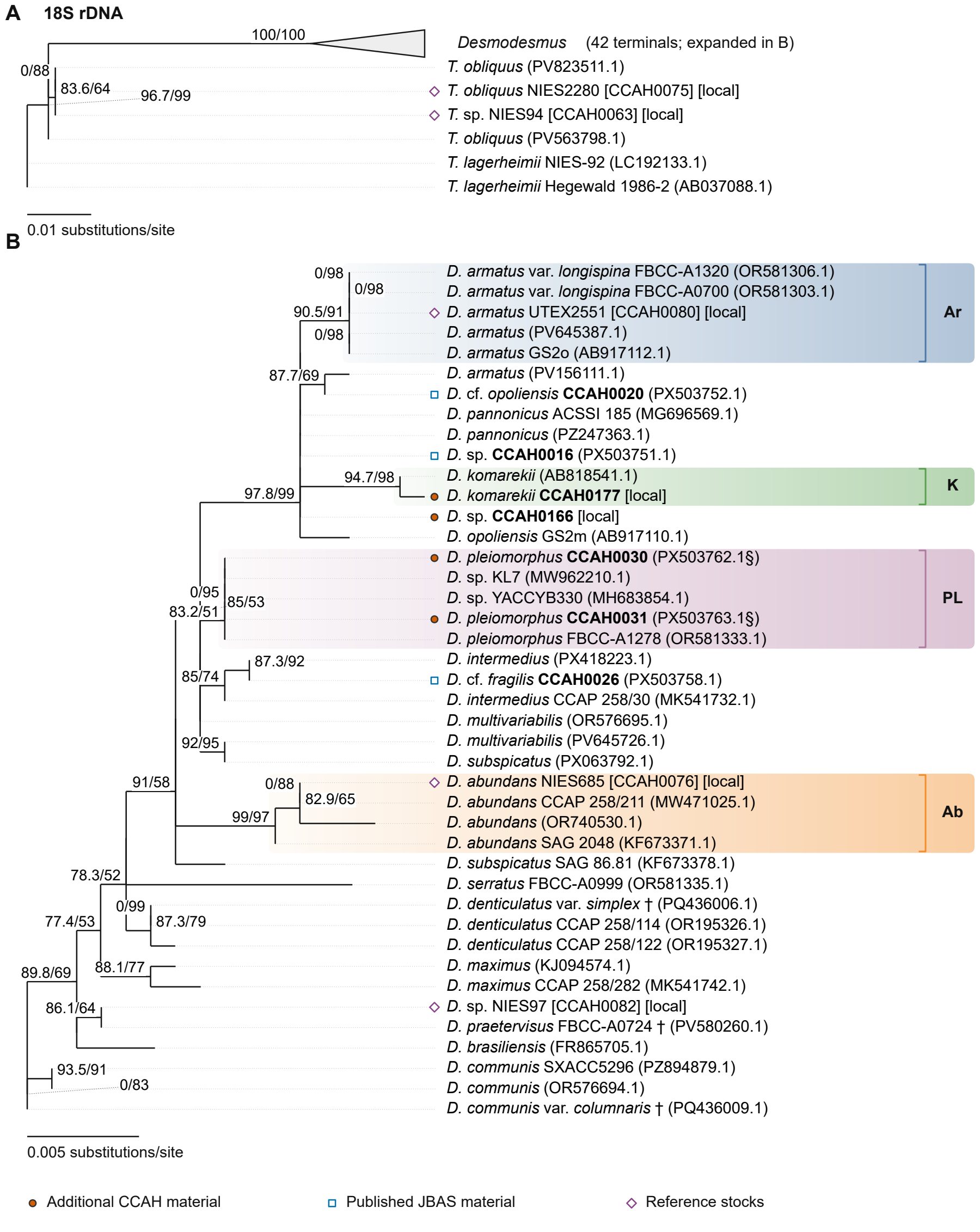

### Figure_01_rebuilt.pdf

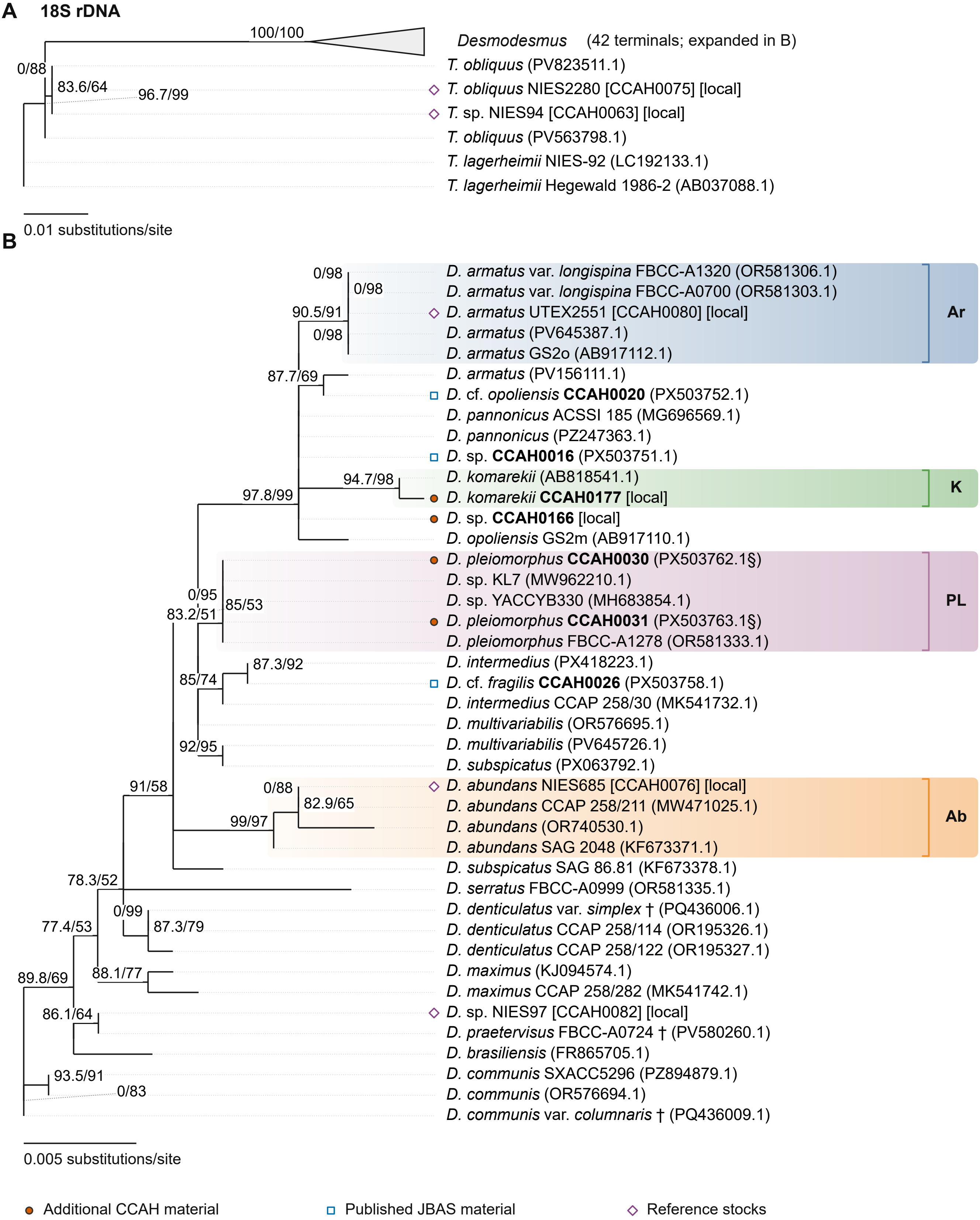

A 18S rDNA
100/100
*Desmodesmus* (42 terminals; expanded in B)
0/88
83.6/64
96.7/99
*T. obliquus* (PV823511.1)
*T. obliquus* NIES2280 [CCAH0075] [local]
*T.* sp. NIES94 [CCAH0063] [local]
*T. obliquus* (PV563798.1)
*T. lagerheimii* NIES-92 (LC192133.1)
*T. lagerheimii* Hegewald 1986-2 (AB037088.1)
0.01 substitutions/site
B
0/98
0/98
90.5/91
0/98
87.7/69
94.7/98
97.8/99
0/95
85/53
83.2/51
87.3/92
85/74
92/95
91/58
0/88
82.9/65
99/97
78.3/52
0/99
87.3/79
77.4/53
88.1/77
89.8/69
86.1/64
93.5/91
0/83
*D. armatus* var. *longispina* FBCC-A1320 (OR581306.1)
*D. armatus* var. *longispina* FBCC-A0700 (OR581303.1)
*D. armatus* UTEX2551 [CCAH0080] [local]
*D. armatus* (PV645387.1)
*D. armatus* GS2o (AB917112.1)
Ar
*D. armatus* (PV156111.1)
*D.* cf. *opoliensis* **CCAH0020** (PX503752.1)
*D. pannonicus* ACSSI 185 (MG696569.1)
*D. pannonicus* (PZ247363.1)
*D.* sp. **CCAH0016** (PX503751.1)
*D. komarekii* (AB818541.1)
*D. komarekii* **CCAH0177** [local]
K
*D.* sp. **CCAH0166** [local]
*D. opoliensis* GS2m (AB917110.1)
*D. pleiomorphus* **CCAH0030** (PX503762.1§)
*D.* sp. KL7 (MW962210.1)
*D.* sp. YACCYB330 (MH683854.1)
*D. pleiomorphus* **CCAH0031** (PX503763.1§)
*D. pleiomorphus* FBCC-A1278 (OR581333.1)
PL
*D. intermedius* (PX418223.1)
*D.* cf. *fragilis* **CCAH0026** (PX503758.1)
*D. intermedius* CCAP 258/30 (MK541732.1)
*D. multivariabilis* (OR576695.1)
*D. multivariabilis* (PV645726.1)
*D. subspicatus* (PX063792.1)
*D. abundans* NIES685 [CCAH0076] [local]
*D. abundans* CCAP 258/211 (MW471025.1)
*D. abundans* (OR740530.1)
*D. abundans* SAG 2048 (KF673371.1)
Ab
*D. subspicatus* SAG 86.81 (KF673378.1)
*D. serratus* FBCC-A0999 (OR581335.1)
*D. denticulatus* var. *simplex* † (PQ436006.1)
*D. denticulatus* CCAP 258/114 (OR195326.1)
*D. denticulatus* CCAP 258/122 (OR195327.1)
*D. maximus* (KJ094574.1)
*D. maximus* CCAP 258/282 (MK541742.1)
*D.* sp. NIES97 [CCAH0082] [local]
*D. praetervisus* FBCC-A0724 † (PV580260.1)
*D. brasiliensis* (FR865705.1)
*D. communis* SXACC5296 (PZ894879.1)
*D. communis* (OR576694.1)
*D. communis* var. *columnaris* † (PQ436009.1)
0.005 substitutions/site
Additional CCAH material
Published JBAS material
Reference stocks

### Figure_02.pdf

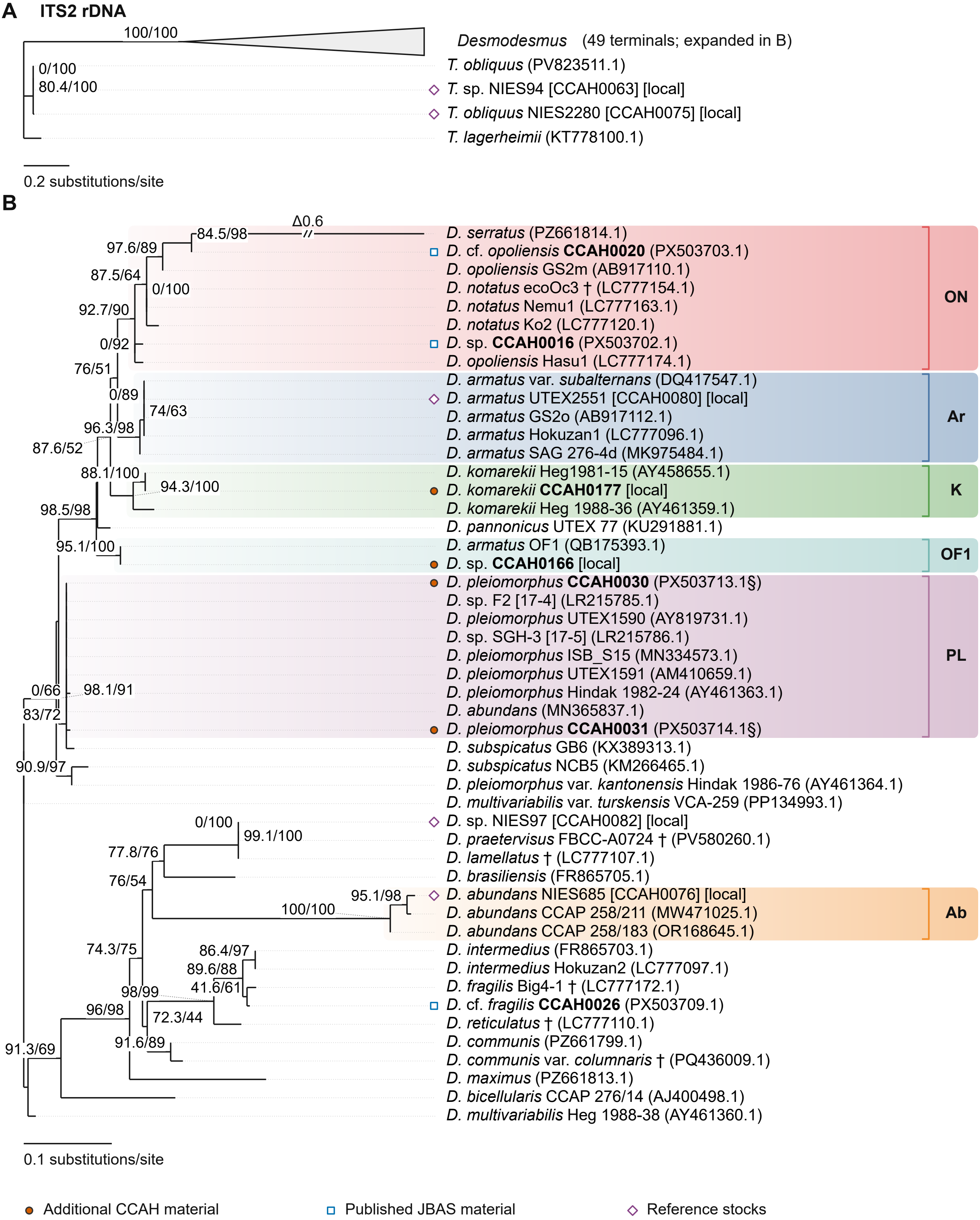

**A** **ITS2 rDNA**
100/100
*Desmodesmus* (49 terminals; expanded in B)
0/100
80.4/100
*T. obliquus* (PV823511.1)
*T.* sp. NIES94 [CCAH0063] [local]
*T. obliquus* NIES2280 [CCAH0075] [local]
*T. lagerheimii* (KT778100.1)
0.2 substitutions/site
**B**
Δ0.6
84.5/98
97.6/89
87.5/64
0/100
92.7/90
0/92
76/51
0/89
74/63
96.3/98
87.6/52
88.1/100
94.3/100
98.5/98
95.1/100
0/66
98.1/91
83/72
90.9/97
0/100
99.1/100
77.8/76
76/54
95.1/98
100/100
74.3/75
86.4/97
89.6/88
41.6/61
98/99
72.3/44
96/98
91.6/89
91.3/69
*D. serratus* (PZ661814.1)
*D.* cf. *opoliensis* **CCAH0020** (PX503703.1)
*D. opoliensis* GS2m (AB917110.1)
*D. notatus* ecoOc3 † (LC777154.1)
*D. notatus* Nemu1 (LC777163.1)
*D. notatus* Ko2 (LC777120.1)
*D.* sp. **CCAH0016** (PX503702.1)
*D. opoliensis* Hasu1 (LC777174.1)
**ON**
*D. armatus* var. *subalternans* (DQ417547.1)
*D. armatus* UTEX2551 [CCAH0080] [local]
*D. armatus* GS2o (AB917112.1)
*D. armatus* Hokuzan1 (LC777096.1)
*D. armatus* SAG 276-4d (MK975484.1)
**Ar**
*D. komarekii* Heg1981-15 (AY458655.1)
*D. komarekii* **CCAH0177** [local]
*D. komarekii* Heg 1988-36 (AY461359.1)
**K**
*D. pannonicus* UTEX 77 (KU291881.1)
*D. armatus* OF1 (QB175393.1)
*D.* sp. **CCAH0166** [local]
**OF1**
*D. pleiomorphus* **CCAH0030** (PX503713.1§)
*D.* sp. F2 [17-4] (LR215785.1)
*D. pleiomorphus* UTEX1590 (AY819731.1)
*D.* sp. SGH-3 [17-5] (LR215786.1)
*D. pleiomorphus* ISB_S15 (MN334573.1)
*D. pleiomorphus* UTEX1591 (AM410659.1)
*D. pleiomorphus* Hindak 1982-24 (AY461363.1)
*D. abundans* (MN365837.1)
*D. pleiomorphus* **CCAH0031** (PX503714.1§)
**PL**
*D. subspicatus* GB6 (KX389313.1)
*D. subspicatus* NCB5 (KM266465.1)
*D. pleiomorphus* var. *kantonensis* Hindak 1986-76 (AY461364.1)
*D. multivariabilis* var. *turskensis* VCA-259 (PP134993.1)
*D.* sp. NIES97 [CCAH0082] [local]
*D. praetervisus* FBCC-A0724 † (PV580260.1)
*D. lamellatus* † (LC777107.1)
*D. brasiliensis* (FR865705.1)
*D. abundans* NIES685 [CCAH0076] [local]
*D. abundans* CCAP 258/211 (MW471025.1)
*D. abundans* CCAP 258/183 (OR168645.1)
**Ab**
*D. intermedius* (FR865703.1)
*D. intermedius* Hokuzan2 (LC777097.1)
*D. fragilis* Big4-1 † (LC777172.1)
*D.* cf. *fragilis* **CCAH0026** (PX503709.1)
*D. reticulatus* † (LC777110.1)
*D. communis* (PZ661799.1)
*D. communis* var. *columnaris* † (PQ436009.1)
*D. maximus* (PZ661813.1)
*D. bicellularis* CCAP 276/14 (AJ400498.1)
*D. multivariabilis* Heg 1988-38 (AY461360.1)
0.1 substitutions/site
Additional CCAH material
Published JBAS material
Reference stocks

### Figure_2_before_accessions.pdf

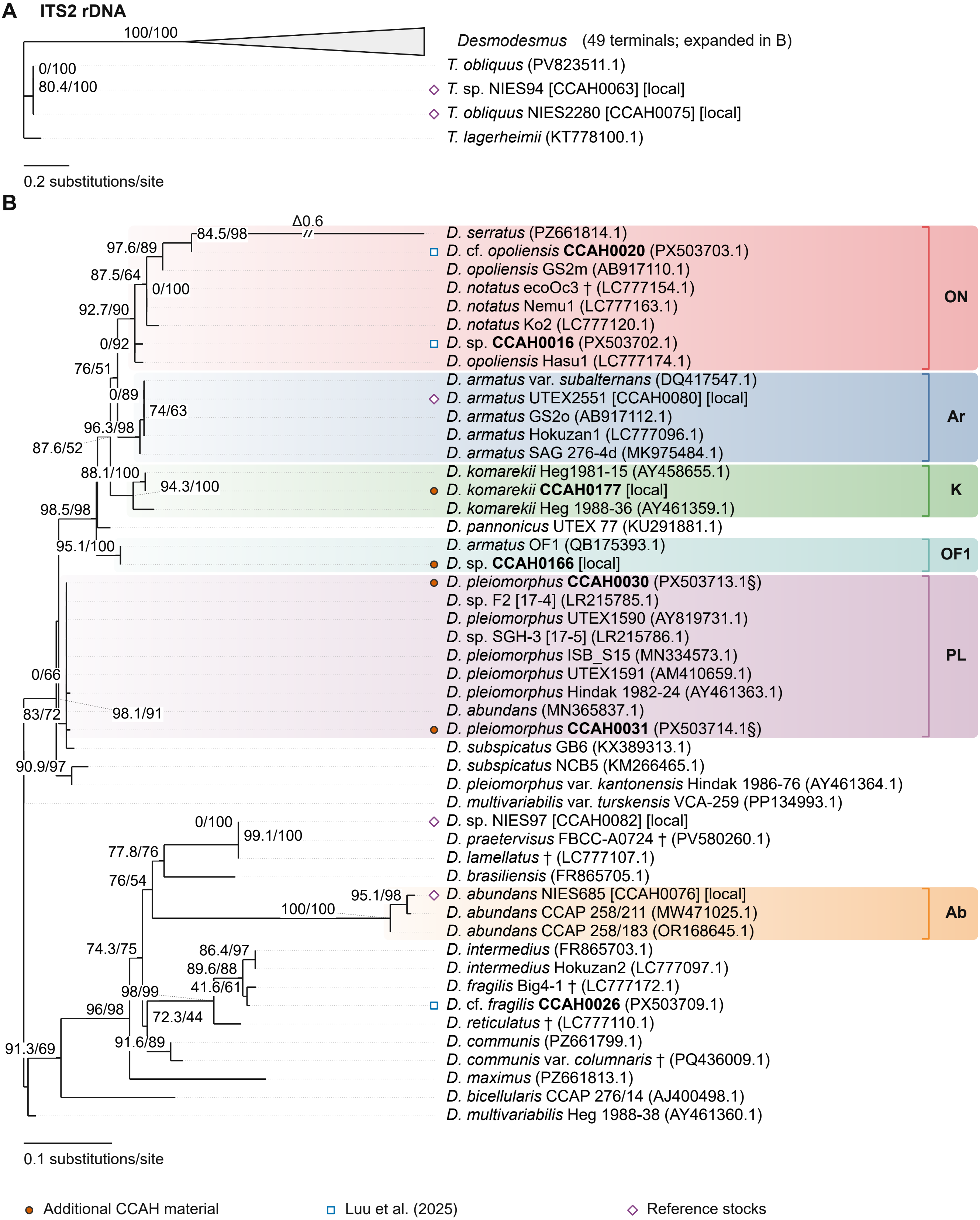

**A** **ITS2 rDNA**
100/100
*Desmodesmus* (49 terminals; expanded in B)
0/100
80.4/100
*T. obliquus* (PV823511.1)
*T.* sp. NIES94 [CCAH0063] [local]
*T. obliquus* NIES2280 [CCAH0075] [local]
*T. lagerheimii* (KT778100.1)
0.2 substitutions/site
**B**
Δ0.6
84.5/98
97.6/89
87.5/64
0/100
92.7/90
0/92
76/51
0/89
74/63
96.3/98
87.6/52
88.1/100
94.3/100
98.5/98
95.1/100
0/66
98.1/91
83/72
90.9/97
0/100
99.1/100
77.8/76
76/54
95.1/98
100/100
74.3/75
86.4/97
89.6/88
41.6/61
98/99
72.3/44
96/98
91.6/89
91.3/69
*D. serratus* (PZ661814.1)
*D.* cf. *opoliensis* **CCAH0020** (PX503703.1)
*D. opoliensis* GS2m (AB917110.1)
*D. notatus* ecoOc3 † (LC777154.1)
*D. notatus* Nemu1 (LC777163.1)
*D. notatus* Ko2 (LC777120.1)
*D.* sp. **CCAH0016** (PX503702.1)
*D. opoliensis* Hasu1 (LC777174.1)
**ON**
*D. armatus* var. *subalternans* (DQ417547.1)
*D. armatus* UTEX2551 [CCAH0080] [local]
*D. armatus* GS2o (AB917112.1)
*D. armatus* Hokuzan1 (LC777096.1)
*D. armatus* SAG 276-4d (MK975484.1)
**Ar**
*D. komarekii* Heg1981-15 (AY458655.1)
*D. komarekii* **CCAH0177** [local]
*D. komarekii* Heg 1988-36 (AY461359.1)
**K**
*D. pannonicus* UTEX 77 (KU291881.1)
*D. armatus* OF1 (QB175393.1)
*D.* sp. **CCAH0166** [local]
**OF1**
*D. pleiomorphus* **CCAH0030** (PX503713.1§)
*D.* sp. F2 [17-4] (LR215785.1)
*D. pleiomorphus* UTEX1590 (AY819731.1)
*D.* sp. SGH-3 [17-5] (LR215786.1)
*D. pleiomorphus* ISB_S15 (MN334573.1)
*D. pleiomorphus* UTEX1591 (AM410659.1)
*D. pleiomorphus* Hindak 1982-24 (AY461363.1)
*D. abundans* (MN365837.1)
*D. pleiomorphus* **CCAH0031** (PX503714.1§)
**PL**
*D. subspicatus* GB6 (KX389313.1)
*D. subspicatus* NCB5 (KM266465.1)
*D. pleiomorphus* var. *kantonensis* Hindak 1986-76 (AY461364.1)
*D. multivariabilis* var. *turskensis* VCA-259 (PP134993.1)
*D.* sp. NIES97 [CCAH0082] [local]
*D. praetervisus* FBCC-A0724 † (PV580260.1)
*D. lamellatus* † (LC777107.1)
*D. brasiliensis* (FR865705.1)
*D. abundans* NIES685 [CCAH0076] [local]
*D. abundans* CCAP 258/211 (MW471025.1)
*D. abundans* CCAP 258/183 (OR168645.1)
**Ab**
*D. intermedius* (FR865703.1)
*D. intermedius* Hokuzan2 (LC777097.1)
*D. fragilis* Big4-1 † (LC777172.1)
*D.* cf. *fragilis* **CCAH0026** (PX503709.1)
*D. reticulatus* † (LC777110.1)
*D. communis* (PZ661799.1)
*D. communis* var. *columnaris* † (PQ436009.1)
*D. maximus* (PZ661813.1)
*D. bicellularis* CCAP 276/14 (AJ400498.1)
*D. multivariabilis* Heg 1988-38 (AY461360.1)
0.1 substitutions/site
Additional CCAH material
Luu et al. (2025)
Reference stocks

### Figure_2_current.pdf

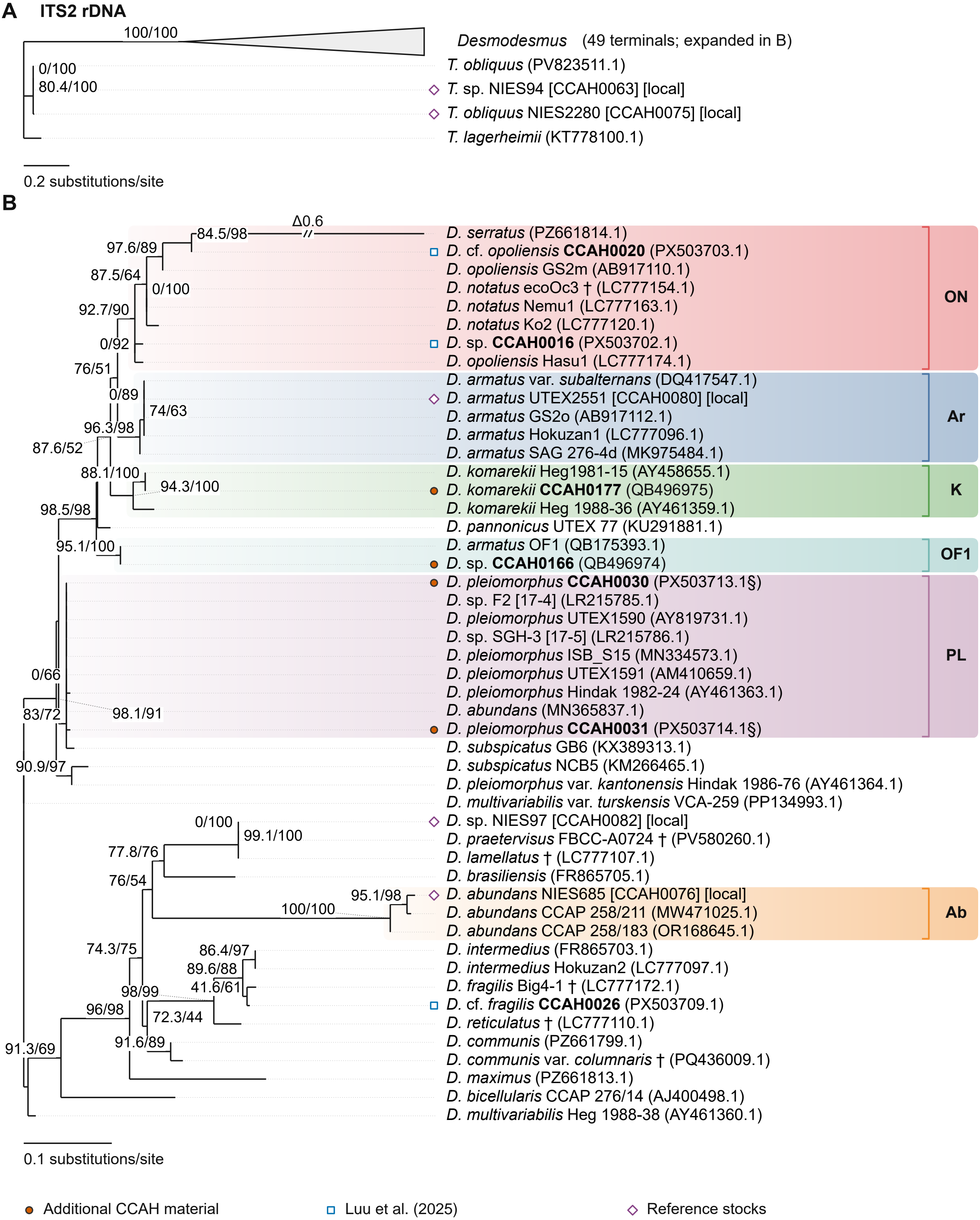

A ITS2 rDNA
100/100
*Desmodesmus* (49 terminals; expanded in B)
0/100
80.4/100
*T. obliquus* (PV823511.1)
*T.* sp. NIES94 [CCAH0063] [local]
*T. obliquus* NIES2280 [CCAH0075] [local]
*T. lagerheimii* (KT778100.1)
0.2 substitutions/site
B
Δ0.6
84.5/98
97.6/89
87.5/64
0/100
92.7/90
0/92
76/51
0/89
74/63
96.3/98
87.6/52
88.1/100
94.3/100
98.5/98
95.1/100
0/66
98.1/91
83/72
90.9/97
0/100
99.1/100
77.8/76
76/54
95.1/98
100/100
74.3/75
86.4/97
89.6/88
41.6/61
98/99
72.3/44
96/98
91.6/89
91.3/69
*D. serratus* (PZ661814.1)
*D.* cf. *opoliensis* **CCAH0020** (PX503703.1)
*D. opoliensis* GS2m (AB917110.1)
*D. notatus* ecoOc3 † (LC777154.1)
*D. notatus* Nemu1 (LC777163.1)
*D. notatus* Ko2 (LC777120.1)
*D.* sp. **CCAH0016** (PX503702.1)
*D. opoliensis* Hasu1 (LC777174.1)
ON
*D. armatus* var. *subalternans* (DQ417547.1)
*D. armatus* UTEX2551 [CCAH0080] [local]
*D. armatus* GS2o (AB917112.1)
*D. armatus* Hokuzan1 (LC777096.1)
*D. armatus* SAG 276-4d (MK975484.1)
Ar
*D. komarekii* Heg1981-15 (AY458655.1)
*D. komarekii* **CCAH0177** (QB496975)
*D. komarekii* Heg 1988-36 (AY461359.1)
K
*D. pannonicus* UTEX 77 (KU291881.1)
*D. armatus* OF1 (QB175393.1)
*D.* sp. **CCAH0166** (QB496974)
OF1
*D. pleiomorphus* **CCAH0030** (PX503713.1§)
*D.* sp. F2 [17-4] (LR215785.1)
*D. pleiomorphus* UTEX1590 (AY819731.1)
*D.* sp. SGH-3 [17-5] (LR215786.1)
*D. pleiomorphus* ISB_S15 (MN334573.1)
*D. pleiomorphus* UTEX1591 (AM410659.1)
*D. pleiomorphus* Hindak 1982-24 (AY461363.1)
*D. abundans* (MN365837.1)
*D. pleiomorphus* **CCAH0031** (PX503714.1§)
PL
*D. subspicatus* GB6 (KX389313.1)
*D. subspicatus* NCB5 (KM266465.1)
*D. pleiomorphus* var. *kantonensis* Hindak 1986-76 (AY461364.1)
*D. multivariabilis* var. *turskensis* VCA-259 (PP134993.1)
*D.* sp. NIES97 [CCAH0082] [local]
*D. praetervisus* FBCC-A0724 † (PV580260.1)
*D. lamellatus* † (LC777107.1)
*D. brasiliensis* (FR865705.1)
*D. abundans* NIES685 [CCAH0076] [local]
*D. abundans* CCAP 258/211 (MW471025.1)
*D. abundans* CCAP 258/183 (OR168645.1)
Ab
*D. intermedius* (FR865703.1)
*D. intermedius* Hokuzan2 (LC777097.1)
*D. fragilis* Big4-1 † (LC777172.1)
*D.* cf. *fragilis* **CCAH0026** (PX503709.1)
*D. reticulatus* † (LC777110.1)
*D. communis* (PZ661799.1)
*D. communis* var. *columnaris* † (PQ436009.1)
*D. maximus* (PZ661813.1)
*D. bicellularis* CCAP 276/14 (AJ400498.1)
*D. multivariabilis* Heg 1988-38 (AY461360.1)
0.1 substitutions/site
Additional CCAH material
Luu et al. (2025)
Reference stocks

### Figure_02_preview.png

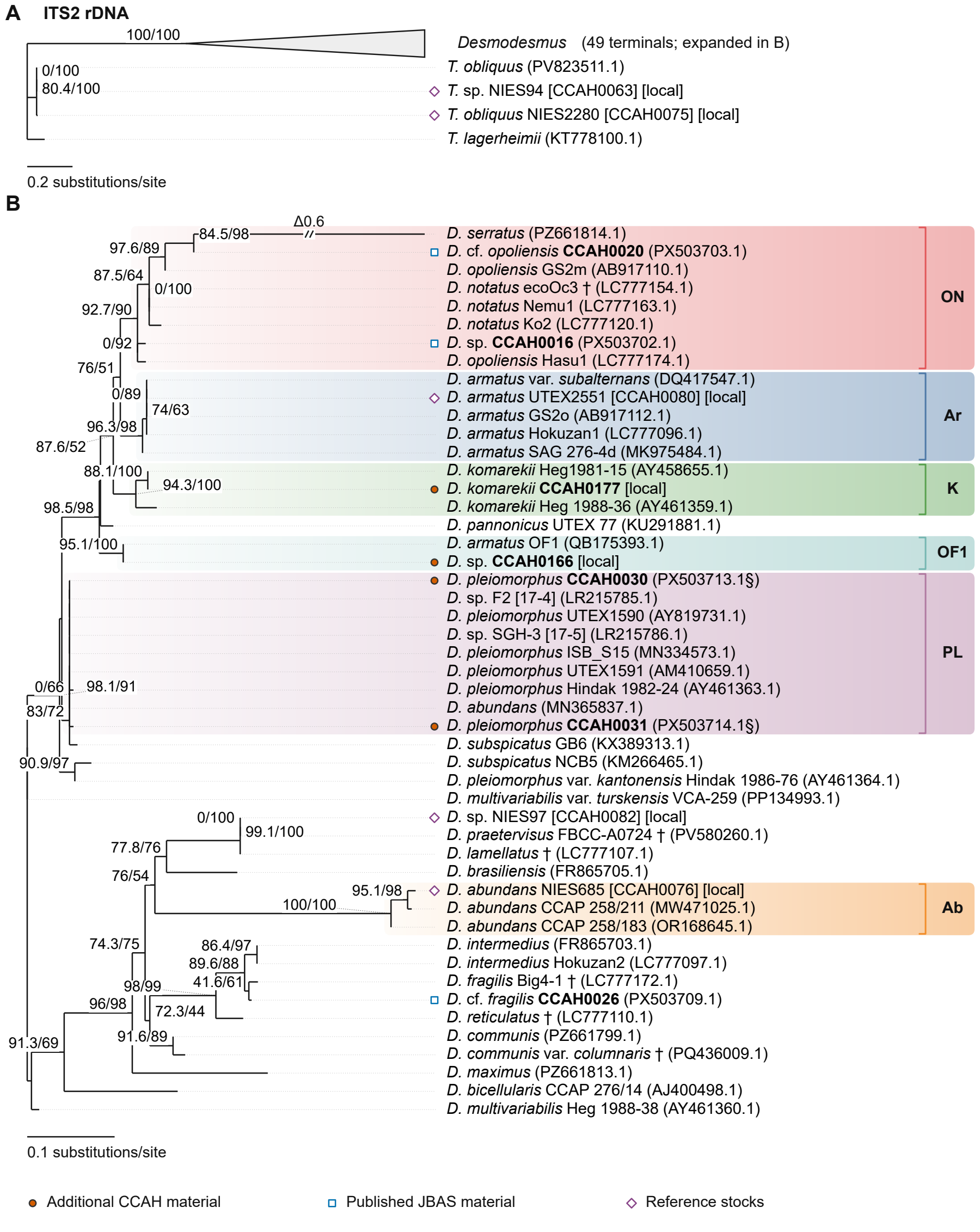

### Figure_02_rebuilt.pdf

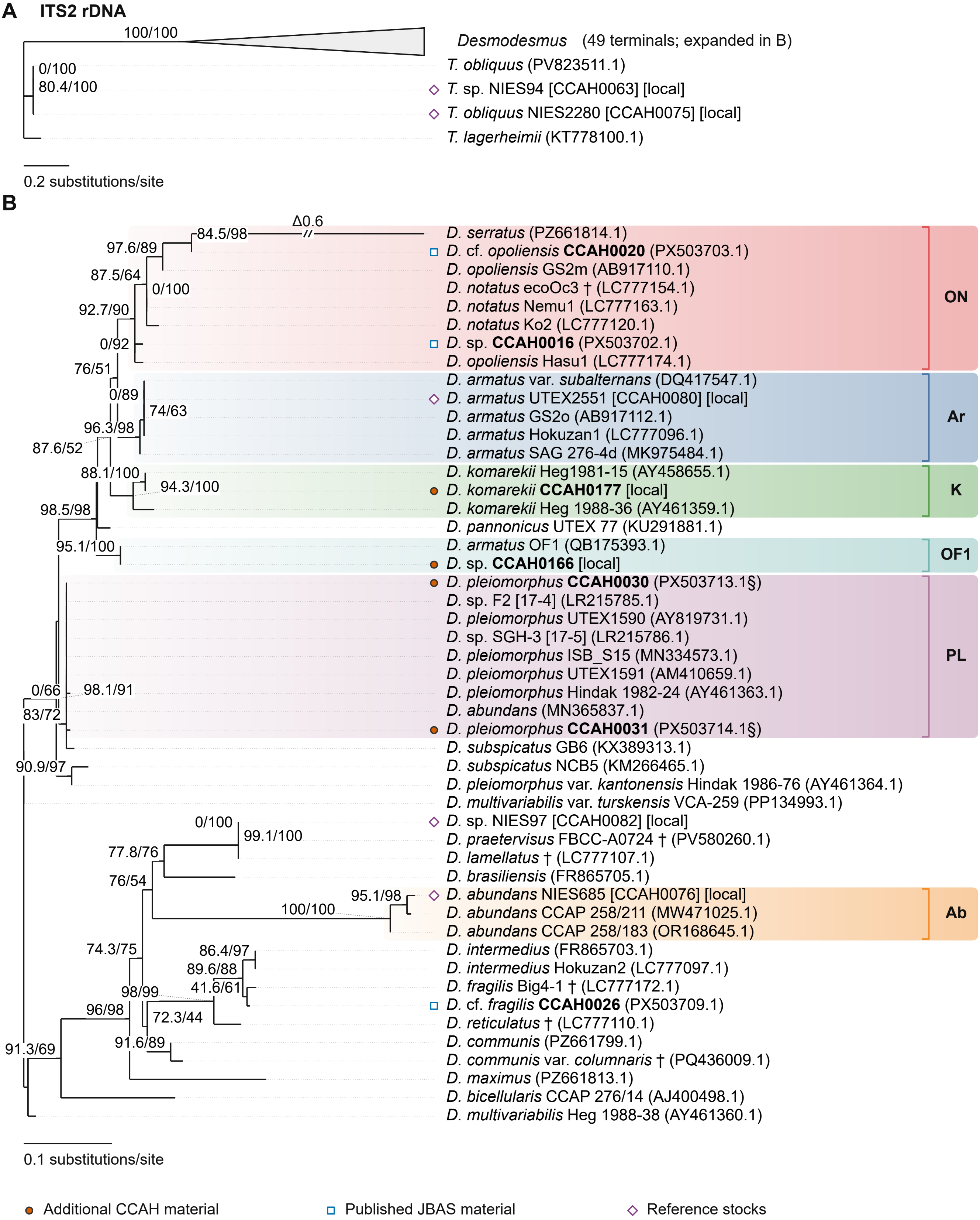

A ITS2 rDNA
100/100
*Desmodesmus* (49 terminals; expanded in B)
0/100
80.4/100
*T. obliquus* (PV823511.1)
*T.* sp. NIES94 [CCAH0063] [local]
*T. obliquus* NIES2280 [CCAH0075] [local]
*T. lagerheimii* (KT778100.1)
0.2 substitutions/site
B
Δ0.6
84.5/98
97.6/89
87.5/64
0/100
92.7/90
0/92
76/51
0/89
74/63
96.3/98
87.6/52
88.1/100
94.3/100
98.5/98
95.1/100
0/66
98.1/91
83/72
90.9/97
0/100
99.1/100
77.8/76
76/54
95.1/98
100/100
74.3/75
86.4/97
89.6/88
41.6/61
98/99
72.3/44
96/98
91.6/89
91.3/69
*D. serratus* (PZ661814.1)
*D.* cf. *opoliensis* **CCAH0020** (PX503703.1)
*D. opoliensis* GS2m (AB917110.1)
*D. notatus* ecoOc3 † (LC777154.1)
*D. notatus* Nemu1 (LC777163.1)
*D. notatus* Ko2 (LC777120.1)
*D.* sp. **CCAH0016** (PX503702.1)
*D. opoliensis* Hasu1 (LC777174.1)
**ON**
*D. armatus* var. *subalternans* (DQ417547.1)
*D. armatus* UTEX2551 [CCAH0080] [local]
*D. armatus* GS2o (AB917112.1)
*D. armatus* Hokuzan1 (LC777096.1)
*D. armatus* SAG 276-4d (MK975484.1)
**Ar**
*D. komarekii* Heg1981-15 (AY458655.1)
*D. komarekii* **CCAH0177** [local]
*D. komarekii* Heg 1988-36 (AY461359.1)
**K**
*D. pannonicus* UTEX 77 (KU291881.1)
*D. armatus* OF1 (QB175393.1)
*D.* sp. **CCAH0166** [local]
**OF1**
*D. pleiomorphus* **CCAH0030** (PX503713.1§)
*D.* sp. F2 [17-4] (LR215785.1)
*D. pleiomorphus* UTEX1590 (AY819731.1)
*D.* sp. SGH-3 [17-5] (LR215786.1)
*D. pleiomorphus* ISB_S15 (MN334573.1)
*D. pleiomorphus* UTEX1591 (AM410659.1)
*D. pleiomorphus* Hindak 1982-24 (AY461363.1)
*D. abundans* (MN365837.1)
*D. pleiomorphus* **CCAH0031** (PX503714.1§)
**PL**
*D. subspicatus* GB6 (KX389313.1)
*D. subspicatus* NCB5 (KM266465.1)
*D. pleiomorphus* var. *kantonensis* Hindak 1986-76 (AY461364.1)
*D. multivariabilis* var. *turskensis* VCA-259 (PP134993.1)
*D.* sp. NIES97 [CCAH0082] [local]
*D. praetervisus* FBCC-A0724 † (PV580260.1)
*D. lamellatus* † (LC777107.1)
*D. brasiliensis* (FR865705.1)
*D. abundans* NIES685 [CCAH0076] [local]
*D. abundans* CCAP 258/211 (MW471025.1)
*D. abundans* CCAP 258/183 (OR168645.1)
**Ab**
*D. intermedius* (FR865703.1)
*D. intermedius* Hokuzan2 (LC777097.1)
*D. fragilis* Big4-1 † (LC777172.1)
*D.* cf. *fragilis* **CCAH0026** (PX503709.1)
*D. reticulatus* † (LC777110.1)
*D. communis* (PZ661799.1)
*D. communis* var. *columnaris* † (PQ436009.1)
*D. maximus* (PZ661813.1)
*D. bicellularis* CCAP 276/14 (AJ400498.1)
*D. multivariabilis* Heg 1988-38 (AY461360.1)
0.1 substitutions/site
Additional CCAH material
Published JBAS material
Reference stocks

### Figure_S2_before_source_correction.png

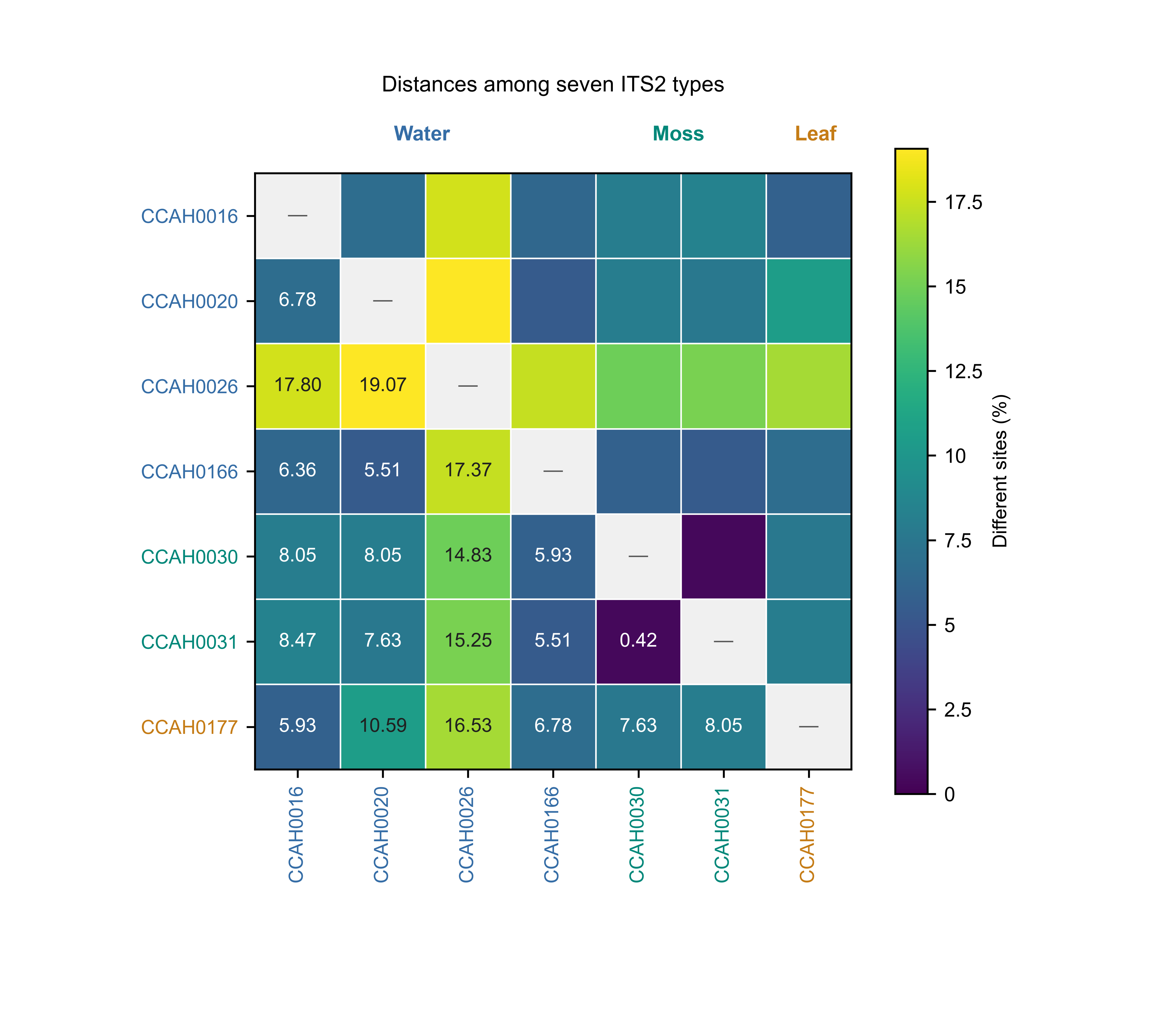

### Figure_S2_current.png

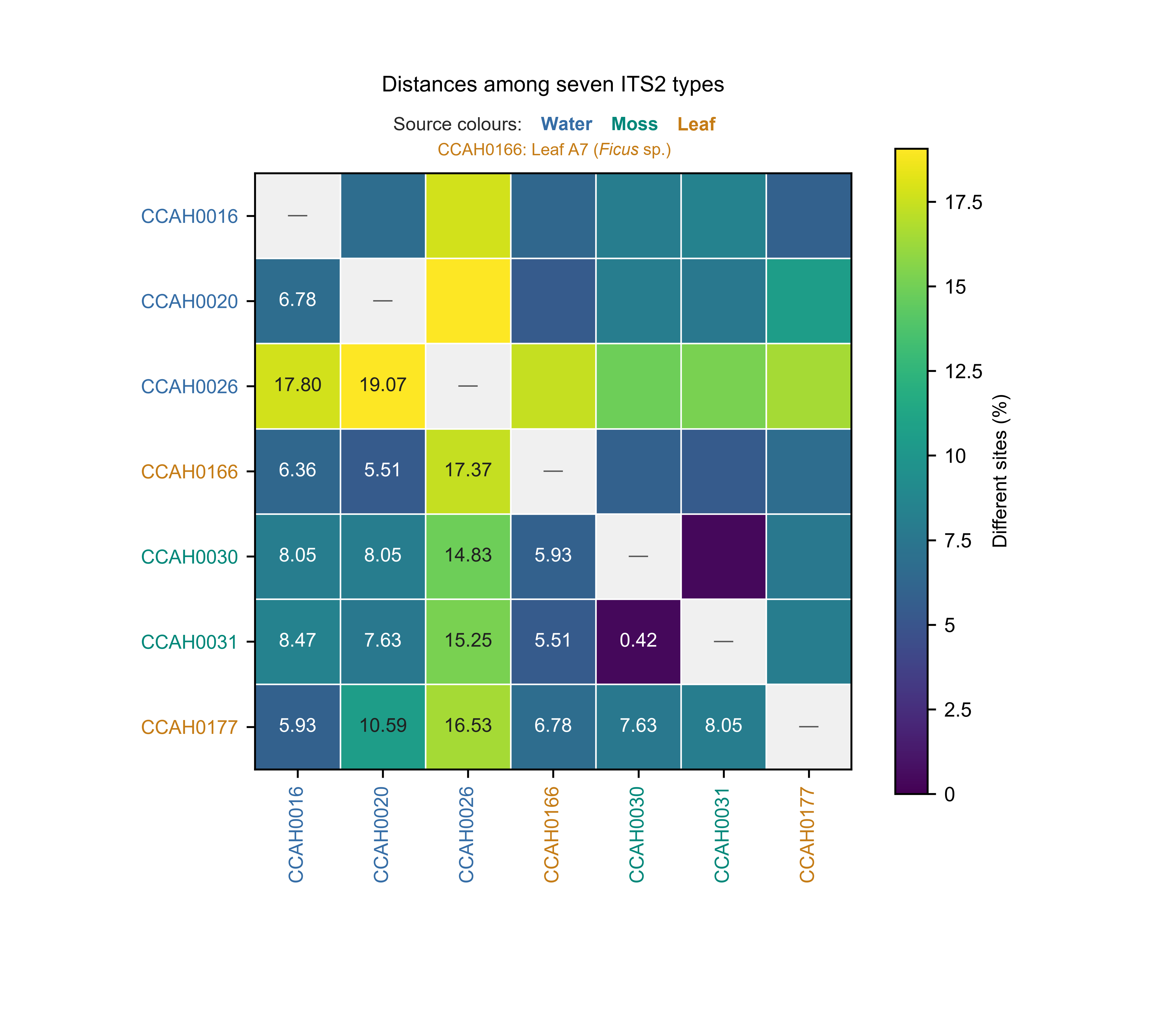

### Former_Figure_S5.png

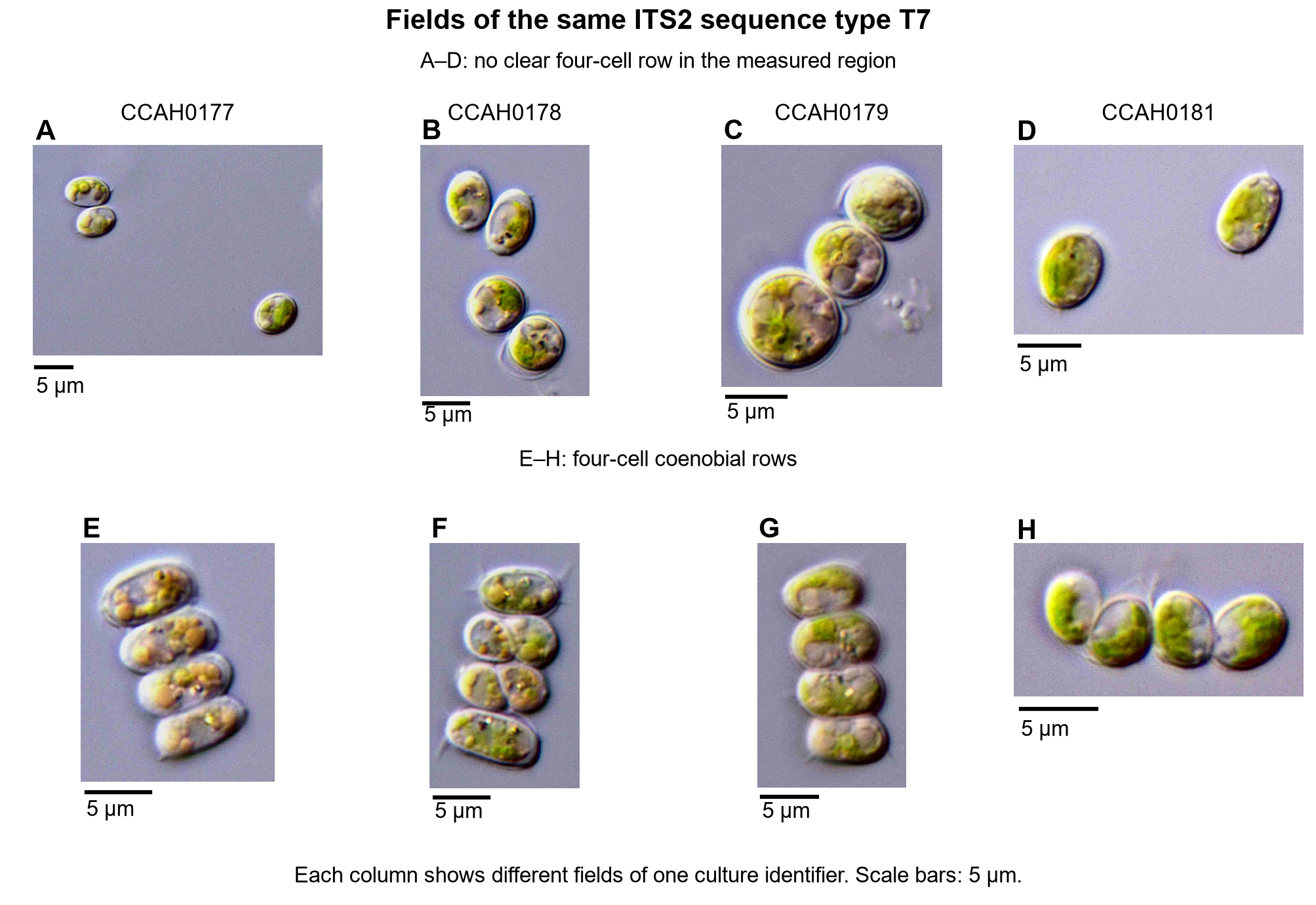
